# Jawless vertebrate antigen receptors associate with platelet glycoprotein-like receptors and signal through ITAMs

**DOI:** 10.64898/2026.12.17.774920

**Authors:** Byron B. Au-Yeung, Francisco Fontenla-Iglesias, Sabyasachi Das, Masayuki Hirano, David J. Holthausen, Christian M. Beusch, Anting Chen, Preston Humphries, Ryan D. Heimroth, Grace Aleck, David E. Gordon, Adam H. Courtney, Michael Engelke, Juergen Wienands, David W. McCauley, Tanya S. Freedman, Wan-Lin Lo, Neel H. Shah, Jonathan P. Rast, Max D. Cooper

## Abstract

Jawless vertebrate adaptive immunity features T-like and B-like cells expressing Variable Lymphocyte Receptors (VLRs), antigen receptors with poorly characterized complexes and downstream effectors. Sea lamprey (*Petromyzon marinus*) VLRA and VLRB lymphocytes differentially express Glycoprotein IX (GP9) and Glycoprotein IB-beta (GPIBB) homologs. Immunoprecipitated VLRA and VLRB associated with distinct glycoprotein family members. GPIBB-like receptors contain cytoplasmic Immunoreceptor Tyrosine-based Activation Motifs (ITAMs). Lamprey ITAM-containing chimeric antigen receptors can stimulate calcium and ERK signaling in a human T cell line, suggesting functional conservation. Expression analyses revealed parallel SRC-, SYK-, and TEC-family kinases, adaptors and other signaling proteins differentially expressed in lamprey T-like and B-like cells. Lamprey SRC- and SYK-family kinases can rescue TCR signaling in human T cell lines. Mutation of a GPIBB homolog severely reduces lamprey VLRB clonotype diversity. We propose that an ancient signal pathway evolved to interface with VLRs in jawless vertebrates and to TCRs and BCRs in jawed vertebrates.

## Introduction

Two types of adaptive immune systems emerged during vertebrate evolution [1]. Gnathostomes (jawed vertebrates) have T cells and B cells that express immunoglobulin domain-based T cell receptors (TCRs) and B cell receptors (BCRs), whereas agnathans (jawless vertebrates) have T-like cells and B-like cells that express leucine rich repeat (LRR) domain-based Variable Lymphocyte Receptors (VLRs) [2, 3]. The only extant jawless vertebrates are the lampreys and hagfishes, groups that diverged from a common jawless vertebrate ancestor approximately 450 million years ago [4]. The sea lamprey (*Petromyzon marinus*) has six known *VLR* genes (*VLRA-F*), each of which incorporates somatically rearranged LRR cassettes, which form the antigen binding region [5]. VLRB lacks a transmembrane domain and its stalk domain is tethered to the plasma membrane through a glycosylphosphatidylinositol (GPI)-anchor [6, 7]. In contrast, the other VLRs have transmembrane domains and short cytoplasmic tails (VLRA: 7 amino acids; VLRC: 6 amino acids) that lack apparent enzymatic domains or recruitment motifs [8–12]. The composition of the complete VLR receptor complex and how it triggers intracellular signaling is not well understood.

How jawless vertebrates trigger adaptive immune responses is not well understood, and filling this information gap requires knowledge of how VLR receptors are assembled, and how intracellular signals that are activated by VLRs. In this study, we describe lamprey homologs of Glycoprotein IX (GP9) and Glycoprotein IB-β (GPIBB), which associate with VLRA and VLRB. We also define a framework for VLR signal transduction, which depends on Immunoreceptor Tyrosine-based Activation Motifs (ITAMs) and SYK-family and SRC-family kinases, which bind and phosphorylate ITAMs, respectively. Together, these studies establish a framework of VLRA and VLRB signaling mechanisms in jawless vertebrates, which have distinct similarities and differences from antigen receptor signaling in jawed vertebrates.

## Results

### VLR stimulation triggers increases in cytosolic Ca^2+^ levels

A direct biochemical response to VLR stimulation in primary lamprey cells has not yet been reported. Previous studies showed that in vivo administration of the lectin Phytohemagglutinin (PHA) induces an increase in the frequency of T-like and B-like cells, implying that PHA-mediated stimulation of proteins on T-like and B-like cells could trigger proliferative responses [11]. We hypothesized that PHA stimulation may trigger an increase in the concentration of cytosolic Ca^2+^, (referred to here as [Ca^2+^]_i_), a signaling event that occurs in jawed vertebrate lymphocytes following antigen receptor stimulation and is required to trigger clonal expansion [13]. To test this hypothesis, we harvested primary sea lamprey leukocytes, loaded them with the Ca^2+^-sensitive dye Indo-1 and mixed them with PHA. These stimulations resulted in dose-dependent increases in [Ca^2+^]_i_ (Fig. 1A). To test the hypothesis that these PHA-induced calcium increases are dependent on the function of SRC family kinases, we stimulated primary leukocytes with PHA and acutely co-incubated the cells with the SRC kinase inhibitor PP2 or vehicle (DMSO). Cells treated with the inhibitor exhibited sharp decreases in [Ca^2+^]_i_ (Fig. 1B), suggesting that these signals are dependent on the activity of SRC-family kinases. To test whether direct stimulation of VLRs with monoclonal antibodies can similarly trigger increases in [Ca^2+^]_i_, we co-incubated lamprey leukocytes with fluorescent beads coated with anti-VLRA or anti-VLRC monoclonal antibodies and reasoned that VLR crosslinking by the immobilized antibodies would trigger signal transduction (Fig. 1C). Analysis of the bead-cell conjugates, revealed transient increases in [Ca^2+^]_i_, whereas unbound cells did not exhibit similar calcium increases (Fig. 1D). Together these data suggest that antibody-mediated stimulation of VLRs can trigger calcium increases, an intracellular signal that also occurs downstream of the TCR, BCR, and other jawed vertebrate immunoreceptors.

**Figure 1.**
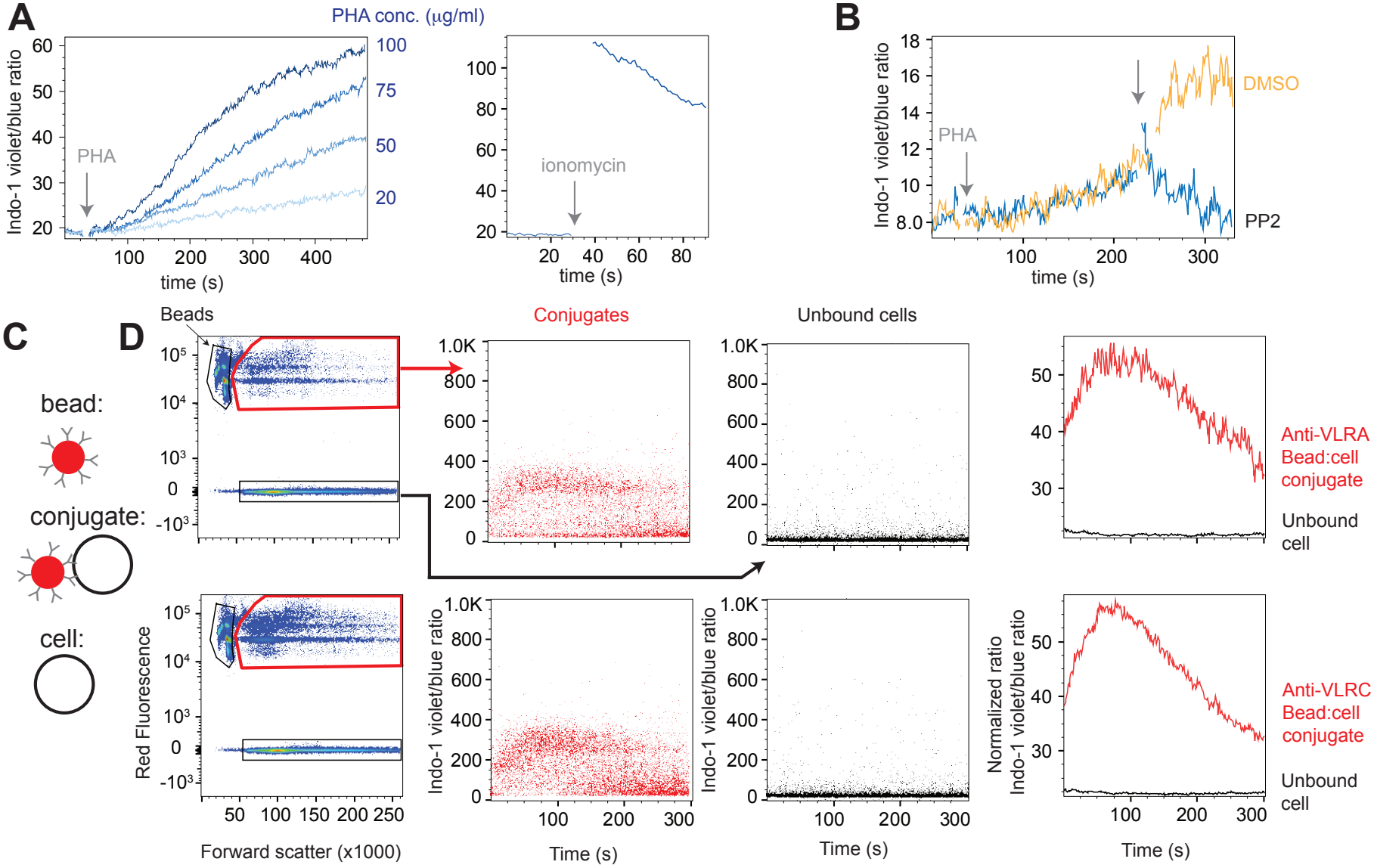
Stimulation of primary lamprey leukocytes triggers increases in [Ca^2+^]_i_ (calcium flux). Sea lamprey peripheral blood leukocytes were loaded with Indo-1. **A)** Cells were stimulated with the indicated concentrations of Phytohemagglutinin (PHA). Overlaid histograms show the ratio of calcium-bound to unbound Indo-1 is shown as a function of time. Right, histogram shows the response of dye-loaded cells to ionomycin. **B)** Histogram shows the ratio of Indo-1 (Ca^2+^ bound/unbound) as in panel A. Arrows indicate treatment of cells with PHA and the inhibitor PP2 or vehicle alone (DMSO). **C)** Schematic shows the strategy for stimulation of lamprey leukocytes with red fluorescent beads coated with anti-VLRA or anti-VLRC monoclonal antibodies. **D)** Forward light scatter vs. red fluorescence plots show the mixture of cells, beads, and bead:cell conjugates. Dot plots show the ratio of Ca^2+^ bound/unbound Indo-1 over time for the indicated populations (bead: cell conjugates; unbound cells). Experiments shown are representative of n=2 independent experiments, panels A-B, and n=3 independent experiments, panel D.

### Differential expression of key signaling proteins in T-like vs. B-like cells

We hypothesized that VLRs are coupled to ITAM-based signaling mechanisms. In jawed vertebrates, the two tyrosine residues within ITAMs are primarily phosphorylated by SRC-family kinases [14, 15]. Subsequently, doubly phosphorylated ITAMs bind with high affinity to the tandem SH2 domains of SYK-family kinases [16, 17]. Therefore, we reasoned that if lamprey T-like and B-like cells express both SRC- and SYK-family kinases, they would also express VLR-associated, ITAM-containing receptors. To determine whether lamprey T-like and B-like cells express SRC- and SYK-family kinases, we analyzed single-cell transcriptomic data from sea lamprey peripheral blood leukocytes [9]. This dataset was re-analyzed using an updated sea lamprey reference genome (NCBI RefSeq assembly GCF_048934315.1). Unbiased cell clustering revealed distinct groups of cells consistent with T-like, B-like, myeloid-like, red blood cells, and thrombocytes (Fig. 2A,B). T-like cells were defined by expression of transcripts for *VLRA*, *VLRC*, and *VLRF*, whereas B-like cells were defined by expression of *VLRB* (Fig. 2A,B). Although T-like cells can express *VLRD* or *VLRE*, cells that express these genes are rare in peripheral blood and not shown here. Moreover, a cluster of myeloid-like cells expresses relatively high levels of granulin (*GRN*) and allograft inflammatory factor 1-like (*AIF1*), genes that are also expressed by jawed vertebrate macrophages and monocytes. Red blood cells expressed two globin genes, globin-like (*GLOBIN-L*) and *GLOBIN2-L*, in addition to an erythrocyte-associated gene, endothelial PAS domain protein 1 (*EPAS1*). Thrombocyte-like cells expressed higher levels of cellular communication network factor 1(*CCN1*), integrin beta 3-like (*ITGB3-L*) and a homolog of platelet glycoprotein IB α (*GP1BA*), which contains the extracellular domain that binds to von Willebrand factor. (Fig. 2A,B, Supplemental Fig. 1A,B). In non-mammalian jawed vertebrates, thrombocytes are nucleated cells, as compared with enucleated mammalian platelets, but also have an important role in hemostasis [18].

**Figure 2.**
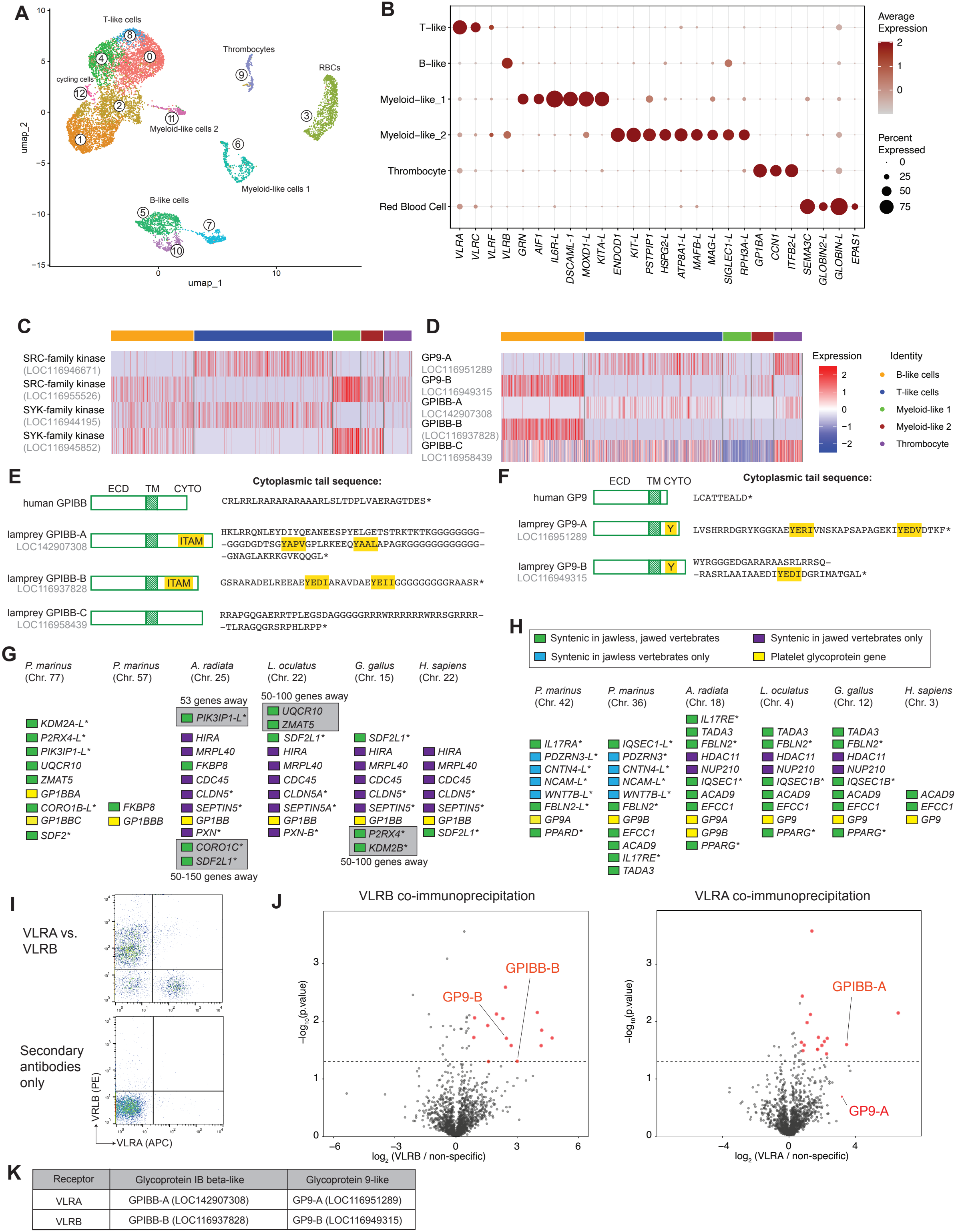
Identification of lamprey GP9 and GPIBB homologs. **A)** UMAP feature plot shows the lamprey white blood cells analyzed by single cell RNA-seq. Cell clusters are labeled. RBC, red blood cell. **B)** Dot plot shows the relative expression of the indicated genes by the indicated cell clusters shown in panel A. Gene identification numbers for each of the genes listed on x-axis are listed in Table 1. **C,D)** Heatmaps show relative expression levels of the indicated kinase genes and homologs of platelet glycoprotein IB-beta (*GP1BB*) and platelet glycoprotein IX (*GP9*). Each vertical line represents a single cell. **E)** Schematics show human GPIBB and the lamprey homologs GPIBB-A, GPIBB-B, and GPIBB-C. The cartoons show the presence of extracellular (ECD), transmembrane (TM), and cytoplasmic (CYTO) regions. The amino acid sequences of the predicted cytoplasmic regions of each protein are displayed. The positions of the candidate ITAMs are highlighted in yellow. **F)** Schematics of human GP9 and lamprey GP9-1, GP9-2. Cytoplasmic region sequence is shown. Highlighted in yellow are cytoplasmic tyrosine residues that are not present in human GPIBB and GP9. **G,H)** Summary of microsynteny analysis for *GP9* and *GP1BB* genes in lampreys and representative vertebrate species. Genes marked with yellow boxes are *GP9* or *GP1BB* genes from the indicated species. Listed are common neighboring genes within the 50 upstream and downstream genes of the genes of interest. Common neighboring genes outside the 50 gene threshold are indicated. The genes displayed are not necessarily directly adjacent to each other on their respective chromosomes. Purple marks common neighboring genes in jawed vertebrates only; blue marks common neighboring genes in jawless vertebrates only; green marks common neighboring genes that are found in both jawed and jawless vertebrates. Asterisks indicate genes with similar but not identical NCBI-assigned gene names. **I)** Flow cytometry plots show staining of lamprey blood cells with antibodies specific for VLRA and VLRB, or secondary antibodies only. **J)** VLRA and VLRB were immunoprecipitated from whole cell lysates of lamprey blood leukocytes. Immunoprecipitates were analyzed by liquid chromatography-mass spectrometry. Volcano plots display the differentially enriched proteins compared to the non-specific antibody control. **K)** Table lists the lamprey GPIBB and GP9 homologs that are co-expressed with VLRA or VLRB in T-like and B-like cells. Note: there is one gene model (LOC116958444) in the *P. marinus* reference genome that is 98.82% identical at the nucleotide sequence level to LOC142907308 (*GP1BBA*), with most differences restricted to a single region encoding part of the signal peptide and one additional nucleotide polymorphism in the mature protein coding region. In the current version of the *P. marinus* reference genome (GCF_048934315.1), LOC116958444 is placed on chromosome 59, but it was placed on Chromosome 77 in the previous reference assembly (kPetMar1.pri, GCF_010993605.1). After considering the microsynteny analysis shown in panel G/H and the nearly identical nucleotide sequence, we chose to focus our analysis on LOC142907308 as the gene model for *GP1BBA*. Number of experiments: panels I-J, n = 2 independent experiments.

We next performed pairwise differential gene expression analyses between the T-like, B-like, and monocyte-like cell clusters. Multiple differentially expressed genes from each pairwise analysis were annotated as “uncharacterized protein” or were assigned with overlapping gene names. Therefore, our analyses initially refer to the NCBI-assigned gene identification numbers (LOCXXXXXXXXX). Among the most differentially expressed genes were two kinases annotated as SYK-like. LOC116945852, which was predominantly expressed in B-like and monocyte-like cells, was designated as sea lamprey SYK/ZAP-70-like-1 (*SZL-1*), whereas LOC116944195 was predominantly expressed in T-like cells and designated as *SZL-2* (Fig. 2C and Supplemental Fig. 1B). One gene annotated as *HCK-like*, LOC116955526 (defined hereafter as *SRCB-1*) was predominantly expressed in B-like and myeloid-like cells, whereas as second gene annotated as *HCK-like*, LOC116946671 (*SRCB-2*), was predominantly expressed in T-like cells (Fig. 2C and Supplemental Fig. 1C). This differential expression pattern parallels the differential expression of the SRC kinases LCK in T cells and LYN in B and myeloid cells in jawed vertebrates. The lamprey SRC- and SYK-family kinase genes will be more fully characterized in Figures 4 and 5. Expression of SYK and SRC kinases in T-like and B-like cells is consistent with the model of an ITAM-based signaling mechanism used by VLRs.

### Characterization of lamprey homologs of GP9 and GPIBB

We hypothesized that T-like and B-like express transmembrane proteins containing Immunoreceptor Tyrosine-based Activation Motif (ITAM)-like motifs in their cytoplasmic regions. In jawed vertebrates, ITAMs conform to a (Tyrosine-x-x-Leucine/Isoleucine) 6-8 amino acid spacer (Tyrosine-x-x-Leucine/Isoleucine) consensus sequence where x equals any amino acid [19]. To test this hypothesis, we analyzed the differentially expressed genes in T-like and B-like cells to identify potential ITAM-containing receptors. This search revealed that T-like and B-like cells differentially expressed pairs of leucine rich repeat (LRR)-containing transmembrane proteins with tyrosine residues in their cytoplasmic regions: LOC116951289 and LOC142907308 in T-like cells and LOC116949315 and LOC116937828 in B-like cells (Fig. 2D, Supplemental Fig. 1D). A protein Basic local alignment search tool (BLAST) search and amino acid sequence alignment analysis revealed that the extracellular region of the human platelet receptor Glycoprotein IX (GP9) is similar to LOC116951289 (designated here as lamprey GP9-A) and LOC116949315 (GP9-B). In mammals, the platelet receptor composed of Glycoprotein IB α (GPIBA), Glycoprotein IB β (GPIBB) and GP9 binds to von Willebrand factor on the subendothelial matrix and triggers increases in [Ca^2+^]_i_, actin cytoskeleton reorganization, and ultimately platelet arrest at sites of blood vessel damage [20].

Amino acid alignment analysis revealed that similar to the extracellular domains of several jawed vertebrate GP9 proteins, sea lamprey GP9-A and GP9-B are both predicted to be similarly organized, with an LRRNT-LRR-connecting peptide-LRRCT cassette-stalk region arrangement in their respective extracellular regions (Supplemental Figs. 2,3). The N-terminal capping (LRRNT) and C-terminal capping (LRRCT) domains contain conserved pairs of cysteine residues that form intramolecular disulfide bonds [13]. One difference between GP9-A and GP9-B is the number of conserved cysteine residues in their respective LRRNT regions (two in GP9-A and four in GP9-B). The LRRCT regions of GP9-A and GP9-B each contain 4 cysteines, which was consistent in the jawed and jawless vertebrate GP9 homolog sequences analyzed (Supplemental Fig. 3).

A protein BLAST search suggested that human GPIBB aligns with LOC142907308 (designated here as lamprey GPIBB-A), LOC116937828 (GPIBB-B), and a third homolog, LOC116958439 (GPIBB-C) that is expressed in multiple cell clusters but is highly expressed in thrombocyte-like cells (Fig. 2B,D, Supplemental Fig. 1D). The three lamprey GPIBB homologs have extracellular regions that are similarly organized with a signal peptide, LRRNT, LRR, connecting peptide, LRRCT and stalk regions (Supplemental Fig. 4). The extracellular regions of all three lamprey GPIBB homologs were similar in sequence length and domain organization, although one difference was that, like lamprey GP9-A and GP9-B, the LRRNT of GPIBB-A has 2 conserved cysteine residues, compared with the 4 cysteines in GPIBB-B, GPIBB-C, and jawed vertebrate GPIBB proteins.

The lamprey GPIBA homolog, LOC116946965, has seven potential LRR cassettes between capping LRRNT and LRRCT domains, which is similar in number and arrangement to the human GPIBA receptor (Supplemental Fig. 5) [21]. Further studies are required to determine whether the LRR domains of GPIBA bind to von Willebrand factor and whether the GPIBA stalk region secondary structure is sensitive to mechanical force, like human GPIBA [22].

We next compared the predicted extracellular LRR structures of human GPIBA, GPIBB, and GP9 to their lamprey homologs. The predicted structure of the GPIBA ligand-binding ectodomain has a curved solenoid conformation with β-strands from the LRRNT, LRRCT, and the intervening LRR cassettes aligned along the concave surface, which resembles the experimentally-determined structure of human GPIBA and AlphaFold3 models of sea lamprey VLRA and VLRB (Supplemental Fig. 6A) [23–25]. The predicted ectodomain structures of all three lamprey GPIBB homologs and two GP9 homologs contain fewer LRR motifs, resulting in a shorter structure but also exhibiting a curved solenoid conformation (Supplemental Fig. 6B). Models of human GP9 and lamprey GP9-A, GP9-B are generally similar to each other and to the models of lamprey GPIBB-A, B, and C and to the experimentally-determined structure of human GPIBB (Supplemental Fig. 6C) [26].

### Identification of ITAM-like motifs in the VLR-associated GPIBB-like receptors

Human GP9 and GPIBB have relatively short cytoplasmic tails lacking tyrosine residues and are thought to trigger downstream activation of 14-3-3 proteins [27]. The cytoplasmic tails of GPIBB-A and GPIBB-B each contain two or more tyrosine residues, whereas GPIBB-C lacks tyrosine residues (Fig. 2E, Supplemental Figs. 3,4). The tyrosine-containing motif in GPIBB-B is consistent with the (YxxL/I) 6-8aa (YxxL/I) ITAM consensus sequence, as first defined in mammals [15, 19]. The YEDI-YEII core sequences consist of tyrosine residues followed by isoleucine residues at the tyrosine +3 position, and the core sequences are separated by 7 amino acids. The candidate ITAM in GPIBB-A also contains two core tyrosine-based sequences (YAPV-YAAL) separated by 7 amino acids. However, one divergent feature of this motif is that the first core sequence (YAPV) includes a hydrophobic valine residue as opposed to hydrophobic leucine or isoleucine residues at the tyrosine +3 position, whereas the second core sequence (YAAL) fits the established jawed vertebrate consensus ITAM sequence. In comparison to the cytoplasmic tail of human GP9, which is only 9 amino acids in length, the cytoplasmic tails of lamprey GP9-A and GP9-B are 49 and 42 amino acids long, respectively (Fig. 2F). The cytoplasmic region of GP9-A has two tyrosine-containing motifs, YEDV that has a valine in the tyrosine +3 position, similar to GPIBB-A, and YERI which resembles half of an ITAM. Lamprey GP9-B has a YEDI motif that is similar to the N-terminal half of the ITAM in GPIBB-B. Similar YxxL/I motifs are present in GP9-A and GP9-B homologs in two independent lamprey species (*Geotria australis* and *Mordacia mordax*) and in two different hagfish species (*Myxine glutinosa* and *Eptatretus burgeri*) (Supplemental Fig. 4).

### Evolutionary relationship between lamprey and jawed vertebrate *GP9* and *GP1BB* receptor genes

In jawed vertebrates, multiple ITAM-encoding genes, including *CD3D*, *CD3E*, *CD3G*, *CD247*, *CD79A*, and *CD79B* each have a characteristic phase 0 intron boundary between the second and third codons separating Yx and xL/I in the N-terminal core ITAM sequence [28]. The common occurrence of this splice site location implies that these genes may have been derived from a common ancestral ITAM gene that had the same intron boundary. Sea lamprey *GP9A* does not have intron boundaries in its coding sequence, whereas *GP9B* has two intron boundaries that are positioned upstream of the predicted transmembrane domain (Supplemental Fig. 2A,B). The lamprey *GP1BBA* and *GP1BBB* genes also do not have intron boundaries in their ITAM coding regions (Supplemental Fig. 2C-D), suggesting that the lamprey and the jawed vertebrate ITAM-encoding genes may have been derived from distinct ancestral ITAM genes.

To assess how lamprey *GP1BB* and *GP9* homologs may be evolutionarily related to their jawed vertebrate counterparts, we performed a microsynteny analysis, comparing the order of genes in the chromosomal regions containing the *GP9* and *GP1BB* genes. We first compared the 50 upstream and 50 downstream genes from *GP1BB* orthologs in four representative jawed vertebrates: Thorny skates (*Amblyraja radiata*); spotted gars (*Lepisosteus oculatus*); red junglefowl/chicken (*Gallus gallus*); and humans (*Homo sapiens*). Several genes were located near *GP1BB* in all four species, including *HIRA*, *MRPL40*, *CDC45*, *CLDN5*, and *SEPTIN5* (purple gene markers, Fig. 2G). These findings are consistent with the interpretation that these *GP1BB* orthologs were derived from a common ancestral *GP1BB* gene. We reasoned that if the lamprey and jawed vertebrate *GP1BB* homologs were also derived from a common ancestral gene, there would be common occurrences of neighboring genes between lampreys and jawed vertebrates. The sea lamprey *GP1BBA* and *GP1BBC* genes are both located on Chromosome 77, with *SDF2*, *FKBP8, and PIK3IP1-L* among the neighboring genes (green gene markers, Fig. 2G). In jawed vertebrates, *SDF2-like-1* (*SDF2L-1*) is located near *GP1BB* orthologs in all four representative species, whereas *PIK3IP1-L* and *FKBP8* are located near *GP1BB* in thorny skates. The presence of these common neighboring genes near the jawed vertebrate *GP1BB* genes and the lamprey *GP1BBA* and *GP1BBB* genes suggests that they were derived from a common ancestral gene.

Several genes located near the lamprey *GP9A* and *GP9B* genes have similar gene name annotations, including *CNTN4-like*, *NCAM-like*, *WNT7B-like*, and *FBLN/FBLN2-like* (marked in blue, Fig. 2H). These patterns suggest that the chromosomal regions including *GP9A* and *GP9B* may have been duplicated in the sea lamprey genome. The *EFCC1* and *ACAD9* genes are located near lamprey *GP9B* and all four of the jawed vertebrate *GP9* genes analyzed (green gene markers, Fig. 2H). Together, the presence of these common neighboring genes in multiple species across vertebrate phylogeny suggests that *GP9A*, *GP9B* and the jawed vertebrate *GP9* genes are likely derived from a common ancestral gene.

### Association of VLRs with platelet glycoprotein-like receptors

To verify that VLRs associate with GPIBB-like and GP9-like proteins, we performed co-immunoprecipitation analyses. Previously generated antibodies specific for VLRA or VLRB stain primary lamprey leukocytes, as detected by flow cytometry (Fig. 2I) [10, 11]. Sea lamprey peripheral blood leukocytes were enriched and lysates were subjected to immunoprecipitation with anti-VLRA, and anti-VLRB, or non-specific antibodies, and the immunoprecipitates were analyzed by liquid chromatography/mass spectrometry. Immunoprecipitation of VLRB enriched for GP9-B and GPIBB-B, whereas precipitation of VLRA enriched for GPIBB-A (Fig. 2J, Supplemental Fig. 7). GP9-A enrichment was more variable but also enriched by more than 2-fold between two experiments. These data suggest that VLRA and VLRB proteins associate with distinct GPIBB-like and GP9-like proteins in primary cells (Fig. 2K).

These findings raise the possibility that VLR complexes could be related to the mammalian platelet receptor consisting of GPIBA, GP9, and GPIBB receptor subunits. We next analyzed the amino acid sequences of lamprey GP9-A, GP9-B, GPIBB-A, GPIBB-B, GPIBB-C, and GPIBA, with a focus on their stalk regions, to gain insight into their potential intermolecular interactions. For comparison, human GPIBA has two cysteines in its juxtamembrane stalk region, human GPIBB has a single juxtamembrane cysteine, and the human GP9 stalk lacks cysteines (Supplemental Figs. 3-5). The juxtamembrane cysteines in human GPIBA form disulfide bonds with two separate GPIBB proteins, whereas a single GP9 protein associates with this complex through non-covalent interactions, resulting in a stoichiometry of 1:2:1 (GPIBA:GPIBB:GP9) [29]. The quaternary structure of this receptor complex in non-mammalian jawed vertebrate thrombocytes is not well understood. However, there are likely differences compared to the mammalian receptor complex, because bony fish (e.g., spotted gar) GPIBA has one juxtamembrane stalk cysteine, whereas GP9 in amphibians and bony fish (e.g., western clawed frog, spotted gar) also have one juxtamembrane stalk cysteine. The lamprey GPIBA, GP9, and GPIBB homologs each have a single juxtamembrane cysteine residue (Supplemental Fig. 8A-C), which is similar to their respective homologs in bony fish and is more divergent compared to their respective homologs in birds and mammals.

To investigate whether the VLR stalk regions also contain juxtamembrane cysteines that could participate in disulfide bonding between VLRs and GP9-A/B or GPIBB-A/B, we re-analyzed the stalk region motifs of VLRs A-C, and F. Previous work showed that lamprey VLRB is the only VLR that lacks a transmembrane domain and is tethered to the plasma membrane by a GPI anchor [7]. The VLRB stalk region does contain a single cysteine residue that is N-terminal to the aspartic acid-glycine-glycine (DGG) motif where proteolytic cleavage and GPI modification occurs (Supplemental Fig. 8D). The stalk regions of VLRs A, C, and F have single juxtamembrane cysteine residues (Supplemental Fig. 8D) [9]. The pattern of VLR stalk region cysteines leaves open the possibility that lamprey VLRA, GP9-A, and GPIBB-A, or VLRB, GP9-B, and GPIBB-B could associate through disulfide bonds on the extracellular side of the plasma membrane. This model is also compatible with both transmembrane VLRs and the GPI-anchored VLRB, although further studies are required to determine the precise interactions between each subunit and the stoichiometry of each subunit within the full receptor complex.

### Identification of a candidate ITAM in monocyte-like cells

An immunoglobulin superfamily domain-containing transmembrane protein described as new ITAM-containing IgSF receptor 3 (NICIR3) in the inshore hagfish (*Eptatretus burgeri*) and the arctic lamprey (*Lethenteron camtschaticum*) has previously been described [30, 31]. The sea lamprey homolog of *NICIR3*, LOC116948799, is predicted to encode an extracellular immunoglobulin superfamily domain, a transmembrane domain, and a cytoplasmic tail containing multiple tyrosine residues. The C-terminus contains two YETL motifs separated by 9 amino acids, which resembles an ITAM (Supplemental Fig. 9A). Previous studies suggested that *NICIR3* is expressed in B-like cells in arctic lampreys [30]. However, in sea lampreys, *NICIR3* transcripts were most highly expressed in myeloid-like cells (Supplemental Fig. 9B). This expression pattern suggests that cells other than T-like and B-like cells in jawless vertebrate immune systems may also utilize ITAM-based signaling mechanisms.

### Conserved function of lamprey ITAMs

We next aimed to assess the signaling capacity of the candidate lamprey ITAMs. Without a lamprey-derived cell line, we investigated the function of the lamprey ITAMs in Jurkat cells, a heterologous human T cell line. We opted to utilize a chimeric receptor (CAR) approach that was described previously to demonstrate the signaling capacity of the ITAMs in the TCR-associated ζ-chain (ZETA) [32]. So-called “mermaid” CARs inspired by the original CD8-ZETA chimeric construct (Fig. 3A), in which the cytoplasmic tails of GPIBB-A, GPIBB-B, or NICIR3 were fused to the extracellular and transmembrane domains of human CD8α (referred to as CD8 here) (Fig. 3B). The mermaid CARs are designated here by the N-terminal half of their core ITAM sequence, such as CD8-YAPV for the chimera containing the cytoplasmic domain of GPIBB-A, and so on. We chose to transfect TCR-deficient Jurkat cells that do not express detectable levels of cell surface CD8, to prevent potential signaling from endogenous TCR or CD8. To assess the stimulatory capacity of the lamprey ITAMs, we stained cells for phosphorylated ERK in response to receptor stimulation with anti-CD8 antibody crosslinking. The original CD8-ZETA receptor exhibited high baseline ERK phosphorylation in the absence of stimulation, and further increased ERK phosphorylation following stimulation (Fig. 3C,D). The high background signaling in the unstimulated CD8-ZETA expressing cells is consistent with receptor autonomous or tonic signaling caused potentially by spontaneous clustering of overexpressed receptors. The CD8-YEDI and CD8-YAPV CARs exhibited relatively low background ERK phosphorylation and a small but reproducible ERK response following receptor crosslinking. These data indicate that the YEDI-YEII motif within GPIBB-B has stimulatory function in a human T cell line, whereas the YAPV-YAAL motif in GPIBB-A has less stimulatory function. This could be due to the divergent ITAM amino acid sequence within the GPIBB-A motif, which contains a valine at the tyrosine +3 position (YAPV) as opposed to leucine/isoleucine which is present in mammalian ITAMs and in GPIBB-B.

**Figure 3.**
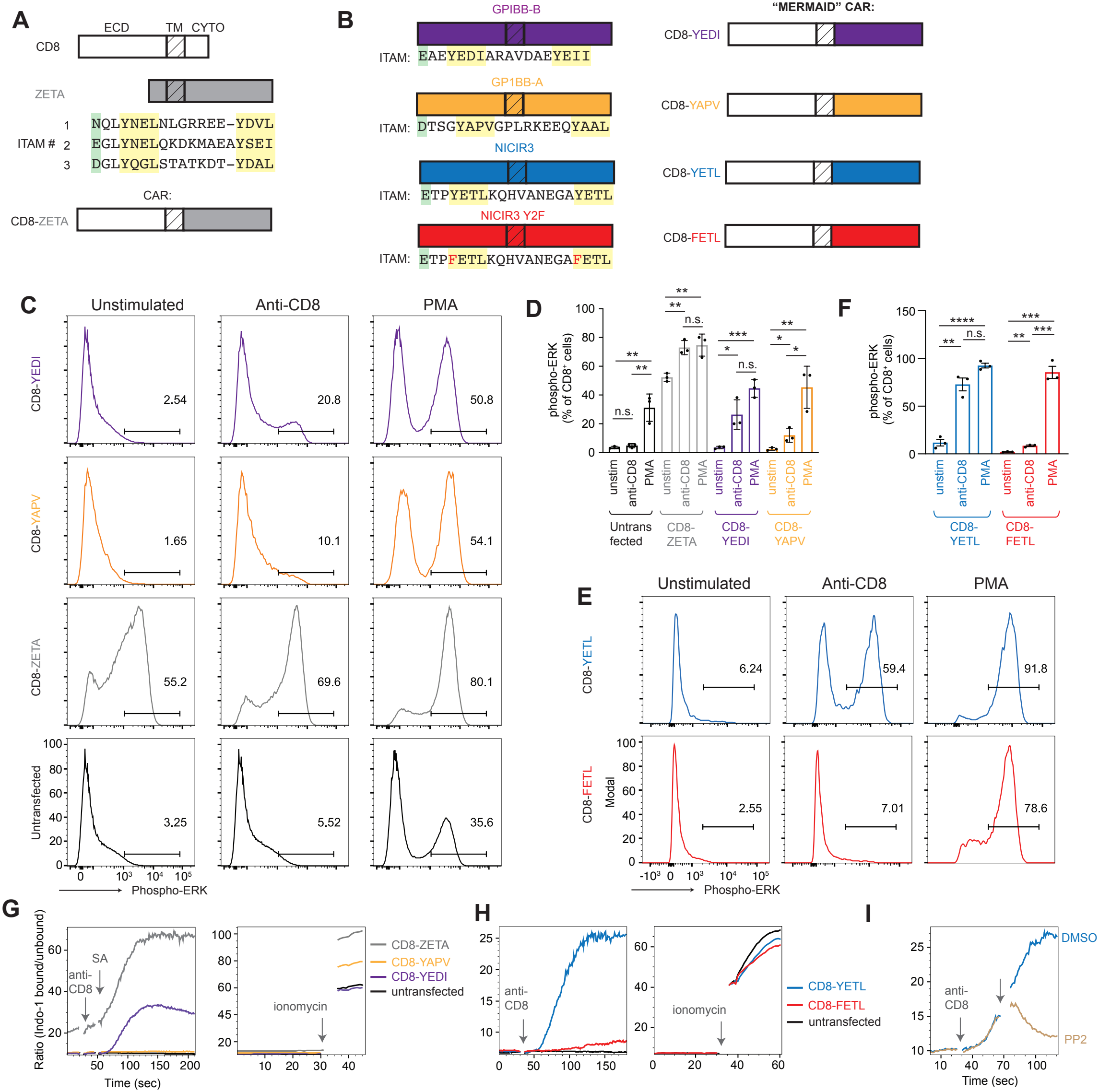
Chimeric receptors containing lamprey ITAMs are compatible with the human TCR signal transduction pathway. **A)** Schematic shows the original CD8-ZETA construct consisting of the extracellular and transmembrane domains of human CD8, fused to the cytoplasmic domain of the TCR ζ-chain (ZETA). **B)** Strategy for designing CD8 “mermaid” chimeric antigen receptors (CARs) analyzed in this study. **C)** Histograms show staining intensity of intracellular staining for phosphorylated ERK in transfected TCR knockout (KO) Jurkat T cells expressing the indicated CARs. For all samples except the untransfected sample, the cells displayed are gated on CD8^+^ cells. Numbers indicate the percentage of events within each gate. **D)** Bar graph shows the percentages +/-SEM of phospho-ERK^+^ cells in Panel C. **E)** Histograms show staining intensity of intracellular staining for phosphorylated ERK in transfected TCR KO Jurkat T cells expressing the CD8-YETL and CD8-FETL CARs. For all samples except the untransfected sample, the cells displayed are gated on CD8^+^ cells. Numbers indicate the percentage of events within each gate. **F)** Bar graph displays the percentages of phospho-ERK^+^ cells +/-SEM. C-F) * p<0.05; ** p<0.005; *** p<0.0005; n.s, not significant. **G,H)** Histograms show the ratio of Ca^2+^ bound/unbound Indo-1 over time. **G)** Unstimulated Indo-1 dye-labeled cells were analyzed for 20 seconds, then stimulated with anti-CD8 antibodies for an additional 20 seconds, then treated with streptavidin (SA). **H)** Cells were stimulated with anti-CD8 only. Alternatively, the indicated samples were treated with ionomycin. **I)** Transfected TCR KO Jurkat T cells expressing CD8-YETL were stimulated with anti-CD8 for 30 seconds. The cells were then treated with the SRC kinase inhibitor PP2 (brown line) or DMSO (blue line) as a vehicle control. Number of experiments, panel A, n = 2 independent experiments; panels C-H, n = 3 independent experiments; panel I, n = 2 independent experiments.

We next assessed the stimulatory capacity of a mermaid CAR containing the YET-YETL motif in lamprey NICIR3. In response to anti-CD8 stimulation, the CD8-YETL expressing cells induced robust ERK phosphorylation, a response that was greatly reduced in cells expressing a mutant mermaid CAR where the tyrosine residues were replaced by phenylalanine (to become FETL-FETL) (Fig. 3E, F). Treatment of the CD8-FETL expressing cells with PMA bypassed the mutant ITAM, resulting in robust phosphorylation of ERK. These data suggest that an ITAM-containing receptor expressed predominantly in lamprey myeloid-like cells has stimulatory capacity in a human T cell line. This finding implies that VLRs are not the only ITAM-coupled receptors in the lamprey, since myeloid-like cells do not express VLRs. Further studies are required to determine which ligands bind to NICIR3 receptor complexes.

We then assessed the [Ca^2+^]_i_ increases stimulated by mermaid CARs. Whereas the untransfected TCR-deficient cells did not respond to anti-CD8 crosslinking, the CD8-ZETA and CD8-YEDI expressing cells exhibited detectable calcium increases post-stimulation (Fig. 3G). Notably, the CD8-ZETA expressing cells exhibited increased baseline [Ca^2+^]_i_, consistent with the increased baseline phospho-ERK signal detected in separate experiments (Fig. 3C,D). The CD8-YAPV induced signal was not substantially increased compared to the untransfected cells, whereas all samples responded to ionomycin, which was predicted to bypass receptor-mediated signaling to promote increased intracellular calcium levels. These results suggested that the YEDI-YEII ITAM in lamprey GPIBB-B is compatible with the human TCR signal transduction pathway. On the other hand, the more divergent ITAM sequence in GPIBB-A has very weak signaling capacity in a human T cell line. In comparison to the CD8-YETL mermaid CAR, the mutant CD8-FETL CAR triggered a severely impaired calcium response (Fig. 3H). We next asked if the calcium response induced by the CD8-YETL CAR was dependent on SRC kinase function. To test this possibility, we stimulated CD8-YETL expressing cells with anti-CD8 and waited for 1 minute for the response to be detected, before adding the SRC-family kinase inhibitor, PP2 (Fig. 3I). Following PP2 treatment, the calcium response rapidly declined, whereas the response continued to increase in the vehicle (DMSO)-treated cells. We interpret these data to indicate that lampreys have ITAMs that are both conserved and have stimulatory function in human cells, and a more divergent ITAM that is less potent in human cells.

### Characterization of two lamprey SYK-family kinases

The SYK family kinases SYK and ZAP-70 perform essential functions required for ITAM-dependent signaling. The tandem SH2 domains of SYK and ZAP-70 bind to doubly phosphorylated ITAMs, and active ITAM-bound SYK family kinases phosphorylate adaptor proteins, including Linker for activation of T cells (LAT), SH2 domain-containing leukocyte protein of 76 kDa (SLP-76, also known as Lymphocyte cytosolic protein 2, LCP2) and SLP-65 (also known as B cell linker, BLNK) [33, 34]. As noted above, we identified two SYK-family kinase genes through differential gene expression analysis of T-like vs. B-like cells. We have designated these two sea lamprey kinases as SYK/ZAP-70-like (SZL) (Fig. 2C, Supplemental Fig. 10A,B). In part this was due to phylogenetic analysis of amino acid sequences of SZL-1 and SZL-2 from sea lampreys and European brook lampreys (*Lampetra planeri*), together with SYK and ZAP-70 orthologs across jawed vertebrate phylogeny. This analysis revealed three major clusters (Fig. 4A), where jawed vertebrate SYK and ZAP-70 orthologs occupied one clade each, whereas the more divergent lamprey SZL-1 and SZL-2 sequences formed a third clade. These findings suggesting that the SZL kinases are a distinct group of SYK family kinases, consistent with previous phylogenetic analyses [35]. At the amino acid sequence level, lamprey SZL-1 and SZL-2 have the prototypical SH2-SH2-kinase domain core structure of SYK-family kinases (Supplemental Fig. 10). The kinase domains of SZL-1 and SZL-2 are largely conserved compared with human SYK and ZAP-70 (Supplemental Fig. 11). Furthermore, the SZL-1 and SZL-2 sequence alignments showed that their kinase domains have multiple basic residues, which is a conserved feature in jawed vertebrate ZAP-70 that is thought to contribute to an electrostatic mechanism that favors substrates with negatively charged residues, such as LAT and SLP-76 (Supplemental Fig. 11) [36].

**Figure 4.**
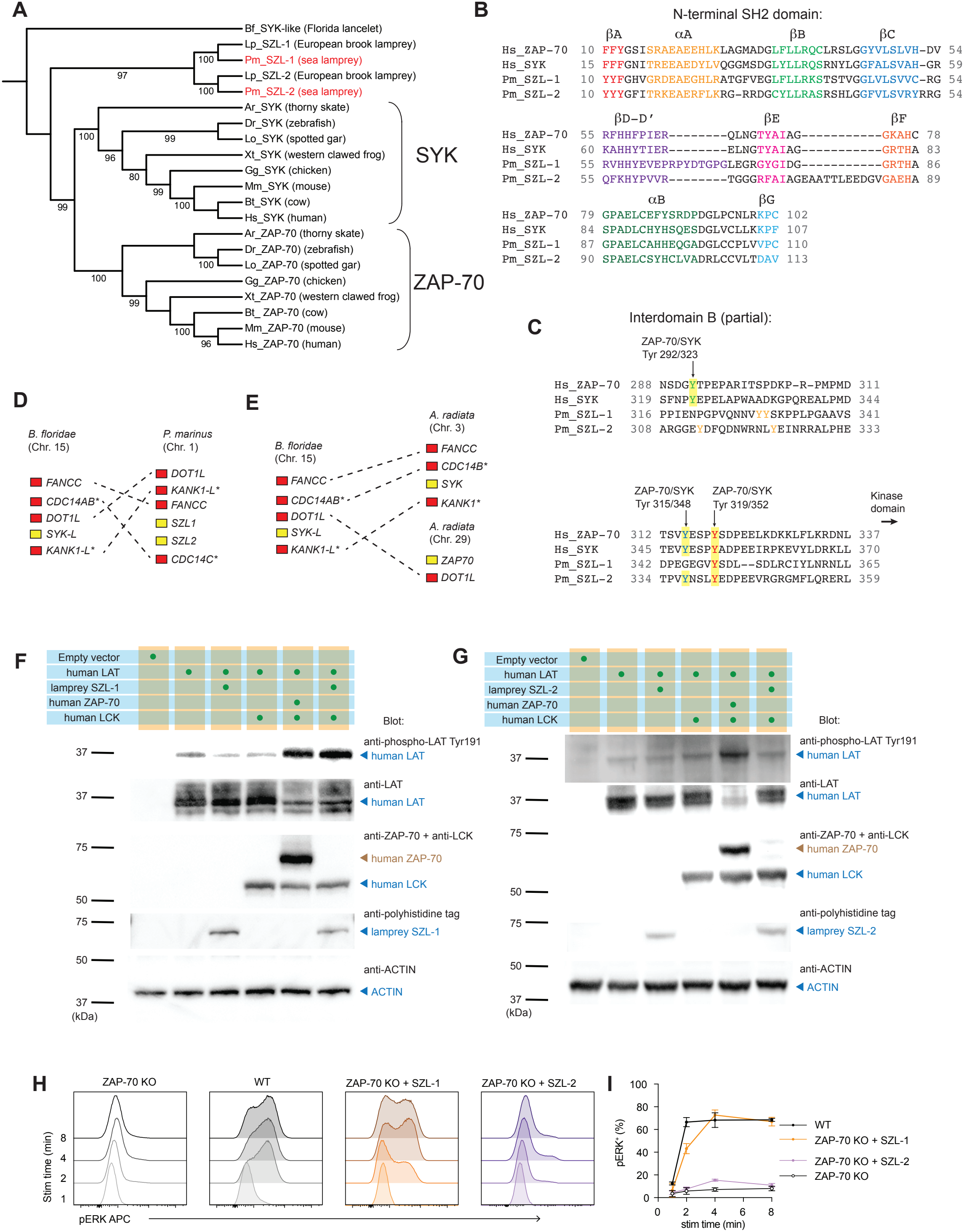
Identification of two SYK/ZAP-70-like (SZL) kinases in the sea lamprey. **A)** Phylogenetic tree is based on the amino acid sequence alignment of full-length SYK-family kinases from the indicated species. Numbers indicate the bootstrap support (%) for each branch point. Florida lancelet (*Branchiostoma floridae*); European brook lamprey (*Lampetra planeri*); sea lamprey (*Petromyzon marinus*); thorny skate (*Amblyraja radiata*); zebrafish (*Danio rerio*); spotted gar (*Lepisosteus oculatus*); western clawed frog (*Xenopus tropicalis*); red junglefowl/chicken (*Gallus gallus*); mouse (*Mus musculus*); cow (*Bos taurus*); human (*Homo sapiens*). A list of accession numbers for the amino acid sequences used in this analysis are listed in Table 5. **B)** Amino acid sequence alignment of the N-terminal SH2 domains of human SYK, ZAP-70 versus lamprey SZL-1 and SZL-2. The alpha helices and beta strands are indicated by alternating colors. **C)** Amino acid sequence alignment of a selected portion of Interdomain B regions of human SYK, ZAP-70 versus lamprey SZL-1 and SZL-2. Tyrosine residues of interest are highlighted in yellow. **D)** Summary of microsynteny analysis of the Florida lancelet *SYK-like* gene versus the sea lamprey *SZL1*, *SZL2* genes, and **E)** between Florida lancelet *SYK-like* vs. *SYK* and *ZAP70* genes from a representative jawed vertebrate, the thorny skate. **F,G)** Immunoblots are of whole cell lysates of transfected HEK293T cells. Cells were transfected with the indicated combinations of expression vectors encoding human LCK, human LAT, human ZAP-70, and either lamprey SZL-1 or SZL-2. Blots were probed with the indicated antibodies. Expected bands are indicated with arrowheads. **H)** Overlaid histograms show phospho-ERK staining at the indicated time points for WT and ZAP-70 KO Jurkat T cells, and ZAP-70 KO cells expressing lamprey SZL-1 or SZL-2. **I)** Graph shows the mean percentage of phospho-ERK^+^ cells +/-SEM over time for the indicated samples. Panels F,G, n = 2 independent experiments; panels H,I, n = 3 independent experiments.

Regarding the tandem SH2 domains, the C-terminal SH2 domains of lamprey SZL-1 and SZL-2 are largely conserved at the amino acid sequence level. However, the N-terminal SH2 domains are the least conserved, with each containing one significant insertion compared to human SYK and ZAP-70. Specifically, sequence analysis and structural models predict that the N-SH2 domain of lamprey SZL-1 has an elongated βD-D’ strand as compared to human ZAP-70 (Fig. 4B, Supplemental Fig. 12A) [37]. Based on its location, this insertion is unlikely to impact ITAM recognition. In contrast, lamprey SZL-2 is predicted to have a large insertion in the loop connecting strands βE and βF compared with human SYK and ZAP-70 (Fig. 4B, Supplemental Fig. 12A). This sequence difference in lamprey SZL-2 is not predicted to impact phosphotyrosine binding to the N-terminal SH2 (N-SH2) domain. However, the βE-F loop plays a critically important role in defining selectivity at the +3 residue downstream of phosphotyrosine [38]. Also in the phosphotyrosine +3 residue binding pocket, the N-SH2 domain of SZL-2 has an arginine (residue 104) in place of a conserved glycine in jawed vertebrate SYK-family kinases (Glycine 93 in human ZAP-70) and in lamprey SZL-1 (Fig. 4B, Supplemental Fig. 12B). These divergent features suggest that the N-SH2 domain of SZL-2 may have evolved distinct binding preferences at the phosphotyrosine +3 position, potentially shifting away from a preference for leucine or isoleucine. The precise nature of these changes in binding specificity will require further biochemical and structural analysis.

The SH2 domain linker (interdomain A) region in human ZAP-70 and SYK contain a tryptophan residue at position 131 in human ZAP-70 and 146 in human SYK that participates in an intramolecular interaction with the tyrosine residues in the SH2-kinase linker (interdomain B) to promote an autoinhibited conformation [39]. Strikingly, the residues in the corresponding Interdomain A position are leucine and tyrosine in lamprey SZL-1 and SZL-2, respectively (Supplemental Fig. 10). The SH2-kinase linker region of human SYK and ZAP-70 (interdomain B) is relatively unstructured compared with the tandem SH2 and kinase domains. Consistent with the relatively unstructured nature of this region, the N-terminal portions of Interdomain B in lamprey SZL-1 and SZL-2 have very little sequence similarity with the corresponding regions in human SYK and ZAP-70. However, there appears to be more sequence similarity between these four kinases in the C-terminal portion of interdomain B (Fig. 4C). Human ZAP-70 and SYK have a tyrosine at position 292 (in human ZAP-70) and 323 (in human SYK) that may function in a negative regulatory role in ZAP-70 [40]. Pm_SZL-2 has a tyrosine residue in a similar position and lamprey SZL-1 has two consecutive tyrosines further downstream. It is unclear whether these tyrosines perform homologous functions in lamprey SZL-1 and SZL-2. Both SZL-1 and SZL-2 appear to have a tyrosine residue that aligns with tyrosine 319/352 in human ZAP-70 and human SYK [39]. However, SZL-2 but not SZL-1 has a tyrosine that corresponds to tyrosine 315/348 in human ZAP-70/SYK, suggesting that the mechanisms regulating the autoinhibited conformation may be partially conserved (Fig. 4E). Overall, SZL-1 and SZL-2 share an overall core domain structure and several critically important sequence motifs, including the activation loop and some interdomain B tyrosine residues. Distinct features of lamprey SZL-1 and SZL-2 not found in jawed vertebrate SYK and ZAP-70 include the number and positions of the tyrosine residues in interdomain B. These sequence differences may influence where lamprey SZL kinases are post-translationally modified and how kinase function is conformationally regulated.

To investigate the evolutionary relationship between *SZL1*, *SZL2* genes and jawed vertebrate *SYK* and *ZAP70*, we performed microsynteny analysis of the genes located near jawed vertebrate *SYK* and *ZAP70*, compared to those located near the lamprey *SZL1*, *SZL2* genes. A single *SYK-like* (*SYK-L*) gene (LOC118431851) is present in the Florida lancelet (*Branchiostoma floridae*), an invertebrate chordate with evolutionary affinities to vertebrates [41]. In sea lampreys, *SZL1* and *SZL2* are both located on Chromosome 1, separated by one intervening gene. When we analyzed the 50 upstream and downstream genes of the lancelet *SYK-L* gene, and lamprey *SZL1*, and *SZL2* genes, we identified 4 common neighboring genes on both lists: *FANCC*, *DOT1L*, *KANK1-L*, and *CDC14AB-L* in lancelets, which is a homolog of *CDC14C-L* in lampreys (Fig. 4D). Our analysis of the genes upstream and downstream of lancelet *SYK-L* and thorny skate *SYK* and *ZAP70* genes revealed that out of the four genes that are located near lancelet *SYK-L* and lamprey *SZL1*, *SZL2*, three of those genes (*FANCC*, *KANK1*, *CDC14B*) are located near thorny skate *SYK*, whereas one gene (*DOT1L*) is located near the thorny skate *ZAP70* (Fig. 4E). An extended synteny analysis identified additional genes located near the lamprey *SZL-1* and *SZL-2*, some of which are located near jawed vertebrate *SYK* (e.g., *PTCH1*, *PLAA*), and others that are located near jawed vertebrate *ZAP70* genes (e.g., *RAD23B*) (Supplemental Fig. 13). We interpret these results to indicate that the lamprey *SZL1* and *SZL2* genes are less likely to be direct orthologs of either *SYK* or *ZAP70* in jawed vertebrates, and are more likely to be homologs derived from a different duplication of a common ancestral *SYK-L* gene.

### Functional characterization of lamprey SZL-1 and SZL-2

Based on the conserved electrostatic features of their kinase domains compared with human ZAP-70, we hypothesized that lamprey SZL-1 and SZL-2 could phosphorylate a known human ZAP-70 substrate, Tyrosine 191 in human LAT [42]. We co-transfected human embryonic kidney (HEK 293T) cells with mammalian expression vectors encoding human LCK and human LAT with either one of human ZAP-70, lamprey SZL-1, or lamprey SZL-2. In this experimental model system, human ZAP-70 is activated upon phosphorylation by LCK in a receptor-independent manner and phosphorylates LAT [43]. Immunoblotting analysis of transfected cell lysates revealed an increase in LAT Tyrosine 191 phosphorylation when co-expressed with lamprey SZL-1, and to a lesser extent, SZL-2 (Fig. 4F,G). Together, these results suggested that the functional capacity of lamprey SZL-1 to phosphorylate human LAT Tyrosine 191 is greater than that of lamprey SZL-2 in human cells. However, it is possible that human LCK does not activate lamprey SZL-2 robustly, or that SZL-2 expression or stability is more sensitive to expression in a heterologous cell line or at a higher temperature (37C), which is not typically experienced by lampreys.

We next investigated whether lamprey SZL-1 or SZL-2 could rescue the TCR signaling capacity of a human Jurkat T cell line deficient for ZAP-70. Whereas wild-type (WT) Jurkat T cells phosphorylate ERK in response to stimulation with anti-CD3 crosslinking antibodies, ZAP-70 knockout (KO) cells did not induce ERK phosphorylation (Fig. 4H,I). Expression of lamprey SZL-1 rescued the ERK phosphorylation response, consistent with the functional capacity of SZL-1 to phosphorylate human LAT in the HEK293 co-transfection studies (Fig. 4H,I). In contrast, ZAP-70 KO expressing lamprey SZL-2 exhibit very weak ERK phosphorylation in response to anti-CD3 treatment, suggesting that the functional capacity of SZL-2 is suboptimal in a human T cell line. Together, these data suggest that the functional capacity of SZL-1 is more compatible with the evolutionarily divergent human TCR signal pathway than SZL-2.

### SRC B subfamily kinases in lampreys

ITAM-dependent signal transduction in multiple immunoreceptor systems requires the function of SRC-family kinases (SFKs) to phosphorylate the two tyrosine residues within ITAMs, and to phosphorylate SYK-family kinases, thus promoting their full enzymatic activity. Two lamprey SFK genes annotated as *HCK-like* were identified through differential gene expression analyses (Fig. 2C), and subsequently two additional SFK genes were identified in a protein BLAST search of the sea lamprey genome. The predicted amino acid sequences of all four lamprey SFK genes exhibit the prototypical SH3-SH2-kinase domain core structure of SFKs (Supplemental Fig. 14A-D). A phylogenetic tree based on amino acid sequence alignments recapitulated the subdivision of SFKs into “A” and “B” subfamilies (Fig. 5A) [44]. Also included in this analysis were two Florida lancelet SRC kinase sequences, one of which was proposed to be a SRC “A/B” kinase [41], and the jawed vertebrate FYN-related kinases (FRKs).Two of the sea lamprey SFKs, LOC116955497 and LOC116945270, most closely aligned with jawed vertebrate SRCA kinases, whereas LOC116946671 and LOC116955526 aligned most closely with the SRCB kinases. Considering these alignment results, we designated LOC116955497 as SRCA-1, LOC116945270 as SRCA-2, LOC116946671 as SRCB-1, and LOC116955526 as SRCB-2. The SRCB kinases are predominantly expressed in hematopoietic cells in jawed vertebrates [45]. These results suggest that jawless vertebrates also have SRCB kinases that are expressed in lamprey blood cells.

**Figure 5.**
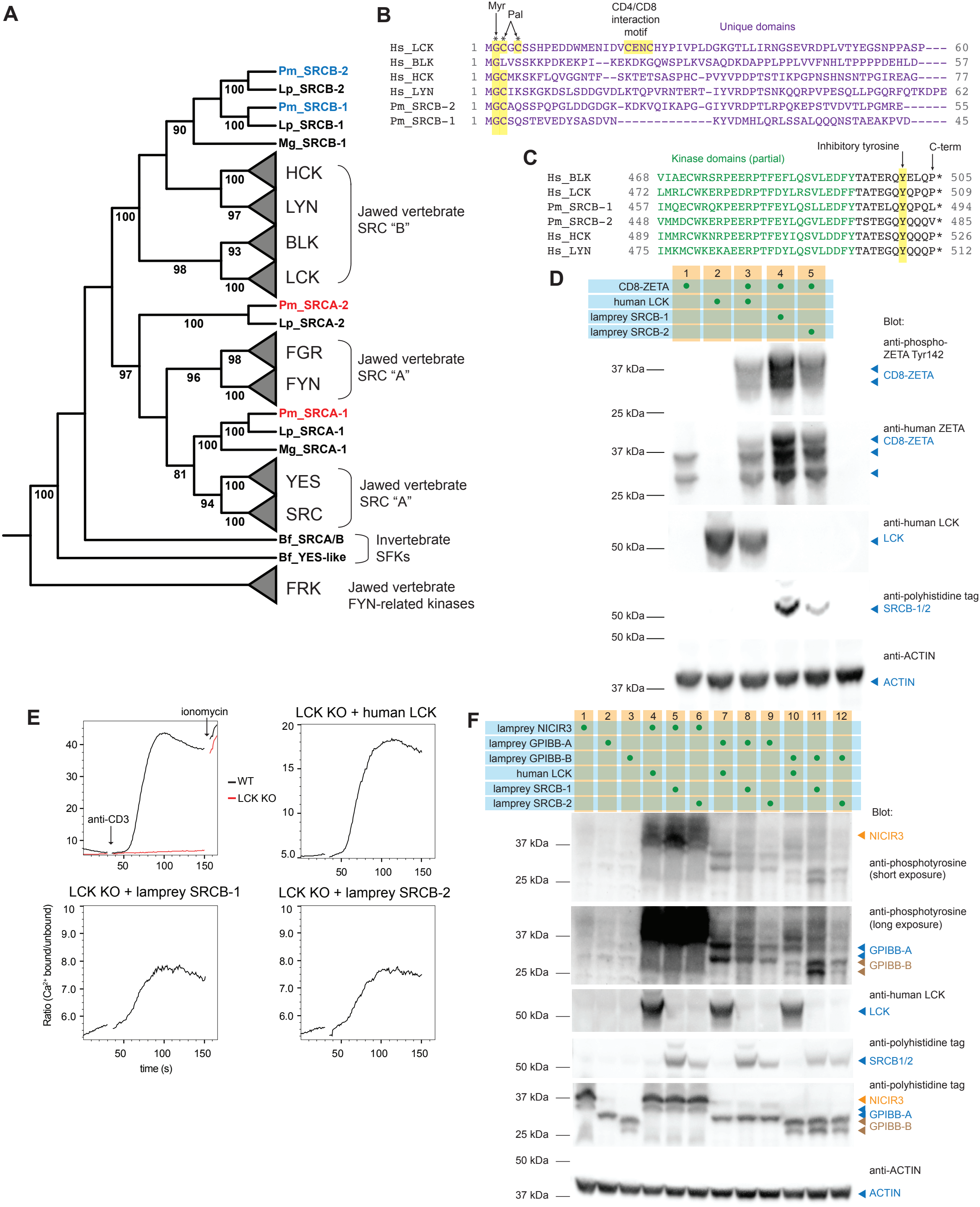
Lampreys have two SRCB kinases that can phosphorylate ITAMs. **A)** Phylogenetic tree derived from alignment analysis of full-length amino acid sequences of the indicated SRC-family kinases. Numbers indicate the bootstrap support (%) for each branch point. Pm, *Petromyzon marinus* (sea lamprey); Lp, *Lampretra planeri* (European brook lamprey; Mg, *Myxine glutinosa* (Atlantic hagfish). The sequences included in the collapsed arms of the jawed vertebrate SRC-family kinases come from the following species: thorny skate (*Amblyraja radiata*), zebrafish (*Danio rerio*), spotted gar (*Lepisosteus oculatus*), western clawed frog (*Xenopus tropicalis*), red junglefowl/chicken (*Gallus gallus*), mouse (*Mus musculus*), and human (*Homo sapiens*). Accession numbers for the sequences used in this analysis are listed in Table 6. **B)** Amino acid sequence alignment of the N-terminal unique domains for the indicated SRC-family kinases. Highlighted in yellow are conserved lipidation motifs and a CXXC motif unique to jawed vertebrate LCK. **C)** Amino acid sequence alignment of the C-terminal regions of the indicated SRC-family kinases. Highlighted in yellow is the C-terminal regulatory tyrosine residue. **D)** Immunoblots of whole cell lysates from HEK 293T cells transfected with the indicated expression vectors. Blots were probed with antibodies specific for the indicated epitopes. **E)** LCK KO Jurkat T cells were transfected with expression vectors encoding human LCK, lamprey SRCB-1, or lamprey SRCB-2. Histograms show the ratio of Ca^2+^ bound/unbound Indo-1 over time. Arrows indicate the time of treatment with anti-CD3 antibodies or ionomycin. **F)** Immunoblotting analysis of transfected HEK 293T cells. Cells were co-transfected with the indicated combinations of ITAM-containing proteins and SRC-family kinases. Whole cell lysates were probed with the indicated antibodies. The anti-phosphotyrosine blot was imaged two times and one short exposure and one long exposure image are shown. Number of experiments: Panels D,E, n= 3 independent experiments; panel F, n= 2 independent experiments.

Lamprey *SRCA1* and *SRCA2* transcripts were expressed in all cell clusters sampled in our single cell RNA-seq dataset, although *SRCA2* was detected in more cells (Fig. 2C, Supplemental Fig. 1C). In contrast, the lamprey SRCB kinases exhibited different expression patterns, in which *SRCB1* is predominantly expressed in T-like cells, whereas *SRCB2* is predominantly expressed in B-like and myeloid-like cells (Fig. 2C, Supplemental Fig. 1C). Considering that *SRCB1* and *SRCB2* are differentially expressed in T-like and B-like cells, we decided to focus on these kinases.

Due to the differential expression of *SRCB1* and *SRCB2* in T-like vs. B-like cells, we investigated the possibility that *SRCB-1* could be related to jawed vertebrate *LCK* and *SRCB2* to jawed vertebrate *LYN*. To address this question, we next analyzed amino acid sequence alignments of the N-terminal unique domains of the lamprey and jawed vertebrate SRC B kinases (Supplemental Fig. 15). Lamprey SRCB-1 and SRCB-2 have N-terminal Methionine-Glycine-Cysteine (MGC) motifs, where the glycine and cysteine residues are post-translationally myristoylated and palmitoylated, respectively [46]. Lamprey SRCB-1 and SRCB-2 each have N-terminal MGC motifs, suggesting that this motif is conserved between jawed and jawless vertebrates (Fig. 5B). This finding implies that lamprey SRCB-1 and -2 are lipid modified and membrane localized in cells. We next compared the SRCB-1 and SRCB-2 N-terminal unique domain sequences. A signature feature of jawed vertebrate LCK orthologs is the CXXC motif which associates with the co-receptors CD4 and CD8 [47, 48]. Lamprey SRCB-1 and SRCB-2 both lack this motif, implying that this motif is present only in jawed vertebrates (Fig. 5B, Supplemental Fig. 15). We next analyzed the C-terminal amino acid sequence motifs that include the C-terminal regulatory tyrosine residue. At their C-termini, SRCB-1 (QYQPQL) and SRCB-2 (QYQQQV) both have glutamine-rich motifs that are similar in sequence length and glutamine composition as the C-terminal motifs of the four human SRCB kinases (Fig. 5C).

### SRCB-1 and SRCB-2 are distinct from jawed vertebrate SRC B kinases

Lamprey *SRCB1* and *SRCB2* transcripts are differentially expressed in lamprey T-like and B-like cells (Fig. 2C), a pattern that parallels the differential expression of *LCK* and *LYN* in mammalian T and B cells. This raised the possibility that there could be an evolutionary relationship between lamprey *SRCB1* and jawed vertebrate *LCK*, or between *SRCB2* and jawed vertebrate *LYN*. We performed microsynteny analysis between the Florida lancelet *SRCA/B* gene, the *SRCB1* and *SRCB2* genes from two jawless vertebrates, and four representative jawed vertebrates. Of the genes that were located within the 50 genes upstream and downstream of the *SRCB1* gene in lampreys, distinct subsets of that list were located near jawed vertebrate ***LCK*** (*SMPDL3B*, *TMEM244*, *TRNAU1AP*, *PPP1R8*), ***LYN*** (*ATP6V1H*, *RGS20*, *PLAG1*), ***BLK*** (*MOXD1*, *MYT1L*, *RNASEH1*), and ***HCK*** (*ARHGAP18*) (Supplemental Fig. 16). To summarize these findings, genes that neighbor the lamprey *SRCB1* gene also neighbor each of the four jawed vertebrate SRCB genes, *LCK*, *BLK*, *HCK*, and *LYN*. Microsynteny analysis of the lamprey *SRCB2* gene revealed similar results, where the genes that neighbor the lamprey *SRCB2* gene are also located near each of the jawed vertebrate SRCB kinase genes and are not excusive to the genes that are located near *LYN*. For example, *FAM110B* and *TGS1* are located near lamprey *SRCB2* and jawed vertebrate ***LYN***, but *PINX*, *GCKR* are located near ***BLK***, *TM9SF4* is located near ***HCK***, and *MARCKSL1* is located near ***LCK*** (Supplemental Fig. 17). In light of these findings, we conclude that lamprey *SRCB1* and *SRCB2* are less likely to be direct orthologs of either *BLK*, *HCK*, *LCK*, or *LYN*. Rather, it appears that lamprey *SRCB1*, *SRCB2* emerged from an independent duplication of a common ancestral SRC-family kinase gene than the duplications that generated the jawed vertebrate SRCB kinase genes. These analyses suggest that *SRCB1* and *SRCB2* are members of a divergent clade of SRCB kinases that emerged in jawless vertebrates.

### Lamprey SRCB-1 and SRB-2 can phosphorylate ITAMs

In jawed vertebrates, ITAMs are known substrates of SRCB kinases. To test whether lamprey SRCB-1 and SRCB-2 can phosphorylate a characterized human ITAM, we co-transfected HEK293T cells with mammalian expression vectors encoding CD8-ZETA in addition to either lamprey SRCB-1 or SRCB-2, or human LCK as a positive control. Immunoblotting analysis with phosphorylation-specific antibodies revealed that lamprey SRCB-1 and SRCB-2 have the capacity to phosphorylate human ZETA chain Tyrosine 142, located within its C-terminal ITAM (Fig. 5D), indicating that the functional capacity of lamprey SRCB-1 and SRCB-2 to phosphorylate an ITAM is conserved. We hypothesized that expression of lamprey SRCB-1 and SRCB-2 would be sufficient to rescue the signaling capacity of an LCK-knockout (LCK KO) Jurkat human T cell line [49]. To test this hypothesis, we transfected LCK KO cells with mammalian expression vectors encoding lamprey SRCB-1, SRCB-2, or human LCK. WT Jurkat cells and reconstituted cells expressing human LCK exhibited robust calcium mobilization in response to anti-CD3 stimulation, whereas the non-transfected LCK KO cells exhibited a severely impaired calcium response (Fig. 5E). Strikingly, the cells expressing lamprey SRCB-1 or SRCB-2 did trigger increases in cytosolic Ca^2+^ following anti-CD3 stimulation, indicating that these kinases have the capacity to function within the human TCR signaling pathway.

We next hypothesized that lamprey SRCB-1 and SRCB-2 could phosphorylate the three candidate lamprey ITAMs identified so far in GPIBB-A, GPIBB-B, and NICIR3. To test this hypothesis, we co-expressed different combinations of SRCB kinases (human LCK, or lamprey SRCB-1, SRCB-2) with each of the three lamprey ITAM-containing proteins (GPIBB-A, GPIBB-B, NICIR3) in heterologous HEK 293T cells. Blotting of transfected cell lysates with pan-phosphotyrosine antibodies revealed bands corresponding to the molecular weights of GPIBB-A, GPIBB-B, and NICIR3 (Fig. 5F). The anti-phosphotyrosine signal intensity was increased when each of these proteins was co-expressed with a SRCB kinase as compared to the background signal. We interpret these results to suggest that lamprey ITAMs can be phosphorylated by lamprey SRCB kinases.

### Homologs of SRC kinase regulators CD45 and CSK in jawed and jawless vertebrates

The presence of SRCB kinases, SYK kinases, and ITAM-containing receptors in T-like and B-like cells supports a conceptual model where VLRs trigger a signal transduction pathway that resembles the signal transduction pathways activated by TCRs, BCRs, and other immune receptors in jawed vertebrates. Consistent with this model, we identified multiple lamprey homologs or signaling proteins that are known to be required for TCR and BCR signaling. These homologs include members of the SRC-, SYK-, and TEC-family kinases, in addition to homologs of adaptor proteins, guanine nucleotide exchange factors, and PLCγ (PLCG) enzymes (Supplemental Fig. 18). We first focused on homologs of PTPRC (also known as CD45) and CSK, which are regulators of the SRCB kinases in jawed vertebrate T and B cells. LOC116944884 corresponds to the sea lamprey receptor-type protein tyrosine phosphatase C-like (PTPRC-like) phosphatase, referred to here as lamprey CD45. In jawed vertebrates, CD45 is expressed by hematopoietic cells and one of its critically important functions is dephosphorylation of the C-terminal regulatory tyrosine residue in SRC-family kinases [50]. Lamprey *CD45* transcripts were detected in all of the peripheral blood cell clusters detected in our single cell RNA-seq dataset (Supplemental Fig. 18), a gene expression pattern that was also reported in an independent gene expression analysis of lamprey blood cells [51] and parallels the broad hematopoietic cell expression pattern of *CD45* in jawed vertebrates. The NCBI-annotated lamprey CD45 amino acid sequence (XP_075924918.1) is over 99% identical to a previously published sequence (Supplemental Fig. 19A) [52]. The amino acid sequence of the lamprey CD45 extracellular region is divergent and does not align with the extracellular regions of jawed vertebrate CD45 homologs. A phylogenetic tree based on amino acid sequence alignments of the phosphatase domains suggests that the jawed and jawless vertebrate homologs form separate clades (Supplemental Fig. 19B).

The intracellular region of lamprey CD45 is predicted to have two phosphatase domains, although it is not known if the N-terminal phosphatase (D1) domain is catalytically active and the C-terminal phosphatase (D2) domain is catalytically inactive, like the D1 and D2 domains of jawed vertebrate CD45 [53]. To investigate this possibility, we first performed an amino acid sequence alignment analysis of D1 and D2 domains from human and lamprey CD45, with four other human receptor-type tyrosine phosphatases that have tandem phosphatase domains (human PTPRK, PTPRM, PTPRZ, and PTPRG). One feature that is unique to jawed vertebrate CD45 D2 domains is a 19-amino acid long acidic loop motif that contains multiple serines that are substrates of casein kinase 2 and the presence of which is important for activation of TCR-triggered signaling in T cells (Supplemental Fig. 20) [54]. A motif of comparable length containing multiple acidic residues is also present in the D2 domain of lamprey CD45, suggesting that this motif is common to both jawed and jawless vertebrate CD45 homologs [55]. These alignments suggested that the signature phosphatase (PTP) motif in lamprey CD45 D1 domain (HCSAGVGRSG) is consistent with the consensus sequence (Supplemental Fig. 20). The catalytically inactive human CD45 D2 domain diverges from the consensus motif (HCRDGSQQTG), as does the lamprey CD45 D2 domain (HCSDASRTG). Three additional motifs that surround the phosphatase active site (KNRY, WPD, Q-loop) are conserved in the lamprey CD45 D1 domain, but are divergent in the D2 domain motif (Supplemental Fig. 20). Together, these amino acid sequence features suggest that the lamprey CD45 D1 domain is more likely to be catalytically active and that the D2 domain is more likely to be catalytically inactive.

We next analyzed model structures of the lamprey CD45 D1 and D2 phosphatase domains and compared these with the crystal structures of human CD45 D1 and D2 domains [56]. Although the D2 pseudophosphatase domain of human CD45 has a cysteine at position 1144, analogous to catalytic cysteine 828 in the active D1 (Supplemental Fig. 21A), its binding site is not capable of binding phosphotyrosine peptides. A conserved feature of the tyrosine phosphatase active site is a helix oriented so that its N-terminal partial-positive dipole withdraws electrons from the negatively-charged phosphate to promote hydrolysis. As the active-site is crowded and most amino acids are conformationally constrained by their side chains, a glycine residue (which has only a hydrogen at the side-chain position) is necessary for productive phosphotyrosine binding and catalysis (Supplemental Fig. 21B). D2 of human CD45 contains a bulky glutamine at this position, occluding the active site and preventing phosphotyrosine engagement (Supplemental Fig. 21C). In an AlphaFold3-generated model, the lamprey CD45 D1 and D2 domains appear to conserve these features, with similarly placed cysteine residues and α-helices. Moreover, the lamprey CD45 D1 domain has the conserved glycine at position 586 (Supplemental Fig. 21D), whereas lamprey CD45 D2 is substituted with serine, which similarly clashes with the phosphotyrosine binding site the helix N-terminus (Supplemental Fig. 21E). Future studies are needed to verify these predictions experimentally. However, these patterns suggest it is likely that lamprey CD45 preserves the phosphatase-pseudophosphatase domain structure that is present in jawed vertebrate CD45 orthologs.

To assess the potential evolutionary relationship between lamprey and jawed vertebrate *CD45* genes, we performed microsynteny analysis. When comparing the genes that neighbor *CD45* genes on their respective chromosomes in sea lampreys and Atlantic hagfish (*Myxine glutinosa*), we identified multiple common neighboring genes. One subset of these common neighboring genes was present only in the jawless vertebrates, including *PIN1* and *UBL5/UBL5-L*, whereas another subset was present in both jawed and jawless vertebrates, including *ATP6V1G3* and *CAMPSAP2* (Supplemental Fig. 21E). The presence of multiple common neighboring genes adjacent to the jawed and jawless vertebrate *CD45* genes suggests that these homologs are derived from a common ancestral gene.

In jawed vertebrates, the tyrosine kinase C-terminal SRC kinase (CSK) performs a critically important inhibitory function through phosphorylation of the C-terminal regulatory tyrosine residue in SRC-family kinases [57]. We identified a lamprey *CSK-like* transcript that was detected in all of the leukocyte cell clusters (Supplemental Fig. 18). The lamprey CSK amino acid sequence is predicted to encode SH3, SH2, and kinase domains without a C-terminal regulatory tyrosine, similar to human CSK (Supplemental Fig. 22A, B). A phylogenetic tree derived from amino acid sequence analysis of CSK homologs from multiple species indicated that lamprey and hagfish CSKs are more divergent than the jawed vertebrate CSK homologs (Supplemental Fig. 23A). To investigate the potential evolutionary relationship between lamprey *CSK* and the jawed vertebrate *CSK* orthologs, we performed microsynteny analysis of the genes that neighbor the *CSK* homolog genes in representative jawed and jawless vertebrates. We first compared the genes that are located near *CSK* in sea lampreys and hagfish. The genomic location of *CSK* in the Atlantic hagfish (*Myxine glutinosa*) genome is not fully resolved, so we analyzed the brown hagfish (*Eptatretus atami*) *CSK* gene. Several genes are located near *CSK* only in lampreys and hagfish, including Golgi phosphoprotein 3 (*GOLPH3*) and cell migration-inducing and hyaluronan-binding protein (*CEMIP*)-like genes (marked in blue, Supplemental Fig. 23B). There are additional genes near lamprey *CSK*, including Protein Tyrosine Phosphatase Non-Receptor Type 9 (*PTPN9*) and alpha kinase 3 (*ALPK3*) that are also located near *CSK* in all four of the jawed vertebrates analyzed here (marked in green, Supplemental Fig. 23B). Together the recurrence of genes near *CSK* in lampreys and jawed vertebrates suggested that the lamprey *CSK* gene is evolutionarily related to the *CSK* genes found in jawed vertebrates. Analysis of a *CSK* gene in lancelets (*B. floridae*) revealed several genes, such as *MYO9*/*MYO9*-like, *COPS2* and *MUCL2* that are also located near *CSK* genes in lancelets and jawed vertebrates (marked in orange, Supplemental Fig. 23B). In sum, we interpret these findings to indicate that the *CSK* genes in jawed and jawless vertebrates are evolutionarily related and derived from a common ancestral gene.

### Homologs of SLP-76/SLP-65/CLNK adaptors in lampreys

In jawed vertebrates, SYK-family kinases phosphorylate the adaptor proteins LAT, SH2 domain-containing leukocyte phosphoprotein of 76 kDa (SLP-76) (also known as LCP2), SLP-65 (also known as BLNK), and Cytokine-dependent hemopoietic cell linker (CLNK, also known as MIST) [58, 59]. These proteins have multiple protein-binding motifs and mediate the formation of multi-protein complexes that are necessary to activate downstream signal transduction in jawed vertebrate hematopoietic cells. In a differential gene expression analysis of single cell RNA-seq data, we identified three genes that resemble SLP-76/SLP-65/CLNK (SLP-like) family protein. LOC116947162 (*SLP1*) was predominantly expressed in T-like cells, whereas LOC116941236 (*SLP2*) and LOC116941513 (*SLP3*) were predominantly expressed in B-like and myeloid-like cells (Supplemental Fig. 18). The lamprey *SLP1* and *SLP3* sequences have not yet been described, but the *SLP2* sequence is similar to a *SLP-65*/*BLNK*-like gene described in arctic lampreys (Supplemental Fig. 24A-C) [60]. The sea lamprey SLP-like proteins share some key features with their jawed vertebrate homologs, including multiple tyrosine residues in their N-terminal regions, central proline-rich regions, and C-terminal SH2 domains. The SH2 domain sequences are the most conserved between the lamprey and human SLP proteins (Supplemental Fig. 25A). Conversely, the non-SH2 domain regions are generally not well conserved at the amino acid sequence level between the lamprey and human homologs, suggesting that these regions lack complex secondary or tertiary structure and as a result, there is less selection pressure for sequence conservation. However, lamprey SLP-1, SLP-2, and SLP-3 contain twelve, seven, and two YxxP motifs, respectively. The presence of multiple YxxP motifs is conserved in human SLP-76 and SLP-65, which have three and five YxxP motifs, respectively [58]. When phosphorylated in mammalian T and B cells, these motifs recruit VAV, NCK, TEC kinases, and PLCG. Manual alignment of the N-terminal tyrosine-containing sequences of human and lamprey SLP family sequences suggests that there are some similarities in the spacing of the first two to four YxxP motifs (Supplemental Fig. 25B). It is not clear how many of the YxxP motifs in lamprey SLP-1 and SLP-2 are phosphorylated or whether they engage in protein-protein interactions. In support of the concept that these motifs are SYK-family kinase substrates, a majority of the lamprey SLP-1-3 YxxP motifs are preceded by an acidic residue (aspartic acid or glutamic acid), which is present in most jawed vertebrate ZAP-70 substrates [36]. The central regions of all three lamprey SLP proteins are relatively enriched for proline residues, similar to the central proline-rich regions in jawed vertebrate SLP-76, SLP-65, and CLNK. The precise boundaries of these regions and their capacity to recruit other signaling proteins is not known. Future work is needed to identify the necessary motifs and their intermolecular interactions. A phylogenetic tree generated based on the amino acid sequences recapitulated three separate clades for SLP-76, SLP-65, and CLNK within the jawed vertebrate sequences (Supplemental Fig. 25C). The three lamprey SLP-1, SLP-2, and SLP-3 sequences were located in separate clades as the jawed vertebrate homologs, suggesting that the lamprey SLP adaptors are not direct orthologs of jawed vertebrate SLP-76, SLP-65, or CLNK.

An important unresolved question is whether sea lampreys have an adaptor protein homologous to jawed vertebrate Linker for activation of T cells (LAT). We have not yet identified a gene resembling LAT in the sea lamprey reference genome. It is possible that future studies may identify a LAT homolog, or alternatively, LAT may not be present in jawless vertebrates.

To assess the potential evolutionary relationship between the lamprey and jawed vertebrate SLP-family adaptor protein genes, we performed microsynteny analysis. In contrast to the pattern detected for *CSK*, there are multiple family members with overlapping lists of common neighboring genes. First, to establish that the jawed and jawless *SLP*-family genes are evolutionarily related, we searched the genes located near lamprey *SLP1*, *SLP2*, and *SLP3*, to identify common neighboring genes across species. This analysis revealed that the lamprey *SLP2* gene is located near multiple genes that are also situated near jawed vertebrate *SLP65* (*BLNK*) genes, including *CCNJ*/*CCNJ-like* and *MARCH5* (Supplemental Fig. 26). However, there are two additional genes that are located near *SLP2* in lampreys (*WDR1-L* and *SHROOM3)*, that are near the jawed vertebrate *CLNK* genes. Our interpretation of these findings is that the lamprey *SLP2* gene is not likely to be a direct ortholog of either *SLP76*, *SLP65*, or *CLNK* in jawed vertebrates, but rather is more likely to be a homolog derived from a common ancestral gene. Microsynteny analysis of the lamprey *SLP1* gene reveals a comparable split pattern, where *BOD1-like*, which is also located near *SLP1* and jawed vertebrate *CLNK* genes, and *SIL1* and *NPM1*/*NPM1-L* are located near the *SLP1* in lampreys and the *SLP76* genes in jawed vertebrates. The evolutionary relationship between lamprey and hagfish *SLP3* genes and jawed vertebrate *SLP*-family genes is less clear. Of note, none of the three Atlantic hagfish homologs has a pattern of neighboring genes that resembles the genes surrounding the sea lamprey *SLP1* gene. Rather, hagfish have two SLP-like homologs located on Chromosome 3, designated *SLP2A* and *SLP2B*, which may have emerged as a result of a local gene duplication that did not occur in lampreys. Microsynteny analysis suggests that hagfish *SLP1* and *SLP2* are most closely related to the lamprey *SLP2* gene and to a lesser extent, jawed vertebrate *SLP65*, *SLP76*, and *CLNK* (Supplemental Fig. 26). Lamprey *SLP3* and thorny skate *SLP76* are both located near *RAB23-like* genes, whereas hagfish *SLP3* and human *SLP76* are located near *FAM200C-like/FAM200C*, suggesting perhaps a more distant relationship between these genes. These findings suggest that the evolution of *SLP*-family genes differed not only between jawed and jawless vertebrates, but also within the jawless vertebrates as well.

To trace the evolutionary relationship of the *SLP*-family genes to an invertebrate, we analyzed the genes near a *SLP76-like* gene in Florida lancelets. This analysis revealed a group of genes that could be found near *SLP*-family genes in an invertebrate, jawless and jawed vertebrates (genes marked in red, Supplemental Fig. 26), genes that are located near the lancelet *SLP-like* gene and jawless vertebrates (marked in brown, Supplemental Fig. 26), and genes that are found near the lancelet and jawed vertebrate *SLP*-family genes (marked in orange, Supplemental Fig. 26). Together, these analyses suggested that the jawed and jawless vertebrate *SLP*-family genes are derived from a common ancestral gene, but that the jawed and jawless homologs were derived from different duplications of the ancestral gene.

### TEC kinases

In jawed vertebrates, the TEC family kinases perform an important function in hematopoietic cells to phosphorylate the enzyme Phospholipase Cγ (PLCG) in response to immunoreceptor stimulation [61]. We identified two TEC kinases in sea lamprey blood cell transcriptomes: LOC116943693 (*TEC1*) which is expressed by T-like and monocyte-like cells; and LOC116953331 (*TEC2*) which is expressed by B-like and myeloid-like cells (Supplemental Fig. 18). These are similar at the amino acid sequence level as two *TEC-like* genes previously described in arctic lampreys (Supplemental Fig. 27A,B) [62, 63]. Phylogenetic analysis of the amino acid sequence alignments suggested that lamprey TEC1 and TEC2 are more closely aligned with jawed vertebrate BTK and ITK and less so with TEC and TXK (Supplemental Fig. 27C). Sequence alignment analysis revealed that TEC1 and TEC2 are predicted to have Pleckstrin homology (PH), SH3, SH2, and kinase domains as well as proline-rich regions located between the PH and SH3 domains (Supplemental Fig. 28) [64, 65]. This domain arrangement is conserved in human BTK, ITK, and TEC kinases and more divergent compared to human BMX and TXK.

Microsynteny analysis of the lamprey *TEC1*, *TEC2* genes revealed a complex evolutionary history that is parallel, but not identical to the jawed vertebrate TEC-family kinases. Lamprey *TEC1* is neighbored by a group of genes including *NIPA2-L*, *GABRA5-L*, *GABRB5-L*, and *SLAIN2-L* (Supplemental Fig. 29). Homologs of these genes are also located near the jawed vertebrate *BTK*, *ITK* and *TEC/TXK* loci, with *NIPA/NIPAL1* located near *BTK* and *TEC/TXK*, whereas *GABRA2-L*, *GABRG1*, and *SLAIN2* are located near *TEC/TXK* in jawed vertebrates. These findings suggest that lamprey *TEC1* is less likely to be an ortholog of any jawed vertebrate *TEC* kinase, but rather is more likely to be a homolog derived from a common ancestral *TEC-like* gene. Similarly, lamprey *TEC2* is neighbored by the *NFXL1* and *CYFIP2* genes in sea lampreys and brown hagfish (*E. atami*) (Supplemental Fig. 29). *CYFIP2* is located near the *ITK* gene in jawed vertebrates and *NFXL1* is located near *TEC/TXK*, again suggesting that lamprey *TEC2* is likely a homolog derived from a common ancestral *TEC-like* kinase gene.

### VAV family guanine nucleotide exchange factors

In jawed vertebrates, the VAV protein family has an important catalytic function as guanine nucleotide exchange factors (GEFs) for RHO GTPases and non-catalytic scaffold functions that promote PLCG activation [66]. *VAV*-like gene homologs are also present in the sea lamprey genome and peripheral blood leukocyte transcriptomes. Two *VAV-like* (*VAVL*) genes were identified, LOC116944867 (*VAVL1*) (Supplemental Fig. 30A,B), which is similar in sequence to a *VAV* homolog previously identified in arctic lampreys (*L. camtschaticum*) [67], and LOC116953091 (*VAVL2*) which has not been described. Expression of *VAVL1* is in multiple cell clusters including T-like, B-like, and myeloid-like cells, whereas *VAVL2* is predominantly expressed in T-like cells (Supplemental Fig. 18). A phylogenetic tree based on amino acid sequence alignments suggests that the lamprey VAV-like proteins are divergent compared to jawed vertebrate VAV1-3 (Supplemental Fig. 30C). The amino acid sequences of both lamprey VAV-like homologs suggest that they each have Calponin homology, DBL homology, Pleckstrin homology, two SH3 domains, and an SH2 domain arranged in the same order as in the jawed vertebrate VAV1-3 proteins (Supplemental Fig. 31). Furthermore, the lamprey VAVL1 and VAVL2 proteins are predicted to have three conserved tyrosine residues within its acidic region that can be phosphorylated in jawed vertebrates [68].

The pattern found in microsynteny analysis suggests that lamprey *VAVL1* and *VAVL2* are homologs of jawed vertebrate *VAV1-3* genes and that they are less likely to be direct orthologs. For example, the lamprey *VAVL1* gene is located near *PIN1*, *PAPPA1-L*, and *NTNG1-L* on chromosome 22 in sea lampreys (Supplemental Fig. 32). In jawed vertebrates, *PIN1* is located near *VAV1*, *PAPPA1* is located near *VAV2*, and *NTNG1-like* is located near *VAV3*. Together, these findings suggest that lamprey *VAVL1* and the jawed vertebrate VAV genes emerged through independent duplications of a common ancestral *VAV-like* gene. Similarly, lamprey *VAVL2* is neighbored by *PAPPA1-L* and *NTNG2-L* genes, whereas *PAPPA1* is located near jawed vertebrate *VAV2* in thorny skates and spotted gars, and *NTNG1-L* is located near *VAV3* in all four of the jawed vertebrates analyzed. Together, these findings suggest that the lampreys have evolutionarily distinct VAV homologs.

### GRB2-like adaptors

GRB2-family adaptor proteins are non-enzymatic proteins that promote antigen receptor signaling through recruitment of proteins to LAT-containing molecular complexes [69]. We identified two lamprey *GRB2*-like (*GRB2L*) sequences in the sea lamprey genome and transcriptome (Supplemental Fig. 33A, B). Both LOC116956114 (*GRB2L1*) and LOC116951561 (*GRB2L2*) are expressed in multiple cell clusters at the RNA level (Supplemental Fig. 18). Amino acid sequence alignment analysis suggests both lamprey homologs are more similar to jawed vertebrate GRB2 than GRAP or GRAP2 (Supplemental Fig. 33C). Each has a relatively short linker region connecting their SH2 and C-terminal SH3 domains, as opposed to the extended linker present in human GRAP2 (also known as GADS) (Supplemental Fig. 34) [70]. Microsynteny analysis revealed that the pattern of genes neighboring the lamprey *GRB2L1* and *GRB2L2* genes overlaps with the neighboring genes near the jawed vertebrate *GRB2*, *GRAP*, and *GRAP2* genes. For example, the lamprey *GRB2L1* gene is neighbored by *RAB37-L*, which is also located near jawed vertebrate *GRB2*, *TRAF7* (located near *GRAP*), and *JOSD1* (located near *GRAP2*) (Supplemental Fig. 35). This pattern suggests that there may not be an exclusive evolutionary relationship between the lamprey *GRB2L1* (or *GRB2L2*) with either one of *GRB2*, *GRAP*, and *GRAP2* in jawed vertebrates. Instead, these findings suggest that lamprey *GRB2L1* and *GRB2L2* are homologs derived from a common ancestral *GRB2*-like gene.

### Lamprey homologs of PLCG enzymes

Lastly, we identified two lamprey PLCG-like (*PLCGL*) genes that have not been described: LOC116945727 (*PLCGL1*) and LOC116957023 (*PLCGL2*) (Supplemental Fig. 36). In jawed vertebrate hematopoietic cells, PLCG homologs PLCγ1 (PLCG1) and PLCγ2 (PLCG2) hydrolyze phosphatidyl 4,5-bisphosphate (PIP2) to generate diacyl glycerol and inositol 1,4,5-trisphosphate, a critically important second messenger molecules that activate multiple downstream pathways, including Ca^2+^-dependent transcriptional responses and protein kinase activation [71]. At the amino acid sequence level, each has a predicted split Pleckstrin homology (PH) domain characteristic of PLCG enzymes, with two halves separated by two SH2 domains and an SH3 domain (Supplemental Fig. 37) [71]. A phylogenetic tree based on amino acid sequence alignments suggests that the jawless vertebrate PLCGL-1 and PLCGL-2 homologs are more similar to each other than the more distantly related jawed vertebrate PLCG1 and PLCG2 (Supplemental Fig. 38A). Microsynteny analysis suggests that the lamprey *PLCGL1* gene shares several neighboring genes with jawed vertebrate *PLCG1*. For instance, *TOP1-L* and *MAFA* are located near the lamprey *PLCGL11* gene, whereas similar genes *TOP1MT/TOP1* and *MAFA/MAFB* genes were located near the jawed vertebrate *PLCG1* genes (Supplemental Fig. 38B). Moreover, the lamprey and hagfish *PLCGL2* genes are neighbored by the *CMIP* and *BANP*, which are also located near all four of the jawed vertebrate *PLCG2* genes. At the transcript level, lamprey *PLCGL1* is predominantly expressed in B-like and myeloid-like cells, whereas lamprey *PLCGL2* is predominantly expressed by T-like cells (Supplemental Fig. 18). Interestingly, these microsynteny analyses suggested that lamprey *PLCGL1*, which is expressed by B-like and myeloid-like cells, appears to be more closely related to jawed vertebrate *PLCG1*, which is predominantly expressed in T cells. Conversely, lamprey *PLCGL2* which is expressed in T-like cells, appears to be more closely related to jawed vertebrate *PLCG2*, which is expressed in jawed vertebrate B cells and myeloid cells. Together, these findings suggested that the expression pattern of *PLCG1* and *PLCG2* homologs is different in jawed versus jawless vertebrates.

Taken together, our analyses of amino acid sequences, transcript expression patterns, and microsynteny suggest that lamprey T-like and B-like cells express homologs multiple protein families that are critically important for TCR and BCR signal transduction (Supplemental Fig. 39). In some instances, lampreys appear to express more closely related homologs of their jawed vertebrate counterparts (*CSK*, *PLCGL1*, *PLCGL2*). However, lampreys also express homologs of kinases (*SRCB1-2, SZL1-2, TEC1-2*), GEFs (*VAVL1-2*), and adaptors (*SLP1-3*, *GRB2L1-2*) that are similar in sequence but more distantly related.

### Expression of *GP1BBB* is required for a repertoire of diverse *VLRB* clonotypes

According to our conceptual model, VLRs are dependent on ITAM-containing GPIBB-A or GPIBB-B receptors for signal transduction. A prediction based on this model is that the absence of GPIBB-A or GPIBB-B would disrupt formation of complete VLRA or VLRB receptor complexes and thus severely impair VLR signaling. Furthermore, downstream cellular processes responsive to VLR signaling, including cell survival, could also be impaired. Each B-like cell expresses a distinct monoallelic *VLRB* variable region assembly [6, 10, 72], so *VLRB* clonotype diversity would correlate with the size of the B-like cell population. Consistent with this concept, previous studies showed that deletion of the cytidine deaminase 2 (*CDA-2*) gene, encoding an enzyme required for *VLRB* variable region assembly, resulted in the absence of assembled *VLRB* genes in European brook lampreys (*L. planeri*) [73].

We hypothesized that ablation of the *GP1BBB* gene would perturb B-like cell development or survival, which would ultimately result in a smaller B-like cell population and therefore, fewer distinct *VLRB* clonotypes in lampreys. To test this hypothesis, we designed two single guide RNAs (sgRNAs) to target the *GP1BBB* gene using Crispr/Cas9. The target regions were located within the C-terminal leucine rich repeat capping motif (LRRCT) with the rationale that disruption of this invariant motif would perturb the structure and function of the receptor (Fig. 6A). A mixture of Cas9-sgRNA ribonucleoproteins (Cas9-RNPs) was injected into sea lamprey zygotes prior to first cleavage and the resulting larvae were grown to 80 days post-fertilization, when genomic DNA and whole-animal RNA were harvested. Two sets of nucleotide sequence data were generated. The first was PCR amplicons encompassing the sgRNA targeting sites in the *GP1BBB* gene, using nested primers in two sequential PCR reactions (Fig. 6A). The second set of sequence data was derived from PCR amplicons of the *VLRB* variable/diversified region, with whole animal cDNA serving as the template (Fig. 6B). Nucleotide sequence analysis of *GP1BBB* PCR amplicons revealed five animals with extensive biallelic nucleotide deletions and insertions. As a result of Cas9-RNP injection in zygotes, the mutant larvae were F_0_ mosaics with multiple mutations occurring within a single animal, throughout embryonic cleavage. Analysis of 400 randomly sampled *GP1BBB* amplicon sequences from four of the five mutant animals showed no detectable wild-type *GP1BBB* sequences, whereas the fifth animal retained a small fraction (0.50%) of wild-type sequence (Fig. 6C). Multiple mutations were detected and binned into the following categories: sequence deletions, insertions, introduction of premature stop codons, and shifted reading frames. Most mutant sequences had deletions and resulted in frameshifts (Fig. 6C). Together, these results indicated that targeting with this approach resulted in mutation of *GP1BBB* in sea lamprey larvae.

**Figure 6.**
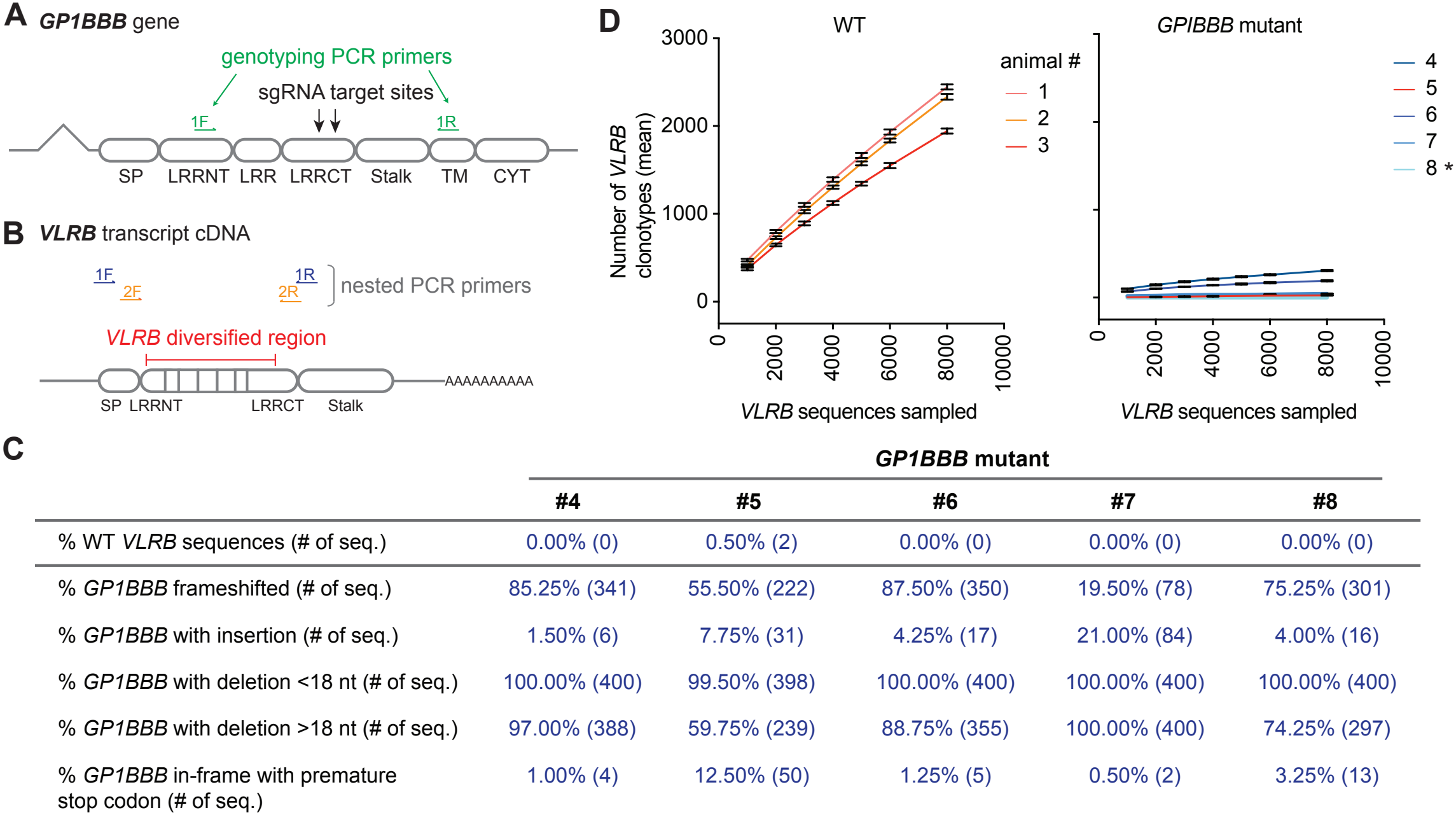
The ITAM-containing receptor GPIBB-2 is required for a diverse repertoire of VLRB clonotypes. **A**) Cartoon shows the lamprey *GP1BB2* gene locus and location of the two Cas9-sgRNA target sites within the LRRCT coding region and the positions of the primers used for genotyping. Also shown are the locations of two genotyping PCR primers, 1F and 1R. Cas9-RNPs were injected into fertilized sea lamprey eggs and larvae were grown to 80 days post-fertilization. Whole animal genomic DNA and RNA were collected for analysis. **B**) Cartoon shows schematic of *VLRB* transcripts. The region indicated in red brackets indicates the VLRB diversified region. Blue and orange arrows represent the locations of nested PCR primers used to generate *VLRB* PCR amplicons that were analyzed by nucleotide sequencing. **C**) Genomic DNA was analyzed by PCR and amplicon sequencing. Four hundred randomly selected *GP1BB2* amplicon sequences were analyzed for each of the mutant animals. The top row of the table indicates the frequency (and number of sequences in parentheses) of WT *VLRB* sequences detected. Wild-type sequence was defined as having ≥ 99% nucleotide sequence identity throughout the amplicons, without indels, frameshifts, or introduction of a premature stop codon. The remaining rows show the frequencies (and total numbers) of the indicated types of mutation detected within the *GP1BB2* PCR amplicons. Frameshift refers to the reading frame at the end of the analyzed sequence, thus eliminating the transmembrane and cytoplasmic regions, if shifted. Large deletion indicates loss of 18 or more nucleotides. Categories can overlap and do not sum to 100%. **D)** *VLRB* cDNA sequences from three WT animals and five *GP1BB2* mutant animals were amplified by sequential PCR reactions using the nested primers shown in panel B. A total of 2000, 4000, 6000, or 8000 amplicons were randomly sampled without replacement from each of the conditions and the numbers of distinct *VLRB* clonotypes was determined by sequence clustering at ≥ 99% nucleotide sequence identity to account for sequencing errors and polymorphisms using CD-HIT-EST [101, 103]. Line graphs show the mean number of *VLRB* clonotypes +/-standard deviation. Asterisk indicates that for mutant animal #8, assembled *VLRB* sequences were not detected.

We next analyzed PCR amplicons of *VLRB* cDNA spanning the region from the LRRNT across the diversified region to the LRRCT, to assess *VLRB* clonotype diversity. Sequences were analyzed by quantifying the number of distinct VLRB clonotypes, which were identified by clustering amplicon sequences with ≥ 99% nucleotide identity. Rarefaction analyses performed on a variable number of *VLRB* sequence samplings (from 1000 to 8000 without replacement) indicated that the number of distinct VLRB clonotypes is reduced in the *GP1BBB* mutants compared with wild-type controls, with one mutant (animal #8) having undetectable levels of assembled *VLRB* sequences (Fig. 6D). These results indicate that mutation of *GP1BBB* results in a severe reduction in the diversity of the VLRB repertoire. This result could reflect perturbed *VLRB* gene assembly and/or survival of B-like cells that productively assembled *VLRB* genes.

## Discussion

The major goal of this study was to identify the components of VLR receptor complexes and their signaling mechanisms, thus providing new insights into how an alternative immune system triggers adaptive immune responses. Here, we identified three core components that comprise ITAM-based signaling mechanisms in B-like and T-like cells: SRCB kinases, SYK-family kinases, and ITAM-containing transmembrane proteins. These studies outline how structurally distinct antigen receptors from jawed and jawless vertebrates converge upon similar downstream signal pathways.

### Platelet glycoprotein receptor usage in jawed versus jawless vertebrates

It has been proposed that the lamprey VLR genes and jawed vertebrate *GPIBA* genes descended from a common ancestral LRR receptor gene [74]. A common feature of GPIBA and VLRs is an extended loop in their respective LRRCT motifs which is uncommon among LRR-type receptors. This potential evolutionary link is consistent with a conceptual model where VLRs, like GPIBA, can associate with GPIBB and GP9 subunits to form a signaling-competent receptor complex. A very recent study identified homologs of GPIBB and GP9 in the arctic lamprey, and predicted how these receptors could associate with VLRB using structure models [75]. Future studies are required to experimentally determine how each of the subunits assemble into a functional receptor complex. We found that lamprey VLRA, VLRB, GPIBB-A, B, C, and GP9-A, B each have a single cysteine residue in their respective juxtamembrane stalk regions, which differs from their human counterparts. Therefore, it is plausible that disulfide bonds between VLRs, GP9-A,B, and GPIBB-A,B could occur between their extracellular stalk regions. Interactions between extracellular regions would be compatible with our current understanding of the membrane-tethered form of lamprey VLRB, which is GPI-anchored and lacks transmembrane or cytoplasmic regions to facilitate protein-protein association [6, 7]. However, it remains to be determined what the stoichiometry is for the VLRA/B, GP9-A/B, and GPIBB-A/B subunits. It is also noteworthy that lamprey *GP1BBC* transcripts are highly expressed in thrombocyte-like cells and is co-expressed with lamprey *GPIBA*, and *GP9-A*. We speculate that lamprey thrombocyte-like cells may express a receptor complex comprised of GPIBA, GPIBB-C, and GP9-A, resembling the mammalian GPIBA-GPIBB-GP9 platelet receptor. Furthermore, these findings suggest that jawless vertebrates exhibit a broader diversity of platelet glycoprotein-type receptors than jawed vertebrates.

### Parallel antigen receptor signal pathways in B/B-like and T/T-like cells

Generally, TCRs and BCRs in jawed vertebrates trigger signals that can be organized in pathways that share a similar overall organization, but are comprised of some proteins that are common to both cell types (e.g., CD45, CSK), and others that are cell type-specific homologs (e.g., SYK vs. ZAP-70). A major finding of this study was the identification of a similar parallelism between lamprey T-like and B-like cells, which differentially express GP9 and GPIBB receptors, SRC, SYK, and TEC kinases, SLP-like adaptors, VAV-like GEFs, and PLCγ-like enzymes. Strikingly, the lamprey homologs of SRCB kinases, SYK kinases, TEC kinases, SLP-76 family adaptors, and VAV-like GEFs appear unlikely to be orthologs of their jawed vertebrate counterparts. The parallel arrays of signaling proteins currently expressed by jawed and jawless vertebrates may have emerged after the lineages diverged approximately 500 million years ago and subsequently underwent different genome duplication events. Recent studies suggest that a whole genome duplication event (1R_v_) occurred before the jawed-jawless vertebrate lineages diverged. A second whole-genome duplication (2Rjv) occurred in the jawed vertebrate lineage, while an independent whole-genome duplication (possibly hexaploidization) occurred in the jawless vertebrates [76, 77]. Thus, it is possible that distinct combinations of duplicated signal protein homologs were independently generated in the jawed and jawless vertebrate lineages, resulting in the complex evolutionary relationships detected in our microsynteny analyses [77, 78].

### Conserved and divergent features of lamprey ITAMs

Jawed vertebrate TCRs and BCRs associate with transmembrane proteins (CD3δ, CD3γ, CD3ε, ζ-chain, CD79A, and CD79B) that contain ITAMs in their cytoplasmic regions. These antigen receptor-associated ITAMs fit a consensus motif where the two tyrosine residues are followed by leucine or isoleucine at the tyrosine +3 position. It has been reported previously that there is a signature phase 0 intron boundary within the N-terminal YxxL/I motifs, suggesting that these antigen receptor-associated ITAMs are evolutionarily related and may have been derived from a common ancestral gene [28]. The lamprey VLR-associated ITAMs have two notable differences. First, the *GP1BBA* and *GP1BBB* genes do not have phase 0 intron boundaries in their ITAM sequences. Therefore, it is unclear whether there is a direct evolutionary relationship between the antigen receptor-associated ITAMs in jawed versus jawless vertebrates, although the extracellular regions are clearly different. Additionally, the VLR-associated ITAM in GPIBB-A contained a valine at the tyrosine +3 position in its N-terminal core ITAM motif (YAPV) as opposed to leucine/isoleucine. This sequence divergence has not been reported in jawed vertebrate ITAMs, however the biochemical features may be similar as valine is also a hydrophobic amino acid. On the other side of this molecular interface are lamprey SZL-1 and SZL-2, each of which diverge from jawed vertebrate SYK and ZAP-70 at the amino acid sequence level in their N-terminal SH2 domains. These findings suggest that jawless vertebrates have two types of ITAMs- one that is more conserved and fits the jawed vertebrate consensus ITAM motif (lamprey GPIBB-B) and a more divergent type that includes non-leucine/isoleucine residues at the tyrosine +3 position (as in lamprey GPIBB-A). This could be a result of early vertebrates having both types of ITAMs, or evolutionary drift of a subset of ITAMs in lampreys after their divergence from jawed vertebrates. Recent studies of an invertebrate chordate, *Botryllus schlosseri*, characterized the Fester family and Fester coreceptor families of transmembrane proteins that contain immunoglobulin domains in their extracellular regions, and hemITAMs and ITIMs in their cytoplasmic regions [79]. Notably, a subset of the Fester coreceptors contain hemITAM-like tyrosine motifs (YxxV) with a valine at the tyrosine +3 position, similar to the motifs present in lamprey GPIBB-A. Furthermore, the presence of homologs of *SYK*, *ITK*, *VAV*, *GRB2*, and *PLCG* in the *Botryllus* transcriptome suggest that some key components of ITAM-dependent signal pathways are ancient and that a form of this pathway existed before the emergence of TCRs/BCRs and VLRs.

### Expression of *GPIBBB* is required for *VLRB* repertoire diversity

Here, we show that *VLRB* clonotype diversity in chimeric F_0_ *GP1BBB* mutants is severely reduced, or absent, compared to wild-type *VLRB* repertoires. This phenotype could result from several possible mechanisms. Intact *GP1BBB* expression may be necessary to assemble a complete VLRB receptor complex that has the capacity to be expressed on the plasma membrane. Furthermore, the absence of GPIBB-B also presumably impairs ITAM-dependent signaling from the VLRB receptor complex. We infer that the absence of ITAM-dependent signals impairs B-like cell survival after productive *VLRB* assembly, resulting in increased cell death of B-like cells at the developmental stage where *VLRB* gene assembly takes place. This process would be analogous to the positive selection checkpoint that occurs during jawed vertebrate B and T cell maturation. Consistent with this model, the absence of ITAM-dependent signaling and cell survival would ultimately result in a B-like cell population with reduced cellularity and thus reduced clonotype diversity. Further studies are required to dissect the mechanisms of this process and to identify the convergent and divergent features compared with jawed vertebrate lymphocyte development.

### Methods Animals

Sea lamprey (*Petromyzon marinus*) larvae (∼3-5 years old, 8-15 cm in length) were purchased from local suppliers and maintained in sand-lined aquariums at 18°C. Prior to all procedures, the animals were thoroughly anesthetized and sacrificed with buffered MS222 (Syndel) at a concentration of 1 g/L. All experiments were conducted in compliance with the relevant guidelines and regulations under approval from the Institutional Animal Care and Use Committee at Emory University.

### Cell lines, Plasmids, and Transfections and Transductions

WT Jurkat T cells, the Jurkat-derived knockout strains J.Lck clone 13A1.A4 [49], J.ZAP70 [80], as well as HEK293T cells were a gift from Arthur Weiss (University of California, San Francisco). TCR KO Jurkat cells with null mutations in endogenous TCR α, β (*TRAC*, *TBC1*) genes were purchased from BPS Biosciences (catalog #78539). Jurkat T cell lines were cultured in RPMI 1640 media supplemented with 5% fetal bovine serum (FBS). HEK293T cells were cultured in DMEM supplemented with 10% FBS. Plasmids containing CD8-ZETA, human LCK, human ZAP-70, and human LAT were previously published and a gift from Arthur Weiss [32, 80]. Nucleotide sequences corresponding to *GP1BBA*, *GP1BBB*, *SRCB1*, *SRCB2*, *SZL1*, and *SZL2* were downloaded from the NCBI database. The cDNA sequences were human codon-optimized and synthesized (Integrated DNA Technologies) and cloned into the pEF6 plasmid in-frame to include a polyhistidine epitope tag sequence at the 3’ end of each cDNA sequence. HEK293T cells were transfected with plasmid DNA with the TransIT LT1 reagent (Mirus cat# Mir2300) according to the manufacturer’s instructions. Jurkat T cells were transfected by electroporation in a 4 mm gap cuvette with a Bio-Rad GenePulser Xcell electroporator system with the following program parameters: exponential mode, 250 V, 950 uF capacitance, infinite resistance. Transfected Jurkat T cells were selected for expression of pEF vectors by culturing in the presence of Blasticidin (10 ug/ml). For some experiments, ZAP-70 KO Jurkat T cells were transduced with lentiviral particles containing the human codon-optimized cDNA sequences for *SZL1* or *SZL2*. Briefly, *SZL1* (accession number XM_032961611.2) or *SZL2* (accession number XM_076074136.1) nucleotide sequences were cloned into the pLEX 307 lentiviral vector plasmid. These plasmids were co-transfected with the packaging vector pCMV dR8.91, the envelope vector pMD 2.G into Lenti-X 293T cells (Takara Bio cat# 632180) using TransIT-LT1 transfection reagent. Transfected cell supernatants were collected and viral particles were concentrated using Retro-X concentrator (Takara Bio cat #631455). For transduction, viral particles were bound to RetroNectin coated tissue culture plates (Takara Bio cat #T100A) and ZAP-70 knockout Jurkat cells were centrifuged in the coated wells. Transduced cells were selected by co-incubation with Blasticidin 72 hours post-transduction.

### Jurkat stimulations and staining

Transfected Jurkat cells were cultured in RPMI supplemented with 5% FBS and where indicated, cells were treated with 10 μM PP2 or vehicle (DMSO). Where indicated, transfected cells were stained 24-48 hours post-transfection with CD8-APC (clone OKT8 BD Pharmingen cat #555369) and CD69-FITC (clone FN50 Biolegend cat #310904). Transfected or untransfected Jurkat cells were left unstimulated or stimulated with 1 ug/ml anti-CD3 (clone OKT3) or 1 ug/ml biotinylated anti-CD8 (clone OKT8) and 10 ug/ml streptavidin for the indicated time points. Stimulated cells were fixed with 4% paraformaldehyde in 1x PBS for 10 minutes, then washed with PBS. Fixed cells were permeabilized with 90% methanol, then washed and stained intracellularly with anti-phospho-ERK (clone 197G2 Cell Signaling cat #4377) and APC donkey anti-rabbit secondary antibodies (Jackson Immunoresearch) and CD8-PE (BD cat# 555635). Cells were analyzed with a BD LSR Fortessa analyzer and sample files were analyzed using FlowJo analysis software. Percentages of phospho-ERK+ cells were plotted and student’s t-tests were performed using Prism software (Graphpad).

### Intracellular calcium measurements

Jurkat cells were loaded with Indo-1AM (1 ug/ml) (Invitrogen cat# I1203) for 40 minutes at 37C as previously described [49]. Cells were washed and resuspended in RPMI prior to analysis. Cells were maintained at 37C and analyzed on a BD LSR Fortessa or Symphony A5 cytometer. A 30 second baseline measurement was acquired prior to stimulation with anti-CD3 (clone OKT3 eBioscience cat#13-0037-82) or with biotinylated anti-CD8 (clone OKT8 Invitrogen cat#13-0086-82) and in some experiments, with streptavidin (Southern biotech cat# 7100-01S) (50 ug/ml). For primary lamprey leukocytes, cells were loaded with Indo-1AM for 30 minutes at room temperature. Pink fluorescent beads conjugated with goat anti-mouse IgG Fc (Spherotech cat# MF-cP-3058-5) were pre-incubated with anti-VLRA or VLR-C antibodies prepared in house. The beads were washed and blocked with PBS and BSA. Primary leukocytes were analyzed on a BD A5 Symphony. Single cells and cell:bead doublets were identified using FlowJo software. Ionomycin was used as a positive control. The ratio of bound/unbound Indo-1 was calculated using FlowJo analysis software.

### Immunoblotting

Transfected HEK 293T cells were harvested by pipetting the media to release cells from the tissue culture plate. Cells were washed with 1x Dulbecco’s PBS then lysed with a 6x SDS lysis buffer and lysates were centrifuged at 600,000 x g. Supernatants were removed and analyzed on 4%–12% NuPage gels and transferred to PVDF membranes. Membranes were blocked using TBS-T and 3% bovine serum albumin (BSA), and then probed with primary antibodies, washed and then incubated with HRP-conjugated secondary antibodies (goat anti-mouse IgG-HRP Biolegend cat# 405306; donkey anti-rabbit IgG-HRP Biolegend cat# 406401; streptavidin-HRP Cell Signaling cat# 3999S). Blots were incubated with ECL chemiluminescent substrate (Bio-Rad cat# 170-5060) and imaged with a Bio-Rad Chemi-Doc imaging system. Primary antibodies used: anti-human LCK (clone D88 Cell Signaling cat #2984), anti-human ZAP-70 (clone D1C10E Cell Signaling cat# 3165), anti-human LAT (clone LAT-01 Invitrogen cat# MA1-19307); anti-polyhistidine (clone RM146 Millipore cat# 04-1664), anti-phosphotyrosine biotin conjugate (clone 4G10 Millipore cat# 16-452), anti-ZETA/CD247 (clone 6B10.2 Biolegend cat# 644101). Phospho-ZETA Y142 (BD Pharmingen cat# 558402), phospho LAT Y191 (Cell Signaling cat#3584).

### Microsynteny analysis

Lists of genes in the order they are located on their respective chromosomes were extracted from the gene transfer format (GTF) file corresponding to the following reference genomes: *Branchiostoma floridae* (Assembly GCF_000003815.2); *Petromyzon marinus* (Assembly GCF_048934315.1); *Amblyraja radiata* (Assembly GCA_010909765.2); *Lepisosteus oculatus* (Assembly GCA_040954835.1); *Gallus gallus* (Assembly GCF_016699485.2); and *Homo sapiens* (Assembly GCF_000001405.40). These GTF files were downloaded from the NCBI database. For hagfish, lists were extracted from the Atlantic hagfish (*Myxine glutinosa*; Assembly GCF_964187855.1) [81] and brown hagfish (*Eptatretus atami*; Assembly GCF_056783735.1) published genomes [76]. Some genes of interest were located on unplaced scaffolds in the *M. glutinosa* genome, so in those cases we analyzed the *E. atami* genome. From these lists, the 50 upstream and 50 downstream genes were analyzed for the presence of common neighboring genes in multiple species. In some cases, the NCBI-assigned gene names were similar but not identical and these genes are annotated in our analyses with an asterisk.

### Sequence analysis, Phylogenetic tree construction and structure prediction

Amino acid sequences were downloaded in Fasta format from the NCBI database. The accession numbers for all of the sequences used in these analyses are listed in Tables 1-11. Amino acid sequences were aligned using the PRANK alignment program (version 251117, build 41) [82]. Poorly aligned regions were trimmed with ClipKIT v2.12.0 in gappy mode42 [83]. Maximum-likelihood phylogenies were inferred with IQ-TREE 3 3.1.243 using ModelFinder for amino acid substitution model selection, with branch support assessed by ultrafast bootstrap test [84]. Trees were visualized and formatted using iTOL v744 [85]. Some amino acid sequence alignments were performed by using the Clustal Omega (1.2.4) program with default parameters for multiple sequence alignments [86]. To analyze the predicted protein structures of lamprey GP9-like, GPIbb-like, and GPIba-like proteins, we downloaded the PDB file data for each model from the AlphaFold Protein Structure Database [87]. The individual files were analyzed with the UCSF Chimera X software v.1.10. To identify intron boundaries, mRNA and genomic DNA sequences were downloaded in Fasta format from the NCBI database, then mRNA sequence was aligned with genomic sequence to identify the exonic regions.

### Modeling of human and lamprey SYK-family kinase tandem SH2 domains

Syk-family kinase tandem SH2 (tSH2) modules were modeled using the AlphaFold 3 server (https://alphafoldserver.com/welcome) using the default parameters [88]. For each tandem SH2 (tSH2) module the following residues were modeled: human SYK (1-263), human ZAP-70 (1-258), lamprey SZL-1 (1-267), and lamprey SZL-2 (1-268). Each tSH2 module was modeled bound to a peptide spanning the Pm_NICIR-3 ITAM with the following sequence: HETP-pY-ETLKQHVANEGA-pY-ETLAPTG, where “pY” denotes phosphotyrosine. The human tandem SH2 domains were compared with published experimental structures of these domains to confirm that the models faithfully recapitulate the known overall fold of the tSH2 module and known tSH2-ITAM interactions [37, 89].

### Single cell RNA-seq analysis of sea lamprey peripheral blood leukocytes

The single cell RNA-seq dataset analyzed in this study is published [9]. Briefly, white blood cells from the peripheral blood of a single sea lamprey ammocoete larva were isolated by centrifugation on a 55% Percoll cushion. Gene expression libraries were prepared using the 10x Genomics Chromium Controller, targeting 10,000 cells, and sequenced to an average depth of 50,000 paired reads per cell on a NovaSeq6000 platform. Gene expression matrices were generated using the Cell Ranger 10.1.0 by aligning sequencing reads to the sea lamprey reference genome Uky_Petmar_22M1.pri1.0 (GCF_048934315.1).

Data analysis and visualization were performed in R (v4.5.1) using Seurat (v5.5.0) [90]. Low-quality cells were excluded using the following criteria: UMI count ≥500, mitochondrial transcript proportion <15%, and ≥300 detected genes per cell. Potential doublets were identified using scDblFinder [91], resulting in the exclusion of approximately 8% of cells. Following quality control and doublet removal, 9,783 cells were retained for downstream analysis. Retained cells had a median of 620 detected genes and 1,093 UMIs per cell, with a median mitochondrial transcript proportion of 2.30%.

Gene expression counts were normalized using SCTransform (sctransform v2) with the glmGamPoi fitting method, and 3,000 variable genes were selected. Principal component analysis (PCA) was performed, and the first 20 principal components were used for Louvain graph-based clustering (resolution = 0.5), yielding 13 clusters. UMAP visualization was performed using the same 20 principal components, with 30 nearest neighbors and a minimum distance of 0.3.

VLRA and VLRB expression was assessed using the NCBI annotations corresponding to their untranslatable germline gene transcripts (designated as lncRNAs). Heatmaps, dot plots, and feature plots were generated using Seurat [90].

### Immunoprecipitation-mass spectrometry

To increase the number of T-like cells in vivo, sea lamprey ammocoete larva were administered 25 μg phytohemagglutinin-L (PHA-L) by intracoelomic injection (Sigma) 28 days prior to euthanasia. For each experiment, five animals were sacrificed to harvest blood cells. White blood cells were enriched at the interface between 0.67X PBS and 55% percoll, then divided into conditions for immunoprecipitation for VLRA, VLRB and non-specific antibody control. Cells were co-incubated with 10 μg anti-VLRA (rabbit polyclonal R111), anti-VLRB (mouse monoclonal IgG clone 4C4), or antigen non-specific antibodies (mouse IgG), then treated with 3,3’-dithiobis(sulfosuccinimidyl propionate) (DTSSP, Thermo Scientific cat# 21578) to crosslink and lysed with 1% NP-40. The lysates were co-incubated with Protein G Dynabeads (Thermo Scientific cat# 10003D). The immunoprecipitates were analyzed by the Emory Integrated Proteomics Core facility. For on-bead digestion, a published protocol was followed [92]. Digestion buffer (100 mM Tris-HCl) was added to the beads, and the mixture was then treated with 1 mM dithiothreitol (DTT) at room temperature for 30 minutes, followed by 5 mM iodoacetimide (IAA) at room temperature for 30 minutes in the dark. Proteins were digested with 0.5 µg of lysyl endopeptidase (Wako) at room temperature for overnight and were further digested overnight with 1 µg trypsin (Promega) at room temperature. Resulting peptides were desalted with HLB column (Waters) and were dried under vacuum.

### LC-MS/MS and analysis

Mass Spectrometry acquisition was done in MS Bioworks, MI. Samples were analyzed by nano LC-MS/MS with a Waters NanoAcquity HPLC system interfaced to a ThermoFisher Q Exactive. Peptides were loaded on a trapping column and eluted over a 75μm analytical column at 350nL/min; both columns were packed with Luna C18 resin (Phenomenex). The mass spectrometer was operated in data-dependent mode, with the Orbitrap operating at 70,000 FWHM and 17,500 FWHM for MS and MS/MS respectively. The fifteen most abundant ions were selected for MS/MS. One hour of instrument time was used for the analysis of each digest.

MS raw files were searched using FragPipe GUI version 24, with MSFragger version 4.4.1 as the search algorithm [93]. Protein identification was performed against the *Petromyzon marinus* UniProt database (30,523 entries). Carbamidomethylation of cysteine residues was specified as a fixed modification, whereas acetylation of protein N-termini, CAMthiopropanoylation of lysine residues, and oxidation of methionine residues were specified as variable modifications. Trypsin was specified as the digestion enzyme, allowing up to two missed cleavages. The peptide length was restricted to 7–50 amino acids, and the peptide mass range was set to 500–5000 Da. Precursor and fragment mass tolerances were set to 20 ppm. The false discovery rate was set to 1% using Percolator version 3.7.1 within the Philosopher toolkit version 5.1.3-RC9 [94]. For label-free quantification, match-between-runs was enabled [95].

All downstream analysis were performed in R. Proteins were retained for analysis if they were identified by at least two peptides and quantified in all replicates in at least one pulldown condition. Protein intensities were normalized by median centering and log_2_-scaling. Missing values were imputed by downshift sampling. All statistical comparisons were performed using two-tailed Student’s t-tests.

### Injection of CRISPR/Cas9 RNPs into sea lamprey zygotes and maintenance of developing larvae

Sea lampreys cannot be feasibly cultivated through their entire life cycle, so F0 sea lampreys were analyzed at 80 days post-fertilization (dpf). Gravid adult male and female animals were obtained from the USGS Hammond Bay Biological Station by overnight shipment in coolers at 10°C. Animals were fin-tagged with colored T-bar tags for individual identification and maintained in a 400-liter tank at 18°C at the University of Oklahoma. Eggs and sperm were stripped and fertilized in glass dishes immediately before microinjection. Fertilization efficiency was assessed by inspection of expanded fertilization envelopes. Zygotes were rinsed with three changes of clean water to remove residual sperm and other debris.

The sgRNAs for targeting *GPIBBB* were designed using CRISPOR [96] and the kPetMar1.pri genome assembly (GCF_010993605.1). Of six sgRNA sequences tested, the two with the highest efficiencies were chosen for injection. These sgRNA sequences were as follows: #44, ACGAGAGGAGCGCGATCCTG (CGG), reverse; #45, AACATCGCTCGCGTGCCCGA (GGG), forward. Newly fertilized zygotes were microinjected with a solution of Cas9 complexed with these two sgRNAs targeting the genomic region encoding the *GP1BBB* LRRCT motif. Zygotic CRISPR/Cas9 injection essentially followed the procedure described by York et al. [97]. For injection, a solution containing 1 µg of Cas9 protein (including a nuclear localization signal [NLS]; PNAbio) was combined with 450 ng of sgRNA (225 ng each of sgRNAs #44 and #45) in 5 µl of 20% PNAbio Cas9 dilution buffer and incubated at 37°C for 30 minutes to allow ribonucleoprotein (RNP) complex formation. Dextran-FITC (50 ng) was added to trace injection efficiency.

Approximately 100 zygotes were arrayed on a wet Petri dish to which a 1-mm plastic mesh screen had been affixed to maintain the zygotes in a regular array. Zygotes were injected with ∼5 nl of Cas9 RNP solution over approximately five minutes and then rinsed into a dish of fresh water. This procedure was repeated until the desired number of zygotes had been injected before the first cleavage (∼6 h at 17°C). As a control, uninjected zygotes from the same mating were raised under the same conditions. Following injection, dishes were monitored daily, cleared of dead embryos, and replenished with clean, conditioned water (deionized H₂O brought to a conductivity of 225 µS/cm by the addition of aquarium sea salt). At the late gastrula stage, uninjected embryos were removed following inspection under a fluorescence microscope.

At 20 dpf, developing larvae were placed in dishes lined with sand (2 cm deep, 50 µm average grain size) before the initiation of burrowing behavior. At 25 days, a mixture of yeast and small-particle fish larva food (10 mg/liter yeast + 4 mg/liter Micron Powder larval fish food [Sera]) was introduced into 15-cm dishes containing ∼10–20 larvae. Feeding was repeated, with water changes, every 48 h.

### Larval lamprey genotyping and repertoire amplification

At 80 dpf, CRISPR/Cas9-injected larvae were euthanized with 1 g/L buffered tricaine, frozen in 200 µL of TRIzol (Invitrogen) on dry ice, and stored at −80 °C. Following RNA isolation according to the manufacturer’s protocol, genomic DNA was recovered from the remaining interphase using a back-extraction buffer (BEB) containing 4 M guanidine thiocyanate, 50 mM sodium citrate, and 1 M Tris (pH 8.0), as described in reference [98]. DNA was subsequently precipitated with isopropanol, washed with 70% ethanol, and resuspended in TE buffer. Genotyping primers were designed to flank the sgRNA target sites and produce a 300-500 bp product. PCR was carried out using Q5 High-Fidelity 2X Master Mix (New England Biolabs). The primers used for *GP1BB2* genotyping were GP1BB2F (CGAGGGCACCGCGGTGCGTT) and GP1BB2R (GCACGCGAAGCCGGCGAGCAA). Primers were used at a final concentration of 500 nM each. PCR cycling parameters were as follows: 98 °C for 30 s; 35 cycles of 98 °C for 10 s, 70 °C for 20 s, and 72 °C for 20 s; followed by 72 °C for 2 min and a final hold at 4°C. Samples were separated on a 1.3% agarose gel, and the region spanning 100 bp below to 100 bp above the expected wild type band was excised. DNA was isolated from the gel using a MinElute Gel Extraction Kit (Qiagen). Amplicon samples were sequenced using an Illumina short-read next-generation sequencing (NGS) strategy (Amplicon-EZ, Azenta).

For *VLRB* repertoire analysis, RNA was treated with DNase (DNA-free, Invitrogen) and cDNA was synthesized from whole-larval RNA using SuperScript III reverse transcriptase (Thermo Fisher) and an oligo(dT) primer. PCR was carried out as described above, but in two rounds using nested primers targeting the invariant *VLRB* sequences flanking diversified region into which donor cassette sequences are assembled. The following cycling parameters were used. For the outer primer set (VLRB1F, CCACGCTGGTCGTCTTTG; VLRB1R, AACGTAGCCTGGGCATTTC): 98 °C for 30 s; 20 cycles of 98 °C for 10 s, 66 °C for 20 s, and 72 °C for 40 s; followed by 72 °C for 2 min and a final hold at 4 °C. For the inner primer set (VLRB2F, GCAAAGTGCGGTAGCATGT; VLRB2R, CATTTCGAGGGGCTAGTGCT): 98 °C for 30 s; 25 cycles of 98 °C for 10 s, 67°C for 20 s, and 72 °C for 40 s; followed by 72 °C for 2 min and a final hold at 4 °C. Both PCR amplifications were set up in 25 µl volumes with 1 µl from the primary amplification carried over as template for the secondary amplfication.Samples were separated on a 1.1% agarose gel, and the region spanning 350-1100 bp was excised. DNA was isolated from the gel and sequenced as described above.

### *GP1BB2* mutant genotype sequence analysis

For genotyping, paired-end 300 nucleotide Illumina sequences were merged using *fastp* [99]. Low-quality sequences were removed using *SeqKit*, retaining sequences with an average quality score of Q30 or greater [100]. Sequences were screened for the presence of both genotyping primers, allowing up to one mismatch per primer to account for sequencing errors. Sequences shorter than 100 nt were excluded to remove primer dimers and other artifactual amplification products (no valid deletion mutants were observed in this size range upon visual inspection). Following these filtering steps, 400 sequences were randomly subsampled without replacement for each sample. A custom Python script (crispr_variant_effects_wtlike.py) was generated using ChatGPT. This script was used to classify sequence variants relative to the WT amplicon, allowing up to four nucleotide substitutions when identifying WT sequences. Each unique variant was aligned independently to the wild type amplicon using Biopython’s PairwiseAligner, with match, mismatch, gap-opening, and gap-extension scores of +2, −1, −5, and −1, respectively. The abundance of each unique variant within the subsampled sequences was determined, and the resulting pairwise alignments were combined into a reference-anchored alignment for visual comparison. Sequence alignments, variant and cluster abundance tables, guide-target annotations, and filtering statistics were exported for subsequent analysis.

### *VLRB* clonotype repertoire analysis

Paired-end sequence reads from *VLRB* amplicons derived from whole-animal cDNA of wild-type and *GP1BBB* mutant animals were merged using *read-linker*, requiring a minimum overlap of 10 nucleotides and allowing up to one mismatch [101]. Approximately 90% of read pairs were successfully merged, consistent with the size distribution of sea lamprey *VLRB* sequences [102]. The merged sequences were used for subsequent analysis. *VLRB* sequences from each animal were clustered at 99% sequence identity using CD-HIT-EST (version 4.8.1) [101] to account for sequencing and amplification errors. A custom Python script (vlrb_rarefaction_fast.py) was generated using ChatGPT. This custom Python script was then used to randomly subsample 1,000, 2,000, 3,000, 4,000, 5,000, and 8,000 sequences without replacement from each animal’s *VLRB* repertoire. This procedure was repeated 100 times for each larval repertoire, with sequence order randomized independently for each repetition. Within each repetition, progressively larger, nested subsets of sequences were examined, such that each larger subset retained all sequences from the preceding sampling depth. The number of distinct CD-HIT-EST clusters represented at each sampling depth was used to generate rarefaction curves, with the mean and standard deviation calculated across the 100 repetitions.

### Declaration of generative AI and AI-assisted technologies in the manuscript preparation process

During the preparation of this work, the authors used ChatGPT (model GPT-6) (OpenAI) in order to generate Python scripts for the analysis of lamprey *GP1BBB* mutant specimen genotypes and sea lamprey *VLRB* repertoires. After using this tool, the authors reviewed and edited the content as needed and take full responsibility for the content of the published article.

## Supporting information

Figure legends for Supplemental Figures 1-39

## Acknowledgements

This work was supported by National Institutes of Health grants R01AI072435 (to. M.D.C), R35GM122591 (to M.D.C.) and R21AI196701 (to B.B.A-Y.). C.M.B. was supported by a Swedish Research Council grant (2023-00510). This work was supported by the Emory University Emory Integrated Proteomics Core Facility (RRID:SCR_023530). We thank Wendy Zinzow-Kramer and Marie Ji for technical assistance and Arthur Weiss and Julie Zikherman for critical reading of the manuscript.

## Author contributions

B.B.A-Y., F.F.-I., S.D., M.H., D.J.H., D.W.M., W.-L.L, J.P.R., and M.D.C. designed research. B.B.A-Y., F.F.-I., S.D., M.H., D.J.H., A.C., P.H., R.D.H., G.A., T.S.F., N.H.S., J.P.R. performed research. All authors analyzed data. B.B.A-Y., C.M.B., T.S.F., N.H.S., and J.P.R. wrote the manuscript.

## REFERENCES CITED

1. Flajnik, M.F., A cold-blooded view of adaptive immunity. Nat Rev Immunol, 2018. 18(7): p. 438–453.

2. Boehm, T., et al., Evolution of Alternative Adaptive Immune Systems in Vertebrates. Annu Rev Immunol, 2018. 36(1): p. 19–42.

3. Boehm, T., Understanding vertebrate immunity through comparative immunology. Nat Rev Immunol, 2025. 25(2): p. 141–152.

4. Kuraku, S. and S. Kuratani, Time scale for cyclostome evolution inferred with a phylogenetic diagnosis of hagfish and lamprey cDNA sequences. Zoolog Sci, 2006. 23(12): p. 1053–64.

5. Boehm, T. and O.B. Giorgetti, The Structure of Vertebrate Antigen Receptor Repertoires: An Evolutionary Perspective. Immunol Rev, 2026. 341(1): p. e70154.

6. Pancer, Z., et al., Somatic diversification of variable lymphocyte receptors in the agnathan sea lamprey. Nature, 2004. 430(6996): p. 174–80.

7. Herrin, B.R., et al., Structure and specificity of lamprey monoclonal antibodies. Proc Natl Acad Sci U S A, 2008. 105(6): p. 2040–5.

8. Das, S., et al., Evolution of two distinct variable lymphocyte receptors in lampreys: VLRD and VLRE. Cell Rep, 2023. 42(8): p. 112933.

9. Das, S., et al., Variable lymphocyte receptor F is generated via somatic diversification and expressed by lamprey T-like cells. Nat Commun, 2025. 16(1): p. 6503.

10. Guo, P., et al., Dual nature of the adaptive immune system in lampreys. Nature, 2009. 459(7248): p. 796–801.

11. Hirano, M., et al., Evolutionary implications of a third lymphocyte lineage in lampreys. Nature, 2013. 501(7467): p. 435–8.

12. Holland, S.J., et al., Selection of the lamprey VLRC antigen receptor repertoire. Proc Natl Acad Sci U S A, 2014. 111(41): p. 14834–9.

13. Vaeth, M., et al., Store-Operated Ca(2+) Entry Controls Clonal Expansion of T Cells through Metabolic Reprogramming. Immunity, 2017. 47(4): p. 664–679 e6.

14. Underhill, D.M. and H.S. Goodridge, The many faces of ITAMs. Trends Immunol, 2007. 28(2): p. 66–73.

15. Abram, C.L. and C.A. Lowell, The expanding role for ITAM-based signaling pathways in immune cells. Sci STKE, 2007. 2007(377): p. re2.

16. Bu, J.Y., A.S. Shaw, and A.C. Chan, Analysis of the interaction of ZAP-70 and syk protein-tyrosine kinases with the T-cell antigen receptor by plasmon resonance. Proc Natl Acad Sci U S A, 1995. 92(11): p. 5106–10.

17. Ottinger, E.A., M.C. Botfield, and S.E. Shoelson, Tandem SH2 domains confer high specificity in tyrosine kinase signaling. J Biol Chem, 1998. 273(2): p. 729–35.

18. Ferdous, F. and T.R. Scott, A comparative examination of thrombocyte/platelet immunity. Immunol Lett, 2015. 163(1): p. 32–9.

19. Reth, M., Antigen receptor tail clue. Nature, 1989. 338(6214): p. 383–4.

20. Huang, L. and B. Shao, New insights of glycoprotein Ib-IX-V complex organization and glycoprotein Ibalpha in platelet biogenesis. Curr Opin Hematol, 2024. 31(6): p. 294–301.

21. Li, R. and J. Emsley, The organizing principle of the platelet glycoprotein Ib-IX-V complex. J Thromb Haemost, 2013. 11(4): p. 605–14.

22. Quach, M.E. and R. Li, Structure-function of platelet glycoprotein Ib-IX. J Thromb Haemost, 2020. 18(12): p. 3131–3141.

23. Dumas, J.J., et al., Crystal structure of the wild-type von Willebrand factor A1-glycoprotein Ibalpha complex reveals conformation differences with a complex bearing von Willebrand disease mutations. J Biol Chem, 2004. 279(22): p. 23327–34.

24. Han, B.W., et al., Antigen recognition by variable lymphocyte receptors. Science, 2008. 321(5897): p. 1834–7.

25. Ware, J. and K.I. Varughese, Structural origins of hemostasis and adaptive immunity. Res Pract Thromb Haemost, 2017. 1(2): p. 286–290.

26. McEwan, P.A., et al., Quaternary organization of GPIb-IX complex and insights into Bernard-Soulier syndrome revealed by the structures of GPIbbeta and a GPIbbeta/GPIX chimera. Blood, 2011. 118(19): p. 5292–301.

27. Chen, Y., Z.M. Ruggeri, and X. Du, 14-3-3 proteins in platelet biology and glycoprotein Ib-IX signaling. Blood, 2018. 131(22): p. 2436–2448.

28. Wegener, A.M., et al., The T cell receptor/CD3 complex is composed of at least two autonomous transduction modules. Cell, 1992. 68(1): p. 83–95.

29. Luo, S.Z., et al., Glycoprotein Ibalpha forms disulfide bonds with 2 glycoprotein Ibbeta subunits in the resting platelet. Blood, 2007. 109(2): p. 603–9.

30. Liu, X., et al., A novel ITAM-containing immunoglobulin superfamily receptor involved in lamprey VLRB+ lymphocyte immune response. Acta Biochim Biophys Sin (Shanghai), 2021. 53(6): p. 800–803.

31. Haruta, C., T. Suzuki, and M. Kasahara, Variable domains in hagfish: NICIR is a polymorphic multigene family expressed preferentially in leukocytes and is related to lamprey TCR-like. Immunogenetics, 2006. 58(2-3): p. 216–25.

32. Irving, B.A. and A. Weiss, The cytoplasmic domain of the T cell receptor zeta chain is sufficient to couple to receptor-associated signal transduction pathways. Cell, 1991. 64(5): p. 891–901.

33. Au-Yeung, B.B., et al., ZAP-70 in Signaling, Biology, and Disease. Annu Rev Immunol, 2018. 36: p. 127–156.

34. Mocsai, A., J. Ruland, and V.L. Tybulewicz, The SYK tyrosine kinase: a crucial player in diverse biological functions. Nat Rev Immunol, 2010. 10(6): p. 387–402.

35. Hobbs, H.T., et al., Saturation mutagenesis of a predicted ancestral Syk-family kinase. Protein Sci, 2022. 31(10): p. e4411.

36. Shah, N.H., et al., An electrostatic selection mechanism controls sequential kinase signaling downstream of the T cell receptor. Elife, 2016. 5: p. e20105.

37. Hatada, M.H., et al., Molecular basis for interaction of the protein tyrosine kinase ZAP-70 with the T-cell receptor. Nature, 1995. 377(6544): p. 32–8.

38. Kaneko, T., et al., Loops govern SH2 domain specificity by controlling access to binding pockets. Sci Signal, 2010. 3(120): p. ra34.

39. Yan, Q., et al., Structural basis for activation of ZAP-70 by phosphorylation of the SH2-kinase linker. Mol Cell Biol, 2013. 33(11): p. 2188–201.

40. Magnan, A., et al., T cell development and T cell responses in mice with mutations affecting tyrosines 292 or 315 of the ZAP-70 protein tyrosine kinase. J Exp Med, 2001. 194(4): p. 491–505.

41. D’Aniello, S., et al., Gene expansion and retention leads to a diverse tyrosine kinase superfamily in amphioxus. Mol Biol Evol, 2008. 25(9): p. 1841–54.

42. Houtman, J.C., et al., Early phosphorylation kinetics of proteins involved in proximal TCR-mediated signaling pathways. J Immunol, 2005. 175(4): p. 2449–58.

43. Brdicka, T., et al., Intramolecular regulatory switch in ZAP-70: analogy with receptor tyrosine kinases. Mol Cell Biol, 2005. 25(12): p. 4924–33.

44. Hughes, A.L., Evolution of the src-related protein tyrosine kinases. J Mol Evol, 1996. 42(2): p. 247–56.

45. Lowell, C.A., Src-family kinases: rheostats of immune cell signaling. Mol Immunol, 2004. 41(6-7): p. 631–43.

46. Koegl, M., et al., Palmitoylation of multiple Src-family kinases at a homologous N-terminal motif. Biochem J, 1994. 303 (Pt 3)(Pt 3): p. 749–53.

47. Kim, P.W., et al., A zinc clasp structure tethers Lck to T cell coreceptors CD4 and CD8. Science, 2003. 301(5640): p. 1725–8.

48. Veillette, A., et al., The CD4 and CD8 T cell surface antigens are associated with the internal membrane tyrosine-protein kinase p56lck. Cell, 1988. 55(2): p. 301–8.

49. Courtney, A.H., et al., A Phosphosite within the SH2 Domain of Lck Regulates Its Activation by CD45. Mol Cell, 2017. 67(3): p. 498–511 e6.

50. Rheinlander, A., B. Schraven, and U. Bommhardt, CD45 in human physiology and clinical medicine. Immunol Lett, 2018. 196:p. 22–32.

51. Huang, Y., et al., Discovery of an unconventional lamprey lymphocyte lineage highlights divergent features in vertebrate adaptive immune system evolution. Nat Commun, 2024. 15(1): p. 7626.

52. Uinuk-Ool, T., et al., Organization, alternative splicing, polymorphism, and phylogenetic position of lamprey CD45 gene. Immunogenetics, 2005. 57(8): p. 607– 17.

53. Streuli, M., et al., Distinct functional roles of the two intracellular phosphatase like domains of the receptor-linked protein tyrosine phosphatases LCA and LAR. EMBO J, 1990. 9(8): p. 2399–407.

54. Greer, S.F., et al., CD45 function is regulated by an acidic 19-amino acid insert in domain II that serves as a binding and phosphoacceptor site for casein kinase 2. J Immunol, 2001. 166(12): p. 7208–18.

55. Wang, Y., et al., Phosphorylation of CD45 by casein kinase 2. Modulation of activity and mutational analysis. J Biol Chem, 1999. 274(11): p. 7454–61.

56. Nam, H.J., et al., Structural basis for the function and regulation of the receptor protein tyrosine phosphatase CD45. J Exp Med, 2005. 201(3): p. 441–52.

57. Okada, M., Regulation of the SRC family kinases by Csk. Int J Biol Sci, 2012. 8(10): p. 1385–97.

58. Koretzky, G.A., F. Abtahian, and M.A. Silverman, SLP76 and SLP65: complex regulation of signalling in lymphocytes and beyond. Nat Rev Immunol, 2006. 6(1): p. 67–78.

59. Cao, M.Y., et al., Clnk, a novel SLP-76-related adaptor molecule expressed in cytokine-stimulated hemopoietic cells. J Exp Med, 1999. 190(10): p. 1527–34.

60. Han, Y., et al., A novel member of B-cell linker protein identified in lamprey, Lampetra japonica. Acta Biochim Biophys Sin (Shanghai), 2014. 46(6): p. 526–30.

61. Andreotti, A.H., et al., T-cell signaling regulated by the Tec family kinase, Itk. Cold Spring Harb Perspect Biol, 2010. 2(7): p. a002287.

62. Li, R., et al., A novel protein tyrosine kinase Tec identified in lamprey, Lampetra japonica. Acta Biochim Biophys Sin (Shanghai), 2015. 47(8): p. 639–46.

63. Wu, F., et al., A novel BTK-like protein involved in immune response in Lethenteron japonicum. Immunol Lett, 2012. 146(1-2): p. 57–63.

64. Berg, L.J., et al., Tec family kinases in T lymphocyte development and function. Annu Rev Immunol, 2005. 23: p. 549–600.

65. Mohamed, A.J., et al., Bruton’s tyrosine kinase (Btk): function, regulation, and transformation with special emphasis on the PH domain. Immunol Rev, 2009. 228(1): p. 58–73.

66. Neurath, M.F. and L.J. Berg, VAV1 as a putative therapeutic target in autoimmune and chronic inflammatory diseases. Trends Immunol, 2024. 45(8): p. 580–596.

67. Han, Y.L., et al., Molecular cloning, expression pattern and phylogenetic analysis of Guanine nucleotide exchange factor Vav2 in lamprey, Lampetra japonica. Acta Oceanologica Sinica, 2017. 36(12): p. 24–30.

68. Tybulewicz, V.L., Vav-family proteins in T-cell signalling. Curr Opin Immunol, 2005. 17(3): p. 267–74.

69. Balagopalan, L., et al., The linker for activation of T cells (LAT) signaling hub: from signaling complexes to microclusters. J Biol Chem, 2015. 290(44): p. 26422–9.

70. Yablonski, D., Bridging the Gap: Modulatory Roles of the Grb2-Family Adaptor, Gads, in Cellular and Allergic Immune Responses. Front Immunol, 2019. 10: p. 1704.

71. Kadamur, G. and E.M. Ross, Mammalian phospholipase C. Annu Rev Physiol, 2013. 75: p. 127–54.

72. Nagawa, F., et al., Antigen-receptor genes of the agnathan lamprey are assembled by a process involving copy choice. Nat Immunol, 2007. 8(2): p. 206–13.

73. Morimoto, R., et al., Cytidine deaminase 2 is required for VLRB antibody gene assembly in lampreys. Science Immunology, 2020. 5(45): p. eaba0925.

74. Rogozin, I.B., et al., Evolution and diversification of lamprey antigen receptors: evidence for involvement of an AID-APOBEC family cytosine deaminase. Nat Immunol, 2007. 8(6): p. 647–56.

75. Deng, L., et al., Lamprey and hagfish VLRB signalling complex VLRB-GPIbbeta-GPIX originates from lymphocyte-specific duplication of a platelet adhesion module. Nat Commun, 2026. 17(1).

76. Marletaz, F., et al., The hagfish genome and the evolution of vertebrates. Nature, 2024. 627(8005): p. 811–820.

77. Simakov, O., et al., Deeply conserved synteny resolves early events in vertebrate evolution. Nat Ecol Evol, 2020. 4(6): p. 820–830.

78. Nakatani, Y., et al., Reconstruction of proto-vertebrate, proto-cyclostome and proto-gnathostome genomes provides new insights into early vertebrate evolution. Nat Commun, 2021. 12(1): p. 4489.

79. Rodriguez-Valbuena, H., et al., Exceptional diversity of allorecognition receptors in a nonvertebrate chordate reveals principles of innate allelic discrimination. Proc Natl Acad Sci U S A, 2025. 122(43): p. e2519372122.

80. Lo, W.L., et al., Slow phosphorylation of a tyrosine residue in LAT optimizes T cell ligand discrimination. Nat Immunol, 2019. 20(11): p. 1481–1493.

81. Hay-Schmidt, A., et al., The genome sequence of the Hagfish, Myxine glutinosa Linnaeus, 1758 (Myxiniformes: Myxinidae). Wellcome Open Res, 2025. 10: p. 537.

82. Loytynoja, A., Phylogeny-Aware Alignment with PRANK and PAGAN. Methods Mol Biol, 2021. 2231: p. 17–37.

83. Steenwyk, J.L., et al., ClipKIT: A multiple sequence alignment trimming software for accurate phylogenomic inference. PLoS Biol, 2020. 18(12): p. e3001007.

84. Wong, T.K.F., et al., IQ-TREE 3: phylogenomic inference software using complex evolutionary models. Mol Biol Evol, 2026. 43(5).

85. Letunic, I. and P. Bork, Interactive Tree of Life (iTOL) v6: recent updates to the phylogenetic tree display and annotation tool. Nucleic Acids Res, 2024. 52(W1): p. W78–W82.

86. Madeira, F., et al., The EMBL-EBI Job Dispatcher sequence analysis tools framework in 2024. Nucleic Acids Res, 2024. 52(W1): p. W521–W525.

87. Bertoni, D., et al., AlphaFold Protein Structure Database 2025: a redesigned interface and updated structural coverage. Nucleic Acids Res, 2026. 54(D1): p. D358–D362.

88. Abramson, J., et al., Accurate structure prediction of biomolecular interactions with AlphaFold 3. Nature, 2024. 630(8016): p. 493–500.

89. Bradshaw, W.J., et al., The mechanism of allosteric activation of SYK kinase derived from multiple phospho-ITAM-bound structures. Structure, 2024. 32(12): p. 2337–2351 e4.

90. Hao, Y., et al., Dictionary learning for integrative, multimodal and scalable single-cell analysis. Nat Biotechnol, 2024. 42(2): p. 293–304.

91. McGinnis, C.S., L.M. Murrow, and Z.J. Gartner, DoubletFinder: Doublet Detection in Single-Cell RNA Sequencing Data Using Artificial Nearest Neighbors. Cell Syst, 2019. 8(4): p. 329–337 e4.

92. Soucek, S., et al., The Evolutionarily-conserved Polyadenosine RNA Binding Protein, Nab2, Cooperates with Splicing Machinery to Regulate the Fate of pre-mRNA. Mol Cell Biol, 2016. 36(21): p. 2697–2714.

93. Kong, A.T., et al., MSFragger: ultrafast and comprehensive peptide identification in mass spectrometry-based proteomics. Nat Methods, 2017. 14(5): p. 513–520.

94. Kall, L., et al., Semi-supervised learning for peptide identification from shotgun proteomics datasets. Nat Methods, 2007. 4(11): p. 923–5.

95. Yu, F., S.E. Haynes, and A.I. Nesvizhskii, IonQuant Enables Accurate and Sensitive Label-Free Quantification With FDR-Controlled Match-Between-Runs. Mol Cell Proteomics, 2021. 20: p. 100077.

96. Concordet, J.P. and M. Haeussler, CRISPOR: intuitive guide selection for CRISPR/Cas9 genome editing experiments and screens. Nucleic Acids Res, 2018. 46(W1): p. W242–W245.

97. York, J.R., et al., Evolution of Snail-mediated regulation of neural crest and placodes from an ancient role in bilaterian neurogenesis. Dev Biol, 2019. 453(2): p. 180–190.

98. Triant, D.A. and A. Whitehead, Simultaneous extraction of high-quality RNA and DNA from small tissue samples. J Hered, 2009. 100(2): p. 246–50.

99. Chen, S., et al., *fastp: an ultra-fast all-in-one FASTQ preprocessor*. Bioinformatics, 2018. 34(17): p. i884–i890.

100. Shen, W., et al., SeqKit: A Cross-Platform and Ultrafast Toolkit for FASTA/Q File Manipulation. PLoS One, 2016. 11(10): p. e0163962.

101. Fu, L., et al., CD-HIT: accelerated for clustering the next-generation sequencing data. Bioinformatics, 2012. 28(23): p. 3150–2.

102. Das, S., et al., Evolution of variable lymphocyte receptor B antibody loci in jawless vertebrates. Proc Natl Acad Sci U S A, 2021. 118(50).

103. Li, W. and A. Godzik, Cd-hit: a fast program for clustering and comparing large sets of protein or nucleotide sequences. Bioinformatics, 2006. 22(13): p. 1658–9.

