## Supplementary material for "Jawless vertebrate antigen receptors associate with platelet glycoprotein-like receptors and signal through ITAMs": Figure legends for Supplemental Figures 1-39

### Supplemental Figure legends

**Supplemental Figure 1**. Expression of lamprey SRC, SYK kinases and GP9-like, GPIBB-like homologs at the transcript level. **A)** UMAP feature plot shows the cell clusters characterized in this dataset. UMAP feature plots show relative expression levels of the indicated **B)** SYK-family kinase candidates and **C)** SRC-family kinase candidates in lampreys. **D)** UMAP feature plots show the relative expression levels of lamprey *GP1BBA*, *GP1BBB*, *GP1BBC*, *GP9A*, *GP9B*, and *GP1BA*.

**Supplemental Figure 2**. Predicted amino acid sequences of lamprey GP9-like, GPIBB-like, and GPIBA-like homologs. Shown are the amino acid sequences for **A,B)** lamprey GP9-A, GP9-B and **C-E)** GPIBB-A, GPIBB-B, and GPIBB-C proteins. Also shown are the NCBI-assigned gene identification numbers (LOC) and protein accession numbers (XP). Potential ITAMs are highlighted in yellow. The positions of intron boundaries are indicated by red arrowheads. **F)** The sea lamprey GPIBA (LOC116946965) predicted amino acid sequence.

**Supplemental Figure 3**. Amino acid sequence alignment of lamprey GP9-A and GP9-B with jawed vertebrate GP9 homologs. Green, signal peptide (SP); blue, LRRNT cassette; black and underlined, LRR cassette (LRR); brown, connecting peptide (CP); is in brown; red, LRRCT; purple, transmembrane domain (TM). *, C-terminus. Conserved cysteine residues are highlighted in green. Tyrosine residues within the predicted cytoplasmic regions are in red. Acidic residues and hydrophobic residues that surround the tyrosines are bolded and ITAM-like motifs are highlighted in yellow. Hs, *Homo* *sapiens* (human); Gg, *Gallus gallus* (red junglefowl/chicken); Xt, *Xenopus tropicalis* (western clawed frog); Lc, *Latimeria chalumnae* (West Indian Ocean coelacanth); Lo, *Lepisosteus oculatus* (spotted gar); Ar, *Amblyraja radiata* (thorny skate); Cm, *Callorhinchus milii* (Australian ghostshark); Pm, *Petromyzon marinus* (sea lamprey); Ga, *Geotria australis* (pouched lamprey); *Mordacia mordax* (short-headed lamprey); Eb, *Eptatretus burgeri* (inshore hagfish); Mg, *Myxine glutinosa* (Atlantic hagfish). Accession numbers for these sequences are listed in Table 2.

**Supplemental Figure 4**. Amino acid sequence alignment of lamprey GPIBB-A, GPIBB-B, and GPIBB-C with jawed vertebrate GPIBB homologs. Green, signal peptide (SP); blue, LRRNT cassette; black and underlined, LRR cassette (LRR); brown, connecting peptide (CP); is in brown; red, LRRCT; purple, transmembrane domain (TM). *, C-terminus. Conserved cysteine residues are highlighted in green. Tyrosine residues within the predicted cytoplasmic regions are in red. Acidic residues and hydrophobic residues that surround the tyrosines are bolded and ITAM-like motifs are highlighted in yellow. Hs, *Homo sapiens* (human); Gg, *Gallus gallus* (red junglefowl/chicken); Xt, *Xenopus tropicalis* (western clawed frog); Lc, *Latimeria chalumnae* (West Indian Ocean coelacanth); Lo, *Lepisosteus oculatus* (spotted gar); Ar, *Amblyraja radiata* (thorny skate); Cm, *Callorhinchus milii* (Australian ghostshark); Pm, *Petromyzon marinus* (sea lamprey); Ga, *Geotria australis* (pouched lamprey); Eb, *Eptatretus burgeri* (inshore hagfish). Accession numbers for these sequences are listed in Table 3.

**Supplemental Figure 5**. Amino acid sequence alignment of lamprey GPIBA with jawed vertebrate GPIBA homologs. Green, signal peptide (SP); blue, LRRNT cassette; LRR cassettes are either bold and underlined or highlighted in gray, in an alternating pattern. Brown, connecting peptide (CP); red, LRRCT domain, purple, transmembrane domain (TM). Conserved cysteine residues are highlighted in light green. The membrane-proximal cysteines are also in bold. Cytoplasmic tyrosines are in bold. Hs, *Homo sapiens* (human); Gg, *Gallus gallus* (red junglefowl/chicken); Xt, *Xenopus tropicalis* (western clawed frog); Lo, *Lepisosteus oculatus* (spotted gar); Pm, *Petromyzon marinus* (sea lamprey); Eb, *Eptatretus burgeri* (inshore hagfish). Accession numbers for these sequences are listed in Table 4.

**Supplemental Figure 6**. Predicted structures of lamprey GPIBA, GPIBB, and GP9 homologs. **A)** Cartoons show the structure of human GPIBA LRR ectodomain (PDB code: 1SQ0) and AlphaFold3-predicted structures of VLRA (accession number AF-A0A088SK19-F1, AlphaFold protein structure database), and VLRB (AF-A0A6G7KV07-F1). The model of lamprey GPIBA was generated by submitting the GPIBA full-length amino acid sequence (sequence shown in Supplemental Figure 2F) to the AlphaFold 3 server. **B)** Cartoons depict the structure of the human GPIBB ectodomain (PDB code: 3RFE) and predicted structures of GPIBB-A (AF-A0AAJ7UIJ4-F1), GPIBB-B (AF-A0AAJ7SLE6-F1), and GPIBB-C (AF-A0AAJ7XJS4-F1). Regions shown include LRRNT (blue), LRR (gray), connecting peptide (orange) and LRRCT (red). Excluded from view are the signal peptide, stalk, transmembrane and intracellular regions.

**Supplemental Figure 7**. Identification of proteins that co-precipitate with VLRA or VLRB. Graphs show the normalized abundance values for the indicated proteins detected in the immunoprecipitation samples for **A)** VLRB and **B)** VLRA. Number of experiments, n= 2 independent experiments.

**Supplemental Figure 8**. Amino acid sequence alignments of lamprey GP9-A,B, GPIBB-A-C, GPIBA, and VLR stalk regions. **A-C**) Selection of amino acid sequence including LRRCT, stalk, transmembrane, and partial cytoplasmic region. Conserved LRRCT cysteines are highlighted in yellow, and stalk region cysteine residues are highlighted in orange. **D**) A portion of the indicated VLR sequences are shown, including the LRRCT, stalk, transmembrane and cytoplasmic regions. For VLRB, proteolytic cleavage/GPI-linkage motif and C-terminal cysteine-rich peptide sequence are shown.

**Supplemental Figure 9**. An NICIR3 ortholog in sea lampreys. **A)** Predicted amino acid sequence of lamprey NICIR3. Potential ITAM is highlighted in yellow. **B)** UMAP feature plot shows the cell clusters characterized in this dataset. **C)** UMAP feature plot shows the relative expression levels of *NICIR3* transcripts in lamprey peripheral blood leukocytes.

**Supplemental Figure 10**. Amino acid sequences of lamprey SYK/ZAP-70-like (SZL) proteins. Predicted amino acid sequences of **A)** lamprey SYK/ZAP-70 like-1 (SZL-1) and **B)** lamprey SYK/ZAP-70 like-2 (SZL-2).

**Supplemental Figure 11**. Amino acid sequence alignment analysis of human SYK and ZAP-70 vs. lamprey SZL-1 and SZL-2. Sequences were aligned using the Clustal omega program using default settings. The N-terminal SH2 domain is in red, interdomain A is in blue, C-terminal SH2 domain is in orange, and kinase domain is in green. Conserved basic residues (arginine or lysine) within the kinase domains are in magenta. Asterisk (*) represents sequence identity; a colon (:) indicates conservation of strongly conserved properties; a period (.) indicates conservation of weakly similar properties.

**Supplemental Figure 12**. Structural models of SYK family kinase tandem SH2 domains. **A**) AlphaFold 3 models of human and lamprey SYK-family kinase tandem SH2 domains bound to the lamprey NICIR3 ITAM, chosen because its tyrosine-proximal motifs conform to the canonical jawed vertebrate motif. All tandem SH2 domain models show overall structure consistent with crystal structures, with the C-SH2 domain bound to the first phosphotyrosine (pY) in the ITAM and the N-SH2 domain bound to the second pY. Top panels show structures colored by domain, with key features highlighted. Bottom panels show pLDDT scores mapped onto structures. **B**) Visualization of the +3 residue binding pocket in the N-SH2 domains of ZAP-70 and SZL-2, in the same models shown in panel A. The ZAP-70 model show a clear hydrophobic pocket, lined by the $\beta$E-F loop, G93, and other residues, which fits the +3L on the ITAM. The SZL-1 model shows a remodeled pocket, containing R104 in place of G93, and a larger $\beta$E-F loop.

**Supplemental Figure 13**. Summary of microsynteny analysis for SYK-family kinase genes across vertebrate phylogeny. Shown are lists of genes that are located within the 50 genes upstream and downstream of the *SYK-like* gene in an invertebrate (Florida lancelet, *Branchiostoma floridae*), *SZL1*, *SZL2* genes in jawless vertebrates (sea lamprey, *Petromyzon marinus*; Atlantic hagfish, *Myxine glutinosa*), and *SYK* and *ZAP70* in jawed vertebrates (thorny skate, *Amblyraja radiata*; spotted gar, *Lepisosteus oculatus*; chicken, *Gallus gallus*; and human, *Homo sapiens*). Where indicated, some genes are shown that are located farther than 50 genes away but on the same chromosome. Asterisks indicate genes with related but slightly different NCBI-assigned gene names. Legend shows the color code indicating whether genes are located near SYK-family kinase genes in the indicated combinations of species.

**Supplemental Figure 14**. Amino acid sequences of selected lamprey SRC-family kinases. Predicted amino acid sequences of **A)** lamprey SRCA kinase-1 (SRCA-1), **B)** lamprey SRCA kinase-2 (SRCA-2), **C)** lamprey SRCB kinase-1 (SRCB-1), and **D)** lamprey SRCB kinase-2 (SRCB-2).

**Supplemental Figure 15**. Amino acid sequence alignment analysis of the human SRCB kinases BLK, HCK, LCK, and LYN, vs. lamprey SRCB kinase homologs. Sequences were aligned using the Clustal omega program. The unique domains are in purple, SH3 domain is in red, SH2 domain is in blue, and kinase domain is in green.

**Supplemental Figure 16**. Summary of microsynteny analysis for SRC family kinase genes across vertebrate phylogeny. Shown are lists of genes that are located within the 50 genes upstream and downstream of the *SRCA/B-like* gene in an invertebrate (Florida lancelet, *Branchiostoma floridae*), *SRCB1* genes in jawless vertebrates (sea lamprey, *Petromyzon marinus*; Atlantic hagfish, *Myxine glutinosa*), and *BLK*, *HCK*, *LCK*, and *LYN* in jawed vertebrates (thorny skate*, Amblyraja radiata*; spotted gar, *Lepisosteus oculatus*; chicken, *Gallus gallus*; and human, *Homo sapiens*). Where indicated, some genes are shown that are located farther than 50 genes away but on the same chromosome. Asterisks indicate genes with related but slightly different NCBI-assigned gene names. Legend shows the color code indicating whether genes are located near SRC-family kinase genes in the indicated combinations of species.

**Supplemental Figure 17**. Summary of microsynteny analysis for SRC-family kinase genes across vertebrate phylogeny. Shown are lists of genes that are located within the 50 genes upstream and downstream of the *SRCA/B-like* gene in an invertebrate (Florida lancelet, *Branchiostoma floridae*), *SRCB2* genes in jawless vertebrates (sea lamprey, *Petromyzon marinus*; Atlantic hagfish, *Myxine glutinosa*), and *BLK*, *HCK*, *LCK*, and *LYN* in jawed vertebrates (thorny skate*, Amblyraja radiata*; spotted gar, *Lepisosteus oculatus*; chicken, *Gallus gallus*; and human, *Homo sapiens*). Where indicated, some genes are shown that are located farther than 50 genes away but on the same chromosome. Asterisks indicate genes with related but slightly different NCBI-assigned gene names. Legend shows the color code indicating whether genes are located near SRC-family kinase genes in the indicated combinations of species.

**Supplemental Figure 18**. Differential expression of multiple signaling protein homologs in T-like vs. B-like cells. **A)** Heat map displays the relative expression levels of selected genes in T-like, B-like, myeloid-like cells, thrombocytes and red blood cells. Vertical lines represent signal for a single cell within each cluster. A random sample of 200 cells per indicated cluster are displayed in the heatmap, except for the thrombocyte cluster, which only contained 167 total cells. **B)** UMAP feature plots show the relative expression levels of the indicated genes in each of the cell clusters analyzed in this dataset. **C)** The table summarizes a curated list of signaling protein genes, categorized by protein family in each row, and the columns separate genes by the cell cluster(s) in which each gene is most highly expressed.

**Supplemental Figure 19**. Characterization of lamprey PTPRC-like (CD45-like) phosphatase. **A)** Gene and protein accession numbers for sea lamprey PTPRC-like, referred to as lamprey CD45 here. Predicted amino acid sequence is shown. **B)** Phylogenetic tree based on amino acid sequence alignments of the intracellular phosphatase domains of the indicated CD45 homologs. Numbers indicate the percent bootstrap support. Accession numbers for the sequences used in this analysis are listed in Table 7.

**Supplemental Figure 20**. Alignment of human and lamprey D1 and D2 phosphatase domains.

Amino acid sequence alignment of human PTPRC/CD45 (NP_002829.3); human PTPRK (NP_001278913.1); human PTPRM (NP_002836.3); human PTPRZ (NP_001356325.1); human PTPRG (NP_002832.3); sea lamprey CD45 (XP 075924918.1). Alignment was performed using the Clustal omega program using default parameters for multiple sequence alignments. D2 phosphatase domains are shown in gray boxes. Conserved phosphatase motifs, including KNRY, WPD, the PTP signature motif, and Q-rich motif are highlighted in yellow. The acidic loop unique to PTPRC/CD45 D2 domains is highlighted in blue.

**Supplemental Figure 21**. Structural similarity and evolutionary relationship between lamprey and human CD45 homologs. **A)** Amino acid sequence alignment of the human and lamprey CD45 D1 and D2 domain PTP motifs modeled in panels A-D. Arrowheads point to the conserved cysteine residues and conserved glycine residues (in D1 domains) and glutamine or serine residues in human and lamprey D2 domains. **B)** Crystal structure of human CD45 D1 substrate-trapping variant (C828S), in which a serine residue is substituted for the catalytic cysteine, allowing stable binding of a tyrosine-phosphorylated peptide without hydrolysis (PDB ID: 1YGU). Surface and stick representations of the glycine 833 backbone at the partial-positive N-terminus of the phosphate-interacting α-helix are also shown. **C)** The crystal structure of human CD45 D2 (also from PDB ID: 1YGU), aligned on CD45 residues 828-851 (encompassing the catalytic cysteine and the phosphate-interacting helix of D1), showing steric clashes with modeled phosphotyrosine (pY) as a result of the glycine’s replacement with glutamine (Q) in the D2 sequence. **D-E)** Alphafold 3 models of lamprey CD45 (accession number AF-A0AAJ7TC07-F1) D1 and D2 domains, similarly aligned to reveal potential clashes with the phosphotyrosine-binding site. **D)** Lamprey CD45 D1 retains the conserved glycine. **E)** In the lamprey CD45 D2, a serine residue at the equivalent position. **F)** Summary of microsynteny analysis for *CD45* genes across vertebrate phylogeny. Shown are lists of genes that are located within the 50 genes upstream and downstream of *CD45* genes in jawless vertebrates (sea lamprey, *Petromyzon marinus*; Atlantic hagfish, *Myxine glutinosa*) and in jawed vertebrates (thorny skate, *Amblyraja radiata*; spotted gar, *Lepisosteus oculatus*; chicken, *Gallus gallus*; and human, *Homo sapiens*). Asterisks indicate genes with related but slightly different NCBI-assigned gene names. Legend shows the color code indicating whether genes are located near SRC family kinase genes in the indicated combinations of species.

**Supplemental Figure 22**. Characterization of a lamprey CSK-like protein. **A)** Predicted amino acid sequence of sea lamprey C-terminal SRC kinase (CSK). **B)** Amino acid sequence alignment analysis of human versus lamprey CSK. Alignment was performed using the Clustal omega program using default parameters. Regions corresponding to human CSK SH3 (red), SH2 (blue), and kinase domains (green) are highlighted.

**Supplemental Figure 23.** Evolutionary relationship between lamprey CSK and jawed vertebrate CSK. **A)** Phylogenetic tree based on alignment of full-length amino acid sequences of CSK homologs across vertebrate phylogeny. Numbers indicate the percent bootstrap support. Accession numbers for the sequences used in this analysis are listed in Table 8. **B)** Summary of microsynteny analysis for *CSK* genes across vertebrate phylogeny. Shown are lists of genes that are located within the 50 genes upstream and downstream of *CSK* in an invertebrate (Florida lancelet, *Branchiostoma floridae*), jawless vertebrates (sea lamprey, *Petromyzon marinus*; brown hagfish, *Eptatretus atami*), and in jawed vertebrates (thorny skate*, Amblyraja radiata*; spotted gar, *Lepisosteus oculatus*; chicken, *Gallus gallus*; and human, *Homo sapiens*). Where indicated, some genes are shown that are located farther than 50 genes away but on the same chromosome. Asterisks indicate genes with related but slightly different NCBI-assigned gene names. Legend shows the color code indicating whether genes are located near SRC family kinase genes in the indicated combinations of species. The brown hagfish (*E. atami*) *CSK* gene was selected for this analysis because it was not yet determined which chromosome contains the *CSK* gene in the Atlantic hagfish (*M. glutinosa*) at the time this analysis was performed.

**Supplemental Figure 24**. Amico acid sequences of lamprey SLP-family proteins. Predicted amino acid sequences and accession numbers of **A**) SLP-1, **B**) SLP-2 and **C**) SLP-3. The candidate SH2 domain sequences are highlighted in blue. All tyrosine residues that are not within the SH2 domains are in red, and tyrosine residues within YxxP motifs, where x is any amino acid, are highlighted in yellow.

**Supplemental Figure 25**. Amino acid sequence alignment analysis of human versus lamprey SLP-family homologs. **A**) Shown is a selection of C-terminal amino acid sequence of the indicated proteins. The SH2 domain sequences of human SLP proteins

(Hs_SLP-76, Hs_SLP-65, and Hs_CLNK) and lamprey SLP-like proteins (Pm_SLP-1, Pm_SLP-2, and Pm_SLP-3) were aligned with the Clustal Omega software using default settings. A selection of C-terminal amino acid sequence is shown, and the SH2 domain sequences are in blue. **B**) Amino acid sequences containing the N-terminal tyrosine residues in the indicated proteins were aligned manually. YxxP motifs are highlighted in yellow. All tyrosine residues in the selected sequences are in red. **C**) Phylogenetic tree based on alignment of SH2 domain amino acid sequences of lamprey SLP-like homologs across jawed vertebrate phylogeny. Sea lamprey homologs are in red. Numbers indicate the percent bootstrap support. Accession numbers for the sequences used in this analysis are listed in Table 9.

**Supplemental Figure 26**. Summary of microsynteny analysis for *SLP*-family adaptor genes across vertebrate phylogeny. Shown are lists of genes that are located within the 50 genes upstream and downstream of the *SLP*-like (*SLP-L*) gene in an invertebrate (Florida lancelet, *Branchiostoma floridae*), *SLP*-family genes in jawless vertebrates (sea lamprey, *Petromyzon marinus*; Atlantic hagfish, *Myxine glutinosa*), and *SLP76*, *SLP65*, *CLNK* in jawed vertebrates (thorny skate*, Amblyraja radiata*; spotted gar, *Lepisosteus oculatus*; chicken, *Gallus gallus*; and human, *Homo sapiens*). The hagfish *SLP1*, *SLP2* genes analyzed here are located on Chromosome 3. The double lines indicate that the genes listed above and below are on the same chromosome but the two lists are not continuous. Where indicated, some genes are shown that are located farther than 50 genes away but on the same chromosome. Asterisks indicate genes with related but slightly different NCBI-assigned gene names. Legend shows the color code indicating whether genes are located near *SLP*-family genes in the indicated combinations of species.

**Supplemental Figure 27**. Amico acid sequences of lamprey TEC family kinases. Predicted amino acid sequences of **A)** TEC-1 and **B)** TEC-2. **C)** Phylogenetic tree of full-length amino acid sequences of lamprey TEC-like homologs across jawed vertebrate phylogeny. Numbers indicate the percent bootstrap support. The two lamprey TEC homologs are indicated in red. In this comparative analysis, the BTK sequence for the lesser devil ray (*Mobula hypostoma*) was used in place of the thorny skate BTK (*A. radiata*) as a representative sequence from the chondrichthyan class of jawed vertebrates. This is because there is no annotated *BTK* gene in the *A. radiata* reference genome at the time of analysis. Accession numbers for the sequences used in this analysis are listed in Table 10.

**Supplemental Figure 28**. Amino acid sequence alignment analysis of human BTK, ITK, TEC, and TXK versus lamprey TEC-like homologs. Alignment was performed using the Clustal omega program. The PH domains of human BTK, ITK, and TEC are in red. Human TXK lacks a PH domain. Proline-rich regions are in orange, SH3 domains are in blue, SH2 domains are in green, and kinase domains are in purple.

**Supplemental Figure 29**. Summary of microsynteny analysis for *TEC* family kinase genes across vertebrate phylogeny. Shown are lists of genes that are located within the 50 genes upstream and downstream of the *TEC-like* (*TEC-L*) gene in an invertebrate

(Florida lancelet, *Branchiostoma floridae*), *TEC1*, *TEC2* genes in jawless vertebrates (sea lamprey, *Petromyzon marinus*; Atlantic hagfish, *Myxine glutinosa*), and *BTK*, *ITK*, *TEC*, and *TXK* in jawed vertebrates (thorny skate*, Amblyraja radiata*; spotted gar, *Lepisosteus oculatus*; chicken, *Gallus gallus*; and human, *Homo sapiens*). The two hagfish *TEC1*, *TEC2* genes analyzed here are from the brown hagfish (*E. atami*). We anlayzed these genes because the locus containing the *TEC1* gene in the Atlantic hagfish (*M. glutinosa*) was not fully resolved at the time of analysis (not shown). Where indicated, some genes are shown that are located farther than 50 genes away but on the same chromosome. Asterisks indicate genes with related but slightly different NCBI-assigned gene names. Legend shows the color code indicating whether genes are located near *TEC* family genes in the indicated combinations of species.

**Supplemental Figure 30**. Amino acid sequences of lamprey VAV-like guanine nucleotide exchange factors. Predicted amino acid sequences of **A)** VAVL-1 and **B)** VAVL-2. **C)** Phylogenetic tree based on alignments of full-length amino acid sequences of lamprey VAV-like homologs across jawed vertebrate phylogeny. Numbers indicate the percent bootstrap support. The two lamprey VAV-like homologs are indicated in red. In this comparative analysis, the VAV3 sequence from the Australian ghostshark (*Callorhinchus milii*) was used in place of the thorny skate VAV3 as a representative sequence from the chondrichthyan class of jawed vertebrates. This is because there was no VAV3 annotated gene sequence in the *A. radiata* reference genome at the time of analysis. Accession numbers for the sequences used in this analysis are listed in Table 11.

**Supplemental Figure 31**. Amino acid sequence alignment analysis of human VAV1-3 and lamprey VAV-like homologs. Alignment was performed using the Clustal omega program. The potential calponin homology domains are in red, DBL homology domain in blue, PH domain in green, SH3 domain 1 in purple, SH2 domain 1 in orange, and SH3 domain 2 in brown. Acidic region tyrosine phosphorylation sites highlighted in yellow and proline rich regions highlighted in teal.

**Supplemental Figure 32**. Summary of microsynteny analysis for *VAV* family GTPase genes across vertebrate phylogeny. Shown are lists of genes that are located within the 50 genes upstream and downstream of the *VAV-like* gene in an invertebrate (Florida lancelet, *Branchiostoma floridae*), *VAVL1, VAVL2* genes in jawless vertebrates (sea lamprey, *Petromyzon marinus*; Atlantic hagfish, *Myxine glutinosa*), and *VAV1-3* in jawed vertebrates (thorny skate*, Amblyraja radiata*; spotted gar, *Lepisosteus oculatus*; chicken, *Gallus gallus*; and human, *Homo sapiens*). Where indicated, some genes are shown that are located farther than 50 genes away but on the same chromosome. Asterisks indicate genes with related but slightly different NCBI-assigned gene names. Legend shows the color code indicating whether genes are located near *VAV* family genes in the indicated combinations of species.

**Supplemental Figure 33**. Amino acid sequences of lamprey GRB2 like homologs. Predicted amino acid sequences of **A)** lamprey GRB2 like-1 (GRB2L-1) and **B)** GRB2 like-2 (GRB2L-2). **C)** Phylogenetic tree based on alignment of full-length amino acid sequences of GRB2 family protein homologs across jawed vertebrate phylogeny. Numbers indicate the percent bootstrap support. The two lamprey GRB2-like proteins are in red. Accession numbers for the sequences used in this analysis are listed in Table 12.

**Supplemental Figure 34**. Amino acid sequence alignment analysis of human GRB2, GRAP, and GRAP2 vs. lamprey GRB2-like homologs. Alignment was performed using the Clustal omega program using default settings. The N-terminal SH3 domain is in red, SH2 domain in blue, and C-terminal SH3 domain in green.

**Supplemental Figure 35**. Summary of microsynteny analysis for *GRB2* family adaptor genes across vertebrate phylogeny. Shown are lists of genes that are located within the 50 genes upstream and downstream of the *GRB2-like* (*GRB2-L*) gene in an invertebrate (Florida lancelet, *Branchiostoma floridae*), the *GRB2L1, GRB2L2* genes in jawless vertebrates (sea lamprey, *Petromyzon marinus*; Atlantic hagfish, *Myxine glutinosa*), and *GRB2*, *GRAP*, *GRAP2* in jawed vertebrates (thorny skate*, Amblyraja radiata*; spotted gar, *Lepisosteus oculatus*; chicken, *Gallus gallus*; and human, *Homo sapiens*). Where indicated, some genes are shown that are located farther than 50 genes away but on the same chromosome. Asterisks indicate genes with related but slightly different NCBI-assigned gene names. Legend shows the color code indicating whether genes are located near *GRB2* family genes in the indicated combinations of species. Notes: In the thorny skate (*A. radiata*) reference genome (NCBI), LOC116966957 is annotated as Periaxin, but amino acid sequence alignment analysis suggests the presence of two

SH3 domains and an SH2 domain with a longer linker connecting the SH2 domain and C-terminal SH3 domain, which is consistent with the domain organization in GRAP2 (not shown).

**Supplemental Figure 36**. Amino acid sequences of lamprey PLCγ (PLCG)-like homologs. Predicted amino acid sequences of **A)** lamprey PLCG-like-1 (PLCGL-1) and **B)** lamprey PLCG-like-2 (PLCGL-2).

**Supplemental Figure 37**. Amino acid sequence alignment analysis of human PLCG1 and PLCG2 vs. lamprey PLCG-like homologs. Alignment was performed using the Clustal omega program. The potential PH domain is in blue, EF hands in gray, PLC boxes X and Y in teal, split PH domain in red, N-terminal SH2 domain in orange, C-terminal SH2 domain in green, SH3 domain in purple, and C2 domain in brown. Potential tyrosine phosphorylation site in yellow.

**Supplemental Figure 38**. Evolutionary relationship between jawed and jawless *PLCG* genes. **A**) Phylogenetic tree based on alignment of full-length amino acid sequences of PLCG-1 and PLCG-2 homologs across vertebrate phylogeny. Numbers indicate the percent bootstrap support. The lamprey PLCGL-1, PLCGL-2 proteins are in red. Accession numbers for the sequences used in this analysis are listed in Table 13. **B**) Summary of microsynteny analysis for *PLCG1*, *PLCG2*, and *PLCGL1*, *PLCGL2* genes across vertebrate phylogeny. Shown are lists of genes that are located within the 50 genes upstream and downstream of the *PLCG-like* (*PLCG-L*) gene in an invertebrate

(Florida lancelet, *Branchiostoma floridae*), *PLCGL1*, *PLCGL2* genes in jawless vertebrates (sea lamprey, *Petromyzon marinus*; Atlantic hagfish, *Myxine glutinosa*), and *PLCG1*, *PLCG2* in jawed vertebrates (thorny skate*, Amblyraja radiata*; spotted gar, *Lepisosteus oculatus*; chicken, *Gallus gallus*; and human, *Homo sapiens*). Where indicated, some genes are shown that are located farther than 50 genes away but on the same chromosome. Asterisks indicate genes with related but slightly different NCBI-assigned gene names. Legend shows the color code indicating whether genes are located near *PLCG* family genes in the indicated combinations of species.

**Supplemental Figure 39**. Comparison of jawed versus jawless vertebrate antigen receptors, associated proteins, and receptor-proximal signaling pathways. **A**) TCR and **B**) BCR receptor complexes are shown in complex with CD3 chains and Ig$\alpha,\beta$ chains, respectively. ITAMs are indicated in yellow. Simplified receptor-proximal pathways are shown, organized in approximate sequential order from top to bottom, and color coded by gene family or signaling function. **C**) Predicted VLRA receptor complex with GPIBB-A and GP9-A and **D**) predicted VLRB complex with GPIBB-B and GP9-B. Homologs of each family of signaling proteins are shown. Red dashed lines represent potential interactions between the lamprey signal protein homologs. Black boxes with yellow Y represents half of an ITAM-like motif with YxxL/V sequence where x equals any amino acid.
