## Supplemental Figures 1-39 for "Jawless vertebrate antigen receptors associate with platelet glycoprotein-like receptors and signal through ITAMs"

### Supplemental Figure 1

**A**

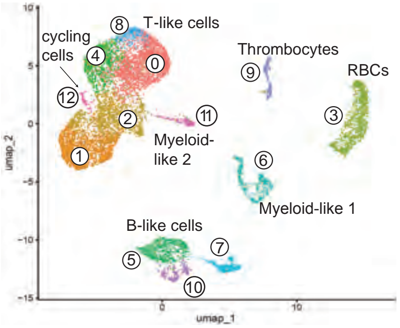


#### SYK-family kinases

**B**

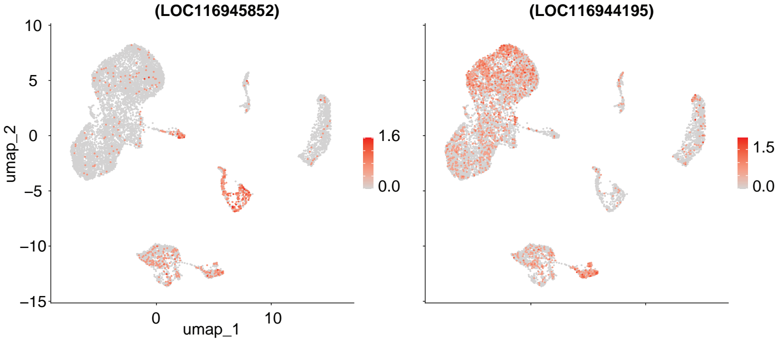


#### SRC-family kinases

**C**

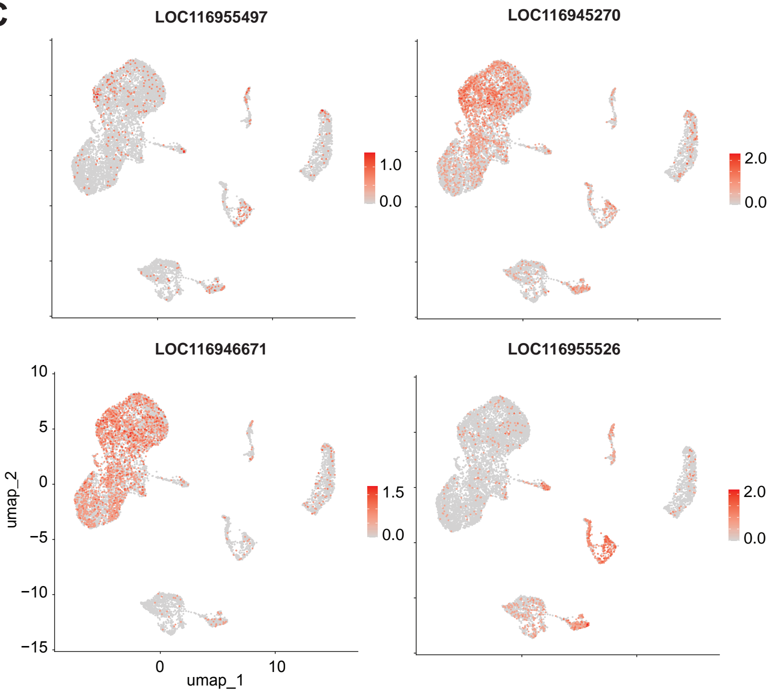


**D**

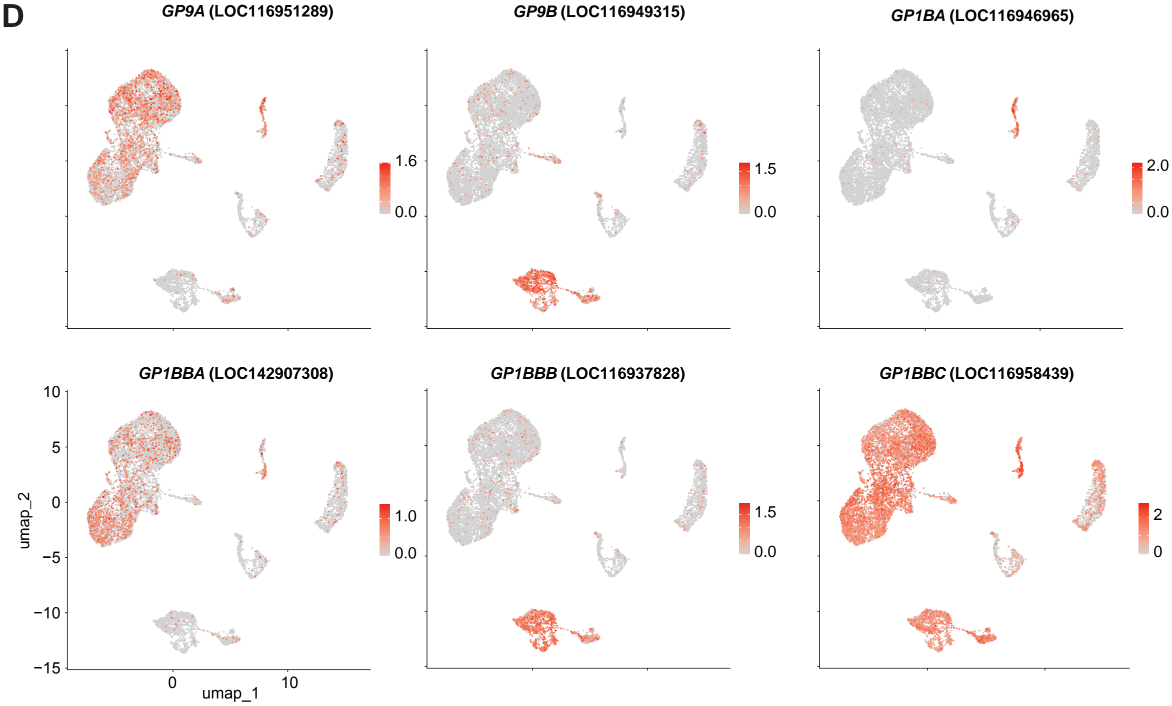

### Supplemental Figure 2

▲ Intron boundary

(yellow) Candidate ITAM

#### A Sea lamprey Platelet glycoprotein IX-A (GP9-A)

**Gene accession number: LOC116951289**
**Protein accession number: XP_032825700.2**

(coding sequence is on a single exon)

```
MASVKPSLALALLVCCATAVGALPTGCTFGPKDNTATCTEFSYLSELPETVTHLTLRNSSLTNVPVGSLDRLLGSLKELTIEMNL
TCDCNTMYLKRLAQDKLIINGANCRYLDTQKDVNYLTGNEFPGVCAKAPPHCNEMLLRDSGLHIAYLVFLVPLVYSYLGLRPLVS
HRRDGRYKGGKAEYERIVNSKAPSAPAGEKIYEDVDTKF
```

#### B Sea lamprey Platelet glycoprotein IX-B (GP9-B)

**Gene accession number: LOC116949315**
**Protein accession number: XP_032822357.1**

```
MPALALWCAFALLHGAAACPAGCICYRDSTVDCSKKGLTEFPTDVPSNTKRLLLQGNQLQTVPPGALDHLHRLMKLTLEDNPWHC
                                                       ▲
DCSIRYLVLWLHDAAQLERVNATCGKPKFLMRTLISTLSGLELGTECARPHSISCWEVAQRDIGLHIIYATLLLPLGYCYLWYRG
                               ▲
GGEDGARARAASRLRRSQRASRLAAIAAEDIYEDIDGRIMATGAL
```

#### C Sea lamprey Platelet glycoprotein IB-beta A (GPIBB-A)

**Gene accession number: LOC142907308**
**Protein accession number: XP_075912775.1**

```
MSSPTTSARRRPSGPPPPPPPPPPLPAPPPPPLLLLLLLTASAMPAAARPSDGGLPAGCSRLASDRSAVECSRAFSGDSGFSDDE
PAALIGKISFADAGLERLADGAFDALRELGAVDLGGPAANRWRCDCGVWYLRSWLAKQADQGPGPGERCAWPPRLRGRVVALLST
EEALRGCLPACPGALASHAGLYLSAAAHGALVLTLVYLVHKLRRQNLEYDIYQEANEESPYELGETSTRKTKTKGGGGGGGGGGG
                                            ▲
DGDTSGYAPVGPLRKEEQYAALAPAGKGGGGGGGGGGGGGNAGLAKRKGVKQQGL
```

#### D Sea lamprey Platelet glycoprotein IB-beta B (GPIBB-B)

**Gene accession number: LOC116937828**
**Protein accession number: XP_075908851.1**

```
MPARRLLLLHHHLHLLLLPPLLITSLGASPCPRPCQCEGTAVRCDGRNLSAFPHDIPRDATAVLLHDNNIARVPEGALEALPRLR
▲
AITLHGNPLLCDCGVAYLHAWLRQNLGTGAGGGEEGSRSRLNVRCAGPPALCGRRIALLSYREAWGSCERGCFWLSASQAALYVF
GLAHASLALLLAGFACLGSRARADELREEAEYEDIARAVDAEYEIIGGGGGGGGGRAASR
```

#### E Sea lamprey Platelet glycoprotein IB-beta C (GPIBB-C)

**Gene accession number: LOC116958439**
**Protein accession number: XP_075912757.1**

```
MAPAITICLPWREIPLSRSSGETKLPPLSSTSAMLLLLLLRLLPLLLLLLVPPCTAGDDDCPLHCDCNLTVIDCEGRLGQGRGL
TTVTNGNATTLKLRKNPGLGVIPSGAFDFIEKLRQVELDAHGWDCGCDVDYLRGWLLMQPNRMDYRHVTCSTPPHLEGRIVMYL
                                                                    ▲
GPDEVAADCRRTCDLTVTSQGLAYATLLLHGALVCFLASRRAPGQGAERRTPLEGSDAGGGGGRRRWRRRRRRWRRSGRRRRTL
RAGQGRSRPHLRPP
```

#### F Sea lamprey Platelet glycoprotein IB-alpha-like (GPIBA)

**Gene accession number: LOC116946965**
**Coding sequence accession number: QB388376**

```
MPLHELQFASLVLICLLLPSCSSDGRDESCDIGPDNAGRLRANCSSRGLRDFPTNLRTDIKVLWLTSNHLVAPMWAALEGLPL
        ▲
LEELDLAHNRIVSVTPRAAMPILHIDASHNELTELPPLGFLRRLTRLKINDNQIAHLPADAFAALVDLQELFLGNNRLGTLDQ
SSFTNMDSLRMLSVPGNDLASVSADLMSSMTNLDVLDISNNSLKSLPSGFFEPVFLSYFYGYQNQWICDCSVAYFWEWMHDMN
DDKVYNSLLQKDIESILCSDHGPHSATPLYNLDKDSFCPATHDPSTNVAIPTFPIPVVKTTPRPATTASPSAPTTVQGKPTTA
FQKMTTVSSTTAEMTTAQVTNVPSTVRATLRTTVEASTAVPSAAATRVKTTPWVASTGEATASRVIAARAQTTTRSSGDFTNA
TRVQTTLATAAPATTTARAVATTAADAPSSTAAAPATLHNPTTSPRQTTAALGAALTRTSTRSRATPEGDGDGGGGGEPTTAR
RDATVEGTATARTSASARTQRWCLCRPEEAAAPPETSRENPCDNRFRPPPTEGGLTDGFLSDASLSDALVSHLKRLTTTRCLR
YGIFPWLLHLIHALLFLALIFCILQLRGYLVAERHAASCLTKQGRRRPDYLSRRFQHEIINHPLNLRHRRQLPMGEGTLPSVE
TKPFVFRLRHVPEKDPGPEVSIVYC
```

### Supplemental Figure 3

#### GP9 amino acid sequence alignment

```
               SP                                   LRRNT                              LRR
Hs_GP9   MPAWGALFLLWATAEATK-------------DCPSP-CTCRALETMG--LWVDCRGHGLTALPAL-PARTRHLLLANNSLQSVPPGAFD
Gg_GP9   MNKAEFIAAAGFAISLLFHVIQTE-------VCPPS-CNCKPLEETKGLQ-IDCSSRKLKEVPAL-PINTKRLYLQNNSLTTVSPGAFD
Xt_GP9   MWFCPKVMLLGILLLGSCHGD----------NCPTE-CSCSTLALGK--LIIDCSRRELQKVPAL-PVATQELYLQQNQLSTIPPGAFE
Lc_GP9   MLVLGMFILIAFLSPAYAE------------SCPPL-CICKPVGTHG--LSINCSSKWLKEVPVLPPNTIE-LYLRNNHLTTVPAGKFD
Lo_GP9-A MRVCLRVTLLLFLSSSKAQ------------VCP-ASCRCAVSESSG--FKVNCSSQGLTKVPLL-PASTTELYLQKNLITTVPPGQLD
Lo_GP9-B MESPLPFLFLMLFHGAR--------------TCP-TPCTCAPLGTG--ELHVGCSRLGLHTLPTL-PDATVSLNLQYNQLTTVAPGSFD
Ar_GP9   MLAFAVSALFFFLDLPSVE------------LCP-VPCECTELRDHG--FRVDCSSKLLKEIPVL-PENTIELYLQENHLTTVAPGKFD
Cm_GP9-A MAWVSIASTHAMLACIGAPLILLLTLPVGGVPCPDP-CHCTPLSPGGLK--VDCSRLGLREVPAL-PENTSELYLQSNRLTAVAPGTFD
Cm_GP9-B MLMACGVVLLLACGSLGD-------------PCPAPCQCTSPAPQD---LMINCSFRGLWGVPAI-PEAATELYLHHNQLSSVPPGAFD
Pm_GP9_B MPALALWCAFALLHGAA--------------ACPAG-CICYRDST------VDCSKKGLTEFPTDVPSNTKRLLLQGNQLQTVPPGALD
Ga_GP9_B MLALVLWWALTLLPGKAEA------------ICPAG-CSCYANKT------VDCTKKGLTSFPMDIDSQTRELLLQGNLLEEVPPGALD
Mm_GP9_B MLALVLCCALTLPLPSAA-------------ACPYS-CRCYANKT------VDCSKKGLTSFPTDVPSHTKELLLQGNQLEEVPPGALD
Eb_GP9_B MSMLNSSSFAALLLLFAMLLAAANSQDVKY-NCSLPGCKCTKKSQQTKFVNVDCQRTNPKIFFENLPEYTKTLKLNDTGLSYLPNGALD
Mg_GP9_B MSRLYSSSSAALLLLFAMLLAAANSESVPH-NCSLPGCTCTKENKSTKYVDVICQRSNPKMFFENIPAFTKSLKFNEAGLTYLPNGALD
Pm_GP9_A MASVKPSLALALLVCCATAVGALPT------GCTLGPKGNTA----------TCTEFSYLSELPETVT---HLTLRNSSLTNVPVGSLD
Ga_GP9_A MATLRPALVLALLVCCTAAARA---------ECDGVPPGP-----------VTCTDFTDASILAKLPGTTKILTLKHASLTHFPVGSLD
Mm_GP9_A MVLVKRALVLVILLRCTAAADVINVGD----VCKVNSNR------------VICTNFQHTTILSRLPDTITELTLNDSSVTHIPVGSLD
Mg_GP9_A MGPGMVPLPGMTSTHVTPILLLLLCSALTEAL--PEGCSYIDSDKKT----LECKNQETFPDLSRIPKSTTKLHFVKNAFTSLPFGSLD
Eb_GP9_A MGPAATQLPEVTSTQVTLILLLLLFSTCAKAY--PKECEYDDKT-------LKCNNLHTFPNQSDIPKDTTKMLFVRNQFTALPFGALD
```

```
            CP                                 LRRCT                                  STALK
Hs_GP9   HLPQ-LQTLDVTQNPWHC-DCSLTYLRLWL----EDRTPEALLQVRCASPSLAAHGPLGRLTGYQLGS-CG--WQLQASWVRP-----
Gg_GP9   SLLS-LEEIKIFDNPWNC-DCHILYLKLWM----EDLSESSLANIRCATPAAVRMKPLKQLTGNELGI-CK--RLLPIKSLE------
Xt_GP9   HLNA-LRKVNLSHNPLHC-DCTLRPLRSWL---DTEGL---DSGAVCLTPPALRGKPLALVAPGQMAS-CL--G-PLTLCSH------
Lc_GP9   SLIN-LQKVDLSNNHWNC-DCNILYLKNWL---EDQGNAILAN-ITCSSPPHKKMKPINQLTWKVFAY-CS--NLKPIKCYDFLWRD-
Lo_GP9-A KLTS-LQKINFSGNPWHC-SCDIRYLKAWL---DDHAASPSSVEVLCFTPPALAHRPLLQLAEKDFSE-CA--RRRCAGFVFND----
Lo_GP9-B KLRN-LRTLQLAHNPWVC-DCDIVYLKHWL---EDNKVNVMVEEVKCAKPAHTKGRAITQLHGNEFPG-CN--PSRKLDCSGYFKR--
Ar_GP9   KLQN-LRKLNLSSNPWNC-DCHIAYLKHWL---EDQKL-ISDSSVLCSTPAVINGKHILNLTGNEYPA-CK--NHELILCKLIIHRN-
Cm_GP9-A KPRD-LRRVELSNNPWVC-DCQIAYLRQWL---RGQELRMERK-IRCSSPASAKGKRVSRVT-EEQSS-CR--GWWSVQCQHFIR---
Cm_GP9-B RLLG-LRKLYLHGNPWDC-DCHIAYLRQWL---QNQDTASTGEGPVCAQPVAVRAQPIVGLRGVEYST-CL--PGRPPACRAV-----
Pm_GP9_B HLHR-LMKLTLEDNPWHC-DCSIRYLVLWL---HDAAQLERVN-ATCGKPKFLMRTLISTLSGLELGTECA--RPHSISCWEVAQRD-
Ga_GP9_B RLPK-LKKLALADNPWRC-DCSVRYLVLWL---HDTPGLERDN-ATCGTPKFLMRTLIRSLSGLELGTECA--RLHTVTCWQLAQRD-
Mm_GP9_B HLLN-LQKLTLADNPWRC-DCTVRYLVLWL---HDNPGLERIN-ATCGKPKLFM-TPIHSLSGLELGTECT--RPDFITCWQLAQRD-
Eb_GP9_B NLHH-LEELHLGGNTWHC-DCQIIYLWQWF---QDNKN-IIKGQVFCHTPQEFQGKEIKALKGNDFVN-CL--KK-PPGCWELVLRD-
Mg_GP9_B RLHH-LEEVDFHKNPWHC-DCNIIYLRQWL---EDNMA-ISKGHPTCGTPNKLETTRVKDLTGNEFEN-CL-- KKPPGCWDLVLRD-
Pm_GP9_A RLLGGLKELTIEMN-LTC-DCNTMYLKRLA---QD-KLIINGANCRYL----DTQKDVNYLTGNEFPGVCA--KAPPHCNEMLLRDSG
Ga_GP9_A KLSN-LEQLNVEMN-LTC-GCDTMYLTKLS---RG-GVKIVKLQCKYNNGGSDAYKEVRDLTGNEFPGDCT--ESPPSCREMLLRDSG
Mm_GP9_A KLLNTLQKLTIEIN-LIC-DCNTMYLTRLA---KDFKIKLKIGACKVNDFEI----DVASLTGNEFADECA--TAAPSCYEMLLRDS-
Mg_GP9_A NLEN-LEELKFQGVAIDCRKCSISYLHTWLFYLQTEKRFIEADKVKCIDYGTTKNETVFYL-GTEPEE-CV--APTKCGS--------
Eb_GP9_A NLEH-LQELKFEGVSMDCRDCSITYLHTWLFYLNTKQGFKEANQVKCIYHNTGKHETVLYL-GTEPEE-CV--APTKCGSMVWPD---
```

```
              TM                                   CYTO
Hs_GP9   GVLWDVALVAVAALGLALLAGLLCATTEALD*
Gg_GP9   FFWRDLVLIAAATVTVILLGWVLKFSKKLVCQIKLSQYVSRRSLLQRHISKSYKLQ*
Xt_GP9   FLVTDAFLFLFLLILLLLMFLCLRTFQGMKFRIRVNESEMRVRNNWSPVIGSLKRRFLASVKSS*
Lc_GP9   VWLLSLALLVLILMSFAVWISKSLACCVVMNSSFTETSPTKRSKKEKLTSY*
Lo_GP9-A VFLIILLSTLLILLLLTLKTARSSAFIFNVDQRHTGMEMETLKSQKPRHRKRPEASYKTLLSKDPESPLEESNLTEDSEKLMPLLNME
Lo_GP9-B FLILAGIALLSLLLMAWLTWCSKRLLFLIAKKPL*
Ar_GP9   IGIFAVSLLVFLLLACAVHIAKHLSYRVFMAECPLRSNSQRKSGKKK*
Cm_GP9-A VDVLLSVAALLTLCLSACAIYIAKHLSFRVRLTNPNTLQPPPDHPRARHWKSL*
Cm_GP9-B YVRDVAVCGLAALLLVLLTYCVLRTRSEHFIFTPTSSNGDFLPLQPLLKPRSTGGRMGRGPGTAPWEGDRVVTARLRELPLPSCSSSS
Pm_GP9_B IGLHIIYATLLLPLGYCYLWYRGGGEDGARAR–AASRLRRSQRASRLAAIAAEDIYEDIDGRIMATGAL*
Ga_GP9_B IGLYVLYLLLLLPLGYSYLWYRGGRDGARASAARAFRHSQRASQLAAAVAGEDIYEDIDRRVMAAGRF*
Mm_GP9_B VGLHVLYALLLLPLGYCYLWYRGGGADGDQMSA---ARAVRRSQRASQMAGFSEDIYEDIDGRIATMGTF*
Eb_GP9_B MGLHMISIVLLIPLFSALCSIRSKALFSCKRAR------------AAEPPQSEESIYEEVDRSLASSAM*
Mg_GP9_B MGLHMISLLLLIPLFSALCSVRSKTLLSCKRARAAEPPQSEESIYEEVDRGLAFSAM*
Pm_GP9_A LHIAYLVFLVPLVYSYLGLRPLVSHRRDGRYKGG---------KAEYERIVNSKAPSAPAGEKIYEDVDTKF*
Ga_GP9_A LHIAYLLFLAPLVYSYLGLRPLVSHRRDTHLLNGQDTYV----LAEYARIPSMPDPDKIYEDLDVKQTTTKM*
Mm_GP9_A GLYIAYIVFLVPLIYSYVRLRPLVSHRRDTRLYSDELTYA---SPEYSRLPSAPDSEKIYEDLDANKTTSRV*
Mg_GP9_A VLWPDLGLHVLYAILIVPLAYSLHCMRNMTAGQGGDTLARQMSDTPYEHLLHNKIYEDLEEQAASPSAPHESPYEEINMKNRK*
Eb_GP9_A LGLHALYAILIVPLAYSLHCLRNMTAGQGGNTLKRRAS-----ETSYEHLLHHKIYEDLQEQAAAPSAPKESPYEEIHMKNRK*
```

### Supplemental Figure 4

#### GPIBB amino acid sequence alignments

```
                      SP                                                         LRRNT                             LRR
Hs_GPIBB    MGSGPRGALSLLLLLLAPPSRPAA-----------------------------GCPAPCSCAGTL-----VDCGRRGLTWASLPTAFPVDTT----ELVLTGNNLTALPPGLLD
Gg_GPIBB    MNSGILFLSLLGFLPSVIP----------------------------------TCPLPCKCATNI-----IDCMSKGLTVTRLPAAFRPSAE----IINLSYNRLTSIPSGLFD
Xt_GPIBB    MNMERWPVLLTLLLSVFPGTS--------------------------------SCPSSCRCGSGI-----VDCSQRGLSTKSLPASFPSFTE----VVHLNQNNLAYIPNGLLD
Lc_GPIBB    MMGEGGLLLCVLCLIPGVLL---------------------------------TCPSQCSCTGET-----VDCNGRELSIETLPIQFPLSTR----EIFLDNNQLASIPNGYFD
Lo_GPIBB    MKGGARLFQLLAALLPLLVME--------------------------------GCPAPCTCRRGT-----VDCSSRHLRTDGLPAAFPSDAT----RIRLHDNRLSSIPAGLFD
Ar_GPIBB    MMRRRETFLVFLSLLRVAIF---------------------------------QCPEACSCTGTS-----VDCSGQELNVSTIPRLFGNTIT----EIRLSNNKLSAIPNGLFD
Cm_GPIBB    MLMACGVVLLLACGSLG-----------------------------------DPCPAPCQCTSPAPQDLMINCSFRGLW--EVP-AIPEAAT----ELYLQHNQLSSVPPGAFD
Pm_GPIBB-B  MPARRLLLHHHLLLLPPLLITSLGAS---------------------------PCPRPCQCEGTA-----VRCDGRNL--SAFPHDIPRDAT----AVLLHDNNIARVPEGALE
Ga_GPIBB-B  MWRPPLQLPPLLFPLLLLLLPEATH----------------------------GCPEPCSCSGTA-----VNCEALGL--TQFPTKIPADAT----SVLLHDNAIRSVPRGALD
Eb_GPIBB-B  MEMAFIHLASLIFLITLHYSL--------------------------------ACPDGCNCTSTD-----VTCFNRTHL--GAPKEYLNKYTE---TIDLSFNNLTMIPDGSFS
Pm_GPIBB-A  MSSPTTSARRRPSGPPPPPPPPPPLPAPPPPPLLLLLLLTASAMPAAARPSDGGLPAGCSRLASDR--SAVECSRAFSGDSGFSDDEPAALIG---KISFADAGLERLADGAFD
Ga_GPIBB-A  MPTIQTQLCWTLILLLGAGGLCWA---------------------------LDRLPNGCDMSNVT-----ITCFSNFSEESLF--EFHADVT----VVNLTITNVTYLRAGMFD
Eb_GPIBB-A  MKSRSMAGTLIFLVSLCTVLQQIQ---------------------------------ACPCDEQET----I-CNCKETNIEILDQEIGSNFIT----LDFENTNLKKVKAGVFN
Pm_GPIBB-C  MLLLLLLRLLPLLLLLLVPPCTAGDD---------------------------DCPLHCDCNLTV-----IDCEGRLGQGRGLTTVTNGNAT---TLKLRKNPGLGVIPSGAFD
Eb_GPIBB-C  MGTHRTLVLIAVAYLFGSTLPAGCSAN--------------------------NCPSPCTCTWSK-----VDCSSKSQ--ASLPDTLPRYMT----DLMLNNNTLKNIPPGTFD

                 CP                                       LRRCT                            STALK                 TM
Hs_GPIBB    ALPALRTAHLGAN---PWRCDCRLVPLRAWLAGRPERA---------PYRDLRCVAPPALRGRLLPYLAEDELRAACAPGPLCWGA-----LAAQLALLGLGLLHALLLVLLLC
Gg_GPIBB    NLNSLQAVHLQGN---PWECDCDILYLRSWLQWQQNRT---------FYRDVRCASPAHLQGRVVAYLTEDEIISTCQ-YWYCSLALF---SQLVLIILLFLQAILVIFIIIYL
Xt_GPIBB    RLPQLRQVNLQQN---PWHCDCDILYLRGWLQGQQNKP---------LYRDITCASPEPLKGRVIMYLTEEELVTTCQ-YWYCNLA-----LVSQICLFLLITIQGILLIFIIL
Lc_GPIBB    SLKQVSGVFLSNN---PWVCDCDILYLRSWLQKHQNRH---------LYKDVVCSSPNSMRGRVIMYLTEDEVLSTCQ-FWHCNVA-----LVFQICLFIFISIQAILLIFIIV
Lo_GPIBB    RLPVLQGVSLHGN---PWACDCGLLYLRAWLLRQEHRG---------LYRNVTCSSPPGLRGRLVMYLAEEEVLSSCQ-YWYCDLA-----VLTQACLFLFVLLQAVLLVLVVV
Ar_GPIBB    TLHHLRSVSLDNN---PWTCDCNILYLRSWLLKQEDRS---------PYKQLTCSSPAELQSRRILYLTEDEVIATCD-DWYCRI------VLICQIGLVVFIAIQAILLIFVI
Cm_GPIBB    RLLGLRKLYLHGN---PWDCDCHIAYLRQWLQNQDTAS---------TGEGPVCAQPVAVRAQPIVDLRGAE-YSTCLRPPACRA------VYVRDVAVCGLAALLLVLLTYCV
Pm_GPIBB-B  ALPRLRAITLHGN---PLLCDCGVAYLHAWLRQNLGTGAGGGEEGSRSRLNVRCAGPPALCGRRIALLSYREAWGSCE--RGCFWLSASQ-AALYVFGLAHASLALLLAGFACL
Ga_GPIBB-B  YLPNLRLLTLHGN---PLRCGCDIAYLHTWLHQNLRSEA---EEGVKARLQARCVAPTHLCGRRVALLTSEEVRAECEARSGCFWMSVSQ-AGLSLLALAHLSLAFLVAVYSFA
Eb_GPIBB-B  GLKALQLVNLENN---PWICDCDIFYLYSWLIKQNTRT---------SYKSLRCTGPNNLKGRRIELLHEHEILSSCP-IHDCTWLITSHSALYLQVVVHAVITVSMLFFLA--
Pm_GPIBB-A  ALRELGAVDLGGPAANRWRCDCGVWYLRSWLAKQADQG---------PGPGERCAWPPRLRGRVVALLSTEEALRGCL--PACPGALAS--HAGLYLSAAAHGALVLTLVYLVH
Ga_GPIBB-A  GLPNLSEVLFPIN---NWICNCNIWPLHSWIKKQAAPS---------NYW-LRCKSPVQLSGRVIALLSLEEIMRDCL--PACLPALVSHGGLYASVAAHAGIVLALVYLV---
Eb_GPIBB-A  KANNLTNIKLNGT---KLVCDCDIMYLRSWLMKVSAKQ---------DIFQARCSSPSILKNRLIAFLSNSEIE--CQ--GFCSWVIVSQSVLYAFLSVHGIIIMALVHYV---
Pm_GPIBB-C  FIEKLRQVELDAH---GWDCGCDVDYLRGWLLMQPNRM---------DYRHVTCSTPPHLEGRIVMYLGPDEVAADCR--RTCDLTVTSQ-GLAYATLLLHGALVCFLA-----
Eb_GPIBB-C  IFDHLEHLELNDN---PWHCDCNIAYMRSWMIKNENRE---------QFKRVKCSSPEPLRGRVIMYLQPEELSAYCE-LFNCKYLNM---SQGSLYFTVIFHGSLIMTVAYLF

                      CYTO
Hs_GPIBB    RLRRLRARARARAAARLSLTDPLVAERAGTDES*
Gg_GPIBB    QRFRRMAAEARSTTRDLYQRADTWSLQEQ*
Xt_GPIBB    SLRRFQTIAREARRTAKELQYNSESYVYDNVPLHNYERT*
Lc_GPIBB    FLRRFEKLSKEANRTAKEIVQENDYVKILDDYQNSE*
Lo_GPIBB    FLRRFHRLAEAARGGPEESSPADADRPWLKARTE*
Ar_GPIBB    RFLRRFEALSGEAIRSSK*
Cm_GPIBB    LRTRSKHFIFTPTSSNGDFLPLQPLLKPRSTGGRMGRGPGTAPWEGDRVVTARLRELPLPSCSSSSLWGSSLQWNSQHTSEPEEERAFSDNMEILPQILATLHTKHNIKIKSS*
Pm_GPIBB-B  GSRARA--------DELREEAEYEDIARAVDAEYEIIGGGGGGGRAASR*
Ga_GPIBB-B  GRACAGSPCDGGKEGQEGEDEQYEDIAHALAVHYDFIDRDARLGR*
Eb_GPIBB-B  MKQTALS--------KLRNKDNEYNLIVKNAVSNTEYEVLQSKTSENKDG*
Pm_GPIBB-A  KLRRQVRQNLEYDIYQEANEESPYELGETSTRKTKTKGGGGGGGGGGGDGDTSGYAPVGPLRKEEQYAALAPAGKGGGGGGGGGGGGGNAGLAKRKGVKQQGL*
Ga_GPIBB-A  RKLQKQVRQRLEANIYMPTNLNDESPYSGREVVTPGGDYDRVRPLRQEDEYSGLARAGKGADGGTGAVTGDGGAGVVLANRKKAKQVI*
Eb_GPIBB-A  RRKEKVDKNLYMDFRTEDPYSVTQSSQPQGTGDYQVFRANDRATYDELNLQPGKDAGGPVITKRGSGK*
Pm_GPIBB-C  SRRAPGQGAERRTPLEGSDAGGGGGRRRWRRRRRRWRRSGRRRRTLRAGQGRSRPHLRPP*
Eb_GPIBB-C  RKRV*
```

### Supplemental Figure 5

#### GPIBA amino acid sequence alignments

```
                  SP                                              LRRNT                          LRR                  LRR
Hs_GPIBA MPLLLLLLLLPSPLHP----------------------HPIC--EVSKVASHLEVNCDKRNLTALP-PDLPKDTT------ILHLSENLLYTFSLATLMPYTRLTQLNLDRCELTKLQVDG------------
Gg_GPIBA MAVRFPALLPLILAALQPAAVPA-------------EPPPPCPWEMNKVKDIVEVNCTGRDLSAVP-AGLPENTG------ILLLNANRLLSVSTAAFQKLAALQDLDLSDNGLQAVLTEA------------
Xt_GPIBA MRRLLSLVLILLATWP--------------------ACSPSCTTEKNVVKDKQETQCTHMALTSVPIADIHKDTA------ILILKYNDLKSVTASTFKGLSLLLELDLSNNAMTNFKVEFAL----------
Lo_GPIBA MTCALLLPLLLLLLPLCCQT-----------------QTHGCHSDKDA-DHKPRISCTGMGLTAVP-QNLDLQTQ------VLVLTRNEFKILSWAAYTAFPALHELDLSENKIESLKLGKKGLGDGLGPAGV
Pm_GPIBA MPLHELQFASLVLICLLLPSCSS---------DGRDE---SCDIGPDN-AGRLRANCSSRGLRDFP-TNLRTDIK------VLWLTSNHLVAPMWAALEGLPLLEELDLAHNRIVSVTPRAAM----------
Eb_GPIBA MEGALCSVKGLDMATTAFTLLLLCLTLPSTSAEGRMDHPAACESALDK-IGRLRANCSLRRMTDLP-DDIKATTK------VLWMNHNFLVSPDWSHLNRLTVLEVADFSHNSISTISLKAPS----------

                LRR                       LRR                      LRR                           LRR                   LRR
Hs_GPIBA TLPVLGTLDLSHNQLQSLPLLGQ--TLPALTVLDVSFNRLTSLPLGALRGLGELQELYLKGNELKTLPPGLLT-----PTPKLEKLSLANNNLTELPAGLLNGLENLDTLLLQENSLYTIPKGFFG
Gg_GPIBA ALPSLKELLLSHNALEALPALQ---GLPALTRLALAHNKLQALAPTAFRAVLQLQDLDLRGNALRTLPEDVFM-----GLRALKDLDLSDNALEELPRGLLQDLVTLETLWLSGNRLRALPSGFFP
Xt_GPIBA GLEELNLANNSLDHIPNLS------LLTNLNKLILSHNRITSVPDAAFHHLKNLQQLYLQHNGIHYLSEQVFE-----RSQQLQTLDLSNNKLIGVPWHLISHAKKLDKFYLTGNRLMEIPDDFFE
Lo_GPIBA VLPALKKLRLNNNRIASLPPDAFQ-PVPSIMEIYLQSNLISQLSPTLFAKLPDLEVVELSNNKIQSLPADLMAQMTTMKLKTFAVQGNLITRLPDKFFANAN------------------------
Pm_GPIBA PILHIDASHNELTELPPLG------FLRRLTRLKINDNQIAHLPADAFAALVDLQELFLGNNRLGTLDQSSFT-----NMDSLRMLSVPGNDLASVSADLMSSMTNLDVLDISNNSLKSLPSGFFE
Eb_GPIBA SMYYLDLSYNNLTDLPSFQ------FLDKLTILKLNNNNLSFLADGAFSELPNIIELHLKNNNIRLLHDTVFH-----NLPSLTHIHLGNNYLSSLPLSLLEDQTDFEVLDISNNLLRIIPPGFFS

                CP                                      LRRCT
Hs_GPIBA SHLLP-FAFLHGNPWLCNCEILYFRRWLQDN-AENVYVWKQGVDVKAMTSNVASVQCDNSDKF---PVYKYPGKG-CPTLGDEGDTDLYDYYPEEDTEGDKVRATRTVVKFPTKAHTTPWGLFYSWSTASLDS
Gg_GPIBA EGHLFAYVFLTENPWHCDCDLVYLRSWILRN-EGSVYEPERGLGKTKVEVAPEKVLCQSPSEHLQKPIIRFKPN--CGHVGDAEEEEEYEYNDEESTPTHPLVASLSPVYPPSSEEPTTAPHTPTQPPLTTVS
Xt_GPIBA GLKNLAYVYLDDNPFRCNCASENFKTWVEVN-AFNIYTIK---D-GATTQDEYSVVCASPYKV---PLLNFSMDH-CSTEPSKPITTTPTPYVQPTQKARVLSTTQVRVPTTELTTSTQDTPTTRSPQTPTVP
Lo_GPIBA GGGEIPYVFLSHNPWICGCQVLYLQWWLDDQ-SHNVYLRK---SQNDIENLPDSVVCDSPSQYSQSSIIDLNKDQICPQGTETVTTTSEIITYPFTTSKMWGYLTTLTDRVPFTTEGPTLKPSSVSPNPATER
Pm_GPIBA -PVFLSYFYGYQNQWICDCSVAYFWEWMHDMNDDKVYNS--------LQKDIESILCSDHGPHSATPLYNLDKDSFCPATHDPSTNVAIPTFPIPVVKTTPRPATTASPSAPTTVQGKPTTAFQKMTTVSSTT
Eb_GPIBA -NVNIMYLYAFGNFWKCDCSALYFAEWILD--WGSLY------D-EHTFPNDSSVVCWEPKIHKGKALGELTEDELCVKTPIPLLAARTTRIYREELQKSTPPQKATTLSTMATTSSFSRTLLNRLSTILSSP

                                                                  STALK
Hs_GPIBA QMPSSLHPTQESTKEQTTFPPRWTPNFTLHMESITFSKTPKSTTEPTPSPTTSEPVPEPAPNMTTLEPTPSPTTPEPTSEPAPSPTTPEPTSEPAPSPTTPEPTSEPAPSPTTPEPTPIPTIATSPTILVSAT
Gg_GPIBA PLLTTPAGPSLAPTTFLTTPPSTVAPSTAPPASTSSTTTPPSTVQPSQPPSTATFHTAPRSTPHTPTISLPAAPSTDSHPQSPLTTLTASSPLTVPIRAFSVGPSVLPSPTNPESTSVATSSPSALMSPTLVV
Xt_GPIBA TSPLVDAPLPTTLASEPSTLKLSTTIKTQTTLKLEMPDVQNTTWTKTVSPMVEEHSTPTIYLDTQVPVAPVGIGRLQSWLAEPITRY----------------------------------------------
Lo_GPIBA RLATLLPTTTEFLSRSTTLAQTEVITTSAPRVHWTSLSTTERETIITTAQTTTSSPASSAAPTKLPTLFRVGTDPGTDGTSAGGTWKSLVTRPDTTSSIPMMSRSVGGWERASRDRAVWDGQKESAVRFF---
Pm_GPIBA AEMTTAQVTNVPSTVRATLRTTVEASTAVPSAAATRVKTTPWVASTGEATASRVIAARAQTTTRSSGDFTNATRVQTTLATAAPATTTARAVATTAADAPSSTAAAPATLHNPTTSPRQTTAALGAALTRTSA
Eb_GPIBA STRPPERTSARISQFLSKTSNISSSDSFTSSGESPTSFHSTKTTTSAPSSSLTSTATSAPSSTPLHEETSTLTVTHSSSSAETQSLLSSSLPIIRTETPRGAFADPTTTATTKMYTSYETILDTTSPDSTPMS

                                                                  STALK
Hs_GPIBA SLITPKSTFLTTTKPVSLLESTKKTIPELDQPPKLRGVLQGHLESSRNDPFLHPDF-----------------------------------------------------------------------------
Gg_GPIBA PNTTLSIHTPTLSAPLDTTPFPHPSPPLRPPLLCPCSTPAQTPSVLHSQTGVKGLPWKHWVLNH---------------------------------------------------------------------
Xt_GPIBA -------------------------------------------------------------------------------------------------------------------------------------
Lo_GPIBA -------------------------------------------------------------------------------------------------------------------------------------
Pm_GPIBA RSRATPEGGGGGGGEPTTARRDATVEGTATARTSASARTQRWCLCRPEEAAAPPETSRENPCDNRFRPPPTEGGLTDGFLSDASLSDALVSHLKRLTTTR---------------------------------
Eb_GPIBA TVTSKIWGALSQTSTDVLDDVSNTYSSPTPQGVDIDLMVSTITHLDETTSPPQLLTPPKSYPTRFPLSPKVPAVEVTCKVPRPPASIYSWEALRLALMSMGEEIFGNL-------------------------

                         TM                                       CYTO
Hs_GPIBA CCLLPLGFYVLGLFWLLFASVVLILLLSWVGHVKPQALDSGQGAALTTATQTTHLELQRGRQVTVPRAWLLFLRGSLPTFRSSLFLWVRPNGRVGPLVAGRRPSALSQGRGQDLLSTVSIRYSGHSL*
Gg_GPIBA CCLLR-WFLYLACLALLLLSVLPLACCLVWMCLMRQHDSLQTQEVQHPLMRWENSTGSHTTHLSIFRSPRQRSTFCTTKEVELCPEVATSHTYCTIKDLGVQRGPPAKSFCTTKELWIHHSPRNASSNPFPVEL
Xt_GPIBA CCILH-LLLYLLATLLVLLQVVVFGVWLVWACKTYYKHYHTLVDKPPPIWLIRARRRKDEAPQPHVAAQGRVYTGQTLMRVFEVDCGDQRNKFTSAIL*
Lo_GPIBA CF----WFFVLNLVLCILFLLLCCALLWLICSYIRVHRRYWKLGWRSDSLQLVRYSLLPRDGQGGRVVGADEAGEEEEEGRRQGGPGSIRPERLALLGTGAATGAVVSGSQPGEAAVFRSVLFVLTGGQGEAER
Pm_GPIBA CLRY--GIFPWLLHLIHALLFLALIFCILQLRGYLVAERHAASCLTKQGRRRPDYLSRRFQHEIINHPLNLRHRRQLPMGEGTLPSVETKPFVFRLRHVPEKDPGPEVSIVYC*
Eb_GPIBA CIST---AMPRFVILLFHILLGSLLLYCLIKLRNSTKIVHSYKRMRKADLQSLLFQNEIINHPINVRKRRGAHGDRPERYENDPLWYRLRHYSKDDGYAVSVTYF*

Hs_GPIBA
Gg_GPIBA TATELSSLRSPSAYSPDRGVSAISAVRVKYAANTL*
Xt_GPIBA
Lo_GPIBA GRRELGKGIGEREAPQGAYLIHFGIDRRAEEKGARERERQRRRSIGLAGEEIVGAHAADPQQRGGEGECVIRGESWDVSRGRQWQGWEERRGVRIHVTWSGGGRRERSGRGGGGEGPLLVLKKRGWGKDRQQE
Pm_GPIBA
Eb_GPIBA

Hs_GPIBA
Gg_GPIBA
Xt_GPIBA
Lo_GPIBA GRTGGDQEEGSERERAREREDQRVSWEVAKKEEEEEQERWVVVPIASETGGEESDNNMATASSAGVSVTLDLDV*
Pm_GPIBA
Eb_GPIBA
```

### Supplemental Figure 6

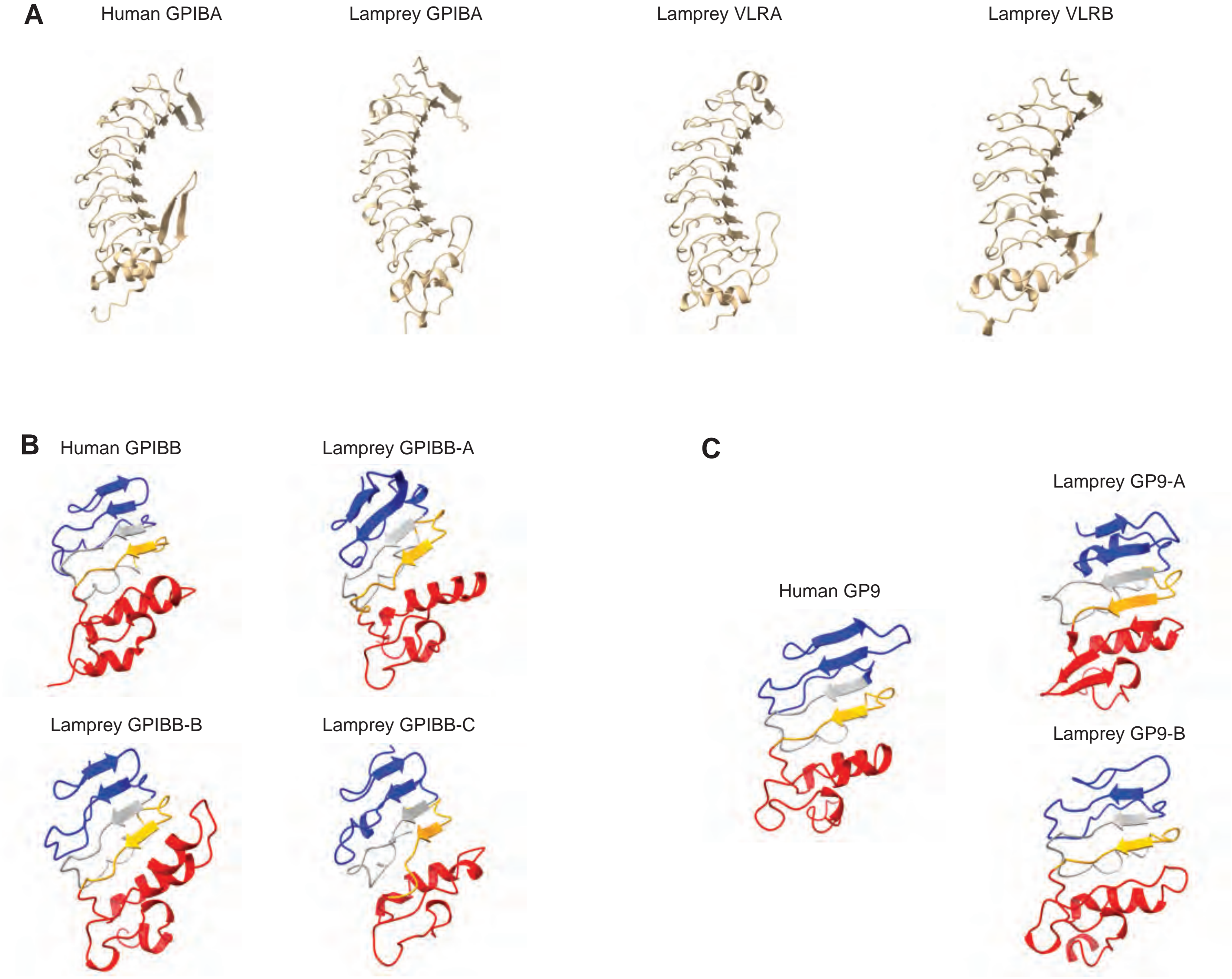

### Supplemental Figure 7

**A**

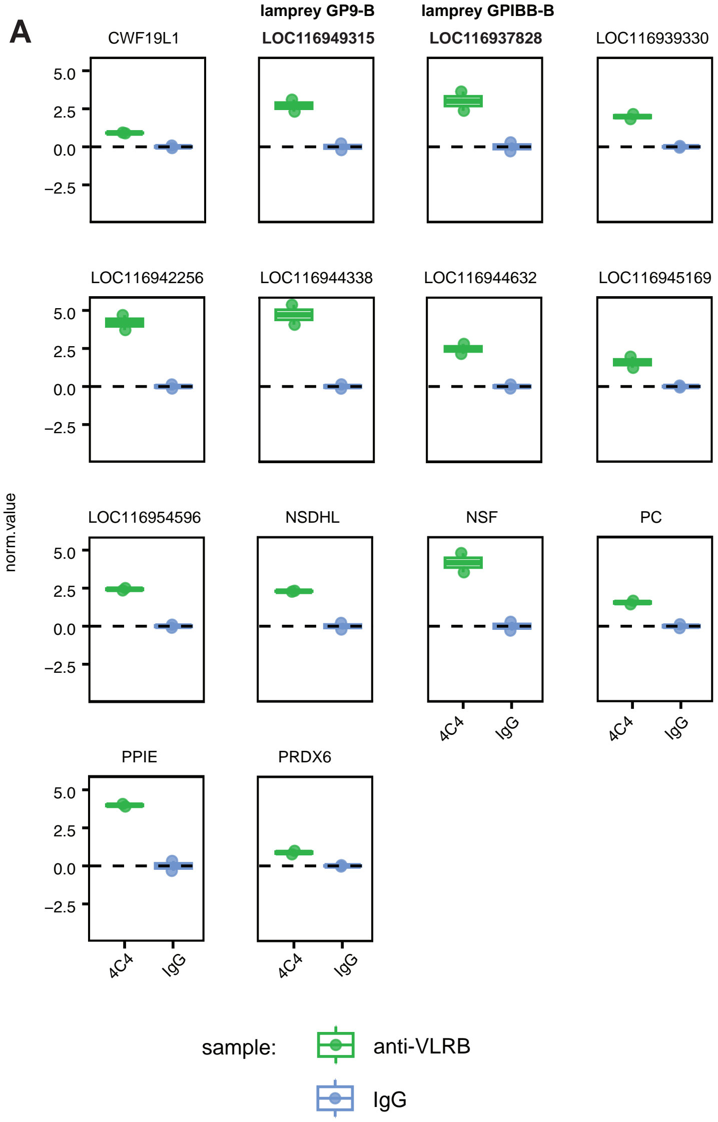



**B**

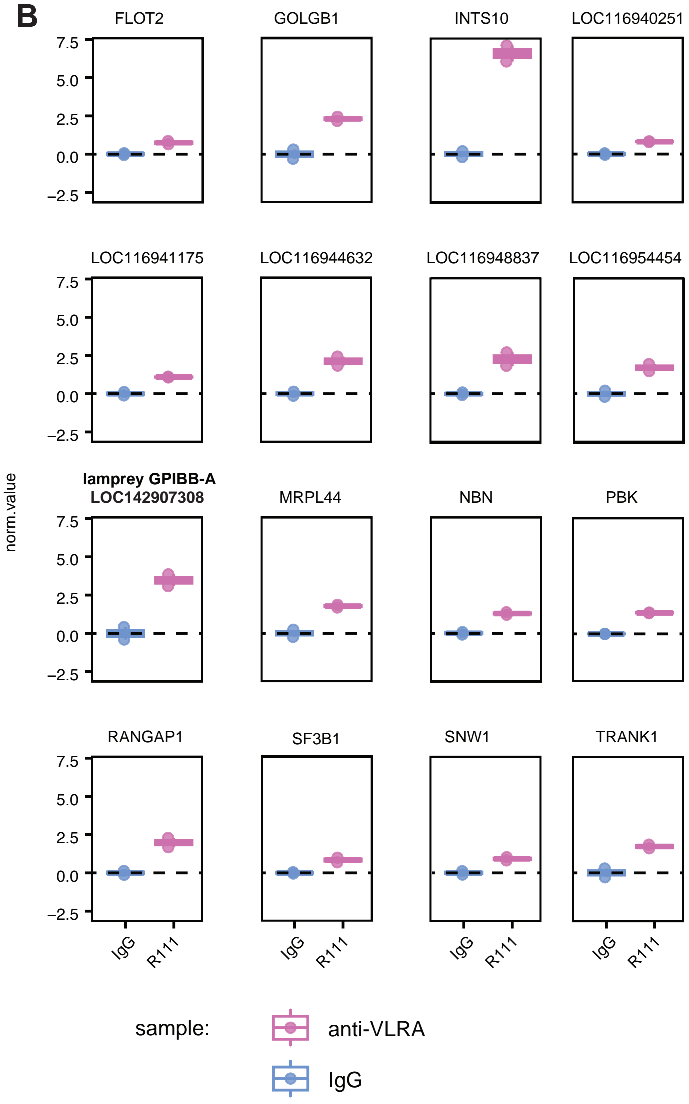

### Supplemental Figure 8

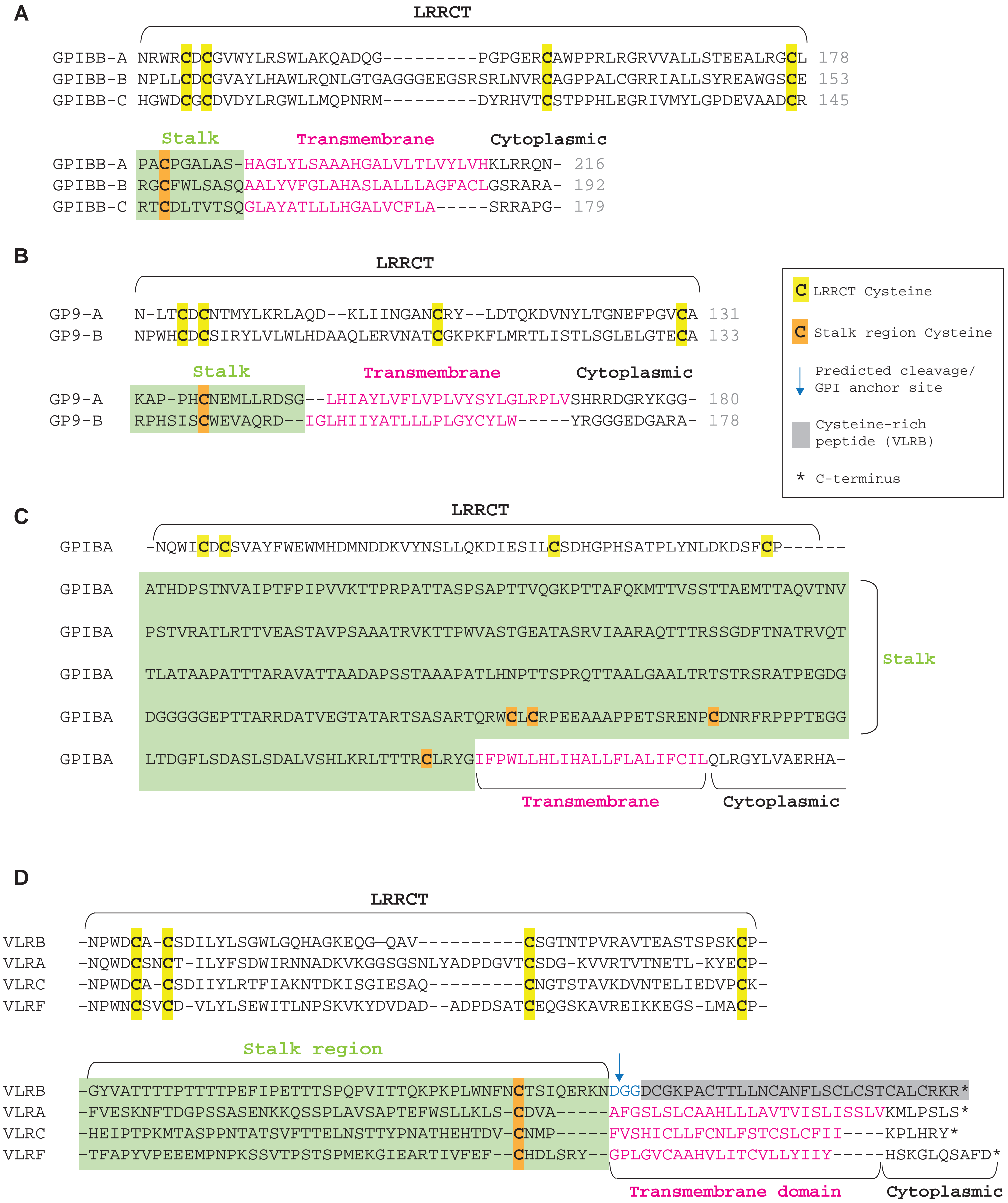

### Supplemental Figure 9

**A**

**Sea lamprey New ITAM-containing IgSF receptor-3 (NICIR3)**
**Gene annotation number: LOC116948799**
**Protein annotation: XP_075927903.1**

MLPTHSLWLLLLIFSQRDVGPCCAVNMDATGEGQEVRCSGYEKALTPSVNLGRVVWHYKPASGQVPYYTY
LIDYNYNTKLTDTLSGTNFSDRIKILTEGNSKNSLFIKSFNANDGGIYTCKIYGDGFKLLYMTSVTLPMA
KSGVFPLIVGAAAAALLVIVTSIIICCCVRKRQKVARKRREENAYTNLRGRDPNNAGTEESHYEMIDVHD
ERDSTQGAEKGSDHIHETPYETLKQHVANEGAYETLAPTGKDAAAPESHGSPSSS

= Candidate ITAM
Blue = Immunoglobulin domain
Red = Transmembrane domain

**B**

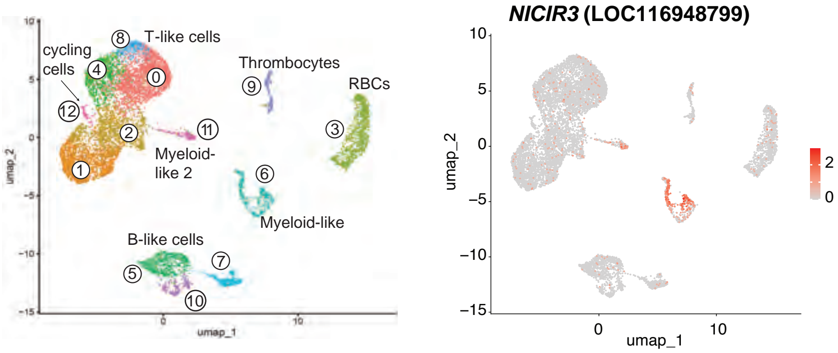

### Supplemental Figure 10

**A** **Sea lamprey SYK/ZAP-70-like 1 (SZL-1)**
**Gene accession number: LOC116945852**
**Protein accession number: XP_032817502.1**

```
MDASGEPLPYYFGHVGRDEAEGHLRATGFVEGLFLLRKSTSTVGGLVLSVVCRGRVHHYEVEPRPYDTGP
GLEGRGYGIDGGRTHAGPAELCAHHEQGADGLCCPLVVPCHRPDGTPPRSGYFEDVKDQTIRDYVRKKYH
VEGAEADALIMRQRPDLEKEVASSLHEKLPWFHGSISRKTSEERLLSQRQVPNGRFLIRQRNTGGSFAIS
LVFKKKVFHYVVDTDKSTKLSIPEGRKFDALWQMVEHYSMKEDGLMCALGEACICPEYVDLYGNYVDQAR
THEPTRKNWFSSSFPSALRLKNLIPAITNGFSSPEPPIENPGPVQNNVYYSKPPLPGAAVSDPEGEGVYS
DLSDLRCIYLNRNLLQLQHNTELGSGNFGTVQKGTYTLAGKEVQVAVKVLKPVENQETLKKDLMKEAELM
HQLDHPFIVKMFGVCEGEALMLVMEMAPLGALNKYLREHRYSGTMPVENILELMHQVSAGMKYLEERNFV
HRDLAARNVLLVNERYAKISDFGLSKALASDEYYKASNVGRWPIKWYAPECINYRRFTSKGDVWSFGVTM
WEAFSFGSKPYPKMKGHEVLVFLESGMRLDKPEHCPDPVYQIMLAAWNLSPDARPMFHEIDMQLESLKNE
TLNLGQDTLLPKMPSRRSTTRP
```

**B** **Sea lamprey SYK/ZAP-70-like 2 (SZL-2)**
**Gene accession number: LOC116944195**
**Protein accession number: XP_075930251.1**

```
MSTDTESLSYYYGFITRKEAERFLKRGRRDGCYLLRASRSHLGGFVLSVRYRRGQFKHYPVVRTGGGRFA
IAGEAATTLEEDGVGAEHASPAELCSYHCLVADRLCCVLTDAVQRPPEFKPGSPLFDVVKEKTLRAYVRD
NLGLQGEALEEYLRTRGHELEPMVVSTLHEQMAWFHRRITRREAEARLMRGGHASNGTFLVRERDAGTYA
VSLVHKGRVIHYEVTRDAGGRLLLGKSQYDTLCQLVEFYSKNCGGIARTLRKACAAPDLGPRLPDNHRHS
APPSPQPRRWMTHLRYSLPLFRRAPAPARGGEYDFQDNWRNLYEINRRALPHETPVYNSLYEDPEEVRGR
GMFLQRERLTLDCGNQLGSGNFGAVLRGIYKFQRKEVQVAVKVLKPVENQEMLKTELMKEAELMHQLDHP
YIVRMFGVCEGEALMLVMEVAYLGPLNKYLKEHKETMSSNHLVELMHQVSDGMKYLEERSFVHRDLAARN
VLLVSERYAKISDFGLSKALAAGESYYKAKVSGKWPLKWYAPECIQHFEFSSKGDVWSFGVTMWETFTYG
DRPYKGFKAAVLLDFLKAEKRLDKPPGCPEAIYELMLKTWNTDTNLRPSFSDIEDTLGRYLAGK
```

### Supplemental Figure 11

```
Pm_SZL-2     -----MSTDTESLSYYYGFITRKEAERFLKR-GRRDGCYLLRASRSHLGGFVLSVRYRRG  54
Pm_SZL-1     -----MDASGEPLPYYFGHVGRDEAEGHLRATGFVEGLFLLRKSTSTVGGLVLSVVC-RG  54
Hs_SYK       MASSGMADSANHLPFFFGNITREEAEDYLVQGGMSDGLYLLRQSRNYLGGFALSVAH-GR  59
Hs_ZAP-70    -----MPDPAAHLPFFYGSISRAEAEEHLKLAGMADGLFLLRQCLRSLGGYVLSLVH-DV  54
                  *      * :::* : * *** .*   *  :* :*** .   :** .**:

Pm_SZL-2     QFKHYPVVRTG--------GGRFAIAGEAATTLEEDGVGAEHASPAELCSYHCLVADRLC  106
Pm_SZL-1     RVHHYEVEPRPYDTGPGLEGRGYGIDG-----------GRTHAGPAELCAHHEQGADGLC  103
Hs_SYK       KAHHYTIEREL--------NGTYAIAG-----------GRTHASPADLCHYHSQESDGLV  100
Hs_ZAP-70    RFHHFPIERQL--------NGTYAIAG-----------GKAHCGPAELCEFYSRDPDGLP  95
             : :*: :            .  :.* *           *  *..**:** .:    * *

Pm_SZL-2     CVLTDAVQRPPEFKPGSPLFDVVKEKTLRAYVRDNLGLQGEALEEYLRTRGHELEPMVVS  166
Pm_SZL-1     CPLVVPCHRPDGTPPRSGYFEDVKDQTIRDYVRKKYHVEGAEADALIMRQRPDLEKEVAS  163
Hs_SYK       CLLKKPFNRPQGVQPKTGPFEDLKENLIREYVKQTWNLQGQALEQAIISQKPQLEKLIAT  160
Hs_ZAP-70    CNLRKPCNRPSGLEPQPGVFDCLRDAMVRDYVRQTWKLEGEALEQAIISQAPQVEKLIAT  155
             * *    :**    *    *: :::  :* **:..  ::*   :  :  :  ::*  :.:

Pm_SZL-2     TLHEQMAWFHRRITRREAEARLMRGGHASNGTFLVRERD-AGTYAVSLVHKGRVIHYEVT  225
Pm_SZL-1     SLHEKLPWFHGSISRKTSEERLLSQRQVPNGRFLIRQRNTGGSFAISLVFKKKVFHYVVD  223
Hs_SYK       TAHEKMPWFHGKISREESEQIVLIG-SKTNGKFLIRARDNNGSYALCLLHEGKVLHYRID  219
Hs_ZAP-70    TAHERMPWYHSSLTREEAERKLYSG-AQTDGKFLLRPRKEQGTYALSLIYGKTVYHYLIS  214
             : **:: *:*  ::*. :*  :       :* **:* *.  *::*:.*:.   * ** :

Pm_SZL-2     RDAGGRLLLG-KSQYDTLCQLVEFYSKNCGGIARTLRKACAAPDLGPRLPDNHRHSAPPS  284
Pm_SZL-1     TDKSTKLSIPEGRKFDALWQMVEHYSMKEDGLMCALGEACICPEYVDLYGNYVDQARTHE  283
Hs_SYK       KDKTGKLSIPEGKKFDTLWQLVEHYSYKADGLLRVLTVPCQKIGTQGN---VNFGGRPQL  276
Hs_ZAP-70    QDKAGKYCIPEGTKFDTLWQLVEYLKLKADGLIYCLKEACPNSSASNA---S-GAAAPTL  270
              *   :  :    ::*:* *:**. . : .*:   *   *               .

Pm_SZL-2     PQPRRWMTHL----------------RYSLPLF-RRAPAPARG----------GEYDFQD  317
Pm_SZL-1     PTRKNWFSSSFPSALRLKNLIPAITNGFSSPEPPIENPGPV---------QNNVYYS---  331
Hs_SYK       -------PGSHPATWSAGGIISRI-KSYSFPKPGHRKSSPAQGNRQESTVSFNPYEPELA  328
Hs_ZAP-70    -------PA-HPSTL-------------------------THPQRRIDTLNSDGYTPEPA  297
                                                     .

Pm_SZL-2     NWRNLYEINRRALPHETPVYNSLYEDPEEVRGRGMFLQRERLTLDCGNQLGSGNFGAVLR  377
Pm_SZL-1     -----KPPLPGAA-VSDPEGEGVYSDLSDL--RCIYLNRNLLQLQHNTELGSGNFGTVQK  383
Hs_SYK       PWAADKGPQREALPMDTEVYESPYADPEEIRPKEVYLDRKLLTL-EDKELGSGNFGTVKK  387
Hs_ZAP-70    RITS--PDKPRPMPMDTSVYESPYSDPEELKDKKLFLKRDNLLI-ADIELGCGNFGSVRQ  354
                            .    :. * * .::  : ::*.*. * :  . :**.****:* :

Pm_SZL-2     GIYKFQRKEVQVAVKVLKPVENQEMLKTELMKEAELMHQLDHPYIVRMFGVCEGEALMLV  437
Pm_SZL-1     GTYTLAGKEVQVAVKVLKPVENQETLKKDLMKEAELMHQLDHPFIVKMFGVCEGEALMLV  443
Hs_SYK       GYYQMKKVVKTVAVKILKNEANDPALKDELLAEANVMQQLDNPYIVRMIGICEAESWMLV  447
Hs_ZAP-70    GVYRMRKKQIDVAIKVLKQGTE-KADTEEMMREAQIMHQLDNPYIVRLIGVCQAEALMLV  413
             * * :      **:*:**   :    . ::: **::*:***:*:**:::*:*:.*: ***

Pm_SZL-2     MEVAYLGPLNKYLKEHK--ETMSSNHLVELMHQVSDGMKYLEERSFVHRDLAARNVLLVS  495
Pm_SZL-1     MEMAPLGALNKYLREHRYSGTMPVENILELMHQVSAGMKYLEERNFVHRDLAARNVLLVN  503
Hs_SYK       MEMAELGPLNKYLQQNR---HVKDKNIIELVHQVSMGMKYLEESNFVHRDLAARNVLLVT  504
Hs_ZAP-70    MEMAGGGPLHKFLVGKR--EEIPVSNVAELLHQVSMGMKYLEEKNFVHRDLAARNVLLVN  471
             **:*  * *:*:*  ::    :  .:: **:**** ******* .**************.

Pm_SZL-2     ERYAKISDFGLSKALAAGESYYKAKVSGKWPLKWYAPECIQHFEFSSKGDVWSFGVTMWE  555
Pm_SZL-1     ERYAKISDFGLSKALASD-EYYKASNVGRWPIKWYAPECINYRRFTSKGDVWSFGVTMWE  562
Hs_SYK       QHYAKISDFGLSKALRADENYYKAQTHGKWPVKWYAPECINYYKFSSKSDVWSFGVLMWE  564
Hs_ZAP-70    RHYAKISDFGLSKALGADDSYYTARSAGKWPLKWYAPECINFRKFSSRSDVWSYGVTMWE  531
             .:************* :. .**.*   *:**:********:. .*:*:.****:** ***

Pm_SZL-2     TFTYGDRPYKGFKAAVLLDFLKAEKRLDKPPGCPEAIYELMLKTWNTDTNLRPSFSDIED  615
Pm_SZL-1     AFSFGSKPYPKMKGHEVLVFLESGMRLDKPEHCPDPVYQIMLAAWNLSPDARPMFHEIDM  622
Hs_SYK       AFSYGQKPYRGMKGSEVTAMLEKGERMGCPAGCPREMYDLMNLCWTYDVENRPGFAAVEL  624
Hs_ZAP-70    ALSYGQKPYKKMKGPEVMAFIEQGKRMECPPECPPELYALMSDCWIYKWEDRPDFLTVEQ  591
             ::::*.:**  :*.  :  :::   *:  *  **  :* :*   *  . : ** *  ::

Pm_SZL-2     TLGRYLAGK------------------------  624
Pm_SZL-1     QLESLKNETLNLGQDTLLPKMPSRRSTTRP---  652
Hs_SYK       RLRNYYYDVVN----------------------  635
Hs_ZAP-70    RMRACYYSLASKVEGP-----PGSTQKAEAACA  619
```

Red = N-terminal SH2 domain
Orange = C-terminal SH2 domain
Blue = Interdomain A
Green = Kinase domain
Magenta = Kinase domain basic residues

### Supplemental Figure 12

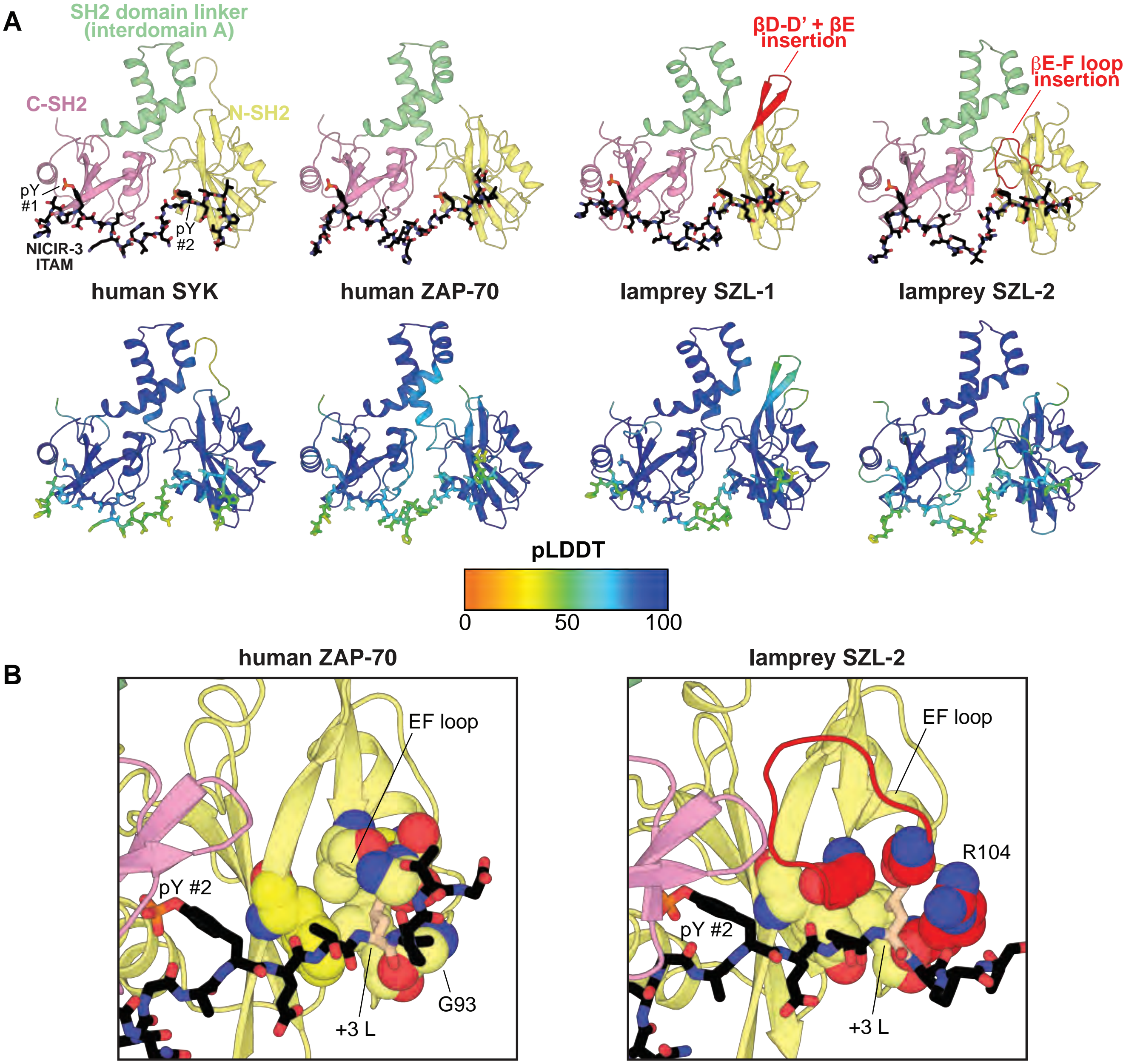

### Supplemental Figure 13

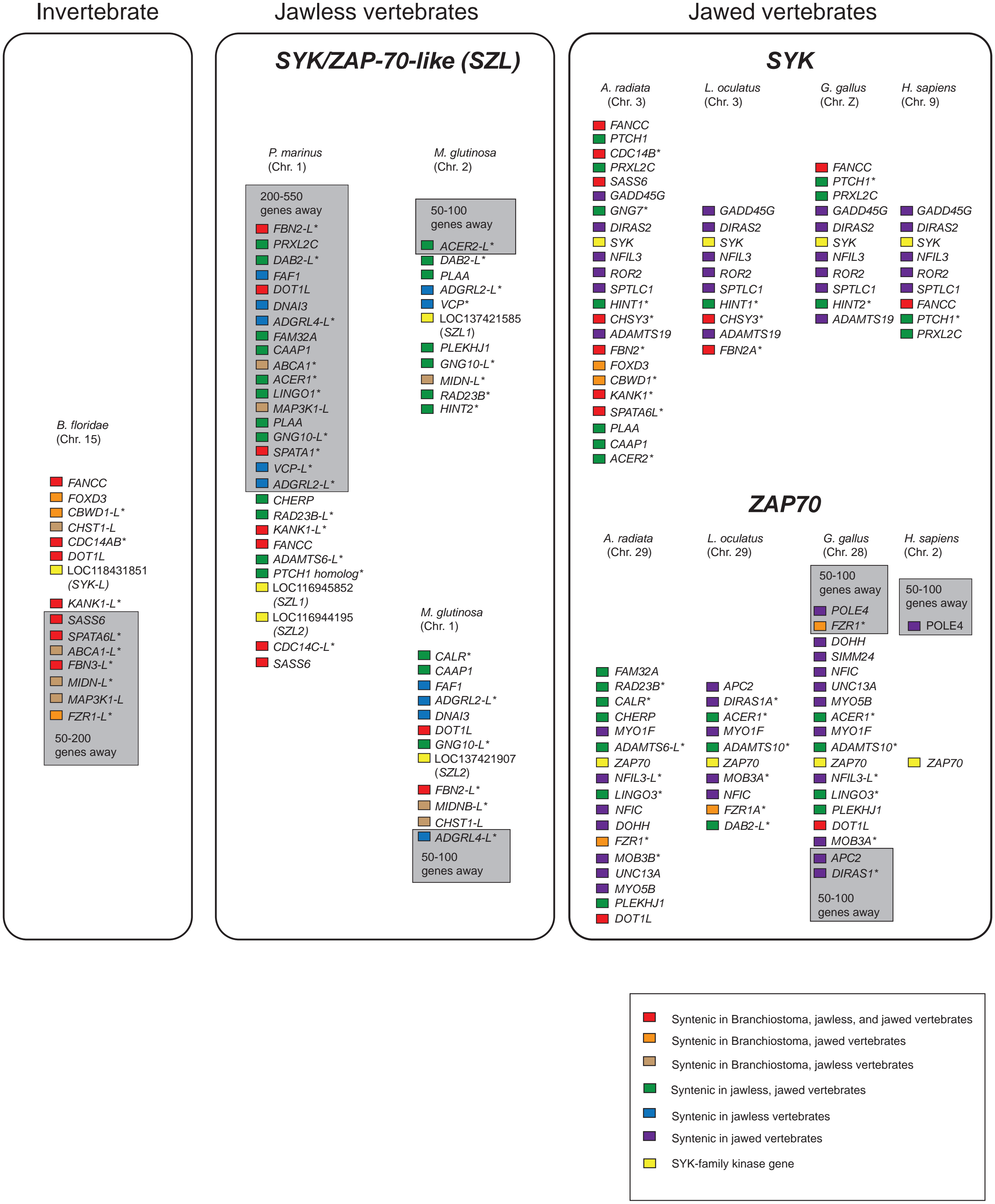

### Supplemental Figure 14

**A** **Sea lamprey SRCA kinase-1 (SRCA-1)**
**Gene accession number: LOC116955497**
**Protein accession number: XP_032832520.1**

MGCMKSKQKQSPLRKHQVDENVGNLGHSTPTNRYESEPRTQSAQQPMRITNAIPDFNFAGSMLSPFGGASSMSVSSPQRTHLTGGVTLFVAL
YDYDARTQDDLSFRKGEKFQIINNTEGDWWEARSLSTGNKGYIPSNYVAPADSVQAEEWYFGKVSRKDAERQLLCPGNPRGTFLIRESETTK
GAYSLSIRDWDEVKGDNVKHYKIRKLDNGGYYITTRAQFDTLQKLVQHYSERAAGLCCRLVVPCRKGMPKLADLSVKTKDMWEIPRESLQLI
KRLGNGQFGEVWMGTWNGTTKVAIKTLKPGTMSPEAFLEEAQIMKKLRHDKLVQLYAVVSEEPIYIVTEFMSKGSLLDFLKEGDGRYLKLPQ
LVDMAAQIAAGMAYIERMNYIHRDLRAANILVGDNLICKIADFGLARLIEDNEYTARQGAKFPIKWTAPEAAMFGRFTIKSDVWSFGILLTE
LVTKGRVPYPGMVNREVLEQVERGYRMPCPPSCPESLHELMMQCWKKDPEERPTFEYLQAFLEDYFTATEPQYQPGENL

**B** **Sea lamprey SRCA kinase-2 (SRCA-2)**
**Gene accession number: LOC116945270**
**Protein accession number: XP_032815540.1**

MGCAKSKDGDESPAADCRQDAHGGNERCRYGAGNAYIVQNSCAVPQMSSPGTYQGANISCPTQPSGMMMGGSMVPFTGTLTSQRSHYQEG
VTFFVALFDYSARTPEDLSFKKGEKFQIINSDDDWWTASSLSSGLTGYIPSNYVAPAGSVQAKEWFFGKLTRKDADRCLMDPANPIGTFL
IRESETTQGAYSLSIRDYDPVKGDTVKHYKIRRLDSGGFYITNRIHFAHIHQLVEHYANVADGLCGRLVKPCPVFVPQTQGLSKDAWEIL
RESLTLDVKLGSGCFGDVWLGTWNGSTQVAVKTLRAGTMSPTAFLDEAQVMKKLRHDKLVQLYAVVSQEPIYIVTEYMNKGCLLDFIKSG
EGNMLKLVQLMDMAAQIASGMAYIEKMNYVHRDLRAANILVKDNLVCKIADFGLARLIEDNEYSAQQGGKFPIKWTAPEAALHGHFTIKS
DVWSFGVLLTELVTKGRIPYPGMMNREVLGNVEQGYRMPCPQDCPDSLYELMLLCWRKEPEQRPTFEYLQSFLEDYFTATEPQYQPGENL

**C** **Sea lamprey SRCB kinase-1 (SRCB-1)**
**Gene accession number: LOC116946671**
**Protein accession number: XP_032817743.2**

MGCSQSTEVEDYSASDVNKYVDMHLQRLSSALQQQNSTAEAKPVDVDGLLVVALYDYDPIHADDLCFRRGDQLVIVEEGNDWWKARSVAT
KKEGYIPSNFVAKVNSIEKEEWFFKGLSRKDAERQLLLCGNKIGSYLIRDSETNKGSYSLSVRDHIVEVGDTVKHYKIRTLDKGGYFITS
RITFHTLQELVVYYHQQADGLCQKLGKPCIAIQPQKPWEKDAWEIPRESIKLEKKLGAGQFGDVWMGVYNKKTKVAVKMMKPGSMAPQAF
LEEANLMKTLQHDKLVRLHAVVTDEPIFIVTEYMEKGSLLDFLKTSEGSRLKQPKMIDMCAQVAEGMAFIEDKNYIHRDLRAANILVNVN
LVCKIADFGLARIIEDNEYTAREGAKFPIKWTAPEAINYGSFSIKSDVWSFGILLTEMVTFGRIPYPGMTNPEVIRSLERGYRMPKPDNC
PCELYSIMQECWRQKPEERPTFEYLQSLLEDFYTATELQYQPQL

**D** **Sea lamprey SRCB kinase-2 (SRCB-2)**
**Gene accession number: LOC116955526**
**Protein accession number: XP_032832553.2**

MGCAQSSPQPGLDDGDGKKDKKEPSTVDVTLPGMREPPAELVVALYDFEQLNPDDMGFKKGDKMRIIQERGEWWMAELMDGSHKGYIPSN
YVAKANSLETEEWFFSGVSRKEGERLLLAPGNSIGAYLLRDSESNKGSYSLSVRDYDITNGDVVRHYKIRTLDNGGYFISARLTFPDLFA
LIQHYTAHSDGLCQKLLRPCVSKKPQQLWEKDAWEIPRDSLKLSKRLGAGQFGEVWMGIYNNRTKVAIKTMKPGSMSPEAFLDEANLMKT
LQHPRLVRLYAVVTQEPIYIVTEFMENGSLLDYLKSTEGSTLPMPKMIDMAAQIAEGMAFIERKNYIHRDLRAANILVNEQLASKIADFG
LARIIEDNEYTAREGAKFPIKWTAPEAINYGSFSIKSDVWSFGILLTEIITFGRIPYPGMSNSDVIRQLERGYRMPCPEQAPKQLYGVMM
DCWKERPEERPTFEYLQGVLEDFFTSTEGQYQQQV

### Supplemental Figure 15

```
Hs_BLK      MGLVSSKKPDKEKPI--K--EKDK----------------GQWSPLKVSAQDKDAPPLPP   40
Hs_LCK      MGCGCSSHPEDDWMENIDVCENCHYPIVPLDGKGTLLIRNGSEVRDPLV--TYE------   52
Pm_SRCB-2   MGCAQSSPQPGLDDG-DG--KKDK---VQIKAPG------GIYVRDPTL--RPQKEPSTV   46
Pm_SRCB-1   MGCSQSTEVEDYSASDVN-----------------------KYVDMHLQ--RLS-----S   30
Hs_HCK      MGCMKSKFLQVGGN--TF--SKTE---TSASPHC------PVYVPDPTS--TIKPGPNSH   45
Hs_LYN      MGCIKSKGKDSLSDDGVD--LKTQ---PVRNTER------TIYVRDPTS--NKQQRPVPE   47
            **   *.                                              .

Hs_BLK      LVVFNHLTPPPPDEHLDEDKHFVVALYDYTAMNDRDLQMLKGEKLQVLKGTGDWWLARSL   100
Hs_LCK      -----GSN----PPASPLQDNLVIALHSYEPSHDGDLGFEKGEQLRILEQSGEWWKAQSL   103
Pm_SRCB-2   DVTLPGMRE--------PPAELVVALYDFEQLNPDDMGFKKGDKMRIIQERGEWWMAELM   98
Pm_SRCB-1   ALQQQNSTA--EAKPVDVDGLLVVALYDYDPIHADDLCFRRGDQLVIVEEGNDWWKARSV   88
Hs_HCK      NSNTPGIR------EAGSEDIIVVALYDYEAIHHEDLSFQKGDQMVVLEESGEWWKARSL   99
Hs_LYN      SQLLPGQRF--QTKDPEEQGDIVVALYPYDGIHPDDLSFKKGEKMKVLEEHGEWWKAKSL   105
                                 :*:**: :   :  *: : :*::: :::  .:** *. :

Hs_BLK      VTGREGYVPSNFVARVESLEMERWFFRSQGRKEAERQLLAPINKAGSFLIRESETNKGAF   160
Hs_LCK      TTGQEGFIPFNFVAKANSLEPEPWFFKNLSRKDAERQLLAPGNTHGSFLIRESESTAGSF   163
Pm_SRCB-2   DGSHKGYIPSNYVAKANSLETEEWFFSGVSRKEGERLLLAPGNSIGAYLLRDSESNKGSY   158
Pm_SRCB-1   ATKKEGYIPSNFVAKVNSIEKEEWFFKGLSRKDAERQLLLCGNKIGSYLIRDSETNKGSY   148
Hs_HCK      ATRKEGYIPSNYVARVDSLETEEWFFKGISRKDAERQLLAPGNMLGSFMIRDSETTKGSY   159
Hs_LYN      LTKKEGFIPSNYVAKLNTLETEEWFFKDITRKDAERQLLAPGNSAGAFLIRESETLKGSF   165
               ::*::* *:**: :::* * *** .  **:.** **   *  *::::*:**:  *::

Hs_BLK      SLSVKDVT-TQGELIKHYKIRCLDEGGYYISPRITFPSLQALVQHYSKKGDGLCQRLTLP   219
Hs_LCK      SLSVRDFDQNQGEVVKHYKIRNLDNGGFYISPRITFPGLHELVRHYTNASDGLCTRLSRP   223
Pm_SRCB-2   SLSVRDYDITNGDVVRHYKIRTLDNGGYFISARLTFPDLFALIQHYTAHSDGLCQKLLRP   218
Pm_SRCB-1   SLSVRDHIVEVGDTVKHYKIRTLDKGGYFITSRITFHTLQELVVYYHQQADGLCQKLGKP   208
Hs_HCK      SLSVRDYDPRQGDTVKHYKIRTLDNGGFYISPRSTFSTLQELVDHYKKGNDGLCQKLSVP   219
Hs_LYN      SLSVRDFDPVHGDVIKHYKIRSLDNGGYYISPRITFPCISDMIKHYQKQADGLCRRLEKA   225
            ****:*     *: ::***** **:**::*: * **  :  :: :*    **** :*

Hs_BLK      CVRPAPQNPWAQDEWEIPRQSLRLVRKLGSGQFGEVWMGYYKNNMKVAIKTLKEGTMSPE   279
Hs_LCK      CQTQKPQKPWWEDEWEVPRETLKLVERLGAGQFGEVWMGYYNGHTKVAVKSLKQGSMSPD   283
Pm_SRCB-2   CVSKKPQQLWEKDAWEIPRDSLKLSKRLGAGQFGEVWMGIYNNRTKVAIKTMKPGSMSPE   278
Pm_SRCB-1   CIAIQPQKPWEKDAWEIPRESIKLEKKLGAGQFGDVWMGVYNKKTKVAVKMMKPGSMAPQ   268
Hs_HCK      CMSSKPQKPWEKDAWEIPRESLKLEKKLGAGQFGEVWMATYNKHTKVAVKTMKPGSMSVE   279
Hs_LYN      CISPKPQKPWDKDAWEIPRESIKLVKRLGAGQFGEVWMGYYNNSTKVAVKTLKPGTMSVQ   285
            *    **: * :* **:**::::* .:**:****:***. *:   ***:* :* *:*: :

Hs_BLK      AFLGEANVMKALQHERLVRLYAVVT-KEPIYIVTEYMARGCLLDFLKTDEGSRLSLPRLI   338
Hs_LCK      AFLAEANLMKQLQHQRLVRLYAVVT-QEPIYIITEYMENGSLVDFLKTPSGIKLTINKLL   342
Pm_SRCB-2   AFLDEANLMKTLQHPRLVRLYAVVT-QEPIYIVTEFMENGSLLDYLKSTEGSTLPMPKMI   337
Pm_SRCB-1   AFLEEANLMKTLQHDKLVRLHAVVT-DEPIFIVTEYMEKGSLLDFLKTSEGSRLKQPKMI   327
Hs_HCK      AFLAEANVMKTLQHDKLVKLHAVVT-KEPIYIITEFMAKGSLLDFLKSDEGSKQPLPKLI   338
Hs_LYN      AFLEEANLMKTLQHDKLVRLYAVVTREEPIYIITEYMAKGSLLDFLKSDEGGKVLLPKLI   345
            *** ***:** *** :**:*:**** .***:*:**:* .*.*:*:**: .*      :::

Hs_BLK      DMSAQIAEGMAYIERMNSIHRDLRAANILVSEALCCKIADFGLARII-DSEYTAQEGAKF   397
Hs_LCK      DMAAQIAEGMAFIEERNYIHRDLRAANILVSDTLSCKIADFGLARLIEDNEYTAREGAKF   402
Pm_SRCB-2   DMAAQIAEGMAFIERKNYIHRDLRAANILVNEQLASKIADFGLARIIEDNEYTAREGAKF   397
Pm_SRCB-1   DMCAQVAEGMAFIEDKNYIHRDLRAANILVNVNLVCKIADFGLARIIEDNEYTAREGAKF   387
Hs_HCK      DFSAQIAEGMAFIEQRNYIHRDLRAANILVSASLVCKIADFGLARVIEDNEYTAREGAKF   398
Hs_LYN      DFSAQIAEGMAYIERKNYIHRDLRAANVLVSESLMCKIADFGLARVIEDNEYTAREGAKF   405
            *:.**:*****:**  * *********:**.  * .*********:* *.****:*****

Hs_BLK      PIKWTAPEAIHFGVFTIKADVWSFGVLLMEVVTYGRVPYPGMSNPEVIRNLERGYRMPRP   457
Hs_LCK      PIKWTAPEAINYGTFTIKSDVWSFGILLTEIVTHGRIPYPGMTNPEVIQNLERGYRMVRP   462
Pm_SRCB-2   PIKWTAPEAINYGSFSIKSDVWSFGILLTEIITFGRIPYPGMSNSDVIRQLERGYRMPCP   457
Pm_SRCB-1   PIKWTAPEAINYGSFSIKSDVWSFGILLTEMVTFGRIPYPGMTNPEVIRSLERGYRMPKP   447
Hs_HCK      PIKWTAPEAINFGSFTIKSDVWSFGILLMEIVTYGRIPYPGMSNPEVIRALERGYRMPRP   458
Hs_LYN      PIKWTAPEAINFGCFTIKSDVWSFGILLYEIVTYGKIPYPGRTNADVMTALSQGYRMPRV   465
            **********::* *:**:******:** *::*.*::**** :* :*:  *.:****

Hs_BLK      DTCPPELYRGVIAECWRSRPEERPTFEFLQSVLEDFYTATERQYELQP        505
Hs_LCK      DNCPEELYQ-LMRLCWKERPEDRPTFDYLRSVLEDFFTATEGQYQPQP        509
Pm_SRCB-2   EQAPKQLYG-VMMDCWKERPEERPTFEYLQGVLEDFFTSTEGQYQQQV        504
Pm_SRCB-1   DNCPCELYS-IMQECWRQKPEERPTFEYLQSLLEDFYTATELQYQPQL        494
Hs_HCK      ENCPEELYN-IMMRCWKNRPEERPTFEYIQSVLDDFYTATESQYQQQP        505
Hs_LYN      ENCPDELYD-IMKMCWKEKAEERPTFDYLQSVLDDFYTATEGQYQQQP        512
            : .* :**  ::  **:.: *:****::::.:*:**:*:** **: *
```

Purple = Unique domains

Red = SH3 domains

Blue = SH2 domains

Green = Kinase domains

### Supplemental Figure 16

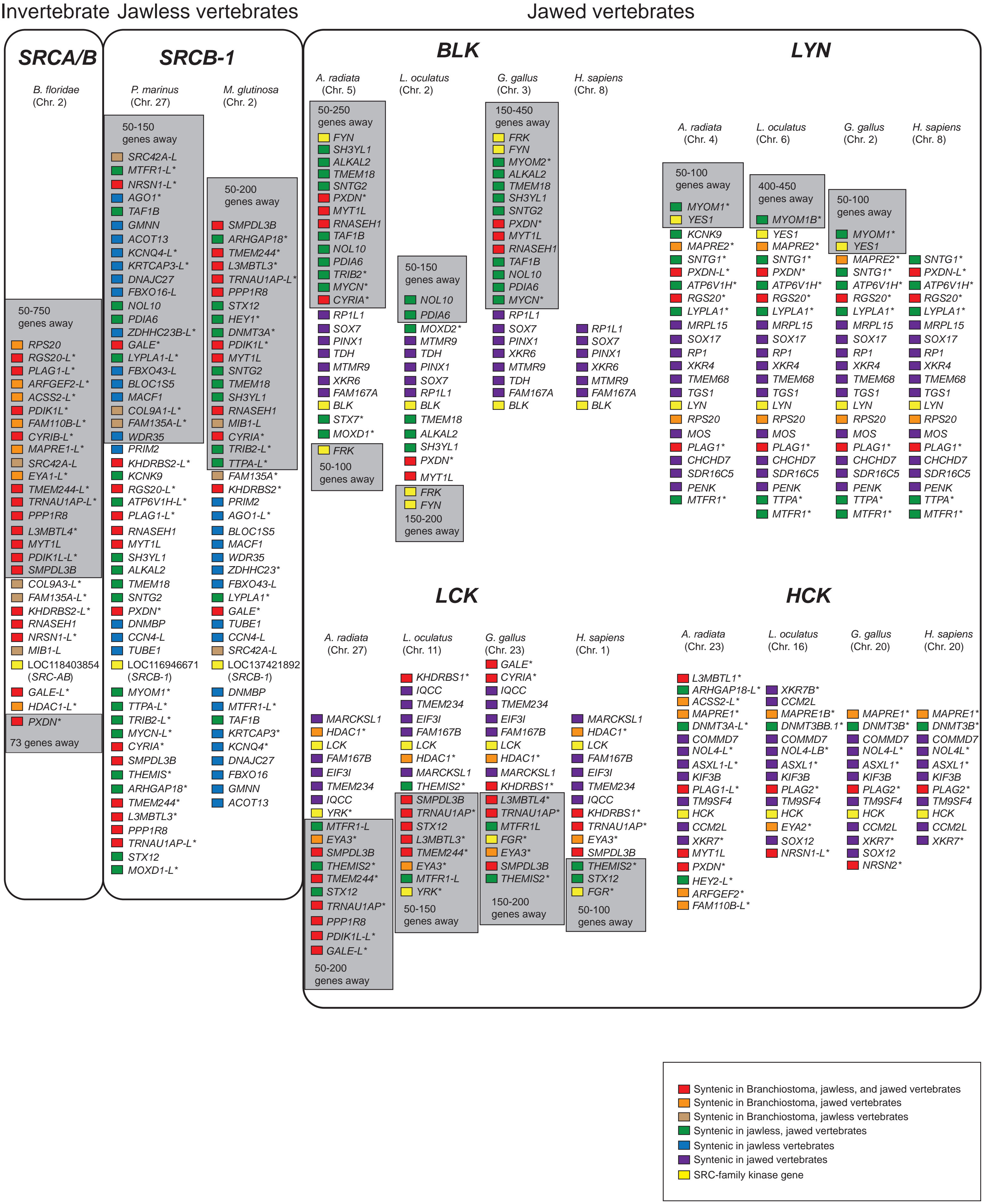

### Supplemental Figure 17

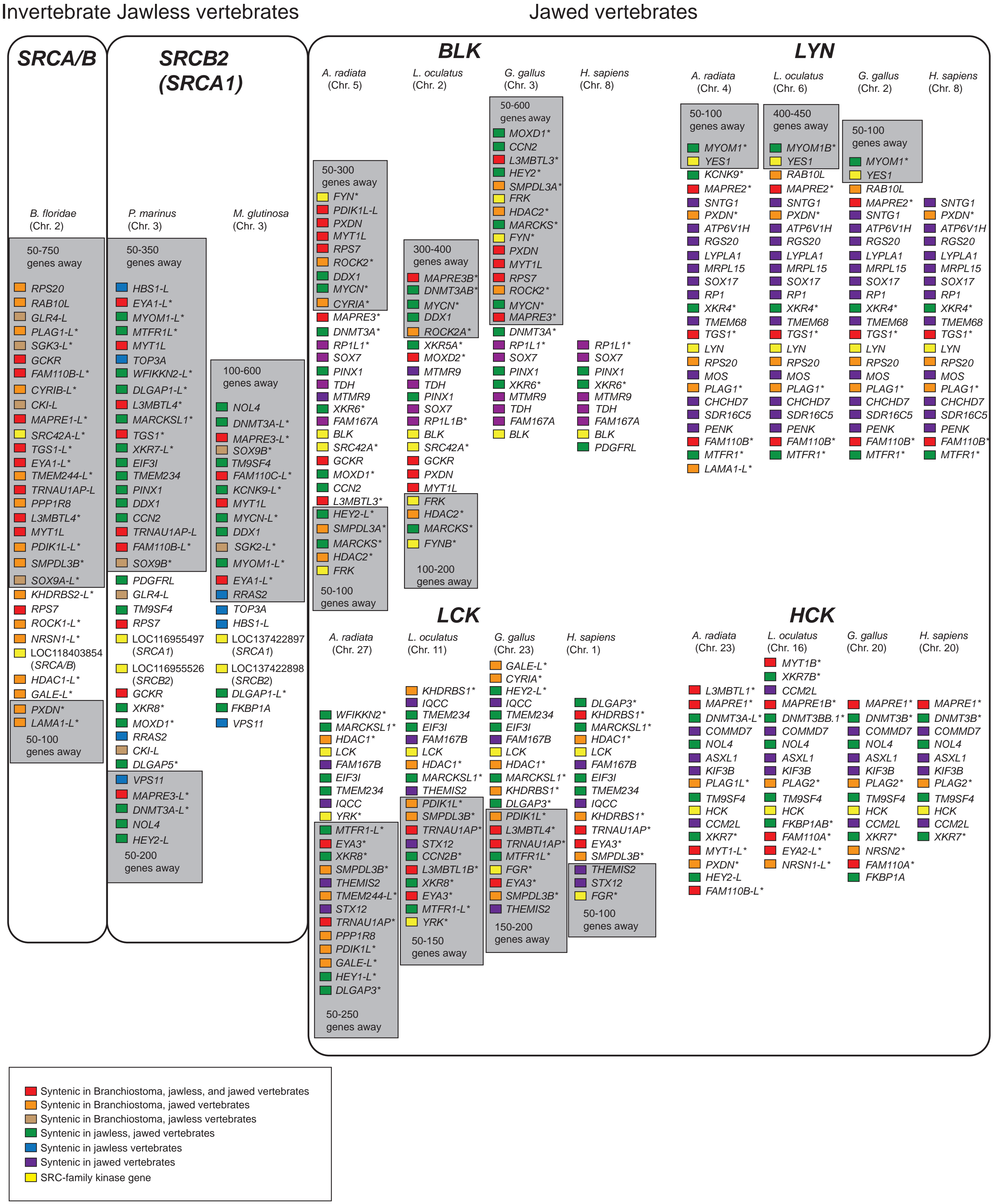

### Supplemental Figure 18

**A**

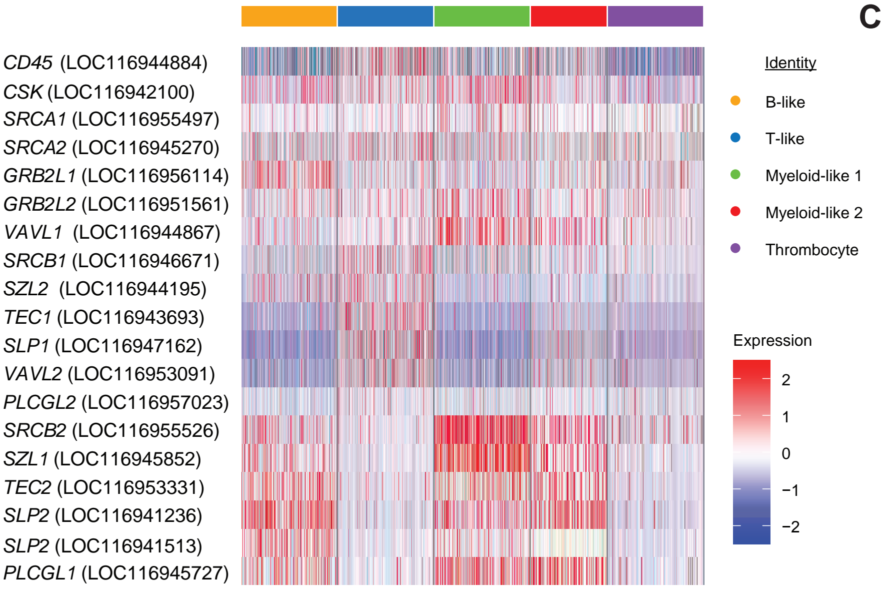


**C**

| | Multiple clusters | T-like | B-like/ myeloid |
|---|---|---|---|
| CD45 | CD45 | | |
| CSK | CSK | | |
| SRC kinase | SRCA-1<br>SRCA-2 | SRCB-1 | SRCB-2 |
| SYK kinase | | SZL-2 | SZL-1 |
| TEC kinase | | TEC-1 | TEC-2 |
| SLP-76/BLNK/<br>CLNK adaptor | | SLP-1 | SLP-2<br>SLP-3 |
| VAV | VAVL-1 | VAVL-2 | |
| PLC$\gamma$ | | PLCG-2 | PLCGL-1 |
| GRB2 | GRB2L-1<br>GRB2L-2 | | |

**B**

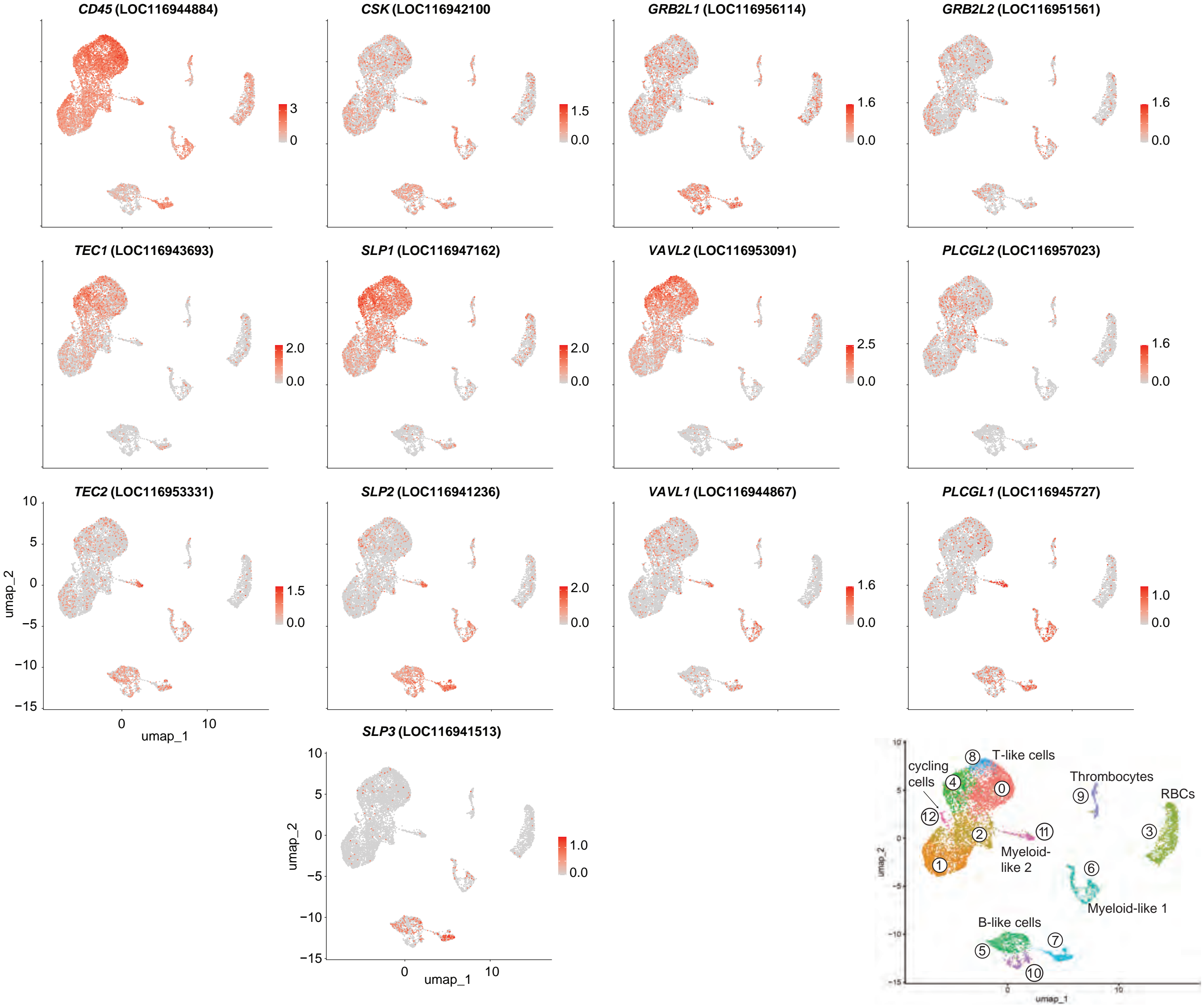

### Supplemental Figure 19

**A**

**Sea lamprey Receptor-type tyrosine-protein phosphatase C-like (CD45)**
**Gene accession number: LOC116944884**
**Protein accession number: XP_075924918.1**

MEPRRAPFARCIAVCALMCLGVSVSHATAQTQASTTPSASPTVSSASDQSPMSTLAAEKPSVLPTANTSR
MANTSRHKNDILNYNASSVSTATADNLTTITSSVSPKDSPTPTNNQTTGSTLPSPGGSTVAPSNQTSGPT
ASSPSGSMPVSSTSGPSTGPTPSACEQPTAFQCHRFTDGANSLILCRWEGNPRDTCPGYTVHCAANTTSL
GQPQSFTNTAEHIILFQNVLNDINYRCTLNTSNYPESISLVTRKTSGTFKVAVVFKNLLGNGKGKVIRRT
DALEFKENESGHYEKTFETNNRMEWENKTFTFVLEAGDSGLSSGQIVTIVLLLVIVVVCLIFLRKFYLKI
RKLERQYNNDEGVCLLPKGIRGFQKETIVKESAPIPAKVLRQTVQTKSASGSKLFQEEFSNFPRKINKYS
QQEATQEYNTKKNRYSDILPYDHNRVKLSGEGESDYINASYVDGYKSSIRYIAAQGPLENTAGDFWQMIW
EKKSSVIVMVTKCEEMGKVKCFQYWPHPDEDKRAYGDVTVTIMDEKPYADIVIRTLSISHSKHRGFGAHW
VTHVQLVSWPDHGVPEDPNLLLKLRRRVNSFNGAGCTAVVVHCSAGVGRSGTYIGLDCLVRQLENEGHVD
VYGCVFRLRHQRPLMVQVESQYVLLHRALLEHHLFGNTELSMAKLHSRVQGMKFKGSQQDESPVDVEFKR
LPTFEGTFAQRAGRNSNNVNKNRSTNVIPYDFNRVKLWKFTPSEINDENDDNNSDEYESDNENSDKDYIN
ASFMDGYHKQKSIIATQNPLPDTVSDFWLMVVQQNCSHIVMLSELSEGGKEQSAHYWPVKGTQNYGAVGV
TVKNVTSRRDLVVRELSLTYENKESVVTQIQYPHWKPDGLPKSPKALVSIMNAVQGCQKENGNHRHIVVH
CSDGASRTGTFCALWNTLEAARIEGMVDFFQAVKWLNMQRPEIVKNKVHYRFLYETVCSFVNSTNGIQNA
YTVALENVGSMHSVDIISEL

**B**

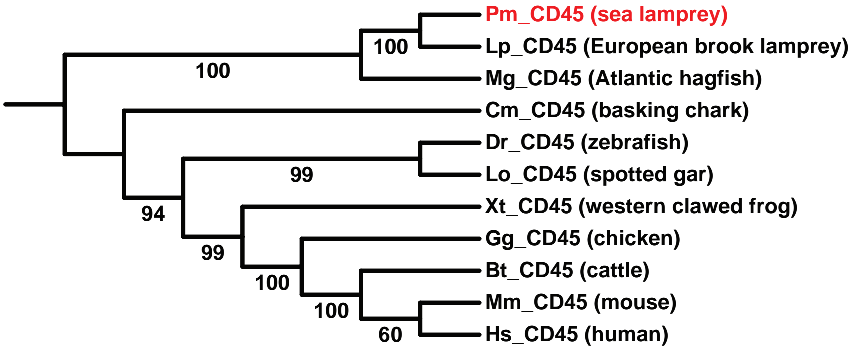

### Supplemental Figure 20

```
                                                 KNRY motif                   acidic loop
D1 domains
Hs_CD45 D1      FLAEFQSIPRVFSK---------FPIKEARKPFNQNKNRYVDILPYDYNRVELSEING--------------------DAGSNYINASYIDGFKEPRKYIAAQGPRDETVDDFWRMIWEQ
Pm_CD45 D1      FQEEFSNFPRKINK---------YSQQEATQEYNTKKNRYSDILPYDHNRVKL---SG--------------------EGESDYINASYVDGYKSSIRYIAAQGPLENTAGDFWQMIWEK
Hs_PTPRK D1     FKEEYESFFE----G------QSASWDVAKKDQNRAKNRYGNIIAYDHSRVILQPVED--------------------DPSSDYINANYIDGYQRPSHYIATQGPVHETVYDFWRMIWQE
Hs_PTPRM D1     FKEEYESFFE----G------QSAPWDSAKKDENRMKNRYGNIIAYDHSRVRLQTIEG--------------------DTNSDYINGNYIDGYHRPNHYIATQGPMQETIYDFWRMVWHE
Hs_PTPRZ D1     FTEEFETLKEFYQEVQSCTVDLGITADSSNHPDNKHKNRYINIVAYDHSRVKLAQLAE------------------KDGKLTDYINANYVDGYNRPKAYIAAQGPLKSTAEDFWRMIWEH
Hs_PTPRG D1     -------FSEDFEEVQRCTADMNITAEHSNHPENKHKNRYINILAYDHSRVKLRPLPG------------------KDSKHSDYINANYVDGYNKAKAYIATQGPLKSTFEDFWRMIWEQ
D2 domains
Hs_CD45 D2      LEAEFQRLPSYRSW---------RTQHIGNQEENKSKNRNSNVIPYDYNRVPLKHELEMSKESEHDSDESSDDDS-DSEEPSKYINASFIMSYWKPEVMIAAQGPLKETIGDFWQMIFQR
Pm_CD45 D2      VDVEFKRLPTFEGT---------FAQRAGRNSNNVNKNRSTNVIPYDFNRVKLWKFTPSEINDENDDNNSDEYESDNENSDKDYINASFMDGYHKQKSIIATQNPLPDTVSDFWLMVVQQ
Hs_PTPRK D2     LKDEFQTLNSVTPRLQ------AEDCSIACLPRNHDKNRFMDMLPPDRCLPFLITIDG---------------------ESSNYINAALMDSYRQPAAFIVTQYPLPNTVKDFWRLVYDY
Hs_PTPRM D2     IKEEFRTLNMVTPTLR------VEDCSIALLPRNHEKNRCMDILPPDRCLPFLITIDG---------------------ESSNYINAALMDSYKQPSAFIVTQHPLPNTVKDFWRLVLDY
Hs_PTPRZ D2     LEKQFQLLS--QSNIQ------QSDYSAALKQCNREKNRTSSIIPVERSRVGISSLSG---------------------EGTDYINASYIMGYYQSNEFIITQHPLLHTIKDFWRMIWDH
Hs_PTPRG D2     LEKQFKLVT--QCNAK------YVECFSAQKECNKEKNRNSSVVPSERARVGLAPLPG--------------------MKGTDYINASYIMGYYRSNEFIITQHPLPHTTKDFWRMIWDH
```

```
                                                                                                          WPD motif
D1 domains
Hs_CD45 D1      KATVIVMVTRCEEGNRNKCAEYWPSMEEGTRAFGDVVVKINQHKR-----CPDYIIQKLNI---VNKKEK---------ATG-REVTHIQFTSWPDHGVPEDP-HLLLKLRRRVNAF---
Pm_CD45 D1      KSSVIVMVTKCEEMGKVKCFQYWPHPDEDKRAYGDVTVTIMDEKP-----YADIVIRTLSI---SHSKHR---------GFGAHWVTHVQLVSWPDHGVPEDP-NLLLKLRRRVNSF---
Hs_PTPRK D1     QSACIVMVTNLVEVGRVKCYKYWPD--D-TEVYGDFKVTCVEMEP-----LAEYVVRTFTL---ER-----------RGYNEIREVKQFHFTGWPDHGVPYHA-TGLLSFIRRVKLS---
Hs_PTPRM D1     NTASIIMVTNLVEVGRVKCCKYWPD--D-TEIYKDIKVTLIETEL-----LAEYVIRTFAV---EK-----------RGVHEIREIRQFHFTGWPDHGVPYHA-TGLLGFVRQVKSK---
Hs_PTPRZ D1     NVEVIVMITNLVEKGRRKCDQYWPA--DGSEEYGNFLVTQKSVQV-----LAYYTVRNFTL---RNTKIKKG---SQKGRPSGRVVTQYHYTQWPDMGVPEYS-LPVLTFVRKAAYA---
Hs_PTPRG D1     NTGIIVMITNLVEKGRRKCDQYWPT--ENSEEYGNIIVTLKSTKI-----HACYTVRRFSI---RNTKVKKGQKGNPKGRQNERVVIQYHYTQWPDMGVPEYA-LPVLTFVRRSSAA---
D2 domains
Hs_CD45 D2      KVKVIVMLTELKHGDQEICAQYWG---EGKQTYGDIEVDLKDTDK-----SSTYTLRVFEL---RHSKRK-----------DSRTVYQYQYTNWSVEQLPAEP-KELISMIQVVKQKLPQ
Pm_CD45 D2      NCSHIVMLSELSEGGKEQSAHYWPV--KGTQNYGAVGVTVKNVTS-----RRDLVVRELS-----LTYEN-----------KESVVTQIQYPHWKPDGLPKSP-KALVSIMNAVQGCQK-
Hs_PTPRK D2     GCTSIVMLNEV-DL-SQGCPQYWPEEGM-LR-YGPIQVECMSCSM-----DCDVINRIFRICNLTRPQEG-----------Y-LMVQQFQYLGWASHREVPGSKRSFLKLILQVEKWQEE
Hs_PTPRM D2     HCTSVVMLNDV-DP-AQLCPQYWPENGV-HR-HGPIQVEFVSADL-----EEDIISRIFRIYNAARPQDG-----------Y-RMVQQFQFLGWPMYRDTPVSKRSFLKLIRQVDKWQEE
Hs_PTPRZ D2     NAQLVVMIPDGQNM-AEDEFVYWPNKDE-PINCESFKVTLMAEEHKCLSNEEKLII---QDFILEATQDD-----------YVLEVRHFQCPKWPNPDSPISKTFE------LISVIKEE
Hs_PTPRG D2     NAQIIVMLPDNQSL-AEDEFVYWPSREE-SMNCEAFTVTLISKDRLCLSNEEQIII---HDFILEATQDD-----------YVLEVRHFQCPKWPNPDAPISSTFE------LINVIKEE
```

```
                             PTP signature motif                             Q-loop
D1 domains
Hs_CD45 D1      -------SNFFSGPIVVHCSAGVGRTGTYIGIDAMLEGLEAENKVDVYGYVVKLRRQRCLMVQVEAQYILIHQALVEY
Pm_CD45 D1      -------NGAGCTAVVVHCSAGVGRSGTYIGLDCLVRQLENEGHVDVYGCVFRLRHQRPLMVQVESQYVLLHRALLEH
Hs_PTPRK D1     -------NPPSAGPIVVHCSAGAGRTGCYIVIDIMLDMAEREGVVDIYNCVKALRSRRINMVQTEEQYIFIHDAILEA
Hs_PTPRM D1     -------SPPSAGPLVVHCSAGAGRTGCFIVIDIMLDMAEREGVVDIYNCVRELRSRRVNMVQTEEQYVFIHDAILEA
Hs_PTPRZ D1     -------KRHAVGPVVVHCSAGVGRTGTYIVLDSMLQQIQHEGTVNIFGFLKHIRSQRNYLVQTEEQYVFIHDTLVEA
Hs_PTPRG D1     -------RMPETGPVLVHCSAGVGRTGTYIVIDSMLQQIKDKSTVNVLGFLKHIRTQRNYLVQTEEQYIFIHDALLEA
D2 domains
Hs_CD45 D2      KNSSEGNKHHKSTPLLIHCRDGSQQTGIFCALLNLLESAETEEVVDIFQVVKALRKARPGMVSTFEQYQFLYDVIAST
Pm_CD45 D2      -------ENGNHRHIVVHCSDGASRTGTFCALWNTLEAARIEGMVDFFQAVKWLNMQRPEIVKNKVHYRFLYETVCSF
Hs_PTPRK D2     -------CEEGEGRTIIHCLNGGGRSGMFCAIGIVVEMVKRQNVVDVFHAVKTLRNSKPNMVEAPEQYRFCYDVALEY
Hs_PTPRM D2     -------YNGGEGRTVVHCLNGGGRSGTFCAISIVCEMLRHQRTVDVFHAVKTLRNNKPNMVDLLDQYKFCYEVALEY
Hs_PTPRZ D2     -------AANRDGPMIVHDEHGGVTAGTFCALTTLMHQLEKENSVDVYQVAKMINLMRPGVFADIEQYQFLYKVILSL
Hs_PTPRG D2     -------ALTRDGPTIVHDEYGAVSAGMLCALTTLSQQLENENAVDVFQVAKMINLMRPGVFTDIEQYQFIYKAMLSL
```

### Supplemental Figure 21

**A**

signature phosphatase motif

```
                ↓    ↓
Hs_CD45 D1   VHCSAGVGRT 835
Pm_CD45 D1   VHCSAGVGRS 588
Hs_CD45 D2   IHCRDGSQQT 1151
Pm_CD45 D2   VHCSDGASRT 896
```

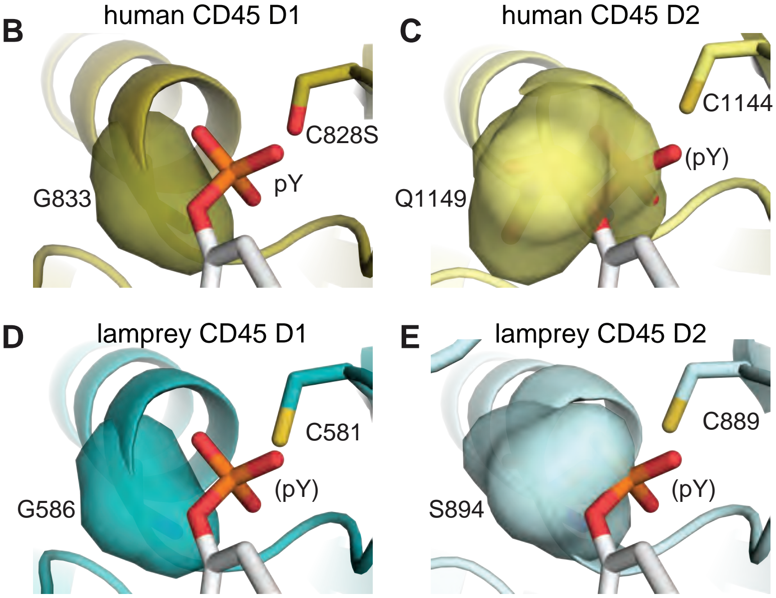



**F**

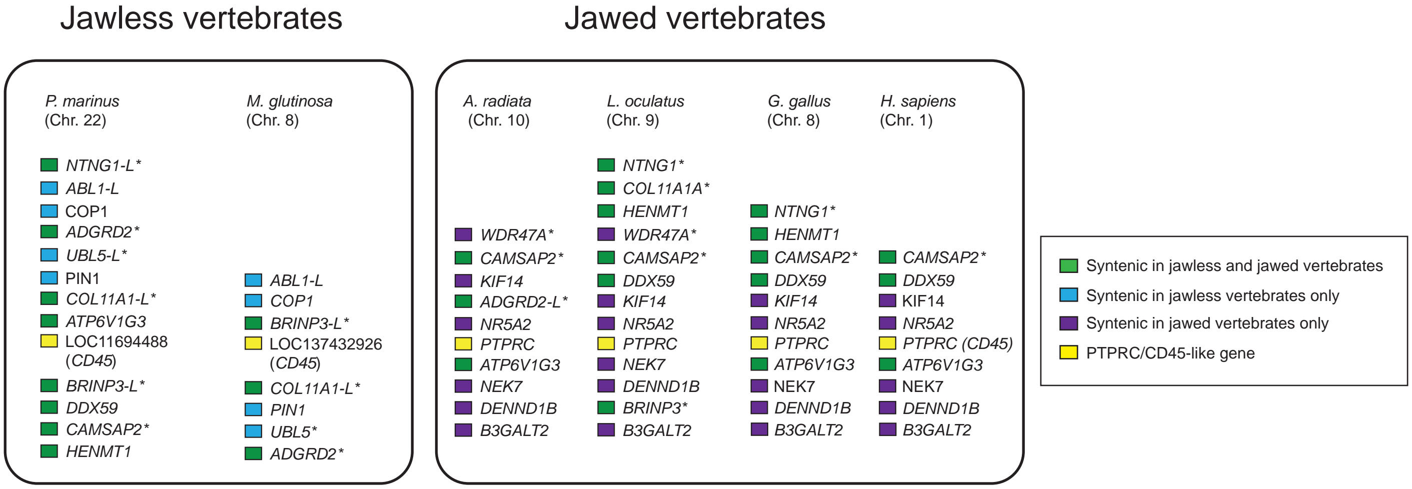

### Supplemental Figure 22

**A** **Sea lamprey C-terminal SRC kinase-like (CSK)**
**Gene accession number: LOC116942100**
**Protein accession number: XP_032809576.1**

```
MTDHETWAPGTHCVARYNYHGTANDDLSFNKGDVLIIVSDNKDRNWYQARNKDGREGFIPANYVQKREAV
KTDGKLSMMPWFHGKIPREQAERLLCPPEDGMFLVRESTNYPGDYTLCVCAGGKVEHYRIIYRESRLTID
EESYFDNLIQLVEHYTQEEDGLCTRLIKPKPIEGAIAAQEVFSKGGWVIDVHELNLGSSVGKGEFGDVLE
GCYRGNRVAVKIIKSDATAQAFLAEAAVMTEIRHKNLVQLLGVVMGDYLYIVTEFMGKGSLVDYLRSRGR
SVITQRDLIQFSLDVCEGMEYLESRRFVHRDLAARNVLVSDDSIAKVSDFGLAKEQATATVDSSKLPVKW
TAPEALRHNAFTSQSDVWSYGVLLWEVYSFGRVPYPRVPLKDVVSHVEKGYRMDAPEQCPPVVYQLMRDC
WSLDPQKRPKFQDLRRRIEAEKGRIASE
```

**B**

```
Hs_CSK      MSAIQAAWPSGTECIAKYNFHGTAEQDLPFCKGDVLTIVAVTKDPNWYKAKNKVGREGII  60
Pm_CSK      -MTDHETWAPGTHCVARYNYHGTANDDLSFNKGDVLIIVSDNKDRNWYQARNKDGREGFI  59
              : : :*  **.*:*:**:****::** * ***** **: .** ***:*:** ****:*

Hs_CSK      PANYVQKREGVKAGTKLSLMPWFHGKITREQAERLLYPPETGLFLVRESTNYPGDYTLCV  120
Pm_CSK      PANYVQKREAVKTDGKLSMMPWFHGKIPREQAERLLCPPEDGMFLVRESTNYPGDYTLCV  119
            *********.**:. ***:******** ******** *** *:*****************

Hs_CSK      SCDGKVEHYRIMYHASKLSIDEEVYFENLMQLVEHYTSDADGLCTRLIKPKVMEGTVAAQ  180
Pm_CSK      CAGGKVEHYRIIYRESRLTIDEESYFDNLIQLVEHYTQEEDGLCTRLIKPKPIEGAIAAQ  179
            ...********:*: *:*:**** **:**:*******.: *********** :**::***

Hs_CSK      DEFYRSGWALNMKELKLLQTIGKGEFGDVMLGDYRGNKVAVKCIKNDATAQAFLAEASVM  240
Pm_CSK      EVFSKGGWVIDVHELNLGSSVGKGEFGDVLEGCYRGNRVAVKIIKSDATAQAFLAEAAVM  239
            : * :.**.::::**:* .::********: * ****:**** **.***********:**

Hs_CSK      TQLRHSNLVQLLGVIVEEKGGLYIVTEYMAKGSLVDYLRSRGRSVLGGDCLLKFSLDVCE  300
Pm_CSK      TEIRHKNLVQLLGVVMGD--YLYIVTEFMGKGSLVDYLRSRGRSVITQRDLIQFSLDVCE  297
            *::**.********:: :   ******:*.***************:    *::*******

Hs_CSK      AMEYLEGNNFVHRDLAARNVLVSEDNVAKVSDFGLTKEA-SSTQDTGKLPVKWTAPEALR  359
Pm_CSK      GMEYLESRRFVHRDLAARNVLVSDDSIAKVSDFGLAKEQATATVDSSKLPVKWTAPEALR  357
            .*****...**************:*.:********:**  ::* *:.*************

Hs_CSK      EKKFSTKSDVWSFGILLWEIYSFGRVPYPRIPLKDVVPRVEKGYKMDAPDGCPPAVYEVM  419
Pm_CSK      HNAFTSQSDVWSYGVLLWEVYSFGRVPYPRVPLKDVVSHVEKGYRMDAPEQCPPVVYQLM  417
            .: *:::*****:*:****:**********:****** :*****:****: ***.**::*
```

Red = SH3 domain

Blue = SH2 domain

Green = Kinase domain

### Supplemental Figure 23

**A**

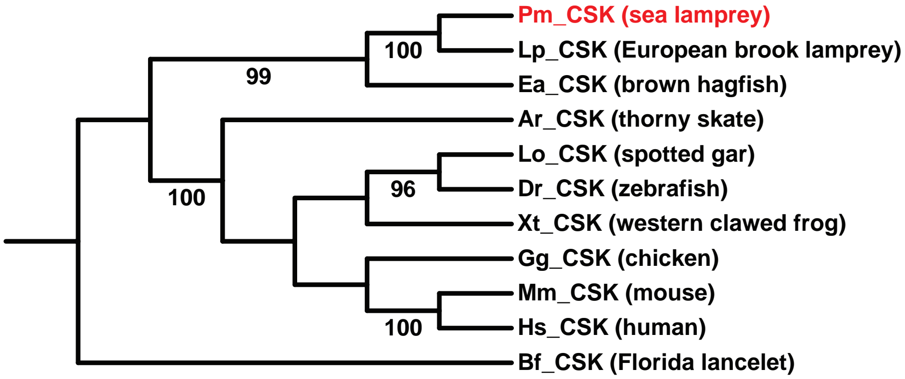


**B**

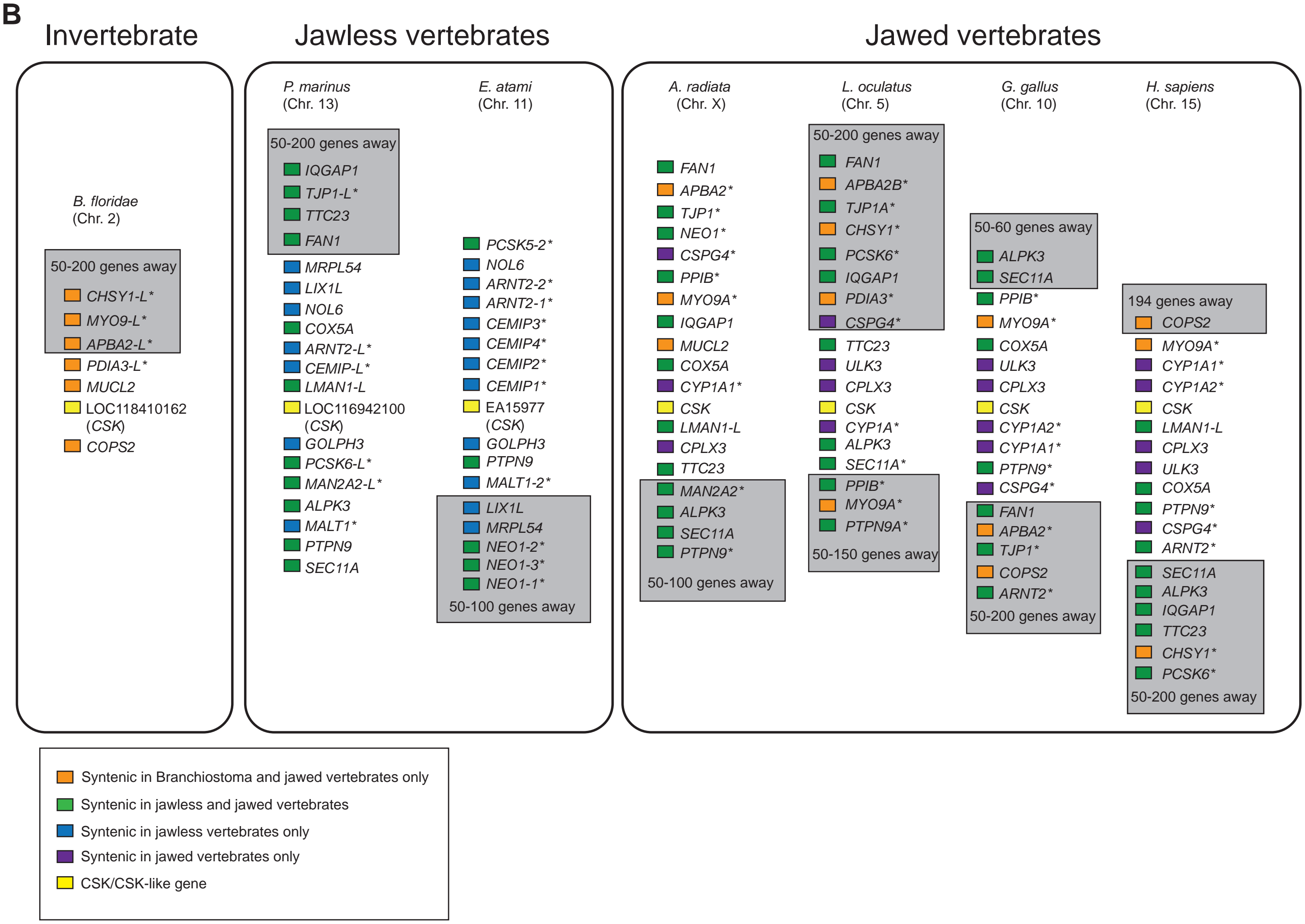

### Supplemental Figure 24

#### A Sea lamprey SH2 domain containing leukocyte protein-1 (SLP-1)

**Gene accession number: LOC116947162**
**Protein accession number: XP_032818499.2**

```
MFPNKFGRGQSVVQPSRQRASGPTPMDSQKADDVNGEWPDEEFDNSDEEYEEPGKEEQDDDDDDAHNYEDPEDNEGEEYEKPGKE
EQDDDDDDEHNYEDPEEPDDPHQSSIPRQGQDTPQSPKASWAQQEEEEDEDYEVPIDEELELQAHRVNPQSFHRAAAKESTYNAR
GAERRCDEEDDGQNYEKPTDEDAIQPHTPYGRPQSSQKPAKEFGHSTYAAQPEAEEDDDQDYDDPPEENPNGDTDDDYVQPGASL
EPNDHDYDKPDEEDPPEYELPPKSPDNNSPSVVPARTCDDGVYADERRSFIVQQRPVPSAPLAESFRLNLHTKDQESDRDYVTPI
ADSPTKSDDRTSVAPLSKEQKAGPKRGNSAPPFSKTQSNCNKNFRSLSGPHCPVTYPARPHSVLAHVGARAQHPGAHATEKECLP
RHVMRPPSSPIPPAIHNFGQMSLQHNGQQPQQQQHQQQHQQQHQHGARVHHPLHLGRSASTQPPPPKSPSTLAPLGKQHQRQKSA
SIPPMAAGRPFNNRSPQKPAPFPPSRPAGFHEQLSPGGGGGGGRLHLHHTHGKPPSSPLRRQNNVHLEDADSFADRGAECELKRS
PPVPLAPVSRSDAVRHLEKLDVHARPMVPLSPRPLLSSREGSSEAVTPPPPPSASSVYPTLPYRPSLSLPTAAHPRSPLPSPSFL
SNQTFSMLTQKSEDSTGSPEKDLRYPYQTHESQLCRHPSDMEIYSKIWYASRFDRRKAEDILRASNLDGAFMVRRSSGHQQNQPY
TLVVYFKRTVFNIQIRYVEAEQKYALGMEKAGEERFNSVPEMIEHYELMPLTLIGNQQTVRGSTRLLYPISS
```

#### B Sea lamprey SH2 domain containing leukocyte protein-2 (SLP-2)

**Gene accession number: LOC116941236**
**Protein accession number: XP_032807958.2**

```
MSARQPKNKNVQLWKPQDVVDWFRQNQLEDCASVAWRNQIDGKALLELHPSVLQVFPERSRMKVQILSKTLGEQPRMPWNKFSSS
KLVPNPPDKDYTAQPPAQTGDVWSENEFDTEDDDYEEPDADPNIPPSAQATRVCPCPEPSQPSSEDDSYEEPDVEGPDYDDPSKL
EDDYEQTPCEKQKYPPIVATSIGGGGDDDDNKDYIDKDSISINSSKSASLERRSNDGEDQEDYIVAVENVPNEGCFLKGEPSLSM
RPETRPKSHEKPTNQYPYPLPPKPVPDRPPTLHKPFLPSTPKPGSDNSQAFLKTRSLEKSIQHSSSATNPNHTLPSSFKVSSPTH
PKLSSARPHLLHLNANIPAVVPRPKPTPNMISAPHMTASHLGGAPKCSPKPTFNADAPPSQAIPGGSGPPPPFGRKVNNGHGGFP
LPIPVPEKPLKPKGYLTTGHATMHAPPPVQAGHRSQQRKVSHVFPPRLQQTPHQEGACVDSESDTGDYEIPNEEEKETPQKINDH
MNRYPHPTPPPPSRPAPLGPPPVDRVSKPNTAGRSLIMNKEIPSEISAMPRSPLLPQSSRKPSLLSGNQAGHKPHVSPGSIKRSE
EDPRMFAGDTSTKQSLGHSSSFSSRGGGGAAVGGLSPSQYSIPPEINNCDRKTAEAMDGAFMVRTSSKDKTNQPYTLVIYYEEKI
FNIPIRYLEKYNQYALGTEKVKEEKFDSILDIIEHYKKMPLLLIGGQHGIKKSTLLIHQVRI
```

#### C Sea lamprey SH2 domain containing leukocyte protein-3 (SLP-3)

**Gene accession number: LOC116941513**
**Protein accession number: XP_032808544.2**

```
MRNVTNPLHGKLIGKKNPMSIPEAAMPTREDVKTWICQDVAHFLVQQGLQDCAAIAQRFNIDGARFLALSHMDLHKFPVNCQPQI
FKLSQDINKLDPKGKWKVVAELTKRFQVSPTDMWQTGKEKMTRLVKTEPPTPPPPDYKQDLPYEEPYKSEACIYDDCITQAGQHQ
ASHKESSTQDSSSDSDMDYIIPNGASANLGNLPHAKGSPKQRKPKPVEHMNAFDYENEEDISPQNTVAVTRGILKSVRATLISRG
DSTSRAETPPSPVPRPSHLQSSHSISSCGPSPMKNSVQGEKDLPKETPGKELRSRRCLYGAIPKSNSESQSGHGRGQLPQLPVAS
SSRPLPDAPGTAQPRAFIPLPLPPLSNFSAGLRPVLDSVGGSDAVKGAPRNFTAPRLITAAGAPTPSSSSFSHSDAGMGGCKLSA
TLPWPTAADSASSSFNDLQSRKWYAGKCDSGLAKKVVKSYNKDGAFLVRQSSGDRVTQPYTLVVHYGGSIYNLRLYWDPVSTKFY
LSKEHSFMTVVDLVEHYKQKPLYLKTESSSATQLASTWLRYPVCI
```

Blue = SH2 domain

### Supplemental Figure 25

**A**

SH2 domain

```
Pm_SLP-3      ------------------SASSSFNDLQSRKWYAGKCDSGLAKKVVKSYNKDGAFLVRQS    476
Hs_CLNK       ------------------PKRSDRKDVQHNEWYIGEYSRQAVEEAFMKENKDGSFLVRDC    337
Hs_SLP-76     ------------------PSPAEEENSLNEEWYVSYITRPEAEAALRKINQDGTFLVRDS    450
Pm_SLP-2      ------------------AVGGLSPSQYSIPPEINNCDRKT------AEAMDGAFMVRTS    661
Hs_SLP-65     ------------------TISEQEAGVLCKPWYAGACDRKSAEEALHRSNKDGSFLIRKS    374
Pm_SLP-1      ------------------CRHPSDMEIYSKIWYASRFDRRKAEDILRASNLDGAFMVRRS    756
                                                .                **:*::* .

Pm_SLP-3      SGDRVTQPYTLVVHYGGSIYNLRLYWDPVSTKFYLS----KEHSFMTVVDLVEHYKQKPL    532
Hs_CLNK       STKSKEEPYVLAVFYENKVYNVKIRFLERNQQFALGTGLRGDEKFDSVEDIIEHYKNFPI    397
Hs_SLP-76     SKKTTTNPYVLMVLYKDKVYNIQIRYQKESQVYLLGTGLRGKEDFLSVSDIIDYFRKMPL    510
Pm_SLP-2      SKDKTNQPYTLVIYYEEKIFNIPIRYLEKYNQYALGTEKVKEEKFDSILDIIEHYKKMPL    721
Hs_SLP-65     SGHDSKQPYTLVVFFNKRVYNIPVRFIEATKQYALGRKKNGEEYFGSVAEIIRNHQHSPL    434
Pm_SLP-1      SGHQQNQPYTLVVYFKRTVFNIQIRYVEAEQKYALGMEKAGEERFNSVPEMIEHYELMPL    816
              * .   :**.* : :   ::*: : :      : *.     .. * :: :::  ..  *:

Pm_SLP-3      YLKTESSSATQLAST-WLRYPVCI-------*  555
Hs_CLNK       ILIDGKDKTGVHRKQCHLTQPLPLTRHLLPL*  428
Hs_SLP-76     LLIDGKNR--GSRYQCTLTHAAGYP------*  533
Pm_SLP-2      LLIGGQHG--IKKST-LLIHQVRI-------*  742
Hs_SLP-65     VLIDSQNN--TKDST-RLKYAVKVS------*  456
Pm_SLP-1      TLIGNQQT--VRGST-RLLYPISS-------*  837
               *   .           *
```

Blue = SH2 domain

[yellow] = YxxP motif

Y = Tyrosine (various motifs)

**B**

N-terminal tyrosine region

```
Hs_SLP-76   -SSFEEDDYESPNDDQDGEDDGD---YESPNEEEEAPV------------EDDADYEPPP  149
Pm_SLP-1    -FDNSDEEYEEPGKEEQDDDDDDAHNYEDPEDNEGEEYEKPGKEEQDDDDDDEHNYEDPE  101
Hs_SLP-65   -SDDFDSDYENPDEHSDSEM------YVMPAEENA-----------------DDSYEPPP  100
Pm_SLP-2    -FDTEDDDYEEPDADPNIPPSAQATRVCPCPEPSQPSSEDDSYEEPDVEG---PDYDDPS  168
Pm_SLP-3    -DYKQDLPYEEPYKSEACIYDDCITQAGQHQASHKESSTQDSSSDS------DMDYIIPN  191
```

**C**

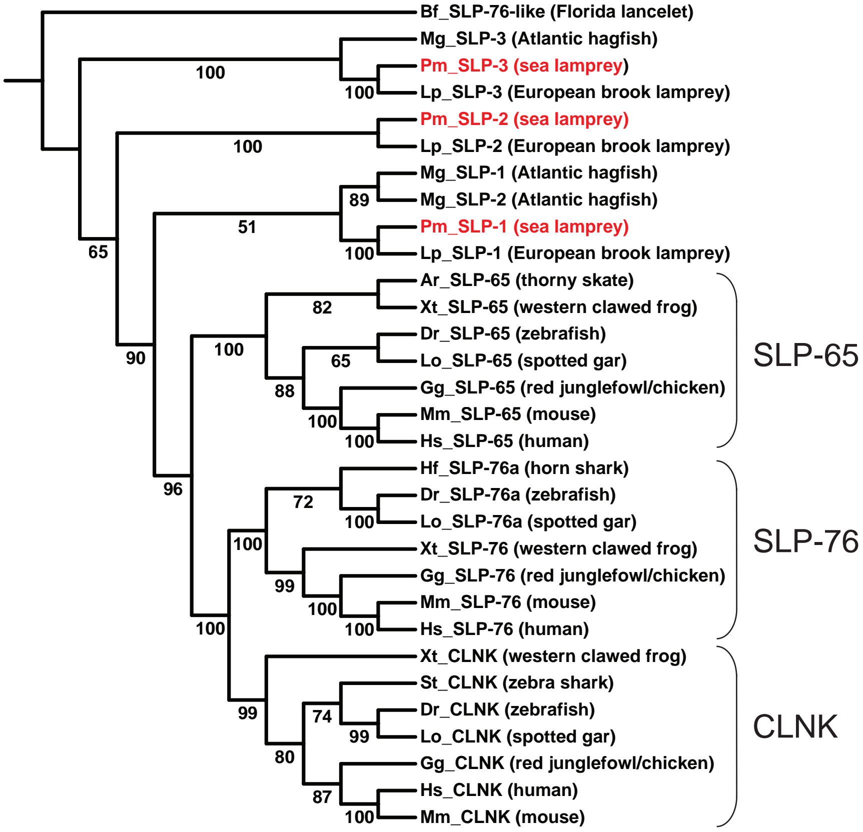

### Supplemental Figure 26

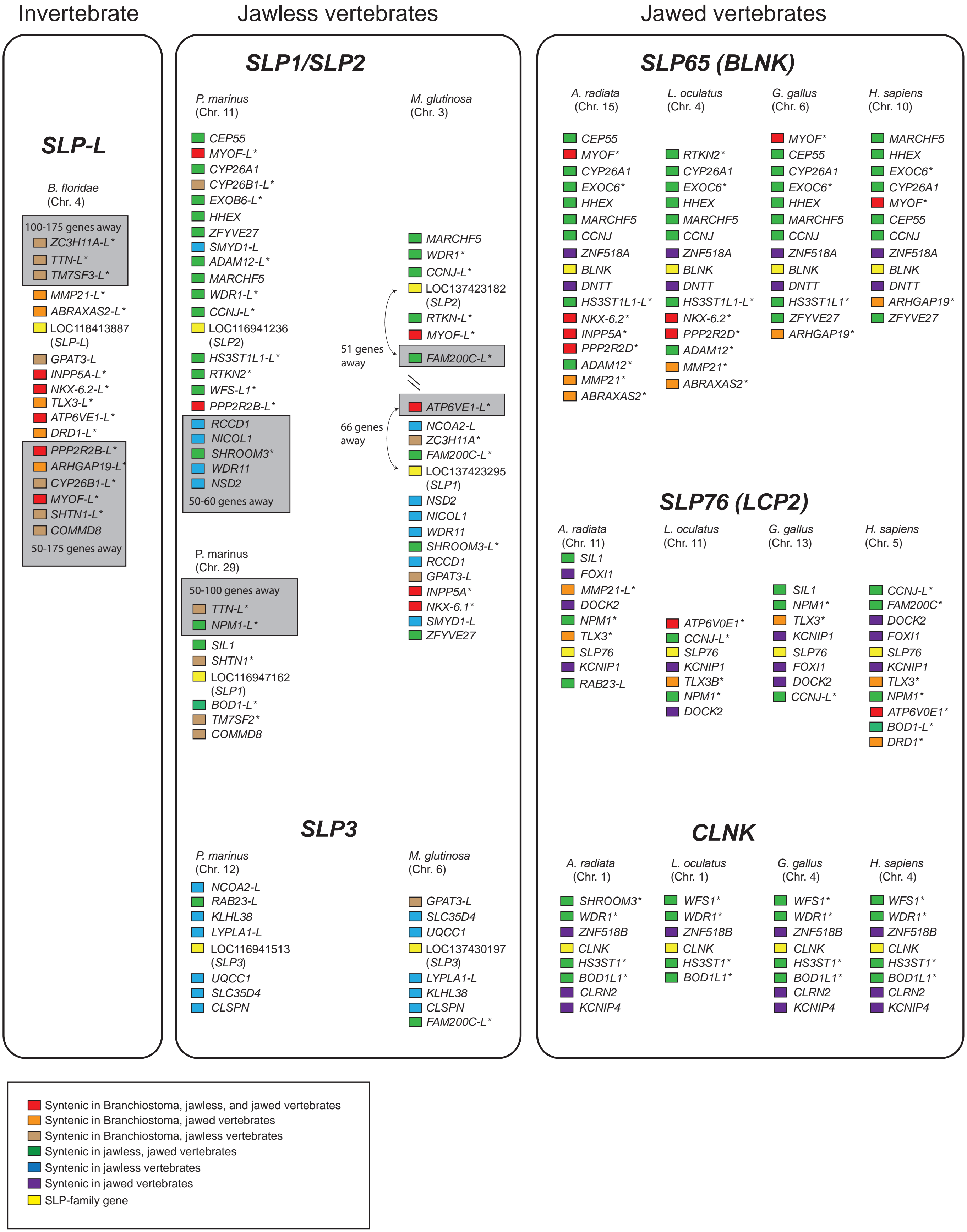

### Supplemental Figure 27

**A** **Sea lamprey TEC family kinase 1 (TEC-1)**
**Gene accession number: LOC116943693**
**Protein accession number: XP_032812673.2**

MYSPNASWSASSEHPLKFVRRSSADCLLSEILLKRSQQKKKLSPLNYKERLFVLNKSSLCYYECNPTSQKIGSRKGCILLSRIRCV
DRVLTTPYTSPEKRFPFQVIYDQNGCLYVFAPNEVSQHTWVSMLKQEIQHNACLWVKYHPHFWSEGMWLCCQQTARNAIGCTEYQR
MSRAGNTAVPNNLPPPPQSPLPSPPLPPLPPSPPTSPLLQSSPSPMGPLHQMTQSVAPTLPPATPHPPSCPTLAANESRTATEAAA
AAAGDGETAMWVEALYNLTVTESQDLSLVAGQEYRVLDHSDEYWWKARDKQGREGFIPSNYVMEKTFKGLEAYEWYSKDISRSMAE
QLLKEEGKEGGFVVRDSSHAGVYTVSIYTNSLGDTGVVKHYQIKEVCEPQRMYYVAENHLFENIPNLINYHQHNSAGLVARLKHSV
LSRARTASFSSGQSSQWEIDPSELSLLQELGSGQFGVVRLGVWKRVRGNVAIKMLHEATMSEDDFIEEAKTMMRLWHPKLVHFYGV
SCRKRPFLLVTEYMEAGNLESFVRERRGANSASQLLQMCADVCEAMAYLERESFLHRDLAARNCLVNAQGTVKVSDFGMSRYVLDD
QYTSSSGTKFPVRWSPPEVFLNNKFSSKSDVWAFGILMWEVFSEGMLPYDPWSNSNVVEQVQAGYRLYRPERATQPVHLIMHSCWH
ERPEERPSFQSLLESIQHQLK

**B** **Sea Lamprey TEC family kinase-2 (TEC-2)**
**Gene accession number: LOC116953331**
**Protein accession number: XP_075930008.1**

MNGSMSREVLLQDLLMKRSQQRKITSPCNFKERVFILTSDRISYYEGTLERLGSRKGVVELNKVQCVASITMCSEGGTPGNGWYPF
QVVHEEATLYVFTLHESVRNKWVNMLKDVTRQNQCLLSKFHPSLWGNTKWPCCGQPDKKAIGCVVYTHHSDVKSLTYQKPLPPIPD
EEQNTGPDVSWASPMRRLPPPPPPVEKPCYQLLALFDFGGLEPHDLPLMRGAVYELVDNHDPHWWKARNEHGQEGYVPSSYVSIMT
GNIVKQSEWFCKDVTRVRAEQLLKQQGKDGSYMVRDSSQSGKFTVSVFTTKPTETIKHYHIKETSHGQFFLAEKHVFSSIPELIIY
HQHNAAGLVVRLRHPVNHQSIGAPTTVGFSYQKWEIDPQELTFTHELGSGQYGVVRLGQWKRQKLVAVKMIQEGAMSEEDFIEEAK
VMMQLSHPRLVQLYGVCTQQRPLCIVTEYMVGGSLLSFLKSQRGSTVPELMAEICLDVCEAMSYLEEKMFLHRDLAARNCLVGEGN
IVKVSDFGMTRYVLDDQYTCSMGAKFPVKWSPPEVFQYTRFSTKSDVWSFGVLMWEVYTEGHMPFEGWSNQQVVDEILRGCRLYQP
ALSPPTAYNIMLDCWQEKPESRCSFIELLPRIRALCVQDYSE

**C**

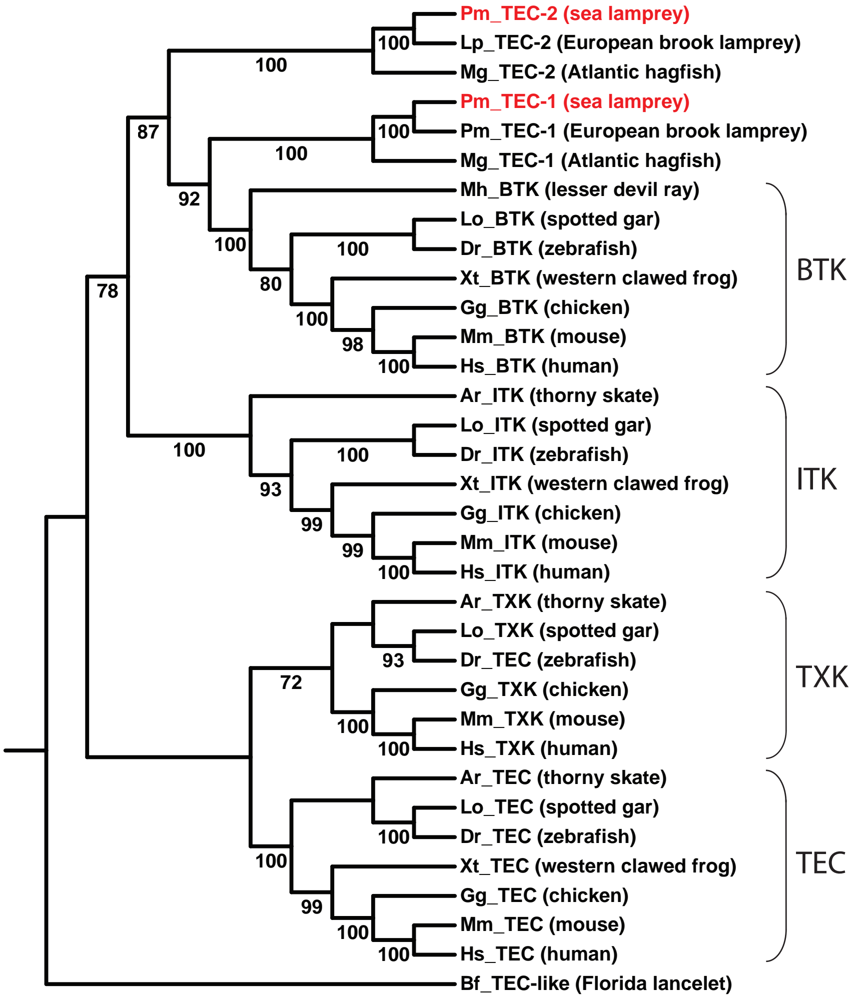

### Supplemental Figure 28

```
Hs_BMX      ---------------------MDTKSILEELLLKRSQQKKKMSPNNYKERLFVLTKTNLS        39
Pm_TEC-1    MYSPNASWSASSEHPLKFVRRSSADCLLSEILLKRSQQKKKLSPLNYKERLFVLNKSSLC        60
Hs_BTK      ----------------------MAAVILESIFLKRSQQKKKTSPLNFKKRLFLLTVHKLS        38
Pm_TEC-2    ---------------------MSREVLLQDLLMKRSQQRKITSPCNFKERVFILTSDRIS        39
Hs_TXK      ------------------------------------------------------------        0
Hs_ITK      ---------------------MNNFILLEEQLIKKSQQKRRTSPSNFKVRFFVLTKASLA        39
Hs_TEC      ---------------------MNFNTILEEILIKRSQQKKKTSPLNYKERLFVLTKSMLT        39


Hs_BMX      YYEYDK--MKRGSRKGSIEIKKIRCVEKVNLEEQT---------------------PVER        76
Pm_TEC-1    YYECNPTSQKIGSRKGCILLSRIRCVDRVLTTPYT---------------------SPEK        99
Hs_BTK      YYEYDFERGRRGSKKGSIDVEKITCVETVVPEKNPPPERQIPRRGEESSEMEQISIIERF        98
Pm_TEC-2    YYEGTL--ERLGSRKGVVELNKVQCVASITMCS-------------------EGGTPGNG        78
Hs_TXK      ------------------------------------------------------------        0
Hs_ITK      YFEDRH--GKKRTLKGSIELSRIKCVEIV-KSD--------------------ISIPCHY        76
Hs_TEC      YYEGRA--EK-KYRKGFIDVSKIKCVEIV-KND-------------------DGVIPCQN        76


Hs_BMX      QYPFQIVYK-DGLLYVYASNEESRSQWLKALQKEIRGNPHLLVKYHSGFFVDGKFLCC--        133
Pm_TEC-1    RFPFQVIYDQNGCLYVFAPNEVSQHTWVSMLKQEIQHNACLWVKYHPHFWSEGMWLCC--        157
Hs_BTK      PYPFQVVYD-EGPLYVFSPTEELRKRWIHQLKNVIRYNSDLVQKYHPCFWIDGQYLCC--        155
Pm_TEC-2    WYPFQVVHE-EATLYVFTLHESVRNKWVNMLKDVTRQNQCLLSKFHPSLWGNTKWPCC--        135
Hs_TXK      ---------------------------------------MILSSYNTI---QSVFCCCCC        18
Hs_ITK      KYPFQVVHD-NYLLYVFAPDRESRQRWVLALKEETRNNNSLVPKYHPNFWMDGKWRCC--        133
Hs_TEC      KYPFQVVHD-ANTLYIFAPSPQSRDLWVKKLKEEIKNNNNIMIKYHPKFWTDGSYQCC--        133
                                                    :  .::     :  : **

Hs_BMX      QQSCKAAPGCTLWEAYANLHTAV--------NE-EKHRVPTFPDRVLK---------IPR        175
Pm_TEC-1    QQTARNAIGC-----------TEYQRMSRAGNTAVPNNLPPPPQSPLPSPPLPPLPPSPP        206
Hs_BTK      SQTAKNAMGCQILENRNGSLKPG---------SSH-------------RKTKKPLPPTPE        193
Pm_TEC-2    GQPDKKAIG-----------CVVYTHHSDVK---S-------------LTYQKPLPPIPD        168
Hs_TXK      CSVQKRQMRTQISLSTDEELPEKYTQRRRPWLSQL-------------SNKKQSNTGRVQ        65
Hs_ITK      SQLEKLATG-----------CAQYDPT-------K-------------NASKKPLPPTPE        162
Hs_TEC      RQTEKLAPG-----------CEKYNLF-------E-------------SSIRKALPPAPE        162
             .  :

Hs_BMX      AVPVLKMDAPSSSTTLAQYDNESKKNYGSQP---PSS-----------------------        209
Pm_TEC-1    TSPLLQSS-PSPMGPLHQMTQSVAPTLPPATPHPPSCPTLAANESRTATEAAAAAAGDGE        265
Hs_BTK      EDQIL---------------------KKPLPP-EPAAA-----------------PVSTS        214
Pm_TEC-2    EEQNTGPD-V-------SWASPMR--RLPPPP-PP----------------------VEK        195
Hs_TXK      ---------------------PSK--RKPLPP-LP--P-----------------SEVAE        82
Hs_ITK      ---------------------DNR--RPLW----------------------------EP        171
Hs_TEC      ---------------------TKK--RRPPPP-IP--L-----------------EEEDN        179


Hs_BMX      --STSLAQYDSNSKKIYGSQPNFN-MQYIPREDFPDWWQVRKLKSSSSSEDVASSNQKER        266
Pm_TEC-1    TAMWVEALYNLTVTESQDLSLVAGQEYRVLDHSDEYWWKARDKQGREG---FIPS-----        317
Hs_BTK      ELKKVVALYDYMPMNANDLQLRKGDEYFILEESNLPWWRARDKNGQEG---YIPS-----        266
Pm_TEC-2    PCYQLLALFDFGGLEPHDLPLMRGAVYELVDNHDPHWWKARNEHGQEG---YVPS-----        247
Hs_TXK      EKIQVKALYDFLPREPCNLALRRAEEYLILEKYNPHWWKARDRLGNEG---LIPS-----        134
Hs_ITK      EETVVIALYDYQTNDPQELALRRNEEYCLLDSSEIHWWRVQDRNGHEG---YVPS-----        223
Hs_TEC      SEEIVVAMYDFQAAEGHDLRLERGQEYLILEKNDVHWWRARDKYGNEG---YIPS-----        231
                  * ::    .             :       **:.:.  . ..      *

Hs_BMX      NVNHTTSKISWEFPESSSSEEEENLDDYDWFAGNISRSQSEQLLRQKGKEGAFMVRNSSQ        326
Pm_TEC-1    --------------NYVMEKTFKGLEAYEWYSKDISRSMAEQLLKEEGKEGGFVVRDSSH        363
Hs_BTK      --------------NYVTEAE-DSIEMYEWYSKHMTRSQAEQLLKQEGKEGGFIVRDSSK        311
Pm_TEC-2    --------------SYVSIMTGNIVKQSEWFCKDVTRVRAEQLLKQQGKDGSYMVRDSSQ        293
Hs_TXK      --------------NYVTENKITNLEIYEWYHRNITRNQAEHLLRQESKEGAFIVRDSRH        180
Hs_ITK      --------------SYLVEKSPNNLETYEWYNKSISRDKAEKLLLDTGKEGAFMVRDSRT        269
Hs_TEC      --------------NYVTGKKSNNLDQYEWYCRNMNRSKAEQLLRSEDKEGGFMVRDSSQ        277
                          .         :.  :*:   :.*  :*:** . .*:*.::**:*
```

```
VGMYTVSLFSKAV-NDKKGTVKHYHVHTN--AENKLYLAENYCFDSIPKLIHYHQHNSAG  383
AGVYTVSIYTNSLG--DTGVVKHYQIKEVCEPQRMYYVAENHLFENIPNLINYHQHNSAG  421
AGKYTVSVFAKST-GDPQGVIRHYVVCST--PQSQYYLAEKHLFSTIPELINYHQHNSAG  368
SGKFTVSVFTTK----PTETIKHYHIKET--SHGQFFLAEKHVFSSIPELIIYHQHNAAG  347
LGSYTISVFMGAR-RSTEAAIKHYQIKKN--DSGQWYVAERHAFQSIPELIWYHQHNAAG  237
AGTYTVSVFTKAVVSENNPCIKHYHIKETNDNPKRYYVAEKYVFDSIPLLINYHQHNGGG  329
PGLYTVSLYTKF-GGEGSSGFRHYHIKETTTSPKKYYLAEKHAFGSIPEIIEYHKHNAAG  336
 * :*:*::           .:** :          ::**.: * .** :* **:**..*


MITRLRHPVSTKANKVPDSVSLGNGIWELKREEITLLKELGSGQFGVVQLGKWKGQ-YDV  442
LVARLKHSVLSRARTASFSSGQ-SSQWEIDPSELSLLQELGSGQFGVVRLGVWKRVRGNV  480
LISRLKYPVSQQNKNAPSTAGLGYGSWEIDPKDLTFLKELGTGQFGVVKYGKWRGQ-YDV  427
LVVRLRHPVNHQSIGAPTTVGFSYQKWEIDPQELTFTHELGSGQYGVVRLGQWKRQ-KLV  406
LMTRLRYPVGLMGSCLPATAGFSYEKWEIDPSELAFIKEIGSGQFGVVHLGEWRSH-IQV  296
LVTRLRYPVCFGRQKAPVTAGLRYGKWVIDPSELTFVQEIGSGQFGLVHLGYWLNK-DKV  388
LVTRLRYPVSVKGKNAPTTAGFSYEKWEINPSELTFMRELGSGLFGVVRLGKWRAQ-YKV  395
:: **:: *         : .     * :. .:::: :*:*:* :*:*: * *      *

AVKMIKEGSMSEDEFFQEAQTMMKLSHPKLVKFYGVCSKEYPIYIVTEYISNGCLLNYLR  502
AIKMLHEATMSEDDFIEEAKTMMRLWHPKLVHFYGVSCRKRPFLLVTEYMEAGNLESFVR  540
AIKMIKEGSMSEDEFIEEAKVMMNLSHEKLVQLYGVCTKQRPIFIITEYMANGCLLNYLR  487
AVKMIQEGAMSEEDFIEEAKVMMQLSHPRLVQLYGVCTQQRPLCIVTEYMVGGSLLSFLK  466
AIKAINEGSMSEEDFIEEAKVMMKLSHSKLVQLYGVCIQRKPLYIVTEFMENGCLLNYLR  356
AIKTIREGAMSEEDFIEEAEVMMKLSHPKLVQLYGVCLEQAPICLVFEFMEHGCLSDYLR  448
AIKAIREGAMCEEDFIEEAKVMMKLTHPKLVQLYGVCTQQKPIYIVTEFMERGCLLNFLR  455
*:* :.*.:*.*::*::**:.**.* * :**::***. .. *: :: *::  * * .:::

SHGKGLEPSQLLEMCYDVCEGMAFLESHQFIHRDLAARNCLVDRDLCVKVSDFGMTRYVL  562
ERRGANSASQLLQMCADVCEAMAYLERESFLHRDLAARNCLVNAQGTVKVSDFGMSRYVL  600
EMRHRFQTQQLLEMCKDVCEAMEYLESKQFLHRDLAARNCLVNDQGVVKVSDFGLSRYVL  547
SQRGSTVPELMAEICLDVCEAMSYLEEKMFLHRDLAARNCLVGEGNIVKVSDFGMTRYVL  526
ENKGKLRKEMLLSVCQDICEGMEYLERNGYIHRDLAARNCLVSSTCIVKISDFGMTRYVL  416
TQRGLFAAETLLGMCLDVCEGMAYLEEACVIHRDLAARNCLVGENQVIKVSDFGMTRFVL  508
QRQGHFSRDVLLSMCQDVCEGMEYLERNSFIHRDLAARNCLVSEAGVVKVSDFGMARYVL  515
        . :  :* *:**.* :**    :***********.    :*:****::*:**

DDQYVSSVGTKFPVKWSAPEVFHYFKYSSKSDVWAFGILMWEVFSLGKQPYDLYDNSQVV  622
DDQYTSSSGTKFPVRWSPPEVFLNNKFSSKSDVWAFGILMWEVFSEGMLPYDPWSNSNVV  660
DDEYTSSVGSKFPVRWSPPEVLMYSKFSSKSDIWAFGVLMWEIYSLGKMPYERFTNSETA  607
DDQYTCSMGAKFPVKWSPPEVFQYTRFSTKSDVWSFGVLMWEVYTEGHMPFEGWSNQQVV  586
DDEYVSSFGAKFPIKWSPPEVFLFNKYSSKSDVWSFGVLMWEVFTEGKMPFENKSNLQVV  476
DDQYTSSTGTKFPVKWASPEVFSFSRYSSKSDVWSFGVLMWEVFSEGKIPYENRSNSEVV  568
DDQYTSSSGAKFPVKWCPPEVFNYSRFSSKSDVWSFGVLMWEVFTEGRMPFEKYTNYEVV  575
**:*..* *:***::*. ***:   ::*:***:*:**:****::: *  *::   * :..

LKVSQGHRLYRPHLASDTIYQIMYSCWHELPEKRPTFQQLLSSIEPLREKDKH---    675
EQVQAGYRLYRPERATQPVHLIMHSCWHERPEERPSFQSLLESIQHQLK-------    709
EHIAQGLRLYRPHLASEKVYTIMYSCWHEKADERPTFKILLSNILDVMDEES----    659
DEILRGCRLYQPALSPPTAYNIMLDCWQEKPESRCSFIELLPRIRALCVQDYSE--    640
EAISEGFRLYRPHLAPMSIYEVMYSCWHEKPEGRPTFAELLRAVTEIAETW-----    527
EDISTGFRLYKPRLASTHVYQIMNHCWKERPEDRPAFSRLLRQLAEIAESGL----    620
TMVTRGHRLYQPKLASNYVYEVMLRCWQEKPEGRPSFEDLLRTIDELVECEETFGR    631
  :  * ***:*  :    : :*  **:*  : * :*  **  :
```

Red = Pleckstrin homology (PH) domain

Blue = SH3 domain

Green = SH2 domain

Purple = Kinase domain

Orange = Proline rich regions

### Supplemental Figure 29

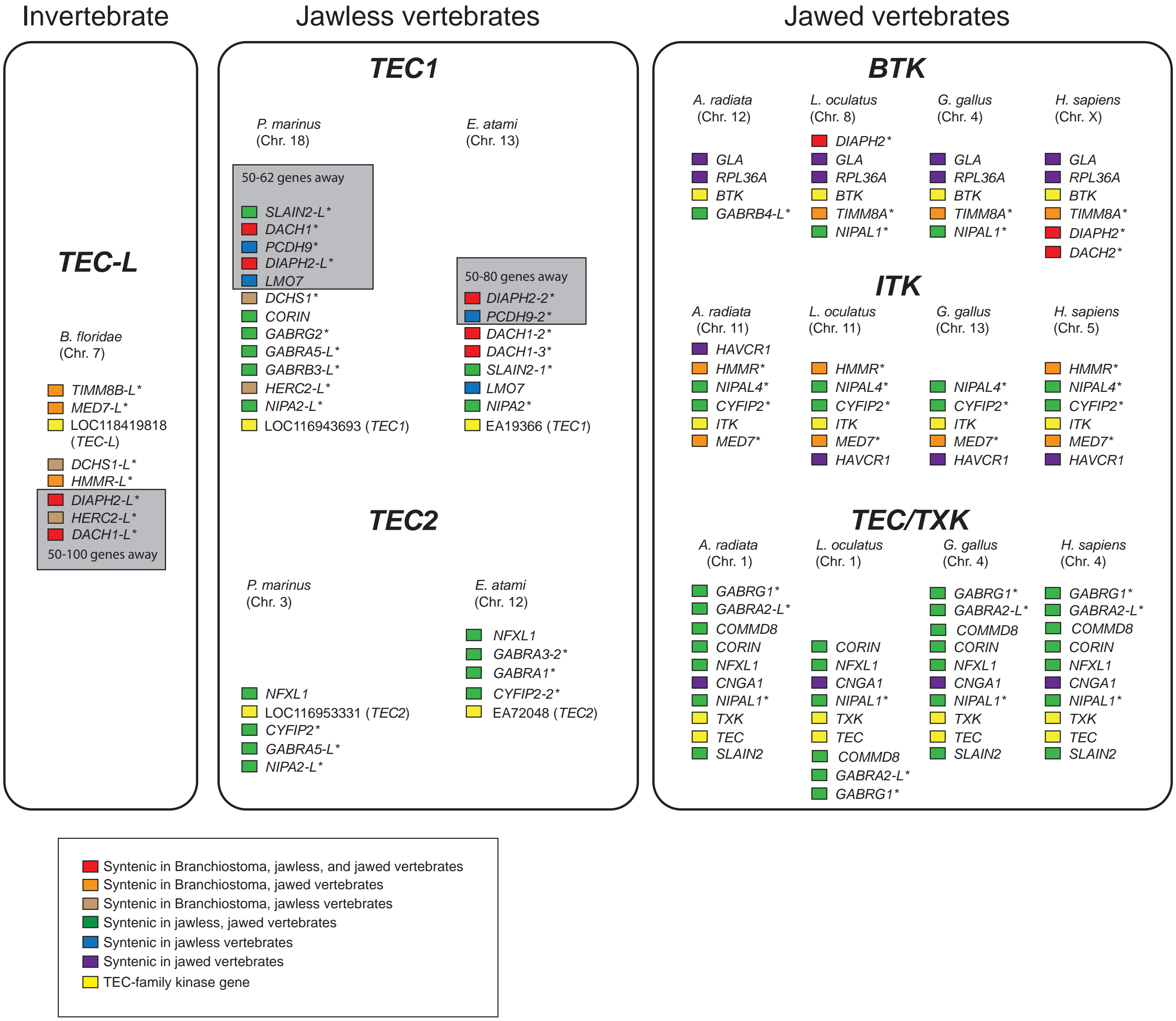

### Supplemental Figure 30

## A

**Sea lamprey VAV-like guanine nucleotide exchange factor like-1 (VAVL-1)**
**Gene accession number: LOC116944867**
**Protein accession number: XP_032814601.1**

MEEESRLWRQCAAWLVACRVLPPSHRAVQDDSQVFELAQVLRDGVLLCQLLNNVEPGSLPLKEINLRPQMSQFLCLRNIRMFINTCVNRFGMRHAELFDPFDL
FEVRDFAKVINALSKLSYSTVVQKKGIGGFPSQDLEDDEDIYHSLEEMADEYDLDEEDDIYDLPGDEECDELYEDIMKSEVMRPILPPGQMRDEDRRNCCLNE
ISETERRYTDTLETIEKHFMQPLKRLLTSKDIDAIFSNMEELLRLHRSFCTEIQHNILQRGGQNLHQIFINYKEKFVLYGLYCSKMTDASAYIDTLTAREEYR
QKIEECTHRANQGRHSLRDLLVFPMQRVLKYPLLLKELLTFTTNATERENLKRALDAMKDVGQYVNEVKRDMETLKTITKMQNSIENLNQALSMYGRPKIDDE
LKVLSVTERRSKQDRNIFLFDLAVIICKRRGDTFEMKEILDLKEYKVTDDPTPNKDNKKWSFGFFLAHLHGQNGFQFHCKTVEQKKKWMEQFEMAQSNIKPEK
WNGQNHEFEMHTFDRCTECRSCHMLLRGVFFQGYHCMRCGASAHKECLGNMDACRQPRLTDSPLNTMDKNFNGPRSAAASPTPDLGLPKMSAISGYFGIPSPP
AAYLPALTFEKKEIIELMRGDPKCNWWQGRSVVSGKVGYFPCTFVEPVRPKKVENHDYGGYPWFAEVLERSAAGDILMSCPHGTYLVRGRVRDQREYAISIRH
NDEVKHIKIVAKEGKFHITETKRFKSLVQLVEYYQVHSLKEGFSALDTNLKYPYKGSMQSVLPLRRMRGPADKPQPIGVGIARYDYVARDRAELSFREGDVVK
IYSKGVNGWWKGESCGRFGLFPFSYVEEEML

## B

**Sea lamprey VAV-like guanine nucleotide exchange factor like-2 (VAVL-2)**
**Gene accession number: LOC116953091**
**Protein accession number: XP_032828811.1**

MEEWRQCCRWLIDCKVLPVSHRVTRSDEVFDLAQALRDGVLLCQLLHNLNPQSINLKEINLRPQMSQFLCLKNIRTFINCCHEQYGIRKNDLFDAFDLFDVRD
FGKVISALSRLSQHPTCQSKNIRPFPNEETTDYNEDIYRSLEEMADEREIENEEELYDCVPCDVEGDEIYEDIMKVEAHPPSLRPANSFTSLCPTLQKRLVLD
YIGSLKQDKGGMTEDDKRNCCAKEIKETEEKYAATLESIEKNYMGPLRLTLTQLEMETIFMNIEELHRVHRAFVAEIRQSYSLSGGRKFHELFLTFKPRLLIY
GRYCSQLEGAHTCINRLLQTREDFKNKLDECTTKENGGKFSLRDLLVVPMQRVLKYHLLLKELHKHTTDQTEKTQVKRALDAMEDLAMYLNEVKRDNETLKQI
VEIQRSFDSSLKVDTLLDYGKLKMDGDLKVLQVGRAKQERYVFLFDKAALMCKRKGDNFELKHSLELASYKITNDPTSNKDSRKRQSKVWSHSFYLTPLMAGE
GYQFFCKTEELKRKWTKNFEMALSNLRPGGYQHEFQMHTFERATECHVCHMLLKGLFYQGYQCQKCGAEAHKECLDKIMQCQRPLPPSPGQIPSGLPHVQAAQ
AYQGAPLPPLKLQPTLMLSCGEMVELTRAEPESAWWEGRSLMSHQVGFFPRDFVKPVTKLGLQPVQGTVKMVNRPTEPSKSEFHYFAWFVGTMDREQANQQLR
KRSNGTYLIRERPDGPGEYAISICFNNEVKHIKIIIKDGWHHITEHRRFRGLVELIEYYQSHSLKEGFRALDTTLQHPFNEREPSRAVTRGNSANSAGHVSAS
FSLLNSQNFSFVPPSAAPFWSVFSPRMLGTAVARYSFSARDMRELSLSQGDVVKIYSKSGANQGWWRGEVDGRVGWFPSTYVEEEVV

## C

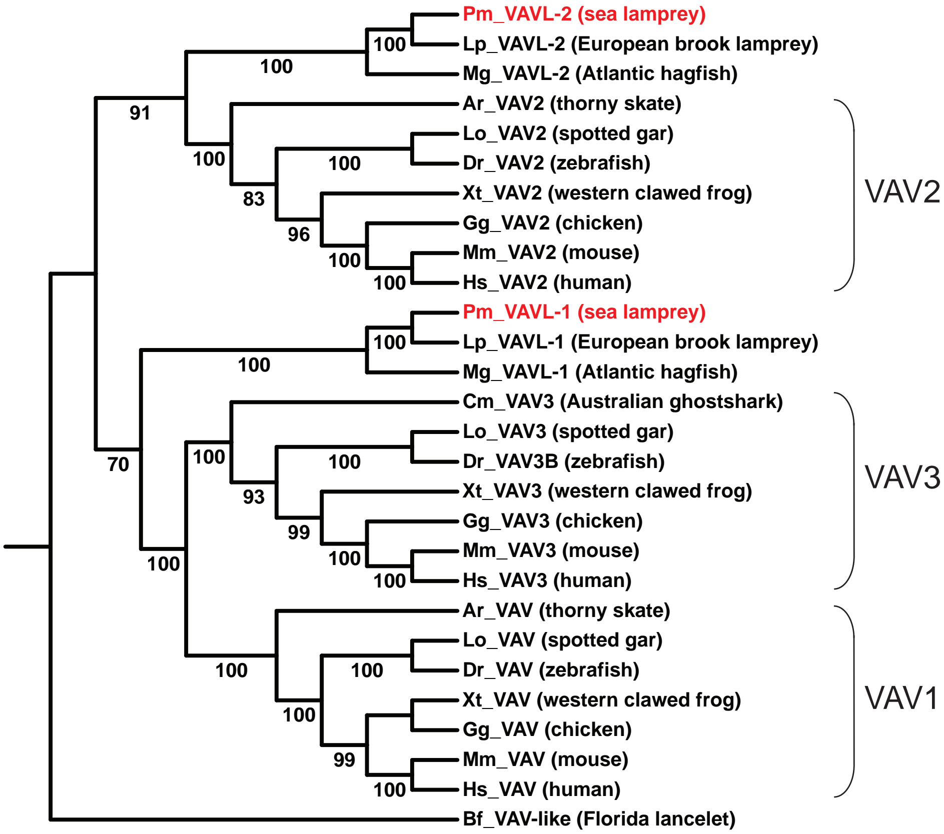

### Supplemental Figure 31

```
Pm_VAVL-2    ----MEEWRQCCRWLIDCKVLPVSHRVTR-SDEVFDLAQALRDGVLLCQLLHNLNPQSIN  55
Hs_VAV2      ----MEQWRQCGRWLIDCKVLPPNHRVVWPSAVVFDLAQALRDGVLLCQLLHNLSPGSID  56
Pm_VAVL-1    MEEESRLWRQCAAWLVACRVLPPSHRAVQDDSQVFELAQVLRDGVLLCQLLNNVEPGSLP  60
Hs_VAV       ----MELWRQCTHWLIQCRVLPPSHRVTWDGAQVCELAQALRDGVLLCQLLNNLLPHAIN  56
Hs_VAV3      ----MEPWKQCAQWLIHCKVLPTNHRVTWDSAQVFDLAQTLRDGVLLCQLLNNLRAHSIN  56
                  . *:**  **: *:*** .**..  .  * :***.***********:*:   ::

Pm_VAVL-2    LKEINLRPQMSQFLCLKNIRTFINCCHEQYGIRKNDLFDAFDLFDVRDFGKVISALSRLS  115
Hs_VAV2      LKDINFRPQMSQFLCLKNIRTFLKVCHDKFGLRNSELFDPFDLFDVRDFGKVISAVSRLS  116
Pm_VAVL-1    LKEINLRPQMSQFLCLRNIRMFINTCVNRFGMRHAELFDPFDLFEVRDFAKVINALSKLS  120
Hs_VAV       LREVNLRPQMSQFLCLKNIRTFLSTCCEKFGLKRSELFEAFDLFDVQDFGKVIYTLSALS  116
Hs_VAV3      LKEINLRPQMSQFLCLKNIRTFLTACCETFGMRKSELFEAFDLFDVRDFGKVIETLSRLS  116
             *:::*:**********:*** *:. * : :*::. :**: ****:*:**.*** ::* **

Pm_VAVL-2    QHPTCQSKNIRPFPNEETTDYNEDIYRSLEEMADEREIENEEELYDCVPCD-VEGDEIYE  174
Hs_VAV2      LHSIAQNKGIRPFPSEETTENDDDVYRSLEELADEHDL--GEDIYDCVPCE-DGGDDIYE  173
Pm_VAVL-1    YSTVVQKKGIGGFPSQ-DLEDDEDIYHSLEEMADEYDLDEEDDIYDLPGD--EECDELYE  177
Hs_VAV       WTPIAQNRGIMPFPTEEESVGDEDIYSGLSDQIDDTV-EEDEDLYDCVENEEAEGDEIYE  175
Hs_VAV3      RTPIALATGIRPFPTE-ESINDEDIYKGLPDLIDETLVEDEEDLYDCVYGE-DEGGEVYE  174
                     .*  **.:     ::*:* .* :  *:      :::**         .::**

Pm_VAVL-2    DIMKVEAHPPSLRPANSFTSLCPTLQKRLVLDYIGSLKQDKGGMTEDDKRNCCAKEIKET  234
Hs_VAV2      DIIKVEVQQPMIRY------------------------MQKMGMTEDDKRNCCLLEIQET  209
Pm_VAVL-1    DIMKSEVMRPIL---------------------------PPGQMRDEDRRNCCLNEISET  210
Hs_VAV       DLMRSEPV---S---------------------------MPPKMTEYDKRCCCLREIQQT  205
Hs_VAV3      DLMKAEEA---H----------------------------QPKCPENDIRSCCLAEIKQT  203
             *::: *                                       : * * **  **.:*

Pm_VAVL-2    EEKYAATLESIEKNYMGPLRLTLTQLEMETIFMNIEELHRVHRAFVAEIRQSYSLSGGRK  294
Hs_VAV2      EAKYYRTLEDIEKNYMSPLRLVLSPADMAAVFINLEDLIKVHHSFLRAIDVSVM-VGGST  268
Pm_VAVL-1    ERRYTDTLETIEKHFMQPLKRLLTSKDIDAIFSNMEELLRLHRSFCTEIQHNILQRGGQN  270
Hs_VAV       EEKYTDTLGSIQQHFLKPLQRFLKPQDIEIIFINIEDLLRVHTHFLKEMKEALGTPGAAN  265
Hs_VAV3      EEKYTETLESIEKYFMAPLKRFLTAAEFDSVFINIPELVKLHRNLMQEIHDSIVNKNDQN  263
             * :*  **  *:: :: **:  *.  ::  :* *: :* ::*  :   :       .  .

Pm_VAVL-2    FHELFLTFKPRLLIYGRYCSQLEGAHTCINRLLQTREDFKNKLDECTTKENGGKFSLRDL  354
Hs_VAV2      LAKVFLDFKERLLIYGEYCSHMEHAQNTLNQLLASREDFRQKVEECTLKVQDGKFKLQDL  328
Pm_VAVL-1    LHQIFINYKEKFVLYGLYCSKMTDASAYIDTLT-AREEYRQKIEECTHRANQGRHSLRDL  329
Hs_VAV       LYQVFIKYKERFLVYGRYCSQVESASKHLDRVAAAREDVQMKLEECSQRANNGRFTLRDL  325
Hs_VAV3      LYQVFINYKERLVIYGQYCSGVESAISSLDYISKTKEDVKLKLEECSKRANNGKFTLRDL  323
             : ::*: :* ::::** *** :  *   :: :  ::*: : *::**: : : *:..*:**

Pm_VAVL-2    LVVPMQRVLKYHLLLKELHKHTTDQTEKTQVKRALDAMEDLAMYLNEVKRDNETLKQIVE  414
Hs_VAV2      LVVPMQRVLKYHLLLKELLSHSAERPERQQLKEALEAMQDLAMYINEVKRDKETLRKISE  388
Pm_VAVL-1    LVFPMQRVLKYPLLLKELLTFTTNATERENLKRALDAMKDVGQYVNEVKRDMETLKTITK  389
Hs_VAV       LMVPMQRVLKYHLLLQELVKHTQEAMEKENLRLALDAMRDLAQCVNEVKRDNETLRQITN  385
Hs_VAV3      LVVPMQRVLKYHLLLQELVKHTTDPTEKANLKLALDAMKDLAQYVNEVKRDNETLREIKQ  383
             *:.******** ***:** ..: :  *: ::: **:**.*:.  :****** ***: * :

Pm_VAVL-2    IQRSFDSSLKVDTLLDYGKLKMDGDLKVLQV--GRAKQERYVFLFDKAALMCKRKGDNFE  472
Hs_VAV2      FQSSIENL--QVKLEEFGRPKIDGELKVRSI-VNHTKQDRYLFLFDKVVIVCKRKGYSYE  445
Pm_VAVL-1    MQNSIENL--NQALSMYGRPKIDDELKVLSVTERRSKQDRNIFLFDLAVIICKRRGDTFE  447
Hs_VAV       FQLSIENL--DQSLAHYGRPKIDGELKITSV-ERRSKMDRYAFLLDKALLICKRRGDSYD  442
Hs_VAV3      FQLSIENL--NQPVLLFGRPQGDGEIRITTL-DKHTKQERHIFLFDLAVIVCKRKGDNYE  440
             :* *::.      :  :*: : *.::::  :   ::* :*  **:* . ::***:* .::
```

```
LKHSLELASYKITNDPTSNKDSRKRQSKVWSHSFYLTPLMAGEGYQFFCKTEELKRKWTK  532
LKEIIELLFHKMTDDPMNNKDVKKSHGKMWSYGFYLIHLQGKQGFQFFCKTEDMKRKWME  505
MKEILDLKEYKVTDDPTPNKDN-----KKWSFGFFLAHLHGQNGFQFHCKTVEQKKKWME  502
LKDFVNLHSFQVRDDSSGDRDN-----KKWSHMFLLIEDQGAQGYELFFKTRELKKKWME  497
MKEIIDLQQYKIANNPTTDKEN-----KKWSYGFYLIHTQGQNGLEFYCKTKDLKKKWLE  495
:*. ::*  .:: ::   :::      * **. * *    . :* ::. ** : *:** :

NFEMALSNLRPG---GYQHEFQMHTFERATECHVCHMLLKGLFYQGYQCQKCGAEAHKEC  589
QFEMAMSNIKPDKANANHHSFQMYTFDKTTNCKACKMFLRGTFYQGYMCTKCGVGAHKEC  565
QFEMAQSNIKPEKWNGQNHEFEMHTFDRCTECRSCHMLLRGVFFQGYHCMRCGASAHKEC  562
QFEMAISNIYPENATANGHDFQMFSFEETTSCKACQMLLRGTFYQGYRCHRCRASAHKEC  557
QFEMALSNIRPDYADSNFHDFKMHTFTRVTSCKVCQMLLRGTFYQGYLCFKCGARAHKEC  555
:**** **: *    .  *.*:*.:* . *.*: *:*:*:* *:*** * :* . *****

LDKIMQCQRPLPPSPG------------------QIPSGLPHVQAAQAYQGAPLPPLKLQ  631
LEVIPPCKFTSPADLD-----A------------SGAGPGPKMVAMQNYHGNPAPPGK--  606
LGNMDACRQPRLTDSPLNTMDKNFNGPRSAAASPTPDLGLPKMSAISGYFGIPSPPAAYL  622
LGRVPPCGRHGQDFPGTMKKDK-LH--RRAQDKKRNELGLPKMEVFQEYYGLPPPPGAIG  614
LGRVDNCGRVNSGEQGTLKLPE-KRTNGLRRTPKQVDPGLPKMQVIRNYSGTPPPALHEG  614
*  :  *                                 *:: .   * * * *

PTLMLSCGEMVELTRAEPESAWWEGRSLMSHQVGFFPRDFVKPVTKLGLQPVQGTVKMVN  691
PVLTFQTGDVLELLRGDPESPWWEGRLVQTRKSGYFPSSSVKPCPVDGRPPISRP-----  661
PALTFEKKEIIELMRGDPKCNWWQGRSVVSGKVGYFPCTFVEPVRPKKVEN---------  673
PFLRLNPGDIVELTKAEAEQNWWEGRNTSTNEIGWFPCNRVKPYVH-G-PP---------  663
PPLQLQAGDTVELLKGDAHSLFWQGRNLASGEVGFFPSDAVKPCPC-VPKP---------  664
* * :.  : :** :.: .  :*:**   : : *:**   *:*

RPTEPSKSEFHYFAWFVGTMDREQANQQLRKRSNGTYLIRERPDGPGEYAISICFNNEVK  751
---PSREIDYTAYPWFAGNMERQQTDNLLKSHASGTYLIRERPAEAERFAISIKFNDEVK  718
-------HDYGGYPWFAEVLERSAAGDILMSCPHGTYLVRGRVRDQREYAISIRHNDEVK  726
-------QDLSVHLWYAGPMERAGAESILANRSDGTFLVRQRVKDAAEFAISIKYNVEVK  716
-------VDYSCQPWYAGAMERLQAETELINRVNSTYLVRHRTKESGEYAISIKYNNEAK  717
        :     *:.  ::*  :   * .   .*:*:* *     .:**** .* *.*

HIKIIIKDGWHHITEHRRFRGLVELIEYYQSHSLKEGFRALDTTLQHPFNEREPSRAVTR  811
HIKVVEKDNWIHITEAKKFDSLLELVEYYQCHSLKESFKQLDTTLKYPYKSRERSASRAS  778
HIKIVAKEGKFHITETKRFKSLVQLVEYYQVHSLKEGFSALDTNLKYPYKGSMQSVLPLR  786
HIKIMTAEGLYRITEKKAFRGLTELVEFYQQNSLKDCFKSLDTTLQFPFKEPEKRTISRP  776
HIKILTRDGFFHIAENRKFKSLMELVEYYKHHSLKEGFRTLDTTLQFPYKEPEHSAGQRG  777
***::  :.  :*:* : * .* :*:*:*: :***: *  ***.*:.*::

GNSANSAGHVSASFSLLNSQNFSFVPP-SAAPFWSVFSPRMLGTAVARYSFSARDMRELS  870
SRS--PASCASYNFSFLSPQGLSFASQGPSAPFWSVFTPRVIGTAVARYNFAARDMRELS  836
RM------------------------------RGPADKPQPIGVGIARYDYVARDRAELS  816
----------------------------------AVGSTKYFGTAKARYDFCARDRSELS  802
NRA-----------------------------GNSLLSPKVLGIAIARYDFCARDMRELS  808
                                     . : :* . ***.: ***  ***

LSQGDVVKIYSKSGANQGWWRGEVDGRVGWFPSTYVEEEVV---  911
LREGDVVRIYSRIGGDQGWWKGETNGRIGWFPSTYVEEEGIQ--  878
FREGDVVKIYSK-G-VNGWWKGESCGRFGLFPFSYVEEEML---  855
LKEGDIIKILNKKG-QQGWWRGEIYGRVGWFPANYVEEDYSEYC  845
LLKGDVVKIYTKMS-ANGWWRGEVNGRVGWFPSTYVEEDE----  847
: :**:::* .: .  :***:**  **.* ** .****:
```

Red = Calponin homology (CH) domain

Blue = DBL homology (DH) domain

Green = Pleckstrin homology (PH) domain

Purple = SH3 domain 1

Orange = SH2 domain

Brown = SH3 domain 2

Yellow = Acidic region Tyrosine phosphorylation sites

Teal = Proline rich region

### Supplemental Figure 32

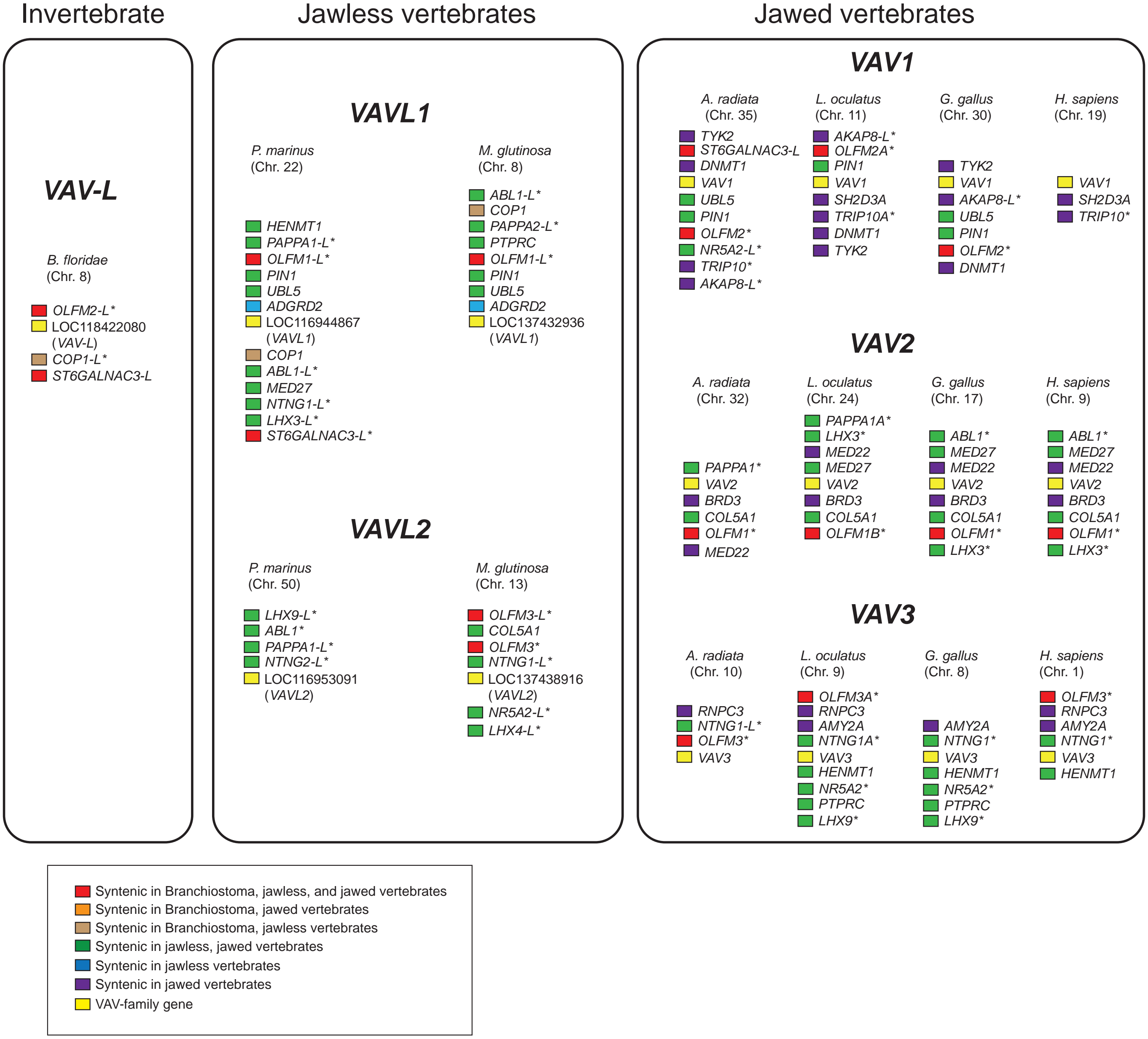

### Supplemental Figure 33

**A** **Sea lamprey GRB2 like-1 (GRB2L-1)**
**Gene accession number: LOC116956114**
**Protein accession number: XP_032833461.1**

MEAQAKYDFTATADDELSFKRGDVLKVINEDCDQNWYKAELNGKDGFIPKNYIEMKPHPWFHGRISRAKA
EELLASQRNDGAFLVRESESSPGDFSLSVKFGNDVQHFKVLRDGAGKYFLWVVKFNSLNELVDYHRSTSI
SRTQHILLRDMEQPQTEASFVQALFDFEPQEEGELEFKRGDFIQVVDNSDPNWWKGKCHGALGMFPRNYV
TPVSRH

**B** **Sea lamprey GRB2 like-2 (GRB2L-2)**
**Gene accession number: LOC116951561**
**Protein accession number: XP_032826167.1**

MEAVAKYDFNATAEDELSFKRGDVLKVLNEDCDQNWYKAELNGRDGFIPKNYIDMKPHPWFTGKIPRVKA
EEMLNRQKFDGAFLVRESESAPGDFSLSVKFGNDVQHFKVLRDGAGKYFLWVVKFNSLNELVEYHRSTSV
SRTQQIFLRDMEQLPQAATRVQALFDFEPQEDGELGFRRGDFITVVDSSDPNWWKGSCHGRAGMFPRNYV
TLAK

**C**

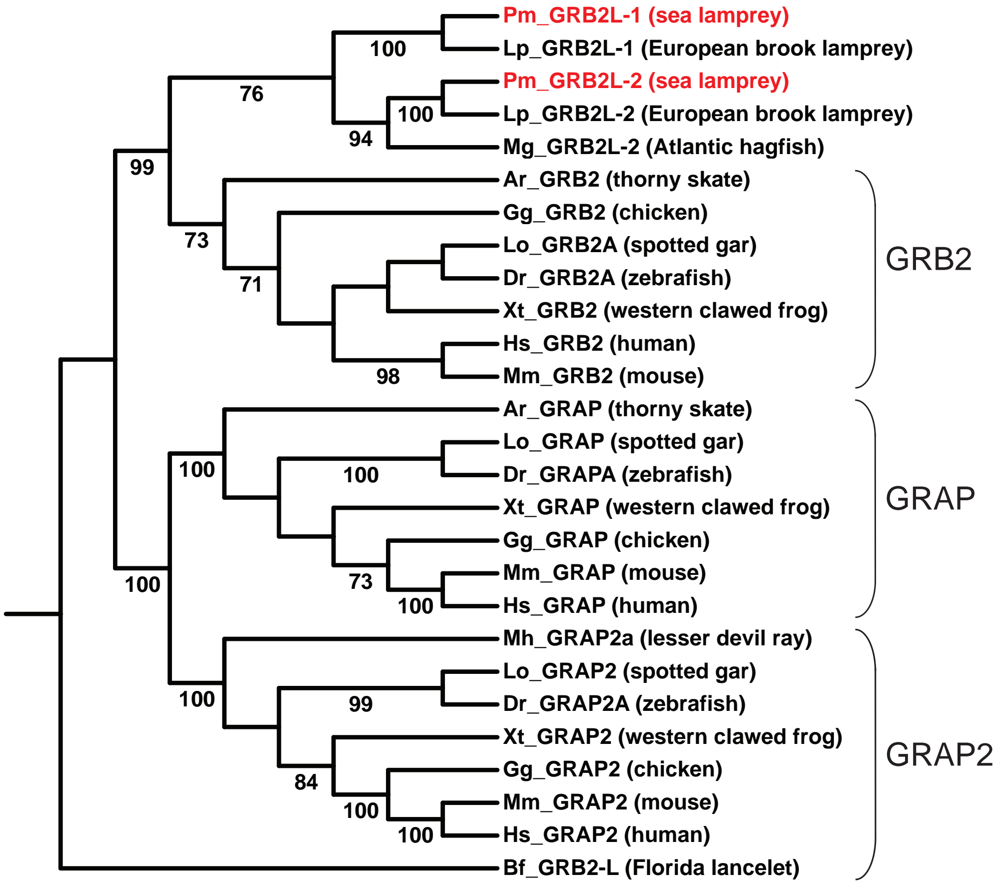

### Supplemental Figure 34

```
Hs_GRAP2      MEAVAKFDFTASGEDELSFHTGDVLKILSN--QEEWFKAELGSQEGYVPKNFIDIQFPKW    58
Hs_GRAP       MESVALYSFQATESDELAFNKGDTLKILNMEDDQNWYKAELRGVEGFIPKNYIRVKPHPW    60
Pm_GRB2L-1    MEAQAKYDFTATADDELSFKRGDVLKVINEDCDQNWYKAELNGKDGFIPKNYIEMKPHPW    60
Hs_GRB2       MEAIAKYDFKATADDELSFKRGDILKVLNEECDQNWYKAELNGKDGFIPKNYIEMKPHPW    60
Pm_GRB2L-2    MEAVAKYDFNATAEDELSFKRGDVLKVLNEDCDQNWYKAELNGRDGFIPKNYIDMKPHPW    60
              **: * :.* *: .***:*: ** **::.   :::*:**** . :*::***:* ::   *

Hs_GRAP2      FHEGLSRHQAENLLMG-KEVGFFIIRASQSSPGDFSISVRHEDDVQHFKVMRDNKGNYFL    117
Hs_GRAP       YSGRISRQLAEEILMKRNHLGAFLIRESESSPGEFSVSVNYGDQVQHFKVLREASGKYFL    120
Pm_GRB2L-1    FHGRISRAKAEELLASQRNDGAFLVRESESSPGDFSLSVKFGNDVQHFKVLRDGAGKYFL    120
Hs_GRB2       FFGKIPRAKAEEMLSKQRHDGAFLIRESESAPGDFSLSVKFGNDVQHFKVLRDGAGKYFL    120
Pm_GRB2L-2    FTGKIPRVKAEEMLNRQKFDGAFLVRESESAPGDFSLSVKFGNDVQHFKVLRDGAGKYFL    120
              :   : *  **::*   .  * *::* *:*:**:**:**.. ::******:*:  *:***

Hs_GRAP2      WTEKFPSLNKLVDYYRTNSISRQKQIFLRDRTREDQGHRGNSLDRRSQGGPHLSGAVGEE    177
Hs_GRAP       WEEKFNSLNELVDFYRTTTIAKKRQIFLRDEEPLLK------------------------    156
Pm_GRB2L-1    WVVKFNSLNELVDYHRSTSISRTQHILLRDMEQPQT------------------------    156
Hs_GRB2       WVVKFNSLNELVDYHRSTSVSRNQQIFLRDIEQVPQ------------------------    156
Pm_GRB2L-2    WVVKFNSLNELVEYHRSTSVSRTQQIFLRDMEQLPQ------------------------    156
              *  ** ***:**:::*:.:::: ::*:***

Hs_GRAP2      IRPSMNRKLSDHPPTLPLQQHQHQPQPPQYAPAPQQLQQPPQQRYLQHHHFHQERRGGSL    237
Hs_GRAP       ------------------------------------------------------------    156
Pm_GRB2L-1    ------------------------------------------------------------    156
Hs_GRB2       ------------------------------------------------------------    156
Pm_GRB2L-2    ------------------------------------------------------------    156


Hs_GRAP2      DINDGHCGTGLGSEMNAALMHRRHTDPVQLQAAGRVRWARALYDFEALEDDELGFHSGEV    297
Hs_GRAP       --------------------------------SPGACFAQAQFDFSAQDPSQLSFRRGDI    184
Pm_GRB2L-1    ----------------------------------EASFVQALFDFEPQEEGELEFKRGDF    182
Hs_GRB2       ----------------------------------QPTYVQALFDFDPQEDGELGFRRGDF    182
Pm_GRB2L-2    ----------------------------------AATRVQALFDFEPQEDGELGFRRGDF    182
                                                    .:* :**.  : .:* *: *:.

Hs_GRAP2      VEVLDSSNPSWWTGRLHNKLGLFPANYVAPMTR--     330
Hs_GRAP       IEVLERPDPHWWRGRSCGRVGFFPRSYVQPVHL--     217
Pm_GRB2L-1    IQVVDNSDPNWWKGKCHGALGMFPRNYVTPVSRH-     216
Hs_GRB2       IHVMDNSDPNWWKGACHGQTGMFPRNYVTPVNRNV     217
Pm_GRB2L-2    ITVVDSSDPNWWKGSCHGRAGMFPRNYVTLAK---     214
              : *::  :* ** *   .  *:** .**
```

Red = N-terminal SH3 domain

Blue = SH2 domain

Green = C-terminal SH3 domain

### Supplemental Figure 35

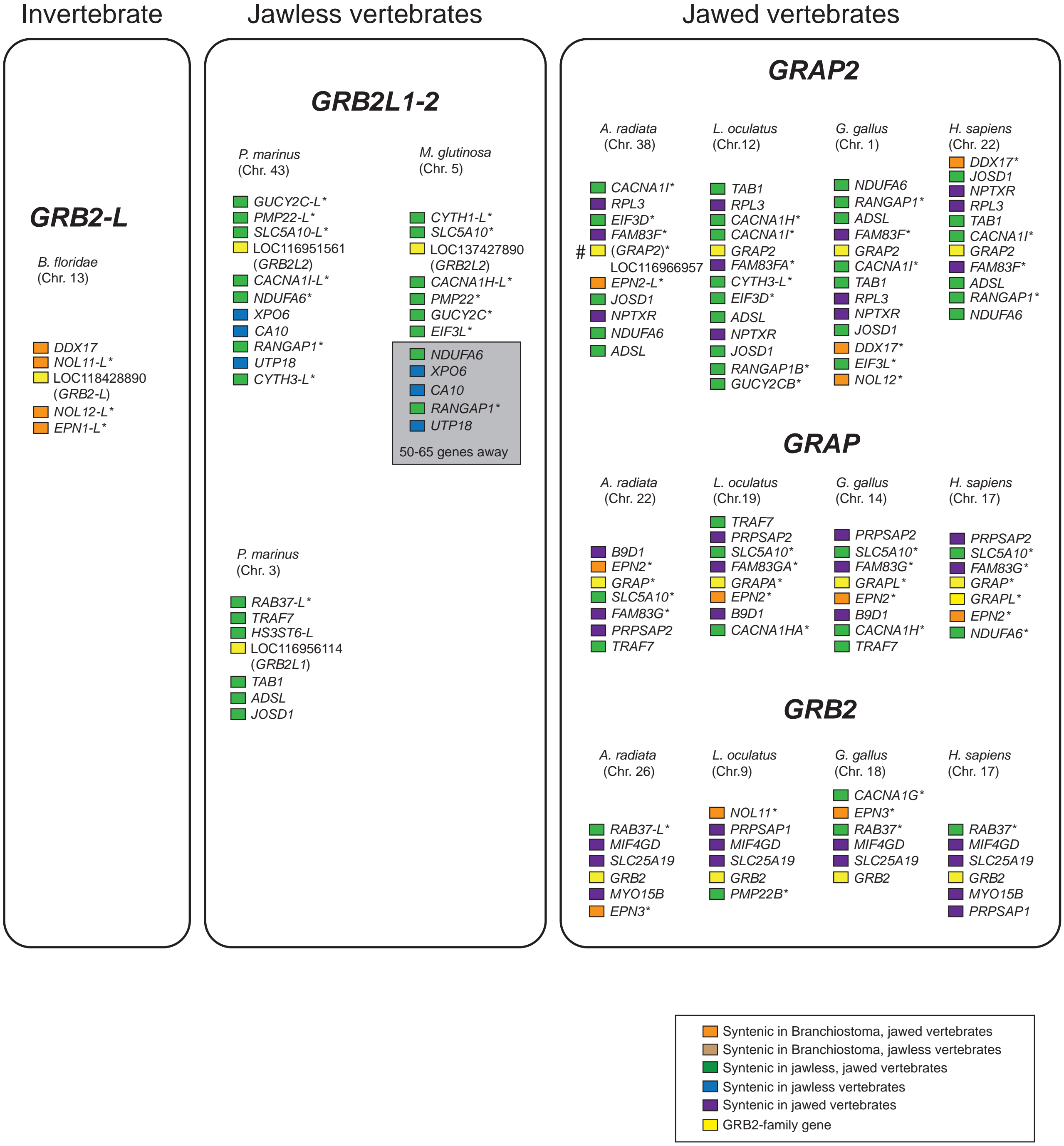



### annotated as “*Periaxin*” in NCBI

### Supplemental Figure 36

**A**

**Sea lamprey 1-phosphatidylinositol 4,5-bisphosphate phosphodiesterase gamma-like 1 (PLCGL-1)**
**Gene accession number: LOC116945727**
**Protein accession number: XP_032816121.2**

```
MWRSPKQQGANSMLSHLQLGSVLTLFRRSARPEKRTLQVDMRSRQVVWSRTVERVEGKVDIREIKEIRNGKQSRDFERFGDDIDDS
LCLVIFYGSEFRLKTLSLASQQGGSVDRKEVNKWMNGLKFLMEDCAKAPTSIQTEWWLQKQFIPLQKPSTKCITEKELKMILSQLN
YKATNPKMLKDRIRAVETREGMISFEKFSQFYVNLLFDEQKSIFPQVTDHSDQPTVSFVLRDTITILDFQRFLLFDQKEAWASDLQ
RVRNFMNKVLPDPKRSQDGAYFKPHEFLDFLFSWENSVWDQQLEQLHPEDLNNPLSHYFISSSHNTYLTGDQISSESSTEAYARCL
RMGCRCIELDCWDGPDNMPIIYHGHTLTTKIRFSDVVFTIKQHAFTTSEFPLILSIEQHCSLAQQQVMADIFRKVFGDMLLTRPLE
THGDELPSPNQLMGKIIIKHKTIDHQLSEDYSSSEYDISDSLKNGIMYLEDPLYKEWNPHFFVLTSNCLYYSEETSLNASKDEEQE
EQAKDEGSGHEELHFSEPWFHGRMAGGRKEAERLLKKFCAESAEQDGAFLVRESERFRGEFSISFWYAGRVQHCRIHSQRDVNGDV
VSYSLLEHLPFDSLYNLVAYYRQVPLRWKELEMQLSEPVPQPNGHEKKDWYHSGMSRGEAEFMLMRVPHDGAFLVRKRSEPGSFAI
TFRSEGKIKHCRVQQEGRLFLLGSSAEFESLVELVSYYEKQPLYRKTRLRYPINEETLQKLGTEMADFNSLYRSDSLYVTANNTTK
PAGIMVKTLYDYQTERSDELSFLRNAIIRNVDKQDESWWKGDYGGKKQLWFPSNYVEEVANPLAQQEETDGSNPLGSLQKGTIDIP
TTHITIHQQGKGSQRCVFTIEAKVMQPVVRPLDVAVTSQEELFSWVTKIRETANHAGIRMHTCMEESRRRNVALQMSELVVYCRPV
PFDKEKSSCRDMSSLNESKAEKVSAGARAREFLAHNARYLSRIYPKGQRIDSSNYDPVPMWLCGTQMVALNFQTPDKPMQLNQAFF
CMNGRSGYLLKPKCMFDPGFNPRDSSTLRPEQGISIQLILYGARRLPRSSRSISNPFVEVEICGAEFDSNKFKTEVVPDNGLSPTW
AVRSIIFDVLFPELTFLRFVVYEEDIFSDSNFLAQATFPVRGLKTGFRSVPLKNGYNEDIELASLLIHINISSLKEEDNGELYSSI
QQLRARTNQLSHEVDLGESSMERAGGRPPADYEQGLQELYATQSRLMELTATRNQRLRAKEQKKKTQQKDVDSYAPH
```

**B**

**Sea lamprey 1-phosphatidylinositol 4,5-bisphosphate phosphodiesterase gamma-like 2 (PLCGL-2)**
**Gene accession number: LOC116957023**
**Protein accession number: XP_075911249.1**

```
MSMPGYAPRGYGSPSSATAPSAAFGAASAGGPAGGPAGGASGAAAAAQGDEGRRRSAAGPAVGVGGGGGGSPGMLPTMDMSRMMRAL
ELGTVMAVFYPRRARSERRTLQVVLETRQIVWSRVSDRVEGTIDIREIREVREGRQSRDFDRVVEDVDSSLCLVILYGSEFRLRTLS
VAALTREDVKIWLMGLQWFVADTQKSATPLQIERWLRKQFYSLDRNRGNTVGMKELKVFLPNVNFKVPSMRYLRDKFVEVEPGPTEM
SFEQFALFYKNLMFDCQRVILQHLLEQGLSVSFRNRIPLDEFQKFLIWDQKESWANDASKVRRFMEQYLNDPMREIEEPYFALEEFV
TYLFSRENSIWDANQECLCPEEMNKPLNHYWIASSHNTYLTGDQFSSESSTEAYARCLRLGCRCIELDCWDGPEDTPIIYHGHTLTS
KIRFLDVIYTIRDHAFLTSQYPVILSIEDHCTIPQQRKMAQLFRQVFGEALLTKAVEGPADELPSPSQLRNKIVIKHKTIESQVLEE
SVGSETDLSNSLKNGILFLQDPVDHEWNPHYFVLTNARIFYSEETAVTRPADDDEGEEAPGEELGRGELHYSEKWFHGKLAGGRGMA
ESLLQDVCGGGGSAVAGGSAVAGGGGCDGGRDGTFLVRESETFVGDYTLSFWRSGRVQHCRIHSRQESVPVRYYLTENLMFDSLYSL
IMHYRDVPLRCNEFEMRLTEPVPQPNAHENKEWYHASLSRGEAEHMLMRVPRDGAFLVRKRSETNSYAITFRAEGKIKHCRIQREGR
LFMLGSSAEFESLLELVCYYERRPLYRKMRLRYPVNEDTLHKLGTDDPDYNALYGIGNSHLYVEPNQMPPSKVASSKCSVKALYDYR
AHRDDELSFVKNSVIYNVDKQDGGWWCGDHGGKKRHWFPANYVEEMSIPQPQEAEGVDSSPLGSLQKGTIDLKSCTVAALTQGKGGQ
RWVFALMSGGSTASLDVAAPDEKELSDWMTKIVQAKQVAGTRSSKRTEEEKRKRVASEISELVIYCRPVPFEGPKLSCREMSSLPET
KAEKYCRRGAARPLVEHNRRQLSRVYPKGQRIDSSNYDPLALWACGTQMVALNYQTPDKPMQLNQALFTLNGTSGYVLQPESMLRGD
FVDPFCNSALPTNDTVSLQIMIFGARHLPKNGRSIACPFVEVEVCGADYDCNKYKTEVVPDNGLNPVWSVKSPGLVFDIQSPRLAFL
RFVVYEEDMFSDPNFLAQATFPVRGLKSGFRSVPLKSSYSEDLELASLLVHISITNVKEADDEEMYSSIQQLRGRTTELQSQVILYE
SRRGDAASATRYEQRLHELQDAQEQLMELTATRSERLREREQARKHQQRGPSKY
```

### Supplemental Figure 37

```
Hs_PLCG2      ------------------------------------------------------------      0
Hs_PLCG1      --------------------------------------------------------MAGA      4
Pm_PLCGL-1    ------------------------------------------------------------      0
Pm_PLCGL-2    MSMPGYAPRGYGSPSSATAPSAAFGAASAGGPAGGPAGGASGAAAAAQGDEGRRRSAAGP      60


Hs_PLCG2      -----MSTTVNVDSLAEYEKSQIKRALELGTVMTVFSFR-KSTPERRTVQVIMETRQVAW      54
Hs_PLCG1      A--SPCANGCGPGAPSDAEVLHLCRSLEVGTVMTLFYSKKSQRPERKTFQVKLETRQITW      62
Pm_PLCGL-1    -MWR------S---PKQQGANSMLSHLQLGSVLTL-FRR-SARPEKRTLQVDMRSRQVVW      48
Pm_PLCGL-2    AVGVGGGGGGSPGMLPTMDMSRMMRALELGTVMAVFYPR-RARSERRTLQVVLETRQIVW      119
                        .           :   *::*:*:::   :     *::*.** :.:**:.*

Hs_PLCG2      SKTADKIEGFLDIMEIKEIRPGKNSKDFERAK---AVRQKEDCCFTILYGTQFVLSTLSL      111
Hs_PLCG1      SRGADKIEGAIDIREIKEIRPGKTSRDFDRYQEDPAFRPDQSHCFVILYGMEFRLKTLSL      122
Pm_PLCGL-1    SRTVERVEGKVDIREIKEIRNGKQSRDFERFGDDI----DDSLCLVIFYGSEFRLKTLSL      104
Pm_PLCGL-2    SRVSDRVEGTIDIREIREVREGRQSRDFDRVVEDV----DSSLCLVILYGSEFRLRTLSV      175
              *:  :::** :** **:*:* *: *:**:*         ... *:.*:** :* * ***:

Hs_PLCG2      AA-----DSKEDAVNWLSGLKILHQEAMNASTPTIIESWLRKQIYSVDQTRRNSISLREL      166
Hs_PLCG1      QA-----TSEDEVNMWIKGLTWLMEDTLQAPTPLQIERWLRKQFYSVDRNREDRISAKDL      177
Pm_PLCGL-1    ASQQGGSVDRKEVNKWMNGLKFLMEDCAKAPTSIQTEWWLQKQFIPLQKPSTKCITEKEL      164
Pm_PLCGL-2    AA-----LTREDVKIWLMGLQWFVADTQKSATPLQIERWLRKQFYSLDRNRGNTVGMKEL      230
               :       ..:.  *: **  :  :  :: *    * **:**:  :::   . :  ::*

Hs_PLCG2      KTILPLINFKVSSAKFLKDKFVEIGAHKDELSFEQFHLFYKKLMFEQQKSILDEFKKDSS      226
Hs_PLCG1      KNMLSQVNYRVPNMRFLRERLTDLEQRSGDITYGQFAQLYRSLMYSAQKTMDLPFLEAST      237
Pm_PLCGL-1    KMILSQLNYKATNPKMLKDRIRAVETREGMISFEKFSQFYVNLLFDEQKSIFPQVTDHSD      224
Pm_PLCGL-2    KVFLPNVNFKVPSMRYLRDKFVEVEPGPTEMSFEQFALFYKNLMFDCQRVILQHLLE---      287
              * :*  :*::. . : *::::  :      ::: :*  :* .*::. *: :   . .

Hs_PLCG2      VFILGNTDRPDASAVYLHDFQRFLIHEQQEHWAQDLNKVRERMTKFIDDTMRETAEPFLF      286
Hs_PLCG1      LR---AGERPELCRVSLPEFQQFLLDYQGELWAVDRLQVQEFMLSFLRDPLREIEEPYFF      294
Pm_PLCGL-1    QP---TVSFVLRDTITILDFQRFLLFDQKEAWASDLQRVRNFMNKVLPDPKRSQDGAYFK      281
Pm_PLCGL-2    -Q---GLSVSFRNRIPLDEFQKFLIWDQKESWANDASKVRRFMEQYLNDPMREIEEPYFA      343
                     .      : : :**:**:  * * ** *  :*:. * . : *  *.    ::

Hs_PLCG2      VDEFLTYLFSRENSIWDEKYDAVDMQDMNNPLSHYWISSSHNTYLTGDQLRSESSPEAYI      346
Hs_PLCG1      LDEFVTFLFSKENSVWNSQLDAVCPDTMNNPLSHYWISSSHNTYLTGDQFSSESSLEAYA      354
Pm_PLCGL-1    PHEFLDFLFSWENSVWDQQLEQLHPEDLNNPLSHYFISSSHNTYLTGDQISSESSTEAYA      341
Pm_PLCGL-2    LEEFVTYLFSRENSIWDANQECLCPEEMNKPLNHYWIASSHNTYLTGDQFSSESSTEAYA      403
               .**: :*** ***:*: : : :  : :*:**.**:*:***********: **** ***

Hs_PLCG2      RCLRMGCRCIELDCWDGPDGKPVIYHGWTRTTKIKFDDVVQAIKDHAFVTSSFPVILSIE      406
Hs_PLCG1      RCLRMGCRCIELDCWDGPDGMPVIYHGHTLTTKIKFSDVLHTIKEHAFVASEYPVILSIE      414
Pm_PLCGL-1    RCLRMGCRCIELDCWDGPDNMPIIYHGHTLTTKIRFSDVVFTIKQHAFTTSEFPLILSIE      401
Pm_PLCGL-2    RCLRLGCRCIELDCWDGPEDTPIIYHGHTLTSKIRFLDVIYTIRDHAFLTSQYPVILSIE      463
              ****:*************:. *:**** * *:**:* **: :*::*** :*.:*:*****

Hs_PLCG2      EHCSVEQQRHMAKAFKEVFGDLLLTKPTEASADQLPSPSQLREKIIIKHKKLGPRGDVDV      466
Hs_PLCG1      DHCSIAQQRNMAQYFKKVLGDTLLTKPVEISADGLPSPNQLKRKILIKHKKLAEGSAYEE      474
Pm_PLCGL-1    QHCSLAQQQVMADIFRKVFGDMLLTRPLETHGDELPSPNQLMGKIIIKHKTIDHQL----      457
Pm_PLCGL-2    DHCTIPQQRKMAQLFRQVFGEALLTKAVEGPADELPSPSQLRNKIVIKHKTIESQV----      519
              :**:: **: **. *::*:*: ***:  *  .* ****.**  **:****.:

Hs_PLCG2      ------NMEDKKDEHKQQGELYMWDSIDQKWTRHYCAIADAKLSFSDDIEQTM-------      513
Hs_PLCG1      VPTSMMYSENDISNSIKNGILYLEDPVNHEWYPHYFVLTSSKIYYSEETSSDQGNE---D      531
Pm_PLCGL-1    -SEDYSSSEYDISDSLKNGIMYLEDPLYKEWNPHFFVLTSNCLYYSEETSLNASKDEEQE      516
Pm_PLCGL-2    -LEESVGSETDLSNSLKNGILFLQDPVDHEWNPHYFVLTNARIFYSEETAVTRPADDDEG      578
                      * . .:  ::* ::: * : ::*  *: .::.  : :*::

Hs_PLCG2      EEEVPQDIPPTELHFGEKWFHKKVEK----RTSAEKLLQEYCMET---------------      554
Hs_PLCG1      EEEPKEVSSSTELHSNEKWFHGKLGAGRDGRHIAERLLTEYCIET---------------      576
Pm_PLCGL-1    EQAKDEGSGHEELHFSEPWFHGRMAGG---RKEAERLLKKFCAES---------------      558
Pm_PLCGL-2    EEAPGEELGRGELHYSEKWFHGKLAGG---RGMAESLLQDVCGGGGSAVAGGSAVAGGGG      635
              *:   :     *** .* *** ::      *  ** ** . *

Hs_PLCG2      --GGKDGTFLVRESETFPNDYTLSFWRSGRVQHCRIRSTME--GGTLKYYLTDNLTFSSI      610
Hs_PLCG1      --GAPDGSFLVRESETFVGDYTLSFWRNGKVQHCRIHSRQDA--GTPKFFLTDNLVFDSL      632
Pm_PLCGL-1    --AEQDGAFLVRESERFRGEFSISFWYAGRVQHCRIHSQRDVNGDVVSYSLLEHLPFDSL      616
Pm_PLCGL-2    CDGGRDGTFLVRESETFVGDYTLSFWRSGRVQHCRIHSRQES--VPVRYYLTENLMFDSL      693
                .  **:******* * .::::***  *:******:*  :       : * ::* *.*:
```

```
YALIQHYRETHLRCAEFELRLTDPVPNPNPHESKPWYYDSLSRGEAEDMLMRIPRDGAFL  670
YDLITHYQQVPLRCNEFEMRLSEPVPQTNAHESKEWYHASLTRAQAEHMLMRVPRDGAFL  692
YNLVAYYRQVPLRWKELEMQLSEPVPQPNGHEKKDWYHSGMSRGEAEFMLMRVPHDGAFL  676
YSLIMHYRDVPLRCNEFEMRLTEPVPQPNAHENKEWYHASLSRGEAEHMLMRVPRDGAFL  753
* *: :*::. **  *:*::*::***: * **.* **: .::*.:** ****:*:*****

IRKREGSDSYAITFRARGKVKHCRINRDGRHFVLGTSAYFESLVELVSYYEKHSLYRKMR  730
VRKRNEPNSYAISFRAEGKIKHCRVQQEGQTVMLGN-SEFDSLVDLISYYEKHPLYRKMK  751
VRKRSEPGSFAITFRSEGKIKHCRVQQEGRLFLLGSSAEFESLVELVSYYEKQPLYRKTR  736
VRKRSETNSYAITFRAEGKIKHCRIQREGRLFMLGSSAEFESLLELVCYYERRPLYRKMR  813
:***.  .*:**:**:.**:****::::*: .:**. : *:**::*:.***:: **** :

LRYPVTPELLERYNM-ERDINSLYDVSR--MYVDPSEINPSM---PQRTVKALYDYKAKR  784
LRYPINEEALEKIGTAEPDYGALYEGRNPGFYVEANPMPT-----FKCAVKALFDYKAQR  806
LRYPINEETLQKLGTEMADFNSLYRSDS--LYVTANNT----TKPAGIMVKTLYDYQTER  790
LRYPVNEDTLHKLGTDDPDYNALYGIGNSHLYVEPNQMPPSKVASSKCSVKALYDYRAHR  873
****:. : *.: .    * .:**      :**  .             **:*:**::.*

SDELSFCRGALIHNVSKEPGGWWKGDYGTRIQQYFPSNYVEDISTADFEEL-EKQIIEDN  843
EDELTFIKSAIIQNVEKQEGGWWRGDYGGKKQLWFPSNYVEEMVNPVALEPEREHLDENS  866
SDELSFLRNAIIRNVDKQDESWWKGDYGGKKQLWFPSNYVEEVANPLAQQE---ETDGSN  847
DDELSFVKNSVIYNVDKQDGGWWCGDHGGKKRHWFPANYVEEMSIPQPQEA---EGVDSS  930
.***:* :.::* **.*:  .** **:* : : :**:*****::      :    .   ..

PLGSLCRGILDLNTYNVVKAPQGKNQKSFVFILEPKQ--QGDPPVEFATDRVEELFEWFQ  901
PLGDLLRGVLDVPACQIAIRPEGKNNRLFVFSISMAS--VAHWSLDVAADSQEELQDWVK  924
PLGSLQKGTIDIPTTHITIHQQGKGSQRCVFTIEAKVMQPVVRPLDVAVTSQEELFSWVT  907
PLGSLQKGTIDLKSCTVAALTQGKGGQRWVFALMSG---GSTASLDVAAPDEKELSDWMT  987
***.* :* :*: :  :.   :**. :  ** :           ::.*.   :** .*.

SIREITWKIDTKENNMKYWEKNQSIAIELSDLVVYCKPTSKTKDN--LENPDFREIRSFV  959
KIREVAQTADARLTEGKIMERRKKIALELSELVVYCRPVPFDEEKIGTERACYRDMSSFP  984
KIRETANHAGIRMHTCMEESRRRNVALQMSELVVYCRPVPFDKEKS-----SCRDMSSLN  962
KIVQAKQVAGTRSSKRTEEEKRKRVASEISELVIYCRPVPFEGPKL-----SCREMSSLP  1042
.* :     . :       .:.: :* ::*:**:**:*.     :        *:: *:

ETKADSIIR-QKPVDLLKYNQKGLTRVYPKGQRVDSSNYDPFRLWLCGSQMVALNFQTAD  1018
ETKAEKYVNKAKGKKFLQYNRLQLSRIYPKGQRLDSSNYDPLPMWICGSQLVALNFQTPD  1044
ESKAEKVSAGARAREFLAHNARYLSRIYPKGQRIDSSNYDPVPMWLCGTQMVALNFQTPD  1022
ETKAEKYCRRGAARPLVEHNRRQLSRVYPKGQRIDSSNYDPLALWACGTQMVALNYQTPD  1102
*:**:.         :: :*   *:*:******:*******. :* **:*:****:** *

KYMQMNHALFSLNGRTGYVLQPESMRTEKYD-PMPPESQR-KILMTLTVKVLGARHLPKL  1076
KPMQMNQALFMTGRHCGYVLQPSTMRDEAFD-PFDKSSLRGLEPCAISIEVLGARHLPKN  1103
KPMQLNQAFFCMNGRSGYLLKPKCMFDPGFN-PRDSSTLRPEQGISIQLILYGARRLPRS  1081
KPMQLNQALFTLNGTSGYVLQPESMLRGDFVDPFCNSALPTNDTVSLQIMIFGARHLPKN  1162
* **:*:*:*  .   **:*:*. *    :  *   .:       :: : : ***:**:

GRSIACPFVEVEICGAEYDNNKFKTTVVNDNGLSPIWAPTQEKVTFEIYDPNLAFLRFVV  1136
GRGIVCPFVEIEVAGAEYDSTKQKTEFVVDNGLNPVWPAKP--FHFQISNPEFAFLRFVV  1161
SRSISNPFVEVEICGAEFDSNKFKTEVVPDNGLSPTWAVRS--IIFDVLFPELTFLRFVV  1139
GRSIACPFVEVEVCGADYDCNKYKTEVVPDNGLNPVWSVKSPGLVFDIQSPRLAFLRFVV  1222
.*.*  ****:*:.**::* .* ** .* ****.* *      . *::  *.::******

YEEDMFSDPNFLAHATYPIKAVKSGFRSVPLKNGYSEDIELASLLVFCEMRPVLES-EEE  1195
YEEDMFSDQNFLAQATFPVKGLKTGYRAVPLKNNYSEDLELASLLIKIDIFPAKENGDLS  1221
YEEDIFSDSNFLAQATFPVRGLKTGFRSVPLKNGYNEDIELASLLIHINISSLKEEDNGE  1199
YEEDMFSDPNFLAQATFPVRGLKSGFRSVPLKSSYSEDLELASLLVHISITNVKEADDEE  1282
****:*** ****:**:*::.:*:*:*:****..*.**:******:  .:    *  : .

LYSSCRQLRRRQEELNNQLFLYDTHQNLRNANRD----ALVKEFSVNENQLQLYQEKCNK  1251
PFSGT-SLRERGSDASGQLFHGRA----REGSFESRYQQPFEDFRISQEHLADHFDSRER  1276
LYSSIQQLRARTNQLSHEVDLGESSMERAGGRPPADYEQGLQELYATQSRLMELTATRNQ  1259
MYSSIQQLRGRTTELQSQVILYESR--RGDAASATRYEQRLHELQDAQEQLMELTATRSE  1340
 :*.  .** *  : . ::    :      .         ..::   :.:*     . ..

RLREKRVS------NSKFYS--  1265
RAPRRT-----RVNGDNRL---  1290
RLRAKEQKKKTQQKDVDSYAPH  1281
RLREREQARKHQQRGPSKY---  1359
*   :         . .
```

Blue = Pleckstrin homology domain

Gray = EF hands

Teal = PLC Box X and Y

Red = Split Pleckstrin homology (PH) domain

Orange = N-terminal SH2 domain

Green = C-terminal SH2 domain

Purple = SH3 domain

Brown = C2 domain

Yellow = Tyrosine TEC family kinase phosphorylation site

### Supplemental Figure 38

**A**

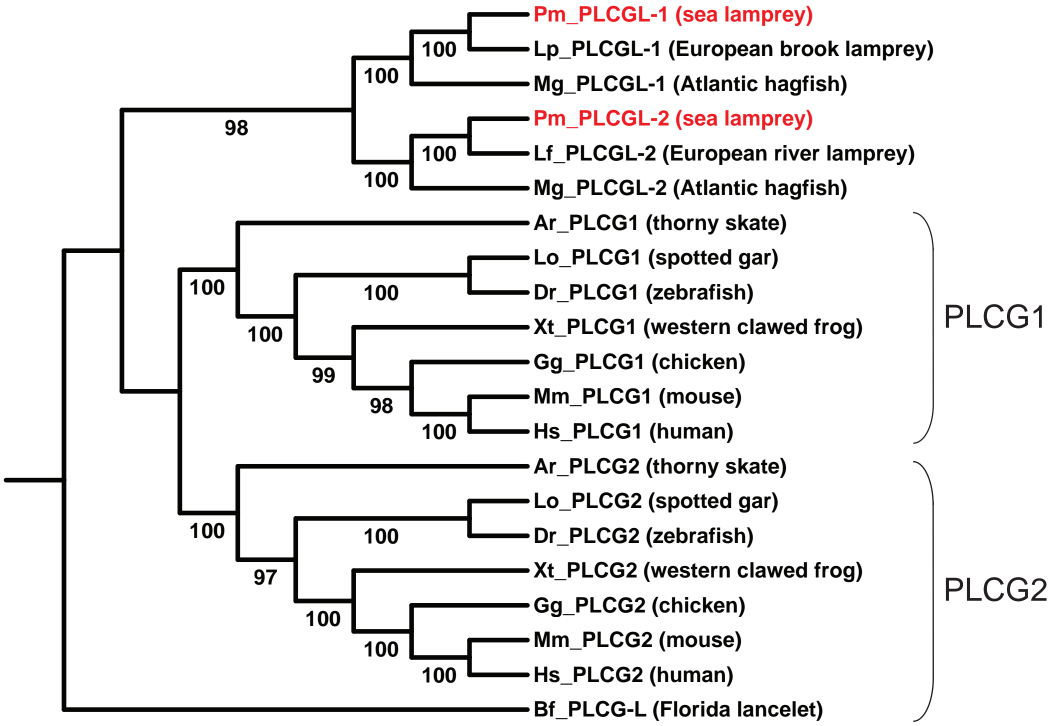


**B**

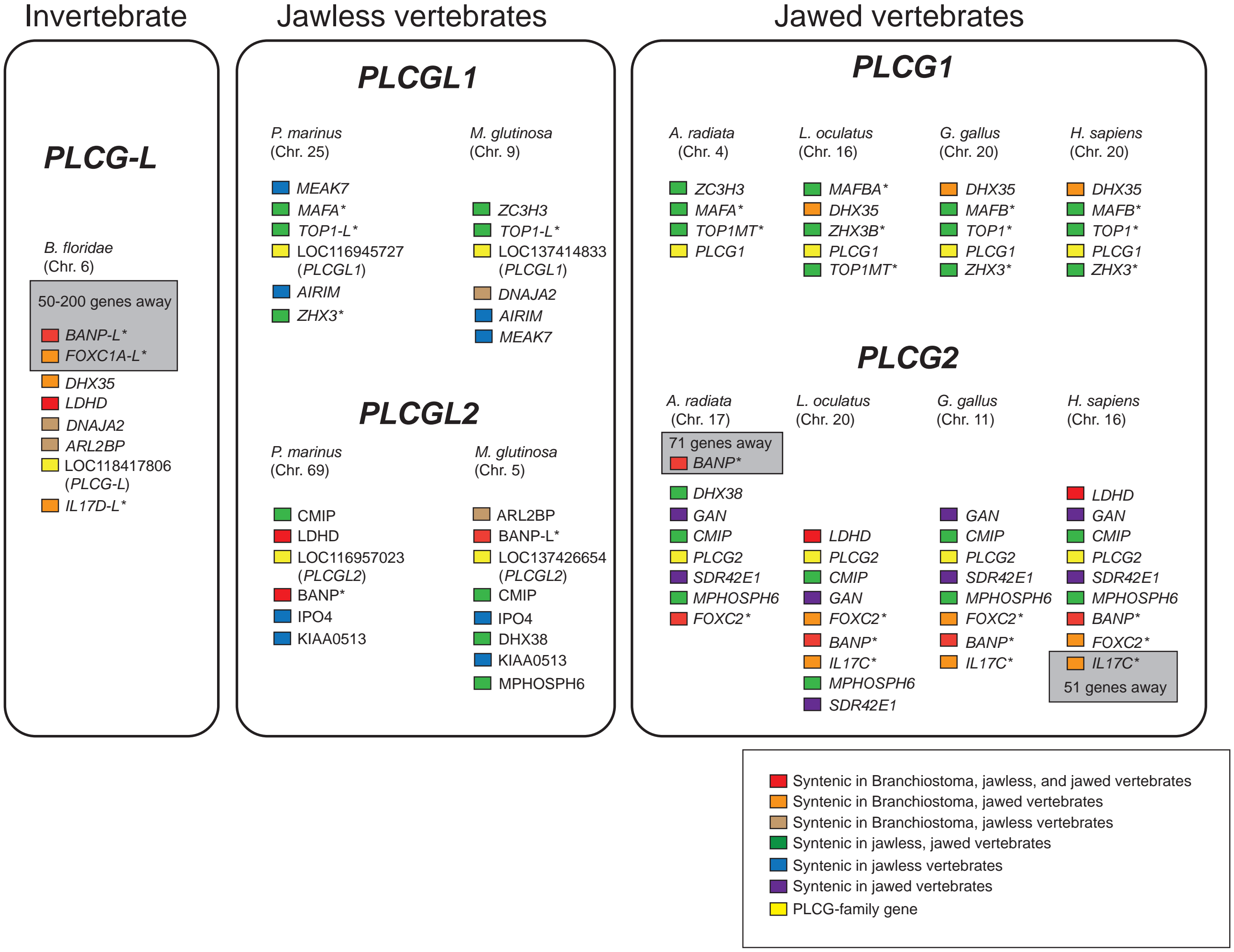

### Supplemental Figure 39

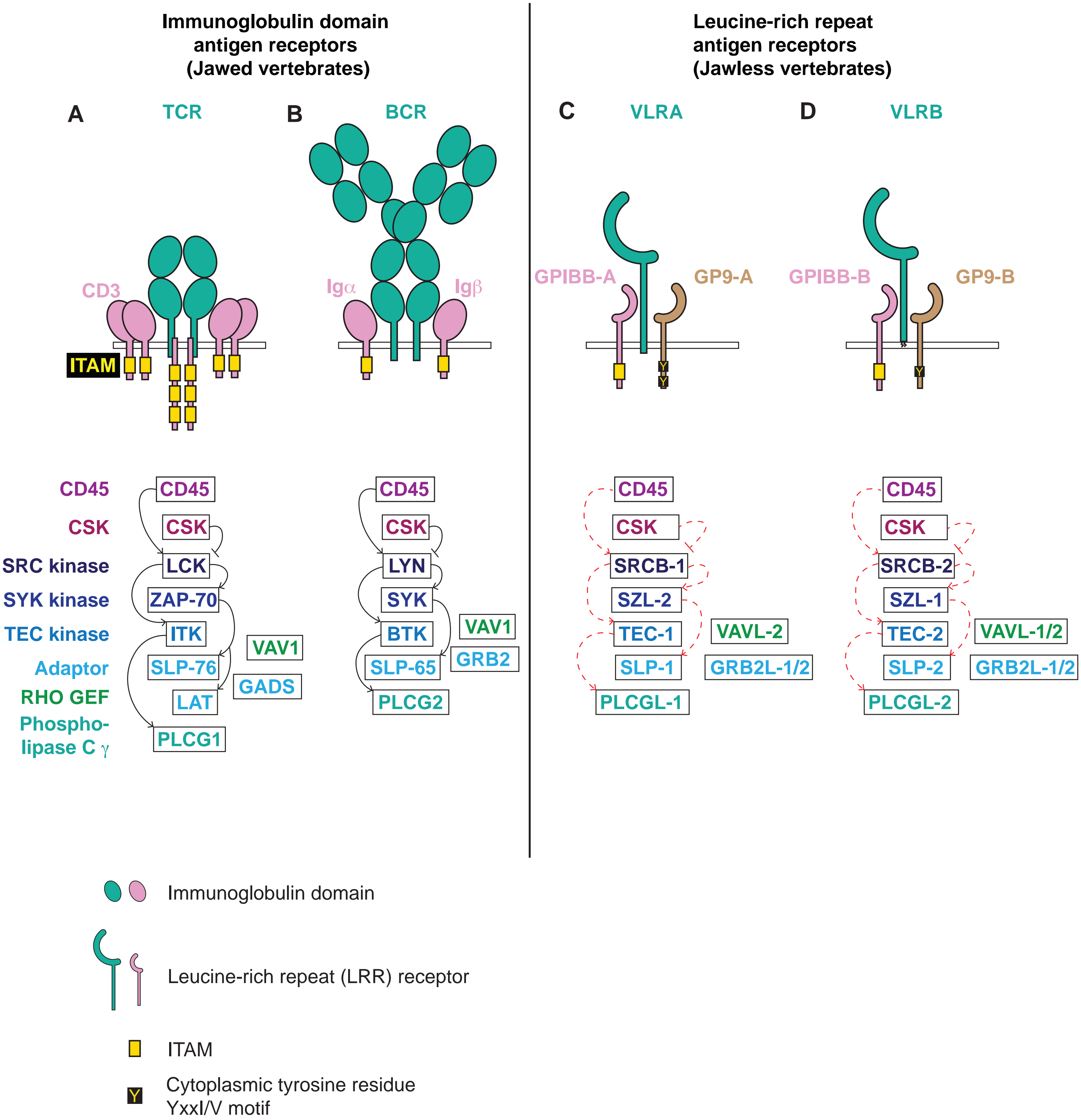
