## Supplementary material for "Jawless vertebrate antigen receptors associate with platelet glycoprotein-like receptors and signal through ITAMs": Tables 1-13

**Table 1. Gene ID numbers for single cell RNA-seq analysis (related to Figure 2B)**

| Gene ID number | Gene symbol | Gene ID number | Gene symbol |
| --- | --- | --- | --- |
| LOC142905761 | *VLRA* | LOC116948870 | *HSPG2-L* |
| LOC116939838 | *VLRC* | LOC116955769 | *ATP8A1-L* |
| *VLRF* germline gene coordinates: NC_133724.1: exon 1 9412906 9414026; exon 2 9420064-9421456 forward | *VLRF* | LOC116954108 | *MAFB-L* |
| LOC116944516 | *VLRB* | LOC142908084 | *MAG-L* |
| LOC116950575 | *GRN* | LOC116947396 | *SIGLEC1-L* |
| LOC116958238 | *AIF1* | LOC116950171 | *RPH3A-L* |
| LOC116950753 | *IL6R-L* | LOC116946965 | *GP1BA* |
| LOC116947064 | *DSCAML-1* | LOC116944944 | *CCN1* |
| LOC116950431 | *MOXD1-L* | LOC116938671 | *ITGB3-L* |
| LOC116943571 | *KITA-L* | LOC103091698 | *SEMA3C* |
| LOC116957494 | *ENDOD1* | LOC116951444 | *GLOBIN2-L* |
| LOC116943494 | *KIT-L* | LOC116951577 | *GLOBIN-L* |
| LOC116950818 | *PSTPIP1* | LOC116939528 | *EPAS1* |

**Table 2. GP9 amino acid sequences**

| Species | Protein name | Accession # | Species | Protein name | Accession # |
|---|---|---|---|---|---|
| *Homo sapiens* (human) | GP9 | NP_000165.1 | *Callorhinchus milii* (Australian ghostshark) | GP9-A | XP_007901532.1 |
| *Gallus gallus* (chicken) | GP9 | NP_001376490.1 | *Callorhinchus milii* | GP9-B | NP_001279509.1 |
| *Lepisosteus oculatus* (spotted gar) | GP9-A | XP_015203732.1 | *Geotria australis* (pouched lamprey) | GP9-A | Translated from genomic sequence [JAZEWU010000043.1: 4326083-4326733] |
| *Lepisosteus oculatus* | GP9-B | Translated from genomic sequence: unannotated adjacent to GP9A, NC_090699.1 [Chr 4]: 62402094-62401546 | *Geotria australis* | GP9-B | Translated from genomic sequence [JAZEWU010000013.1: reverse complement: 6490710-6490540, 6488292-6488110, 6487343-6487032] |
| *Xenopus tropicalis* (western clawed frog) | GP9 | XP_031757135.1 | *Petromyzon marinus* (sea lamprey) | GP9-A in this study | XP_032825699.2 |
| *Amblyraja radiata* (thorny skate) | GP9 | XP_032893111.1 | *Petromyzon marinus* | GP9-B in this study | XP_032822357.1 |
| *Myxine glutinosa* (Atlantic hagfish) | GP9-A | XP_067988741.2 | *Mordacia mordax* (short-headed lamprey) | GP9-A XP_085755525.1 | Translated from genomic sequence JAZEWT010000029.1, 4592069- 4592725 |
| *Myxine glutinosa* | GP9-B in this study | XP_067955759.2 | *Mordacia mordax* | GP9-B in this study | Translated from genomic sequence [JAZEWT010009699.1 (exon 1) reverse complement 2026-1859; JAZEWT010000016.1 (exons 2-3) 21667647-21667829, 21669140-21669433] |
| *Eptatretus burgeri* (inshore hagfish) | GP9-A in this study | XP_085709356.1 | *Latimeria chalumnae* (West Indian Ocean coelacanth) | GP9 | XP_064422506.1 |
| *Eptatretus burgeri* | GP9-B in this study | XP_085719936.1 | | | |

**Table 3. GPIBB amino acid sequences**

| Species | Protein name | Accession # | Species | Protein name | Accession # |
| --- | --- | --- | --- | --- | --- |
| *Homo sapiens* (human) | GPIBB | NP_000398.1 | *Callorhinchus millii* (Australian ghostshark) | GPIBB | NP_001279509.1 |
| *Gallus gallus* (red junglefowl) | GPIBB | XP_046784270.1 | *Amblyraja radiata* (thorny skate) | GPIBB | XP_032899462.1 |
| *Lepisosteus oculatus* (spotted gar) | GPIBB | XP_015221367.2 | *Geotria australis* (pouched lamprey) | GPIBB-A in this study | Translated from genomic sequence: JAZEWU010000054.1 |
| *Latimeria chalumnae* (West Indian Ocean coelacanth) | GPIBB | XP_005990257.1 | *Geotria australis* | GPIBB-B in this study | Translated from genomic sequence JAZEWU010007026.1 |
| *Xenopus tropicalis* (western clawed frog) | GPIBB | KAE8634767.1 | *Petromyzon marinus* (sea lamprey) | GPIBB-A in this study | XP_075912773.1 |
| *Eptatretus burgeri* (inshore hagfish) | GPIBB-A in this study | XP_085736508.1 | *Petromyzon marinus* | GPIBB-B In this study | XP_075908851.1 |
| *Eptatretus burgeri* | GPIBB-B in this study | XP_085735720.1 | *Petromyzon marinus* | GPIBB-C in this study | XP_075912756.1 |
| *Eptatretus burgeri* | GPIBB-C in this study | XP_085734190.1 | | | |

**Table 4. GPIBA amino acid sequences**

| Species | Protein name | Accession # | Species | Protein name | Accession # |
| --- | --- | --- | --- | --- | --- |
| *Homo sapiens* (human) | GPIBA | NP_000164.5 | *Xenopus tropicalis* (western clawed frog) | GPIBA | A0A6I8QPB4 |
| *Gallus gallus* (red junglefowl) | GPIBA | XP_004948723.2 | *Petromyzon marinus* (sea lamprey) | GPIBA in this study | QB388376 |
| *Lepisosteus oculatus* (spotted gar) | GPIBA | XP_015195973.2 | *Eptatretus burgeri* (inshore hagfish) | GPIBA in this study | XP_085755525.1 |

**Table 5. SYK family amino acid sequences**

| Species | Protein name | Accession # | Species | Protein name | Accession # |
| --- | --- | --- | --- | --- | --- |
| *Homo sapiens* (human) | SYK | NP_003168.2 | *Mus musculus* (mouse) | SYK | NP_001185906.1 |
| *H. sapiens* | ZAP-70 | NP_001070.2 | *M. musculus* | ZAP-70 | NP_001276694.1 |
| *Bos taurus* (cow) | SYK | NP_001032542.1 | *Xenopus tropicalis* (western clawed frog) | SYK | XP_002937073.2 |
| *B. taurus* | ZAP-70 | NP_001179946.1 | *X. tropicalis* | ZAP-70 | NP_001006825.1 |
| *Gallus gallus* (chicken) | SYK | XP_015135783.1 | *Lepisosteus oculatus* (spotted gar) | SYK | XP_015191917.2 |
| *G. gallus* | ZAP-70 | XP_046789721.1 | *L. oculatus* | ZAP-70 | XP_015221297.1 |
| *Danio rerio* (zebrafish) | SYK | NP_998008.2 | *Amblyraja radiata* (thorny skate) | SYK | XP_032873636.1 |
| *D. rerio* | ZAP-70 | NP_001018425.1 | *A. radiata* | ZAP-70 | XP_032902714.1 |
| *Petromyzon marinus* (sea lamprey) | SZL-1 in this study | XP_075930251.1 | *Lampetra planeri* (European brook lamprey) | SZL-1 in this study | XP_078474804.1 |
| *P. marinus* | SZL-2 in this study | XP_032817502.1 | *L. planeri* | SZL-2 in this study | XP_078474773.1 |
| *Branchiostoma floridae* (Florida lancelet) | SYK-like | XP_035699140.1 | | | |

**Table 6. SRC family kinase amino acid sequences**

| Species | Protein name | Accession # | Species | Protein name | Accession # |
|---|---|---|---|---|---|
| *Homo sapiens* (human) | BLK | NP_001706.2 | *Mus musculus* (mouse) | BLK | NP_031575.2 |
| *H. sapiens* | HCK | NP_002101.2 | *M. musculus* | HCK | NP_034537.2 |
| *H. sapiens* | FGR | NP_001036194.1 | *M. musculus* | FGR | NP_034338.3 |
| *H. sapiens* | FYN | NP_002028.1 | *M. musculus* | FYN | NP_001116365.1 |
| *H. sapiens* | LCK | NP_001036236.1 | *M. musculus* | LCK | NP_001155904.1 |
| *H. sapiens* | LYN | NP_002341.1 | *M. musculus* | LYN | NP_001104566.1 |
| *H. sapiens* | SRC | NP_938033.1 | *M. musculus* | SRC | NP_001399611.1 |
| *H. sapiens* | YES | NP_005424.1 | *M. musculus* | YES | NP_001192061.1 |
| *Lepisosteus oculatus* (spotted gar) | BLK | XP_015207772.1 | *Gallus gallus* (chicken) | BLK | XP_004935952.1 |
| *L. oculatus* | HCK | XP_069035701.1 | *G. gallus* | HCK | XP_040506926.1 |
| *L. oculatus* | FGR | XP_015204243.1 | *G. gallus* | YRK | NP_001384266.1 |
| *L. oculatus* | FYNB | XP_006626231.1 | *G. gallus* | FYN | NP_990680.3 |
| *L. oculatus* | LCK | XP_069051526.1 | *G. gallus* | LCK | NP_001383615.1 |
| *L. oculatus* | LYN | XP_015209022.2 | *G. gallus* | LYN | NP_001006390.1 |
| *L. oculatus* | SRC | XP_015220069.1 | *G. gallus* | SRC | NP_990788.4 |
| *L. oculatus* | YES | XP_069047176.1 | *G. gallus* | YES | NP_990632.1 |
| *Xenopus tropicalis* (western clawed frog) | HCK | NP_001015722.1 | *Danio rerio* (zebrafish) | BLK | NP_001025391.1 |
| *X. tropicalis* | FYN | XP_004914619.2 | *D. rerio* | HCK | XP_005174178.1 |
| *X. tropicalis* | LCK | XP_012812855.2 | *D. rerio* | FGR | NP_997946.1 |
| *X. tropicalis* | LYN | NP_001017235.1 | *D. rerio* | FYNA | NP_001315092.1 |
| *X. tropicalis* | SRC | NP_001011413.1 | *D. rerio* | FYNB | NP_001025140.1 |
| *X. tropicalis* | YES | NP_001008186.1 | *D. rerio* | LCK | NP_001001596.1 |
| *Lampetra planeri* (European brook lamprey) | FYN-like | XP_078450780.1 | *D. rerio* | LYN | NP_001004543.1 |
| *L. planeri* | HCK-like | XP_078450794.1 | *D. rerio* | SRC | NP_001003837.3 |
| *L. planeri* | HCK-like | XP_078470627.1 | *D. rerio* | YES | NP_001013288.2 |
| *Mobula hypostoma* (lesser devil ray) | BLK | XP_062891477.1 | *Myxine glutinosa* (Atlantic hagfish) | FYN-like | XP_078631073.1 |
| *A. radiata* | HCK | XP_032897232.1 | *M. glutinosa* | HCK-like | XP_067964500.2 |
| *A. radiata* | FGR | XP_032900743.1 | *B. floridae* | FYN-like | XP_035658611.1 |
| *Hypanus sabinus* (Atlantic stingray) | FYN | XP_059838899.1 | *Petromyzon marinus* (sea lamprey) | SRCA-1 in this study | XP_032832520.1 |
| *A. radiata* | LCK | XP_032900710.1 | *P. marinus* | SRCB-1 in this study | XP_032817743.2 |
| *A. radiata* | LYN | XP_032875634.1 | *P. marinus* | SRCB-2 in this study | XP 032832553.2 |
| *A. radiata* | SRC | XP_032897550.1 | *P. marinus* | SRCA-2 in this study | XP 032815540.1 |
| *A. radiata* | YES | XP_032875501.1 | *B. floridae* | YES-like | XP 035693409.1 |

**Table 7. PTPRC (CD45) homolog amino acid sequences**

| Species | Protein name | Accession # | Species | Protein name | Accession # |
| --- | --- | --- | --- | --- | --- |
| *Homo sapiens* (human) | PTPRC (CD45) | NP_002829.3 | *Danio rerio* (zebrafish) | PTPRC (CD45) | XP_087160457.1 |
| *Mus musculus* (mouse) | PTPRC (CD45) | NP 001104786.2 | *Cetorhinus maximus* (basking shark) | PTPRC (CD45) | XP_078417927.1 |
| *Gallus gallus* (chicken) | PTPRC (CD45) | NP 989748.3 | *Petromyzon marinus* (sea lamprey) | PTPRC-like (CD45-like) | XP 075924918.1 |
| *Bos taurus* (cattle) | PTPRC (CD45) | NP 001433469.1 | *Lampetra planeri* (European brook lamprey) | PTPRC-like (CD45-like) | XP_078459390.1 |
| *Xenopus tropicalis* (western clawed frog) | PTPRC (CD45) | A0A803K1K6 | *Myxine glutinosa* (Atlantic hagfish) | PTPRC-like (CD45-like) | XP_078639864.1 |
| *Lepisosteus oculatus* (spotted gar) | PTPRC (CD45) | XP_015211089.2 | | | |

**Table 8. CSK homolog amino acid sequences**

| Species | Protein name | Accession # | Species | Protein name | Accession # |
| --- | --- | --- | --- | --- | --- |
| *Homo sapiens* (human) | CSK | NP_004374.1 | *Danio rerio* (zebrafish) | CSK | NP_001071067.1 |
| *Mus musculus* (mouse) | CSK | NP_001291690.1 | *Amblyraja radiata* (thorny skate) | CSK | XP_032870946.1 |
| *Gallus gallus* (chicken) | CSK | NP_990756.2 | *Petromyzon marinus* (sea lamprey) | CSK | XP_032809576.1 |
| *Xenopus tropicalis* (western clawed frog) | CSK | NP_001135615.1 | *Eptatretus atami* (brown hagfish) | CSK | EA15977 |
| *Lepisosteus oculatus* (spotted gar) | CSK | XP_006628950.1 | *Lampetra planeri* (European brook lamprey) | CSK | CAL9826317.1 |
| | | | *Branchiostoma floridae* (Florida lancelet) | CSK-like | XP_035667587.1 |

**Table 9. List of SLP-76/SLP-65/CLNK amino acid sequences**

| Species | Protein name | Accession # | Species | Protein name | Accession # |
| --- | --- | --- | --- | --- | --- |
| *Homo sapiens* (human) | SLP-76 (LCP2) | NP_005556.1 | *Mus musculus* (mouse) | SLP-76 (LCP2) | NP_034826.2 |
| *H. sapiens* | SLP-65 (BLNK) | NP_037446.1 | *M. musculus* | SLP-65 (BLNK) | NP_032554.2 |
| *H. sapiens* | CLNK | NP_443196.2 | *M. musculus* | CLNK | NP_038776.3 |
| *Gallus gallus* (red junglefowl/ chicken) | SLP-76 (LCP2) | NP_990032.2 | *Xenopus tropicalis* (western clawed frog) | SLP-76 (LCP2) | NP_001121489.1 |
| *G. gallus* | SLP-65 (BLNK) | NP_990239.1 | *X. tropicalis* | SLP-65 (BLNK) | NP_001072164.1 |
| *G. gallus* | CLNK | XP_040555415.1 | *X. tropicalis* | CLNK | KAE8629160.1 |
| *Lepisosteus oculatus* (spotted gar) | SLP-76a (LCP2a) | XP_069052162.1 | *Danio rerio* (zebrafish) | SLP-76a (LCP2a) | NP_999882.1 |
| *L. oculatus* | SLP-65 (BLNK) | XP_015202187.1 | *D. rerio* | SLP-65 (BLNK) | NP_998003.1 |
| *L. oculatus* | CLNK | XP_069046461.1 | *D. rerio* | CLNK | XP_009305915.4 |
| *Amblyraja radiata* (thorny skate) | SLP-65 (BLNK) | XP_032889513.1 | *Branchiostoma floridae* (Florida lancelet) | SLP-76-like (LCP2-like) in this study | XP_035673381.1 |
| *Heterodontus francisci* (horn shark) | SLP-76a (LCP2a) | XP_067899252.1 | *Lampetra planeri* (European brook lamprey) | SLP-2 in this study | XP_078449346.1 |
| *Stegostoma tigrinum* (zebra shark) | CLNK | XP_048391118.2 | *L. planeri* | SLP-1 in this study | XP_078462049.1 |
| *Petromyzon marinus* (sea lamprey) | SLP-1 in this study | XP_032818499.2 | *L. planeri* | SLP-3 in this study | XP_078449569.1 |
| *P. marinus* | SLP-2 in this study | XP_032807958.2 | *Myxine glutinosa* (Atlantic hagfish) | SLP-2B in this study | XP_067966168.2 |
| *P. marinus* | SLP-3 in this study | XP_032808544.2 | *M. glutinosa* | SLP-2A in this study | XP_067966380.2 |
| | | | *M. glutinosa* | SLP-3 in this study | XP_078636530.1 |

**Table 10. List of TEC family amino acid sequences**

| Species | Protein name | Accession # | Species | Protein name | Accession # |
| --- | --- | --- | --- | --- | --- |
| *Homo sapiens* (human) | BTK | NP_000052.1 | *Gallus gallus* (chicken) | BTK | NP_989564.2 |
| *H. sapiens* | TEC | NP_003206.2 | *G. gallus* | TEC | NP_001025543.2 |
| *H. sapiens* | TXK | NP_003319.2 | *G. gallus* | TXK | XP_040527559.1 |
| *H. sapiens* | ITK | NP_005537.3 | *G. gallus* | ITK | XP_040538603.1 |
| *Mus musculus* (mouse) | BTK | NP_038510.2 | *Xenopus tropicalis* (western clawed frog) | BTK | NP_001123732.1 |
| *M. musculus* | TEC | NP_001106931.1 | *X. tropicalis* | TEC | XP_031751261.1 |
| *M. musculus* | TXK | NP_001116226.1 | *X. tropicalis* | TXK | XP_033814886.1 |
| *M. musculus* | ITK | NP_001268894.1 | *X. tropicalis* | ITK | XP_031754542.1 |
| *Danio rerio* (zebrafish) | BTK | XP_087137976.1 | *Lepisosteus oculatus* (spotted gar) | BTK | XP_015207149.1 |
| *D. rerio* | TEC | NP_001108215.2 | *L. oculatus* | TEC | XP_069046918.1 |
| *D. rerio* | TXK | XP_073795552.1 | *L. oculatus* | TXK | XP_015200744.1 |
| *D. rerio* | ITK | NP_571179.2 | *L. oculatus* | ITK | XP_006631824.2 |
| *Amblyraja radiata* (thorny skate) | TEC | XP_032884097.1 | *Lampetra planeri* (European brook lamprey) | TEC-2 in this study | XP_078450479.1 |
| *A. radiata* | TXK | XP_032878858.1 | *L. planeri* | TEC-1 in this study | XP_078458835.1 |
| *Mobula hypostoma* (lesser devil ray) | BTK | XP_062916625.1 | *Myxine glutinosa* (Atlantic hagfish) | TEC-2 in this study | XP_067961924.2 |
| *A. radiata* | ITK | XP_032885397.1 | *M. glutinosa* | TEC-1 in this study | XP_078624741.1 |
| *Branchiostoma floridae* (Florida lancelet) | TEC-like | XP_035682316.1 | *Petromyzon marinus* (sea lamprey) | TEC-1 in this study | XP_032812673.2 |
| | | | *P. marinus* | TEC-2 in this study | XP_075930008.1 |

**Table 11. List of VAV family amino acid sequences**

| Species | Protein name | Accession # | Species | Protein name | Accession # |
| --- | --- | --- | --- | --- | --- |
| *Homo sapiens* (human) | VAV1 | NP_005419.2 | *Mus musculus* (mouse) | VAV1 | NP_035821.3 |
| *H. sapiens* | VAV2 | NP_001127870.1 | *M. musculus* | VAV2 | NP_065251.2 |
| *H. sapiens* | VAV3 | NP_006104.4 | *M. musculus* | VAV3 | NP_033526.1 |
| *Gallus gallus* (chicken) | VAV1 | XP_040550433.1 | *Xenopus tropicalis* (western clawed frog) | VAV1 | XP_002940062.1 |
| *G. gallus* | VAV2 | NP_989473.2 | *X. tropicalis* | VAV2 | XP_031746376.1 |
| *G. gallus* | VAV3 | NP_996745.1 | *X. tropicalis* | VAV3 | XP_012817964.1 |
| *Lepisosteus oculatus* (spotted gar) | VAV1 | XP_015204757.1 | *Danio rerio* (zebrafish) | VAV1 | XP_073764683.1 |
| *L. oculatus* | VAV2 | XP_015222472.1 | *D. rerio* | VAV2 | XP_017208431.2 |
| *L. oculatus* | VAV3 | XP_069050228.1 | *D. rerio* | VAV3B | NP_001119865.1 |
| *Amblyraja radiata* (thorny skate) | VAV1 | XP_032906802.1 | *Petromyzon marinus* (sea lamprey) | VAVL-2 in this study | XP_032828811.1 |
| *A. radiata* | VAV2 | XP_032904934.1 | *P. marinus* | VAVL-1 in this study | XP_032814601.1 |
| *Callorhinchus milii* (Australian ghostshark) | VAV3 | XP_007885487.1 | *Lampetra planeri* (European brook lamprey) | VAVL-2 in this study | XP_078472072.1 |
| *Myxine glutinosa* (Atlantic hagfish) | VAVL-1 in this study | XP_067981365.2 | *L. planeri* | VAVL-1 in this study | XP_078459374.1 |
| *M. glutinosa* | VAVL-2 in this study | XP_067990492.2 | *Branchiostoma floridae* (Florida lancelet) | VAV-like | XP_035685496.1 |

**Table 12. List of GRB2 family amino acid sequences**

| Species | Protein name | Accession # | Species | Protein name | Accession # |
| --- | --- | --- | --- | --- | --- |
| *Homo sapiens* (human) | GRB2 | NP_002077.1 | *Mus musculus* (mouse) | GRB2 | NP_001300865.1 |
| *H. sapiens* | GRAP | NP_006604.1 | *M. musculus* | GRAP | NP_082093.1 |
| *H. sapiens* | GRAP2 | NP_004801.1 | *M. musculus* | GRAP2 | NP_001276371.1 |
| *Gallus gallus* (chicken) | GRB2 | NP_001385050.1 | *Xenopus tropicalis* (western clawed frog) | GRB2 | XP_012827143.1 |
| *G. gallus* | GRAP | NP_001264482.2 | *X. tropicalis* | GRAP | NP_001332868.1 |
| *G. gallus* | GRAP2 | XP_040516551.1 | *X. tropicalis* | GRAP2 | XP_002933793.1 |
| *Lepisosteus oculatus* (spotted gar) | GRB2A | XP_006635257.1 | *Danio rerio* (zebrafish) | GRB2A | NP_001007770.1 |
| *L. oculatus* | GRAPA | XP_015215736.1 | *D. rerio* | GRAPA | NP_001018409.1 |
| *L. oculatus* | GRAP2 | XP_069052999.1 | *D. rerio* | GRAP2A | NP_001017756.1 |
| *Amblyraja radiata* (thorny skate) | GRB2 | XP_032900286.1 | *Lampetra planeri* (European brook lamprey) | GRB2L-1 in this study | XP_078450910.1 |
| *A. radiata* | GRAP | XP_032896394.1 | *L. planeri* | GRB2L-2 in this study | XP_078461411.1 |
| *Mobula hypostoma* (lesser devil ray) | GRAP2A | XP_062918891.1 | *Petromyzon marinus* (sea lamprey) | GRB2L-1 in this study | XP_032833461.1 |
| *Branchiostoma floridae* (Florida lancelet) | GRB2-like | XP_035695061.1 | *P. marinus* | GRB2L-2 in this study | XP_032826167.1 |
| | | | *Myxine glutinosa* Atlantic hagfish | GRB2L-2 in this study | XP_067973790.1 |

**Table 13. List of PLCG amino acid sequences**

| Species | Protein name | Accession # | Species | Protein name | Accession # |
| --- | --- | --- | --- | --- | --- |
| *Homo sapiens* (human) | PLCG1 | NP_877963.1 | *Mus musculus* (mouse) | PLCG1 | NP_067255.2 |
| *H. sapiens* | PLCG2 | NP_001412678.1 | *M. musculus* | PLCG2 | NP_758489.1 |
| *Gallus gallus* (red junglefowl) | PLCG1 | XP_040506711.1 | *Xenopus tropicalis* (western clawed frog) | PLCG1 | XP_012808222.3 |
| *G. gallus* | PLCG2 | XP_025010053.2 | *X. tropicalis* | PLCG2 | XP_017949009.1 |
| *Lepisosteus oculatus* (spotted gar) | PLCG1 | XP_006639585.1 | *Danio rerio* (zebrafish) | PLCG1 | NP_919388.1 |
| *L. oculatus* | PLCG2 | XP_015223585.2 | *D. rerio* | PLCG2 | NP_001038433.1 |
| *Amblyraja radiata* (thorny skate) | PLCG1 | XP_032876256.1 | *Myxine glutinosa* (Atlantic hagfish) | PLCGL-1 in this study | XP_078640444.1 |
| *A. radiata* | PLCG2 | XP_032891657.1 | *M. glutinosa* | PLCGL-2 in this study | XP_078635301.1 |
| *Branchiostoma floridae* (Florida lancelet) | PLCG-like | XP_035679432.1 | *Petromyzon marinus* (sea lamprey) | PLCGL-1 in this study | XP_032816121.2 |
| *Lampetra planeri* (European brook lamprey) | PLCGL-1 in this study | XP_078462959.1 | *P. marinus* | PLCGL-2 in this study | XP_075911249.1 |
| | | | *Lampetra fluviatilis* | PLCGL-2 in this study | XP_078739458.1 |
